# Sequences of plasmids strongly influence their natural transformation efficiency in *Vibrio natriegens*

**DOI:** 10.64898/2026.12.19.775330

**Authors:** Ida Fan, Joshua Lee, Madeline Ohl, Aspen Pierson, Evelyn Qi, Madeline Jiang, Sofija Ortiz, Mawusi Sefogbe, Arnav Singh, Maliha Rashid, Katherine Yu, Simms Berdy, Sky Chui, Lily Clemens, Michelle Laker, Ashrita Iyengar, Ethan Jeon, Linden Niedeck, Shaoyang Ning, B W. Thuronyi

## Abstract

Natural transformation contributes to horizontal transfer of chromosomal genes among bacteria and can also spread plasmids, which have a uniquely wide range because they do not require sequence identity to the genome. The mechanism and scope of plasmid natural transformation remain unclear, especially the roles of plasmid sequence and properties. We investigate these questions using *Vibrio natriegens*, an emerging Gram-negative model organism and synthetic biology chassis with a broad plasmid repertoire. We find that plasmid DNA multimers, conveniently prepared by *in vitro* rolling circle amplification, transform *V. natriegens* with high fidelity and efficiency up to 10^9^ CFU/µg, far above that of monomers. We compare natural transformation efficiencies across diverse plasmids and find they vary by orders of magnitude. Efficiently transforming plasmids show linear dependence on DNA amount, while others have more complex relationships. Initially established plasmid is typically multimeric even when transforming with monomer and origin-dependent changes in multimer distribution occur during propagation. Surprisingly, we find that efficiency is influenced by functional characteristics such as copy number that should operate only after establishment, raising fundamental mechanistic questions. Our approach sets the stage for systematic studies needed for engineering design rules and to understand plasmid spread in natural systems.

**Graphical abstract:** 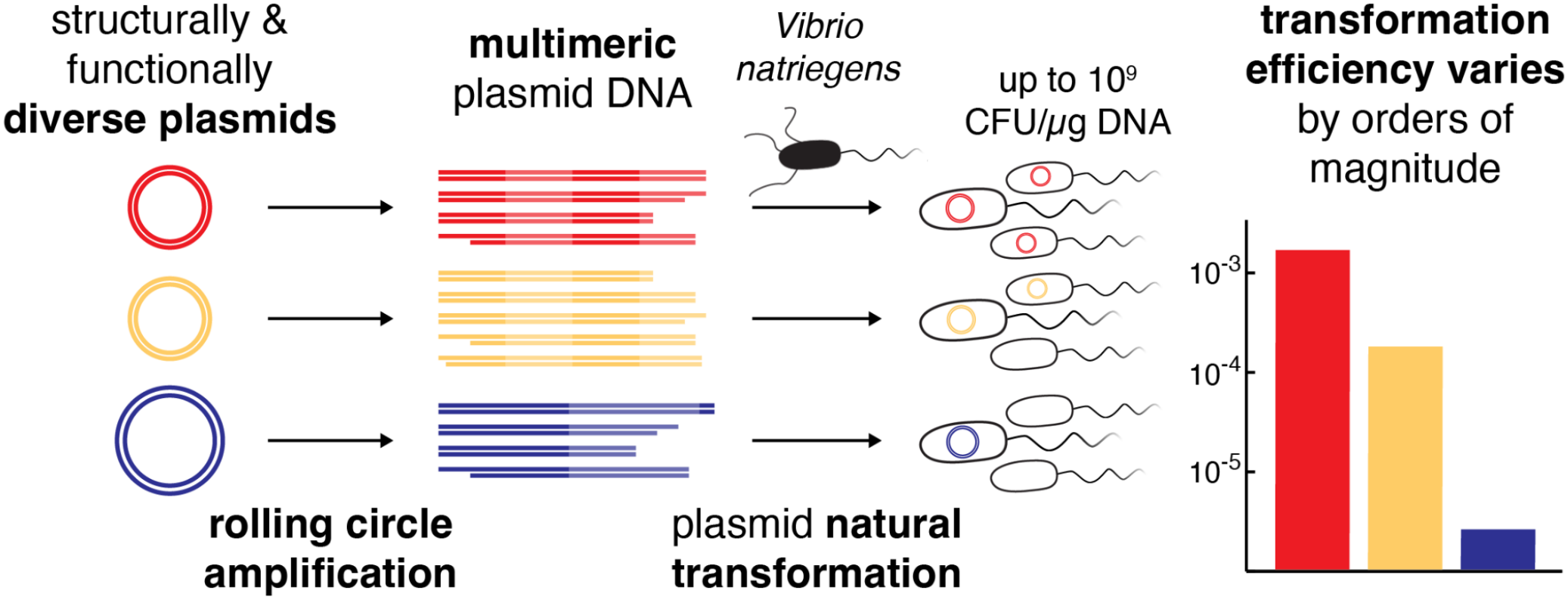

## Introduction

Horizontal gene transfer (HGT) is an important and much-studied phenomenon in which prokaryotes exchange DNA within and between species, with relevance to ecology, evolution, human health, and biotechnology. Natural transformation is the only known HGT mechanism that is carried out solely by the recipient cell, which actively takes up naked environmental DNA and incorporates it into its genetic material (**Figure 1A**).[1–3] Genome natural transformation (GNT) relies on sequence identity between the incoming transforming DNA (tDNA) and a host chromosome to allow recombination and genome modification. Natural transformation can also transfer plasmid DNA, but in this case there is no sequence identity or similarity requirement, allowing plasmids to spread to any host cell that can support their replication. In contrast to GNT, plasmid natural transformation (PNT) has been relatively understudied and remains incompletely understood. Most systematic investigations of PNT have used the Gram-positive naturally competent model organism *Bacillus subtilis*. This system has provided many key insights but cannot capture the full diversity of PNT processes, which clearly differ mechanistically across species.[1–3] In addition, previous studies of PNT have focused on host factors and typically use only 1–2 plasmids with a handful[4–6] of exceptions. As a result, how plasmid sequence affects PNT is poorly understood, whether through effects on DNA structure or function. Investigations have been constrained partly because until recently,[7,8] *B. subtilis* had a very limited range of reported plasmids and organismal engineering focused on genome modification. By contrast, Gram-negative bacteria, though less frequently used for PNT studies, have a rich and diverse plasmid repertoire and tradition of plasmid-based research, making them excellent candidates to fill this gap.

**Figure 1.**
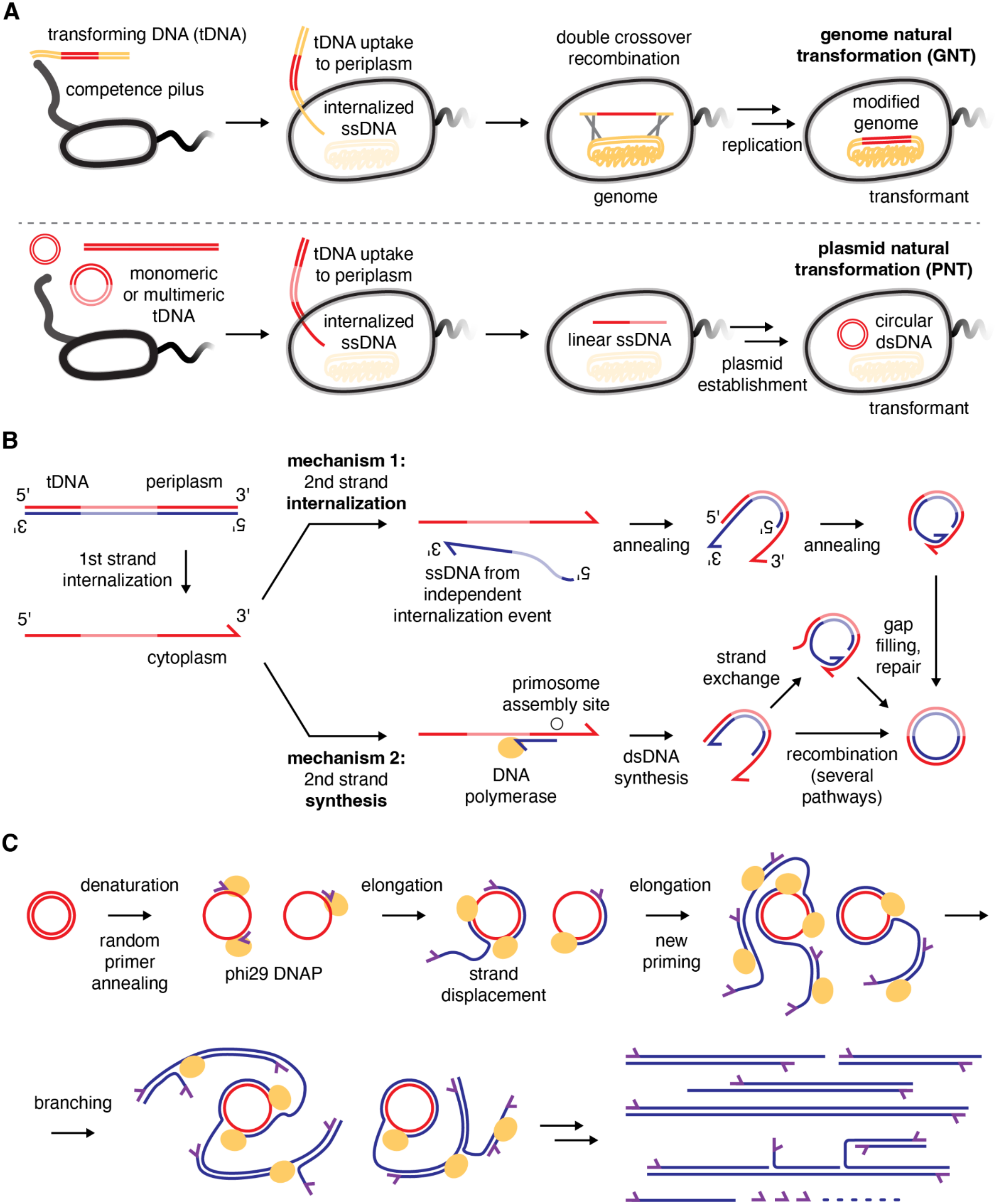
Natural transformation and RCA mechanisms. (**A**) Genome (top) and plasmid (bottom) natural transformation schemes. In GNT, tDNA with sequence identity to the genome (gold) integrates by recombination. In the case of a non-matching region, as shown, two crossover events are required. *V. natriegens* has two chromosomes; only one is shown for clarity. In PNT, plasmid establishment occurs regardless of sequence identity to the genome. (**B**) Proposed mechanisms for plasmid establishment (shown for multimeric tDNA, but versions are also operative for monomer). The illustrated steps are provided as examples but many variations on these pathways are possible. (**C**) Rolling circle amplification. Template plasmid is in red, random primers in purple, and newly synthesized DNA in blue. High processivity allows a circular plasmid template to be copied many times before termination. The strand displacement activity of phi29 DNAP leads to high yield and also branching through subsequent priming events on displaced ssDNA. Final products include a mixture of dsDNA, ssDNA, and branched products of different lengths, as well as residual primers and nucleotides.

*Vibrio natriegens* is an emerging model Gram-negative bacterium and synthetic biology chassis[9–12] that is well positioned as a platform to study PNT. The extremely rapid growth rate and high metabolic capacity of *V. natriegens* make it highly suited to industrial and biotechnology goals.[13,14] Many genetic parts and a variety of plasmids have been validated and characterized for use in *V. natriegens* in the last decade.[10,12,15–22] It is highly naturally competent, standing out among *Vibrio* species,[23] and its competence has been successfully engineered[24–26] and studied at a systems biology level.[27] Genetic studies are facilitated by efficient GNT with CRISPR counterselection.[28] Studies of competence in *V. natriegens* and in its relative, the human pathogen *V. cholerae*, are mutually informative, but *V. natriegens* poses minimal safety concerns and is convenient to work with because of its fast growth and halophilicity. The type strain ATCC 14048 is free of restriction-modification systems[29] and like *V. cholerae*[30] does not require any specific sequences for DNA uptake. We propose that *V. natriegens* is uniquely suitable to studying PNT in Gram-negative bacteria.

There are several models for plasmid establishment during PNT, which must overcome the substantial challenge of converting internalized linear ssDNA to circular dsDNA before replication using the plasmid origin can commence (**Figure 1B**). In nearly all bacterial natural competence mechanisms, one strand of tDNA is imported into the cytoplasm while the other is degraded.[3,31–34] Cytoplasmic plasmid ssDNA must bypass the RecA-mediated search for identical (“homologous”) genomic sequences and enter a different pathway. RecA is not required for PNT in *B. subtilis* or *V. cholerae*[3,35,36] but can enhance transformation efficiency (TE) and is important in *S. pneumoniae* and *Acinetobacter*[37,38] where it may protect incoming ssDNA. In the absence of sequence identity to the genome, dsDNA might be generated by ssDNA annealing with complementary ssDNA originating from a separate internalization of the opposite strand (**Figure 1B**, “mechanism 1”), or by direct synthesis (“mechanism 2”), which would need to initiate at a primosome assembly site or single-strand replication origin.[35,36,39–41] Circularization would then require either a recombination event of some kind or intramolecular annealing of complementary DNA ends. Both possibilities require multiple copies of the plasmid sequence to be present. These copies may be parts of a single multimer, which allows efficient intramolecular recombination.[42] They can also be separate molecules; assembly of phage DNA much larger than the size of a typical single uptake event has been shown in *B. subtilis*, presumably taking place through intermolecular recombination events.[40] The specific events occurring during PNT in *V. natriegens* and other Gram-negative organisms have yet to be clearly established.

Multimerization state of tDNA is a key parameter for PNT mechanism. In *B. subtilis*, only multimeric plasmid DNA is active in PNT.[2,3,43,44] In the Gram-negative *Acinetobacter baylyi*, both monomeric and multimerized plasmid were active in PNT, but multimers gave approximately 10^3^-fold higher transformation;[45] similar results were found in the Gram-positive *S. pneumoniae*.[39] PNT has been reported using miniprepped, presumably predominately monomeric plasmid DNA in *V. cholerae*[23,36,46] and *V. natriegens*[23,25] as well as *in vitro* multimerized plasmid in other *Vibrio spp.*[47–50] In various *Vibrio* species, plasmid monomer was less[49] or similarly[47] effective in PNT compared to plasmid multimers. The dependence of PNT efficiency on plasmid multimerization state has not been assessed in *V. natriegens* or its relative *V. cholerae*.

The influence of plasmid composition, properties, and sequence on PNT efficiency are largely unknown. Foundational studies on PNT mechanism in *B. subtilis* and other Gram-positive bacteria[1,3] used a narrow plasmid repertoire and were constrained by the limited DNA sequencing, synthesis, and molecular cloning methods available at the time. Comparative studies included insertion of genome sequences or direct repeats into plasmids, approaches that made monomeric tDNA active in transformation.[42,51,52] It remains unclear how PNT efficiency might be affected by plasmids’ GC content, secondary structure, presence or absence of sequence motifs, origin, copy number, selection marker, transcriptional activity, or cargo. Understanding how plasmid sequence affects PNT efficiency is important for assessing the contribution of PNT to HGT in nature and for providing design guidelines for synthetic biology, biotechnology, and other applications of PNT in the laboratory.

Creating plasmids with diverse sequences and compositions is now straightforward, and predominately monomeric plasmid can be isolated from *recA^−^ E. coli*. However, preparing multimeric tDNA poses logistical challenges for systematic, quantitative studies that compare plasmids. Multimeric plasmid can be isolated from *recBCD^−^ E. coli* or prepared *in vitro* by digestion and ligation, then isolated by preparative electrophoresis or ultracentrifugation, but these processes are laborious, low-yielding, require large quantities of plasmid, and are difficult to control.[43] Preparative outcomes are likely to vary from plasmid to plasmid, conflating PNT properties with multimer composition.

An alternative way to prepare multimeric plasmid DNA is through *in vitro* rolling circle amplification (RCA), also known as multiple displacement amplification (MDA), using the extremely processive and high-fidelity[53] phi29 DNA polymerase, which can generate large quantities of very high molecular weight DNA *in vitro* (**Figure 1C**).[54–56] Random primers can be used to amplify DNA nonspecifically, making it convenient to carry out parallel reactions on a range of plasmids. RCA-generated multimers (head-to-tail concatemers) have been used in qualitative natural transformation studies in *A. baylyi*[45] and *Streptococcus stutzeri*[57] and showed high TE, as did multimers prepared by overlap extension PCR in *B. subtilis*.[58–60] We reasoned that the RCA process could be rendered sufficiently reproducible to enable quantitative TE studies of multimeric tDNA from diverse plasmid templates. We set out to determine whether, and which, differences in plasmid sequence would affect TE in *V. natriegens*.

## Materials and Methods

### Chemicals and reagents

Sourcing for some chemicals and reagents was previously described[61] and is reproduced here along with information about additional materials.

#### Water

For *in vitro* DNA handling, HyClone water (Cytiva cat. no. SH3053803) was used. Buffers were prepared using 18 MOhm resistivity ultrapure water (Thermo Scientific GenPure Pro UV-TOC, model no. 50131948). Media was prepared using deionized water.

#### Chemicals

Ethidium bromide solution (10 mg/mL, cat. no. E1510), boric acid (cat. no. B7901), lithium acetate dihydrate (cat. no. L6883), DL-dithiothreitol (molecular biology grade, cat. no. D9779), betaine (5 M solution, cat. no. B0300), dimethyl sulfoxiode (cat. no. 276855), and guanidinium hydrochloride (98%, cat. no. 50950) were purchased from MilliporeSigma. Ethylenediaminetetraacetic acid tetrasodium salt (EDTA, cat. no. E57045), Tris (tris(hydroxymethyl)aminomethane) base (cat. no. T60040), Tris-HCl (cat. no. T60040), sodium chloride (cat. no. S23020), agar (bacteriological grade, cat. no. A20030), SOB Broth (cat. no. S25000) and LB Broth (Lennox, cat. no. L24060) were purchased from Research Products International ( rpicorp.com). Carbenicillin (Cb, cat. no. C-103), spectinomycin (Sp, cat. no. S-140), tetracycline hydrochloride (Tc, cat. no. T-101), chloramphenicol (Cm, cat. no. C-105), kanamycin sulfate (Km, cat. no. K-120), and deoxynucleotide triphosphates solution (D-900-10) were purchased from Gold Biotechnology. Agarose (cat. no. EM-2125) was purchased from VWR.

#### Reagents

Q5U Hot Start High-Fidelity DNA Polymerase (cat. no. M0515), USER enzyme (cat. no. M5505), DpnI (cat. no. R0176), BsaI-HFv2 (cat. no. R3733), T4 DNA ligase (cat. no. M0202), ET SSB (cat. no. M2401), exonuclease V (RecBCD, cat. no. M0345), recombinant BSA (cat. no. B9200), and phi29 DNAP (cat. no. M0269) were purchased from New England Biolabs. PhusionU Hot Start High-Fidelity DNA Polymerase (cat. no. F555L) was purchased from ThermoFisher Scientific.

#### Oligonucleotides

Oligonucleotides were purchased from Integrated DNA Technologies (Coralville, IA). Cloning primers were ordered at 25 nmol scale and handled as described.[61] Random heptamers and random hexamers were ordered machine-mixed with phosphorothioate modifications between the 3 3’ bases with the order code (N)NNNN*N*N. RCA primers were resuspended at 1 mM in EB buffer and stored at −20 °C.

### Bacterial strains, antibiotics, and culture media

#### Strains

*E. coli* strains NEB5alpha or Mach1 T1^R^ were used for cloning, propagation, and preparation of plasmid DNA. NEB5alpha was obtained from New England Biolabs (Ipswich, MA) and has the genotype fhuA2::IS2 Δ(mmuP-mhpD)169 ΔphoA8 glnX44 ϕ80d[ΔlacZ58(M15)] rfbD1 gyrA96 luxS11 recA1 endA1 rphWT thiE1 hsdR17. Mach1 T1^R^ was obtained from ThermoFisher Scientific (Waltham, MA) and has the genotype F– φ80lacZΔM15 ΔlacX74 hsdR(rK–, mK+) ΔrecA1398 endA1 tonA. To obtain partially multimeric plasmid, NEB Turbo was used (New England Biolabs), which has the genotype F’ proA+B+ lacIq ΔlacZM15 / fhuA2 Δ(lac-proAB) glnV galK16 galE15 R(zgb-210::Tn10)TetS endA1 thi-1 Δ(hsdS-mcrB)5. The methylation-deficient strain SCS110, an endA^−^ derivative of JM110, was obtained from Agilent Technologies (Santa Clara, CA) and has the genotype rpsL thr leu endA thi-1 lacY galK galT ara tonA tsx dam dcm supE44 Δ(lac-proAB) [F traD36 proAB lacIqZΔM15].

*V. natriegens* strains used or generated in this work are described in **Supplementary File 1**.

#### Glycerol stocks

To prepare a −80 °C glycerol stock of a *V. natriegens* strain, a single colony was picked from LB-25 agar using a sterile toothpick and used to inoculate 1 mL of LBv2-17 medium. Cultures were covered with a breathable seal (Micropore Surgical Tape, 3M, Maplewood, MN, cat. no. 1530-3), and incubated overnight in a 2 mL deep well 96-well plate (Agilent cat. no. 204353-100) at 30°C with shaking at 220 rpm (1.9 cm stroke). To the resulting culture, 333 µL of 60% w/w sterile glycerol was added and mixed. Either 200 µL of the suspension was placed in an EasyStrip Plus Tube Strip (Thermo Scientific, cat. no. AB2000) or 1 mL was placed in a screw-cap cryo vial. Suspensions were slow-frozen and stored at −80 °C.

#### Antibiotic stocks and concentrations

Stocks were prepared as follows: Cb (carbenicillin), 100 mg/mL in 50% ethanol (dissolved in 0.5 volumes water, then absolute ethanol added); Sp (spectinomycin), 100 mg/mL in water; Tc (tetracycline), 10 mg/mL in absolute ethanol; Cm (chloramphenicol), 30 mg/mL in absolute ethanol; Km (kanamycin), 50 mg/mL in water. Stocks were 0.2 µm filter sterilized and stored at −20 °C or −80 °C for longer periods. For use with *E. coli*, all stocks were 1000x. For *V. natriegens*, Cb and Tc were used at the same concentrations as for *E. coli*, while Sp was used at 150 µg/mL (666.7x); Cm at 2 µg/mL (15,000x); and Km at 200 µg/mL (250x). A 2 mg/mL stock of Cm for use with *V. natriegens* (1000x) was prepared by dilution in absolute ethanol.

#### Media

Media was sterilized by autoclaving (125 °C, ≥30 min per L in the largest container) or filtration (0.2 µm aPES membrane, Nalgene cat. no. 565-0020). Solid media for plates was prepared by adding 15 g/L agar. *E. coli* were grown using LB Lennox (10 g/L casein digest of peptone *aka* tryptone, 5 g/L yeast extract, 5 g/L sodium chloride). For *V. natriegens*, LB-25 and LB-27 media contained LB Lennox with an additional 20 or 22 g/L sodium chloride (25 or 27 g/L sodium chloride overall). LBv2-22 (previously described as LBv2)[12,24] contained 20 g/L LB Lennox, 16.9 g/L additional sodium chloride, 4.2 mM KCl, and 23 mM magnesium chloride. This medium was prepared by combining 59.5 g sodium chloride, 70.0 g LB Lennox, 14.7 mL 1 M potassium chloride, 81.0 mL 1 M magnesium chloride, and 3.40 kg deionized water, giving a final volume of 3.5 L at room temperature. LBv2-17 was identical except for containing 5 g/L less sodium chloride (41.7 g sodium chloride in the 3.5 L recipe above).

### Plasmids

Plasmids used in this work are described and sequences given in **Supplementary Table 1**. The Marburg Collection plasmids[22] (pMC) were a gift of Dr. Daniel Stukenberg and Dr. Georg Fritz, originally University of Marburg, (Marburg, Germany) then University of Western Australia (Crawley, Western Australia, Australia). pMMB-tfoX[24] was a gift of Dr. Ankur Dalia, University of Indiana (Bloomington, IN). pTHSSe_43, pTHSSe_46, and pTHSSe_49[62] were gifts of Dr. Christopher Voigt, MIT (Cambridge, MA) *via* Addgene (plasmids #109241, 109244, 109247).

### Cloning

Plasmids were constructed *via* Golden Gate assembly using modular parts from the Vnat Collection[63] / Marburg Collection[22] and in some cases by USER[64–66] assembly. General cloning methods were as previously described.[61] A comprehensive description of all steps involved in cloning, including exact compositions of *in vitro* reactions, all measurements and observations made, and documentation of both successful and unsuccessful attempts, is provided as a pruned CloneCoordinate[61] instance (**Supplementary File 5**).

### Plasmid isolation and *in vitro* amplification

#### Plasmid isolation

Plasmid DNA was routinely isolated from *E. coli* NEB5-alpha or Mach1 (both *recA^−^*), typically from 4 mL cultures in LB Lennox grown for 18–24 hours at 37 °C in 24-well deep well plates with shaking at 225 rpm (1.9 cm stroke), using using the Qiagen Spin Miniprep 2.0 kit (cat. no. 27104) according to the manufacturer’s instructions and eluting in 100 µL EB buffer (10 mM Tris-HCl pH 8.5). Midipreps were carried out on 50 mL LB Lennox cultures grown overnight in 250 mL baffled flasks using the Zymopure II plasmid midiprep kit (Zymo Research, Irvine, CA, cat. no. D4200). Midipreps or maxipreps of selected plasmids were obtained from Genewiz (South Plainfield, NJ) starting from transformation of supplied plasmid DNA.

#### Exonuclease V treatment

In the standard RCA procedure, plasmid was pretreated with exonuclease V (RecBCD, New England Biolabs) to digest linear and ssDNA using the manufacturer’s recommended protocol. Reactions in PCR tube strips contained 2 µg or 75 µL of plasmid DNA, 1x NEBuffer 4, 10 mM ATP, and 200 units/mL RecBCD enzyme and were incubated at 37 °C for 1 hour in a thermocycler with a heated lid, then at 70 °C for 30 min to inactivate the enzyme. Circular dsDNA was diluted with Qiagen buffer PB (≥5 volumes) and isolated using a QiaPrep 2.0 (Qiagen cat. no. 27115) or EconoSpin Mini (Epoch Life Sciences, Sugar Land, TX, cat. no. 1910) spin column, or the Qiagen MinElute kit (cat. no. 28004) or EconoSpin Micro column (Epoch Life Sciences cat. no. 3010), washing with Qiagen buffer PE (750 µL), and eluted in 50 or 30 µL EB buffer. Plasmid DNA was stored at 4 °C.

#### Rolling circle amplification (RCA)

Multimeric plasmid DNA was generated via rolling circle amplification using a procedure adapted from Dean et al.[56] An annealing mixture (15 or 50 µL) was prepared contained 4 ng/μL plasmid DNA (in EB buffer to hold composition constant), 100 µM random primer heptamers (or hexamers, as indicated, see **Supplementary File 2**), 30 mM NaCl, and 10 mM Tris-HCl, pH 8.5. The annealing mixture was incubated at 90°C for 4 minutes in a thermocycler with a heated lid. For RCA, 3.75 μL of the annealing mixture was combined with 11.75 μL of a premix to give a 15 μL reaction in a PCR tube strip containing 1 ng/μL plasmid DNA, 25 µM primers, 100 µg/mL BSA or recombinant serum albumin, 1x phi29 DNAP buffer (New England Biolabs cat. no. B0269), an additional 7.5 mM NaCl and 2.5 mM Tris-HCl, 0.2 mM each dNTP, 150 units/mL phi29 DNAP, and HyClone water. The mixture was incubated at 30°C for 17 hours in a thermocycler with a heated lid, then at 65°C for 10 minutes to inactivate the enzyme.

The same day, the reaction was diluted 10-fold by addition of 135 µL of 2 mM EDTA, 10 mM Tris-HCl pH 8.5 to prevent degradation of DNA upon storage. This sample was affixed securely with masking tape to the head of a BV1000 Vortex Mixer (Benchmark Scientific Inc., Edison, NJ) and vortexed at maximum speed for 2 minutes (or other times as indicated, **Figure 3**). 2 µL of the solution was removed and added to 198 µL of 2 mM EDTA, 10 mM Tris-HCl pH 8.5, capped and vortexed for 2 sec, then both dilutions were stored at 4 °C. Each time RCA samples were used, the tube strips were vortexed for 3 sec, then spun briefly at 2200 x g before opening.

Variations on this procedure (**Figure 3**) changed the plasmid DNA concentration in the annealing mixture; phi29 DNAP units in the RCA; RCA incubation time; vortexing time; or sampling as indicated. Added or removed components replaced or were replaced by water or 10 mM Tris-HCl pH 8.5 as appropriate. During procedure development, plasmid minipreps were used directly without exonuclease treatment.

### DNA analysis

#### Agarose gel electrophoresis

1% agarose gels were prepared in 10 mM lithium acetate borate buffer (prepared from a 25x stock containing 250 mM boric acid and 250 mM lithium acetate)[67,68] containing 5 µg/mL ethidium bromide and run at 250 V for 30 min in a HR-2525 High-Resolution/High-Throughput Electrophoresis Box (IBI Scientific cat. no. IB57000) containing the same buffer. Gels were imaged using a SynGene G:Box system with UV transillumination.

#### Spectrophotometric DNA quantification

DNA concentration was determined spectrophotometrically using a Biotek Synergy H1 plate reader fitted with a BioTek Take3 plate (Agilent Technologies, Santa Clara, CA), or with a Thermo Scientific NanoDrop 2000 Spectrophotometer, according to the manufacturer’s instructions.

#### RCA dsDNA quantification

Concentrations of dsDNA in unpurified RCA samples were measured using the Promega QuantiFluor ONE dsDNA System (Promega, Madison, WI, cat. no. E4870) according to the manufacturer’s instructions. Briefly, 1–10 μL of diluted RCA was incubated with 200 μL QuantiFluor ONE dsDNA Dye for 5 minutes at room temperature, protected from light. A blanked and standardized Quantus Fluorometer (Promega cat. no. E6150) was used to measure the dsDNA concentration in the RCA sample. Quantification assays were conducted at least in duplicate and data from 10x and 1000x dilutions were combined.

#### Sequencing

Plasmid constructs from cloning were sequence verified with Plasmidsaurus Whole Plasmid Sequencing (Oxford Nanopore, R10.4.1). Plasmid mixtures isolated from *V. natriegens* transformants were submitted to the low-copy Whole Plasmid Sequencing service. Target plasmid sequences were assembled by Plasmidsaurus from reads of mixtures based on alignment to supplied references. Multimerization was assessed using the Plasmidsaurus read length analysis results as reported by the provider. For RCA sequencing, 1 µg of RCA DNA was digested with 200 U/mL BsmBI at 55 °C for 20 min, heat treated at 80 °C for 20 min, then PCR purified as described above (*Exonuclease V treatment*) and submitted to the Plasmidsaurus Premium PCR sequencing service.

#### Automated electrophoresis

RCA samples were analyzed using the Genomic DNA ScreenTape kit on a TapeStation 4150 instrument (Agilent Technologies). Genomic DNA reagents (Agilent cat. no. 5067-5365) were allowed to equilibrate at room temperature for 30 minutes before use. The Genomic DNA ScreenTape (Agilent cat. no. 5067-5365) device was flicked and inserted into the ScreenTape nest. 10 µL of Genomic DNA sample buffer was added to each well in two tube strips. In contrast to the manufacturer’s protocol, the DNA ladder was not vortexed prior to use, since we found that vortexing consistently led to degradation of the 48 kbp ladder band. 1 µL of DNA Ladder was added to position A1 of the tube strip, and 1 µL of the DNA samples was added to each corresponding well. The tube strips were capped and centrifuged for approximately five seconds at 2200 x g, then loaded in the instrument. Data was analyzed using the software supplied by the manufacturer (TapeStation Software Revision 5.3).

### Artificial transformation

#### Electrocompetent cell preparation

Electrocompetent *V. natriegens* cells were prepared following, with some modifications, a protocol developed by Tschirhart *et al.* (manuscript in preparation) adapted from their previously published procedure.[69] Strains were streaked from glycerol stocks onto LB-25 agar plates and incubated at 30°C overnight. A single colony was inoculated into 1 mL LBv2-17 medium supplemented with appropriate antibiotics and grown overnight at 37°C with shaking at 225–250 rpm. The overnight culture was diluted approximately 1:50 into fresh LBv2-17 medium in a 250 mL baffled flask (≥1.5 mL per desired aliquot) and incubated at 37°C with shaking at 225–250 rpm until the OD_600_ reached 0.4–0.6 (approximately 1.25 hours), measured using a Thermo Scientific GENESYS 10 UV-Vis Spectrophotometer. Cells were harvested by centrifugation at 5,000 x g for 6 minutes (maintained at 22 °C). The supernatant was discarded and cells were resuspended in 1 mL of wash buffer (680 mM sucrose, 7 mM potassium phosphate, pH 7.0 adjusted with KOH, filter sterilized). The washing steps were repeated twice. Cells were resuspended in wash buffer at a final volume of no more than 1/50th of the initial culture volume. In contrast to the previously published procedure, all steps starting with centrifugation were conducted at room temperature. Cells were used immediately for electroporation.

#### Electroporation

100–300 ng of plasmid DNA was added to 30 μL of prepared cells at room temperature. The DNA-cell mixture was transferred to a 1 mm gap electroporation cuvette and electroporated using a BTX Electro Cell Manipulator 600 system at 900 V and 50 µF with 72 Ω resistance. The average time constant was approximately 2.2 ms. Following electroporation, the cuvette was immediately flushed with 1 mL of room temperature Brain Heart Infusion Broth (Research Products International, 37 g/L) with added v2 salts (204 mM NaCl, 4.2 mM KCl, 23.14 mM MgCl2) and 680 mM sucrose, then transferred into 1.5 mL microcentrifuge tubes. Cells were recovered by incubation at 37°C with shaking at 225–250 rpm for approximately 1.5 hours. The culture was centrifuged at 3,000 x g for 6 minutes (maintained at 22 °C), and all but ∼50 µL of supernatant was decanted. The pellet was resuspended and the whole volume was plated on LB-25 agar plates containing the appropriate antibiotics and incubated overnight at 37 °C. Successful transformations typically yielded 10–100 colonies.

#### Chemically competent cell preparation

Chemically competent cells were prepared as described.[22] Strains were streaked from glycerol stocks onto LB-25 agar plates and incubated at 30°C overnight. A single colony was inoculated into 1 mL LBv2-17 medium supplemented with appropriate antibiotics and grown overnight at 37°C with shaking at 220 rpm. The following day, 125 mL of pre-warmed LBv2-17 medium in a 1 L baffled flask was inoculated to a final OD_600_ of 0.01 and incubated at 37°C with shaking at 200 rpm until the culture reached an OD_600_ of 0.5–0.6. The culture was then transferred to pre-chilled 50 mL conical tubes and incubated on ice for 10 minutes, followed by centrifugation by 3000 x g for 10 minutes at 4°C. The supernatant was discarded, and the cell pellets were resuspended in 40 mL of ice-cold TB buffer (10 mM PIPES, 15 mM CaCl_2_, 250 mM KCl, pH 6.7 adjusted with KOH, then supplemented with 55 mM MnCl_2_ and filter sterilized). After another 10 minute incubation on ice, cells were centrifuged again, and the pellets were resuspended in 5 mL of ice-cold TB buffer. The resuspended cells were pooled into a single 50 mL conical tube and 350 µL of dimethyl sulfoxide (DMSO) was added. Following a final 10 minute incubation on ice, 50 µL aliquots were slow frozen and stored at −80°C until use.

#### Chemically competent cell transformation

0.5–10 µL of plasmid DNA was added to an aliquot of competent cells thawed on ice and incubated for 30 minutes. Cells were then heat shocked at 42°C for 45 seconds using a thermocycler and immediately returned to ice for an additional 10 minutes. Cells were recovered in 1 mL of pre-warmed LBv2-17 medium and incubated at 37°C with shaking at 225 rpm for 1 hour, then the entire transformation was plated as described above (*Electroporation*). Successful transformations typically yielded 1–20 colonies.

### Natural transformation

To prepare naturally competent *V. natriegens*, a glycerol stock of the appropriate strain was used to inoculate 5 mL of LBv2-17 containing 100 µM IPTG and appropriate antibiotics in a 50 mL conical tube fitted with a sterile foam plug. Tubes were incubated for 14–20 h at 30°C upright with shaking at 220 rpm (1.9 cm stroke).

Transformation mixtures were assembled in 1.5 mL Eppendorf tubes and contained 350 µL of Instant Ocean Salts (prepared at 28 g/L, then sterile filtered; see text), 3.5 µL of overnight culture, 0.35 µL of 100 mM IPTG, and, typically, 2 µL of tDNA (see **Supplementary File 2** for exact compositions). Mixtures were capped, inverted to mix, and incubated statically at 30°C for 4 hours (or other times as indicated for **Figure 4E**). Following incubation, 1.00 mL of LBv2-17 was added and tubes were mixed by inversion at 33 rpm in a Rotoflex Tube Mixer (Research Products International) for 1.5 h (or other times as indicated for **Figure 4F**) at 30 °C.

### CFU determination

Transformation mixtures were plated on LB-25 agar containing the appropriate antibiotics to select for any plasmid(s) present (s438 contains a genome-integrated Km^R^ cassette but Km was not typically used with this strain). Each 125 mm square Petri dish (Alkali Scientific, Fort Lauderdale, FL, cat. no. PD0125) contained 25–35 mL agar. Plates were left uncovered for ∼1–5 hours after pouring and before use to dry the surfaces.

Track plating was used to quantify total CFU and transformant CFU for TE > ∼10^-5^.[70] In this method, 10-fold serial dilutions were made using every other column of a 96-well PCR plate (10 µL of previous dilution added to 90 µL LBv2-17) with a Rainin E8-200XLS+ multichannel electronic pipette. The serial dilution program was used with the following parameters: volume = 10 µL; aspiration = 8; dispense speed = 8; mix volume = 50 µL; mix cycles = 5. Every other channel of a 12-channel multichannel pipette was used to aspirate 10 µL from 5 consecutive serial dilutions chosen based on the expected CFU counts. The diluted cells were applied near the top edge of a square plate and the same tips used to repeat the process for 2 additional replicate plates. Each plate was then tilted vertically to allow droplets to flow downward; before liquid reached the bottom of the plate, the plate was reversed and liquid flowed in the opposite direction, ultimately spreading across a uniform line. The same process was repeated using 3 plates selective for transformants. Plates were placed open in front of a Bonsai HEPAFLOW-12 horizontal laminar flow hood (Midwest Grow Kits, Woodstock, IL, cat. no. FL1) for several minutes until fully dried, then covered and incubated at 37 °C overnight. CFU were quantified by counting colonies along each dilution track, correcting for dilution factor and averaging across replicate plates. Dilutions containing 20–200 colonies were used for quantitation (**Figure 4C**).

For expected TE ≤ 10^-5^, 100 µL of undiluted recovery mixture was transferred to transformant-selective circular 100 mm agar Petri dishes in triplicate and spread over the entire plate using 8-12 sterile glass beads (Zymo Research cat. no. S1001). Beads were removed and plates were dried, incubated, and counted as described above.

### Growth and fluorescence measurements

Growth and fluorescence of *V. natriegens* transformants were measured during exponential growth in liquid culture using a plate reader assay. Colonies were picked using sterile toothpicks and used to inoculate 1 mL LBv2-17 in 96 well deep-well plates containing the appropriate antibiotics to select for plasmid(s). Cultures were covered with a breathable seal (Micropore Surgical Tape, 3M, Maplewood, MN, cat. no. 1530-3) and incubated overnight at 30 °C with shaking at 225 rpm (1.9 cm stroke). The next day, cultures were diluted 1000x into fresh LBv2-17 containing antibiotics and transferred to a black Costar 96-well clear bottom plate (Corning, Corning, NY, cat. no. 3631). The plate was placed in a Biotek Synergy H1 plate reader (Agilent Technologies) and incubated at 30 °C with double orbital shaking (567 cpm, 3 mm stroke) for 4 out of every 12 minutes. Optical density at 700 nm[71] (to avoid interference from mCherry absorption) and mCherry fluorescence (excitation, 583 nm; emission, 613 nm) was measured every 7 minutes.

The Welly tool[72] was used to process growth curves and extract maximum average growth rates (µ) and lag phase times. Welly calculates µ_max_ as the slope of the natural log of OD *vs.* time plot using a 5-point window. No blank subtraction was used. Outlier biological replicates were removed from averages and assessed separately (see **Figure S4** and **Supplementary File 3**).

The OD-normalized mCherry expression of each biological replicate was determined using the average across a 3-point window centered at the time-point closest to when µ_max_ occurred for that replicate. Both OD_700_ and mCherry fluorescence were corrected by subtracting the values for the media-only blank well with a floor of zero. Raw data and processing are in **Supplementary File 3**.

### *V. natriegens* transformant plasmid sequencing and multimerization assessment

*V. natriegens* transformant colonies were picked using sterile toothpicks and streaked onto fresh selective agar plates. The same toothpick was then used to inoculate 1 mL of selective LBv2-17 or LB-25 in a 96-well deep well plate (Agilent cat. no. 204353-100). Cultures were covered with a breathable seal (Micropore Surgical Tape, 3M, Maplewood, MN, cat. no. 1530-3) and incubated overnight at 37 °C with shaking at 225-250 rpm (1.9 cm stroke). The next day, 80 µL of the overnight culture was added to 4 mL of LBv2-17 or LB3-25 containing the appropriate antibiotics in a 24-well deep well plate (Agilent cat. no. 202061-100) and grown at 37°C with shaking at 225-250 rpm for approximately 5 hours. Cells were collected and plasmid DNA was isolated using the Qiagen Spin Miniprep 2.0 kit (cat. no. 27104) according to the manufacturer’s instructions and eluting in 50 µL EB, then sequenced as described above. This plasmid isolate was considered to come from a primary transformant colony (0 restreaks). The same steps were repeated, starting from the restreaked agar plate, for up to 6 successive restreakings. Cells were not restreaked to single colonies but instead grown as a patch (lawn) on each new selective plate, the center of which was used as inoculum for inoculation/restreaking.

### Statistical analysis

GraphPad Prism version 11.2.0 (337) or Google Sheets were used for statistical analysis. A significance level threshold of alpha = 0.05 was adopted for all tests. The significance of correlation was evaluated by carrying out simple linear regression and testing for significance of the slope. Fitted parameters were compared between conditions by t-tests based on their standard errors. For some Figures that compare experimental conditions (**Figures 3, 4A, 5, 6B, 6C, and 7**), mean values were compared pairwise across all conditions assuming different standard deviations using the Brown-Forsythe and Welch ANOVA method with Dunnett’s correction for multiple comparisons. For others (**Figure S3, 4B, 6A**), only selected pairwise comparisons were carried out in the same way, as specified in the captions. In **Figure 6C**, data from the same transformation mixture were analyzed as repeated measures (RM one-way ANOVA with the Geisser-Greenhouse correction) and all means were compared. Raw data can be found in **Supplementary File 2** and Prism files for all Figures, including detailed statistical analysis results, are in **Supplementary File 6**. Data processing and calculations are shown in **Supplementary File 7**.

For **Figure 4C**, relative standard error of TE (where TE is the ratio of transformant CFU colony counts to total CFU colony counts, adjusted by their dilution factors) was calculated as if each colony count on the x-axis were obtained for both transformant and total CFU. Therefore, since the relative error of TE is given by the root sum square of the individual colony count errors, its value at each x-axis position is the average colony count standard error of the mean at that position multiplied by the square root of 2.

### Manuscript preparation

Author contributions were assigned using CRediT, the Contributor Roles Taxonomy and the Tenzing tool.[73] No large language models or other generative AI tools were used in conducting this research or in any aspect of preparing the manuscript. Figures were generated using GraphPad Prism version 11.2.0 (337) or Adobe Illustrator 29.8.1.

## Results

### Plasmid natural transformation efficiency in *V. natriegens* is influenced by DNA multimerization state

We began by assessing the transformation efficiency (TE) of monomeric plasmids in *V. natriegens*. We transformed up to 1 µg of several diverse plasmids, isolated as >99% monomeric DNA from *E. coli*, into naturally competent *V. natriegens* ATCC 14048 bearing pMMB67EH-tfoX(Vc) (strain TND1964, s68) according to the published procedure and plated serial dilutions of the recovery mixture.[24] We calculated TE as the ratio of colony forming units (CFU) with the plasmid-encoded antibiotic resistance to the total CFU. We were unable to obtain TEs above 10^-4^ (**Supplementary File 2**, **data1647–data1650**) even with 1 µg monomeric plasmid (≤3000 CFU/µg) and reproducibility was poor (**data not shown**). The extracellular nuclease Dns has been described as reducing artificial[22] transformation efficiency (and under some circumstances natural transformation efficiency in *V. cholerae*)[74–76] and interfering with plasmid isolation[12] so we replaced it[24] with a kanamycin resistance cassette to give s438. We tested plasmid monomer TE extensively using this strain, but found it remained low and variable and failed to show a clear dose-response relationship (**Figure 2**). However, when we tested a plasmid miniprep isolated from the recA^+^ *E. coli* NEB Turbo strain which had substantial dimer content (20 mol%), we obtained among the highest TE values so far (**Figure 2, black points**). This suggested that highly multimerized tDNA could further increase TE.

**Figure 2.**
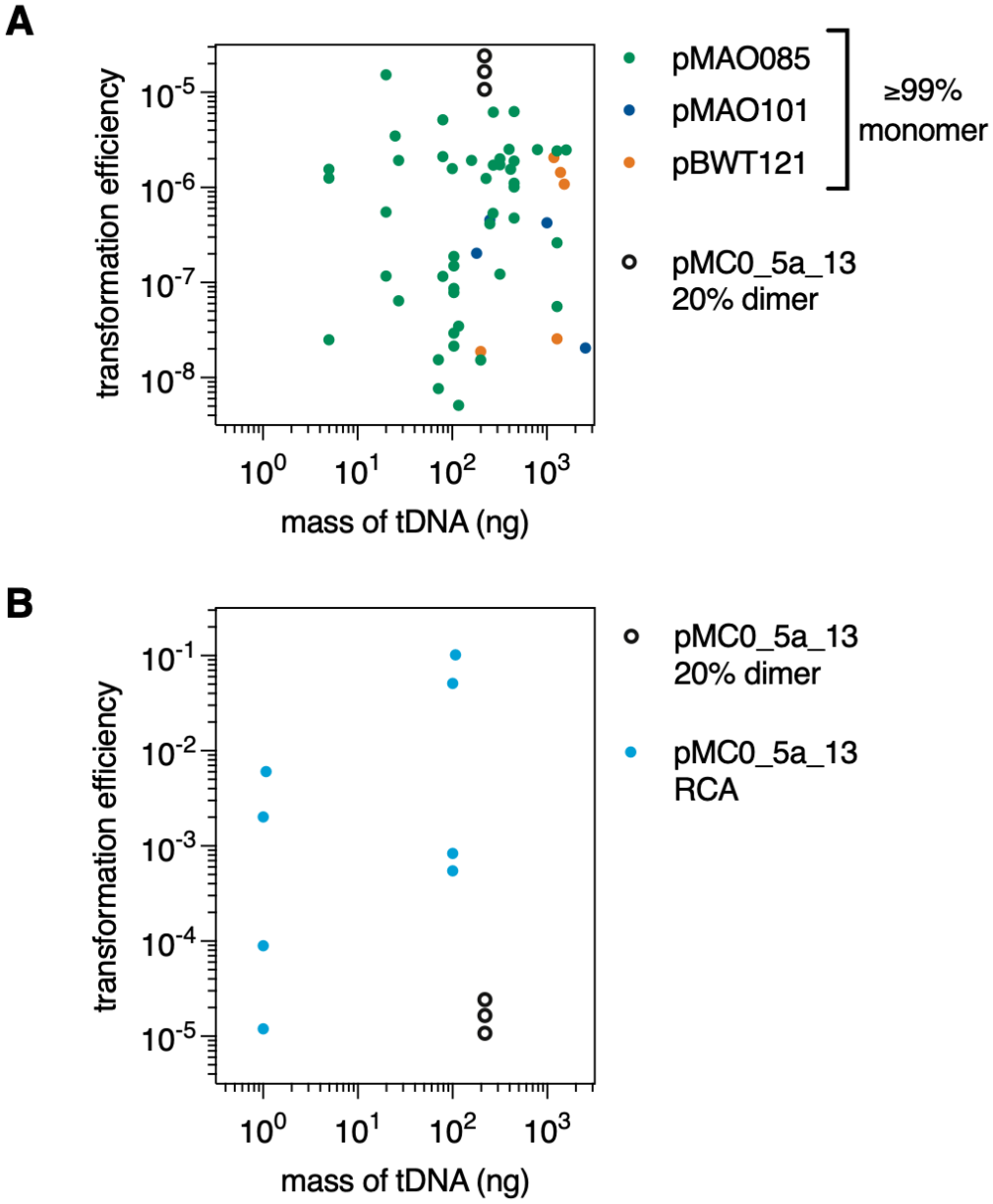
Multimerization of transforming DNA increases transformation efficiency. (**A**) Transformation efficiency of selected monomeric or partially multimeric plasmids. Measurements for pMAO085 represent 11 independent minipreps of tDNA measured across 13 experiments. Measurements for pMAO101 and pBWT121 used 3 independent minipreps of tDNA and 2 experiments. pMC0_5a_13 was measured 3 experiments from a single miniprep, which was 20.3 mol% dimer, 0.1% 3-mer, and 0.4% 4-mer, with the balance monomer by nanopore sequencing. Transformations were carried out in s438 except when using pMAO101, when s624 was used (see Figure 5). Slope was not significant for linear fits to any data set. **(B)** Transformation efficiency of RCA tDNA. The data points for 20% dimeric plasmid are reproduced from (A) for comparison. TE of 43 ng (10^1.6^) of 100.0% monomeric pMC0_5a_13 was below the limit of detection, <8×10^-7^ (**Supplementary File 2**, **data1675**).

To avoid the logistical challenges involved with obtaining plasmid DNA with defined and homogeneous multimerization states by isolating it from *E. coli*, we turned to randomly primed rolling circle amplification (RCA), which can produce very high molecular weight DNA *in vitro*. We hypothesized that if the large majority of each DNA sample was of very high molecular weight, heterogeneity or sample-to-sample differences in molecular weight distribution might not affect TE. This would allow unbiased comparison of multimeric tDNA for a variety of plasmids.

We adapted a published RCA procedure[56] using phi29 DNA polymerase (phi29 DNAP, New England Biolabs) primed by random heptamers having two phosphorothioate modifications at the 3’ end to reduce degradation arising from phi29 DNAP exonuclease activity (see Methods). We aimed for a modest degree of amplification to limit branching by starting reactions with 1 ng/µL plasmid template and omitting pyrophosphatase,[56] limiting total turnovers.

When we used RCA-generated multimers to transform *V. natriegens*, we found dramatic increases in TE compared to similar masses of partially multimeric plasmid (**Figure 2B**). The TE of RCA tDNA was comparable to that previously reported for GNT of cassettes flanked by 3 kb sequence identity to the genome.[24] We confirmed plasmid establishment as an independent replicon by isolation and sequencing of plasmid DNA (see below) (**Supplementary File 1**; **Supplementary Table 2**). The high TE of RCA tDNA appeared to be due to multimerization rather than being a property of the amplification method itself (for example, due to lack of methylation or other epigenetic modifications in the amplicon). Comparable amounts of linear, full-length plasmid amplified by PCR gave no transformants, with or without 55 bp of repeated sequence at the ends **(Figure S1; Supplementary File 2 data750-data753, data1574-1575**; TE < 10^-7.6^) and unmethylated plasmid isolated from a dam^−^ dcm^−^ *E. coli* strain (SCS110, Agilent Genomics) (**data not shown, m2505 10^-4^ > TE > 10^-5^** with 5.9 mol% dimer and 0.4% tetramer) did not give higher than expected TE. We therefore set out to develop a robust and quantitatively reproducible RCA procedure to support comparative study of plasmid effects on TE.

### Rolling circle amplification is a scalable and reproducible approach to provide highly multimeric plasmid DNA *in vitro*

We next assessed RCA reproducibility using TE as a readout. We supplemented TE data with concentration measurements using a dsDNA-specific dye binding assay, allowing us to avoid purifying the RCA samples and thereby potentially altering their compositions (see Methods). To examine the molecular weight distribution of RCA multimers, we used automated electrophoresis with an Agilent TapeStation instrument and genomic DNA ScreenTapes, which can reliably quantify DNA size up to 15 kbp and give a more qualitative measurement up to 60 kbp.[77]

While our initial RCA process gave high TEs, it showed very poor reproducibility (**Figure 3A, no vortex condition**). Undiluted RCA solutions were often viscous and difficult to pipette accurately. We also found that TE of multimeric tDNA declined during storage at 4 °C on a time scale of weeks (**data not shown**) despite heat inactivation of phi29 DNAP at 65 °C for 10 minutes per the manufacturer’s instructions, meaning we could not hold tDNA batch constant across experiments without adding storage or purification steps.

**Figure 3.**
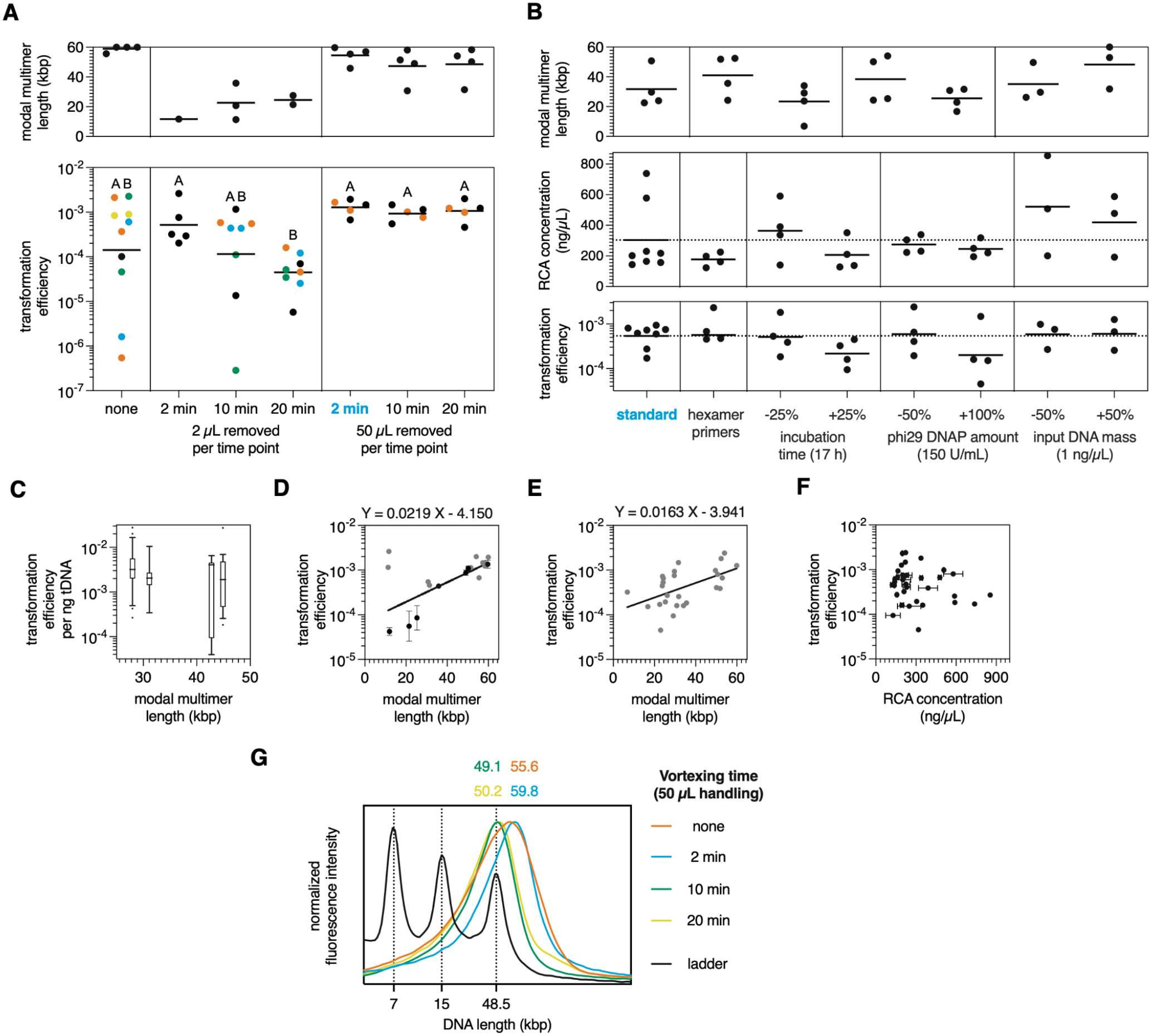
RCA procedure development. Transformation efficiency was measured with s438 using 2 µL of RCAs. Multimer lengths were assessed using Agilent TapeStation electrophoresis with the Genomic DNA ScreenTape. Points shown at 60 kbp have modal multimer length above the dynamic range of the ScreenTape. (**A**) RCA vortexing variation. RCAs are of pJJL001. Points in black represent distinct RCAs, while points sharing a color represent repeat transformations of the same RCA. Bars show the mean value. Other than vortexing, all conditions use standard RCA parameters. Vortexing was carried out in 200 µL capacity tube strips. The initial volume of the RCA mixture at the start of vortexing was 150 µL, so that 2 µL removal at each time point meant continued vortexing of 148 µL or 146 µL volumes, while 50 µL removal meant continued vortexing of 100 µL or 50 µL volumes. Bars show the mean value. Letters indicate results of multiple pairwise ANOVA comparisons between group mean values. Groups that share a letter do not have a significant difference in mean. (**B**) RCA procedural parameter robustness testing. Parameters for RCA of pMAO085 were systematically varied, as indicated, compared to the standard condition at left (heptamer primers, 17h incubation, 150 units/mL phi29 DNAP, 1 ng/µL input DNA mass). Concentrations are the mean of at least 2 measurements. Bars show the mean value. Concentrations and transformation efficiencies are not significantly different between conditions. (**C**) Plot of TE vs. modal multimer length for RCAs generated under standard conditions. Repeated TE measurements are shown for 4 standard condition RCAs (n=8, 19, 8, and 27 from left to right) normalized by tDNA mass. Box and whisker plots show lines at the mean, boxes from 25th to 75th percentiles, bars from 10th to 90th percentiles, and dots for the remaining values. There is no significant correlation between normalized TE and modal multimer length. (**D, E**) Plots of transformation efficiency vs. modal multimer length for the data in panels A and B respectively. Each point represents a unique RCA. Points in black represent average TE from multiple measurements; error bars represent standard error of the mean. Points in gray represent single TE measurements. Slopes of linear fits are both significant (p = 0.018 and 0.0049). (**F**) Plot of transformation efficiency vs. concentration for the data in panel B. Each point represents a unique RCA. TEs were measured once. Error bars represent standard error of the mean for samples with n ≥ 2 measurements. See **Supplementary File 2** for complete information. The correlation between TE and RCA concentration is weak (R^2^ = 0.06) and barely significant (p = 0.051). (**G**) Representative electropherograms for RCAs. Traces are for samples from panel A (**p315–318**, **Supplementary File 2**). Each trace is internally normalized. Modal (peak) molecular sizes in kbp based on calibration to the ladder using the manufacturer’s software are shown above the plot, corresponding to data points at the top of panel A.

We addressed both homogeneity and storage stability issues using a combination of controlled vortex mixing and dilution in EDTA-containing buffer. We theorized that despite heat inactivation, residual exonuclease activity from phi29 DNAP might be degrading tDNA during storage at 4 °C. This could be controlled by chelation of the enzyme’s magnesium cofactor. Indeed, ≥10-fold dilution with buffer containing 2 mM EDTA maintained the TE of RCA mixtures for >2 years of storage at 4 °C (**Figure S2**).

We tested mixing and dilution procedures to identify conditions that would preserve high molecular weight multimers and be robust toward differences in equipment or mixing times. Even brief vortex mixing was effective at providing homogeneous tDNA (as judged by TE reproducibility) (**Figure 3A**). Extended vortexing had no impact provided the solution volume was well under half the tube capacity during vortexing. For samples vortexed in fairly full tubes (2 µL removed per time point), TE dropped with increasing vortexing time (**Figure 3A**), perhaps due to shifts in molecular weight distribution to lower sizes (**Figures 3A and 3D**). We adopted 2 minute vortexing as our standard procedure.

We next assessed robustness of the RCA procedure toward variations in input DNA concentration, incubation time at 30 °C, and phi29 DNAP concentration, observing a modest but not significant reduction in TE and concentration for prolonged incubation or excess phi29 DNAP, consistent with a role for exonuclease activity in DNA degradation (**Figure 3B**). We measured TE at a constant volume (2 µL) of each RCA; under these conditions, variability in both parameters meant measured RCA concentration was not significantly correlated with measured TE (**Figure 3F**). RCA of 1 ng/µL initial concentration of various plasmid templates typically gave 140–273 ng/µL (middle 50% of values; median 186 ng/µL) dsDNA amplicon after overnight incubation, representing 36–70% of the theoretical yield from dNTPs (**Supplementary File 2)**. We obtained similar results using a commercial kit (Cytiva TempliPhi; **data not shown**).

Quantitative electrophoresis of RCA tDNA showed unimodal distributions for material which entered the capillary, with relatively high polydispersity and concentrated at high molecular weight (**Figure 3G** and **Supplementary File 8**). Substantial signal was also detected in the wells across all samples, which may be due to presence of very high molecular weight DNA, aggregation/precipitation, and/or the branched structures characteristic of RCA (**Figure 1C**) (Agilent Technologies Electrophoresis/Genomics technical support, personal communication). We summarize the size distributions of the electrophoretically migrating DNA by giving the apparent mode (peak) multimer length in kbp **(Figure 3**) but note that these values tend to be past the rated quantitative sizing range of the assay (≤15 kbp), so small mobility shifts give large changes in apparent size. Assuming all double-stranded amplicons incorporate the absolute minimum of two random primers per molecule with no primer degradation by the phi29 enzyme, our typical amplicon concentration range of 140–273 ng/µL would correspond to an average multimer length of 10–41 kbp for double-stranded DNA based on primer stoichiometry. Many samples fell within or above this range (**Figure 3**) in line with the highly processive activity of phi29 DNAP.[56]

For both the vortexing variation data set (**Figure 3D**) and the procedural parameter variation data set (**Figure 3E**), there was a significant positive correlation between TE and apparent multimer length (R^2^ = 0.42 and 0.28 respectively). However, the y-intercepts of both regression lines were well above the TEs we observed with monomeric plasmids (**Figure 2A**). The vortexing variation samples are more likely to accurately represent the dependence of TE on multimer length since the RCA parameter variations may conflate differences in multimer length with other changes in RCA composition.

We measured apparent multimer length distributions for 19 independently prepared RCAs generated using our standardized procedure. Modal multimer length was 24 kbp for 2 of 19 samples we measured (**Supplementary File 2 p401, p429, p451, p482, p506, p507, p1127, p1130, p1131, p1132, p1133, p1135, p1136, p1154, p1207, p1208, p1209, p1210, p1211**), while all the rest were >40 kbp. The linear fitted models from procedural development (**Figure 3D and 3E**) would predict a difference in TE of at most 2.7-fold for RCAs between 40 and 60 kbp. Moreover, we found no significant correlation between TE and modal multimer length for RCA samples generated using our standardized procedure and transformed repeatedly (**Figure 3C**). We therefore conclude that our standardized RCA method produces high enough molecular weight DNA to minimize the dependence of observed TE on multimer length distribution, at least for the plasmid template tested.

Because randomly primed RCA is not specific to circular templates, any DNA in the input may also be amplified alongside full-length plasmid, for example *E. coli* genomic DNA fragments that appear as miniprep contaminants. To remove linear and single-stranded DNA fragments from the input DNA, we pretreated it with Exonuclease V (RecBCD) followed by spin column purification. Samples treated this way gave RCAs with similar concentration and TE to those with untreated input DNA across two different plasmids (**Figure S3**). Although we did not observe statistically significant effects from exonuclease template pretreatment, we adopted it as a general practice to avoid any possible effects from miniprep genomic DNA content.

### Transformation efficiency with RCA plasmid multimers can be measured quantitatively

We next set out to use RCA tDNA to obtain reproducible measurements of PNT TE in *V. natriegens*. The published procedure for *V. natriegens* competence induction and transformation we initially adopted was developed with genomic transformation cassettes[24] and used for GNT in multiple laboratories.[21,22,25,27,28,63,78,79] Briefly, in the original procedure, an overnight culture is grown in LBv2 medium at 30 °C for 1–8 hours in a roller drum and competence is induced with IPTG. Bacteria are diluted into Instant Ocean salts containing IPTG and tDNA and incubated statically at 30 °C for 5 hours, then LBv2 is added and cultures are shaken for 1–2 hours, followed by plating. Few measurements using this procedure have been reported for PNT[23,27] and none of these specified the use of plasmid multimers. We therefore set out to assess and optimize the robustness and reproducibility of the transformation procedure in general, and aimed to identify parameters that might be important for PNT with RCA tDNA in particular.

Recent reports find that while *V. natriegens* tolerates high concentrations of sodium, optimal growth rates occur at or below 17 g/L sodium chloride (300 mM), lower than previously reported[80–82]. The previously described LBv2 medium[12] used for overnight growth and competence induction[24] contains 375 mM (21.9 g/L) sodium chloride along with 27 mM additional cations; we designate this medium LBv2-22 for its 22 g/L sodium chloride. We formulated and tested LBv2-17 medium (16.9 g/L = 290. mM sodium chloride, the same concentration as in previously reported BHIv2[12]) as well as LB-27 (27 g/L = 460 mM sodium chloride only, no other added cations; comparable total osmolarity to LBv2-22) and found no significant difference in transformation efficiency between these media (**Figure 4A**) but LBv2-22 had lower CFU. Although the difference from LBv2-17 is not significant in this experiment (p = 0.21), LBv2-17 most commonly showed 10^7.7^ total CFU across the 411 transformations in **Figure 10**. We adopted LBv2-17 for overnight cultures, recovery, and serial dilution, and LB-25 (25 g/L = 430 mM sodium chloride) agar for plating.

**Figure 4.**
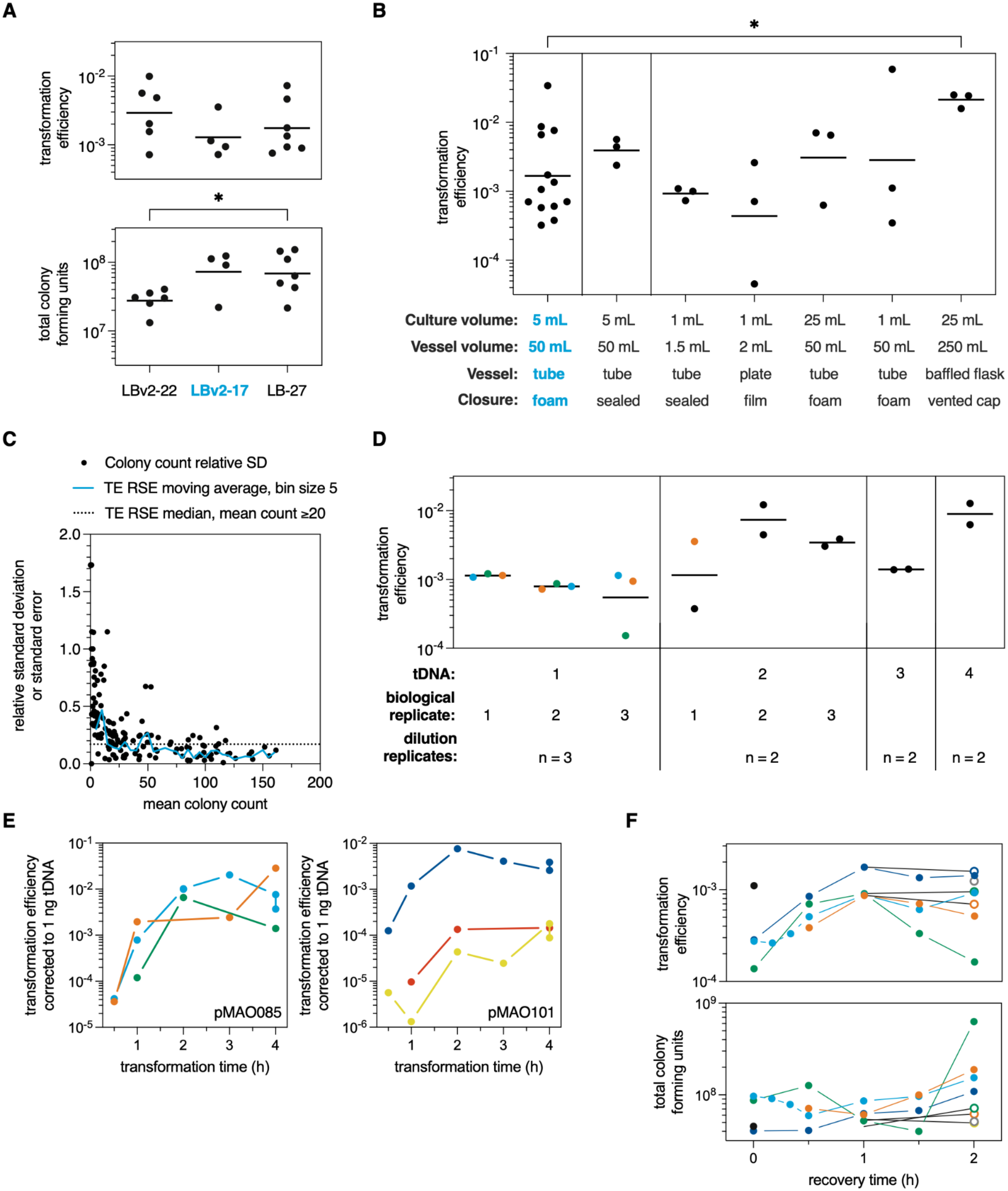
PNT procedure development. (**A**) Induction medium effects. Each point represents a biological replicate of s438 transformed with the same RCA. The same dilution of each overnight culture was used (no adjustment for OD). Bars show the mean value. There is no significant difference in mean TE between media, while CFU for LB-27 were significantly higher than for LBv2-22 (adjusted p = 0.046). (**B**) Overnight culture volume, growth vessel, and closure comparison. The conditions are ordered by estimated culture aeration. Cells from each culture were transformed with the same pMAO085 tDNA. Points represent measurements from independent overnight cultures. Bars show the mean value. The standard condition (far left in light blue) was significantly different only from the 250 mL baffled flask (far right) (adjusted p = 0.00020). (**C**) TE standard error as a function of colony count. Points show the relative standard deviation (ratio of standard deviation to mean) of colony counts from n = 3 replicate platings in a representative set of counted track dilutions (n=180), plotted as a function of the mean colony count. The light blue line shows the relative standard error of TE averaged over intervals of 5 counts (see Methods, Statistical analysis). For colony counts of 20 or more, the median value of TE relative standard error of the mean is 10.6%, indicated by the dotted horizontal line. (**D**) Serial dilution reproducibility. Divisions indicate measurements from different RCAs of pMAO085 (tDNA 1–4). Biological replicates (distinct transformation mixtures using separate overnight cultures) are shown in separate columns. Points within the same column represent different serial dilutions of the same transformation mixture. Points derived from the same serial dilution operation share a color across columns. Bars show the mean value. (**E**) Transformation time effects. Each point was obtained from a separate transformation mixture incubated for the indicated amount of time before recovery. Points from a single experiment (using the same overnight culture) share a color and are connected by lines. TEs are adjusted to 1 ng tDNA by subtracting the tDNA mass used multiplied by the slope of the fit line from Figure 10 for each plasmid (see **Supplementary File 7**). (**F**) Recovery time effects. Transformations of pMAO085 RCA tDNA were carried out as usual but samples were serially diluted and track plated after a range of recovery times. Values derived from diluting and plating the same recovery mixture sample at different times share a color and are connected by lines. Open circles show values for samples that were removed from the 30 °C incubator after 1 hour, serially diluted as usual, then left at room temperature for 1 hour before plating; these are connected to the values derived from immediate plating of the same samples by black lines. Neither TE nor total CFU were significantly correlated with recovery time. However, the values of total CFU at 2 hours are significantly different from those at 1.5 hours (outlier at 6.3 x 10^8^ CFU excluded) (two-tailed t test, p = 0.047).

In our hands, Instant Ocean salts were not fully soluble at 28 g/L even upon heating and extended stirring or autoclaving. We therefore prepared a 28 g/L mixture, which we found to be 2.54% Instant Ocean salts by mass, stirred this for 1 hour and filter sterilized it (removing a small amount of visible insoluble material) to obtain a homogeneous solution which remained free of visible precipitation for over 6 months.

We next tested overnight culture conditions, since these might affect competence induction and/or the physiological state of cells during transformation. We grew overnight cultures with varying vessel and culture size and transformed them. Our standard condition, 5 mL culture in a 50 mL conical tube with a permeable foam top, provides microaerobic conditions. However, alternative conditions with lower expected aeration gave comparable TE (**Figure 4B**). The highest-aeration condition, 25 mL in a 250 mL baffled flask, was inconvenient for routine experiments but did significantly increase TE, which may be useful for optimized scale-up of the procedure.

We measured TE by serially diluting recovery mixtures using an electronic multichannel pipette in a 96-well PCR plate, then plating 10 µL of dilutions using the “track plating” method of Jett et al.[70] where the plate is tilted to spread liquid into a line by gravity. Square petri dishes allow plating of 5 different dilutions simultaneously, using a 12-channel pipette loaded with tips spaced 1 position apart, to capture those that give countable numbers of colonies. Fully drying the agar surface by leaving plates uncovered on the bench for >1 hour after pouring proved important for controlling liquid flow to form tracks. The high salt content of the medium and rapid growth rate of *V. natriegens* meant contaminant colonies were very rarely observed.

Variability in plating and colony counting contribute to TE measurement uncertainty. We plated transformations in triplicate (3 plates to measure total CFU and 3 plates to measure transformant CFU) and counted colonies on each plate for whichever 10 µL track dilutions had sufficiently low density to allow colonies to be distinguished. Plotting the relative standard deviation of colony counts between technical replicate plates (**Figure 4C**) showed that colony count variation contributed modestly to uncertainty in TE for colony counts above 20, with an estimated median relative standard error in TE of 10.6% across this range, but colony count standard deviation and therefore TE error spiked below 20 colonies per track. Based on these results, we used triplicate plating and counted dilutions with >20 colonies for TE measurements. We also repeated serial dilution of the same transformation mixtures and found that consistency was generally high and the reproducibility of serial dilutions did not drive overall variability in the measurements (**Figure 4D**).

We assessed the impact of transformation time (incubation of competent cells with tDNA in Instant Ocean) on TE. We saw no significant increase in TE between 2 and 4 hours for transformations of either pMAO085 or for pMAO101, suggesting that our standard 4 hour transformation time is more than sufficient for maximum PNT efficiency of RCAs (**Figure 4E**). The dynamics of plasmid establishment using RCA tDNA appear to be similar to those of monomeric plasmid tDNA[25] or GNT with linear tDNA.[83]

Finally, our standard transformation protocol includes a 1.5 hour recovery time in rich medium at 30 °C to ensure that transformed cells can express the resistance gene from the newly established plasmid. To gain insight into the physiological state of cells during the recovery, and the sensitivity of TE measurements to its duration, we varied recovery time and measured TE and total CFU. We also assessed the effect of leaving serially diluted cells at room temperature for 1 hour before plating them. Larger experiments mean some conditions must be plated later than others, and the rapid growth rate of *V. natriegens*, even at room temperature, raises the risk of meaningful amounts of growth occurring during handling if cells are actively dividing. This would distort TE measurements if transformants and non-transformants grow at different rates. In line with reported results using a distinct strain and transformation medium,[25] we found that TE is insensitive to recovery time (**Figure 4F**), with average TE varying by 2.4-fold across time-points and not significantly different at any measured recovery time, including 0 hours (cells immediately serially diluted after recovery medium addition), meaning that recovery is in fact dispensible, at least for the fixed transformation time, tDNA mass, and plasmid we used here. Total CFU were flat through 1.5 hours recovery, then increased 2.1-fold from 1.5 to 2 hours on average (with the outlier at 6.3 x 10^8^ CFU excluded; 3.0-fold with the outlier included), a significant difference. Accordingly, delayed plating did not affect TE or total CFU.

### Transformation efficiency can be compared across plasmids

Comparing TE for plasmids with diverse compositions requires some logistical considerations for choice of the competent strain. *V. natriegens* is most conveniently made competent by overexpression of the master regulator *tfoX*. Our approach, following Dalia et al., encodes an inducible copy of *tfoX* on a high-copy plasmid.[24] This resident plasmid puts constraints on the incoming plasmid sequence encoded by the tDNA. At a minimum, the incoming plasmid must have a different antibiotic resistance than the resident plasmid to allow selection, and it should also have a compatible origin to avoid the complication of the two plasmids competing for replication machinery. We also wished to avoid any substantial sequence identity between the resident and incoming plasmids, because our interest is in assessing plasmid establishment pathways that do not rely on recombination with existing DNA in the cell.[51,52] Therefore, we needed at least two strains whose resident plasmids give comparable competence levels with distinct sequence compositions to allow us to measure the TE of any incoming plasmid, no matter its origin, marker, or other cargo. (While our work was in progress, two plasmid-free *V. natriegens* strains with inducible competence based on genomically integrated *tfoX* overexpression were described.[25,26] However, we opted to retain our strains and plasmid-based competence induction method for consistency and because of the relative ease of transferring a competence plasmid to a new *V. natriegens* strain.)

To create competent strains for testing arbitrary plasmid compositions, we first refactored the pMMB-tfoX(Vc) plasmid[24] using the Vnat Collection standard[63] and varied the origin between RSF1010 (as in pMMB-tfoX) and pMB1-M (another high-copy *V. natriegens* origin)[22], and the marker between carbenicillin and kanamycin resistance. We also swapped the original *V. cholerae tfoX* sequence for the native *V. natriegens* homolog, which was previously shown to perform comparably.[24] We transformed these plasmids into ATCC14048 *Δdns* (s609, **Supplementary File 1**). We transformed the resulting competent strains with RCA tDNA for pBWT127, which does not share an origin or other substantial sequence identity with any of the resident plasmids, and found that they had similar transformation efficiency (**Figure 5A**).

**Figure 5.**
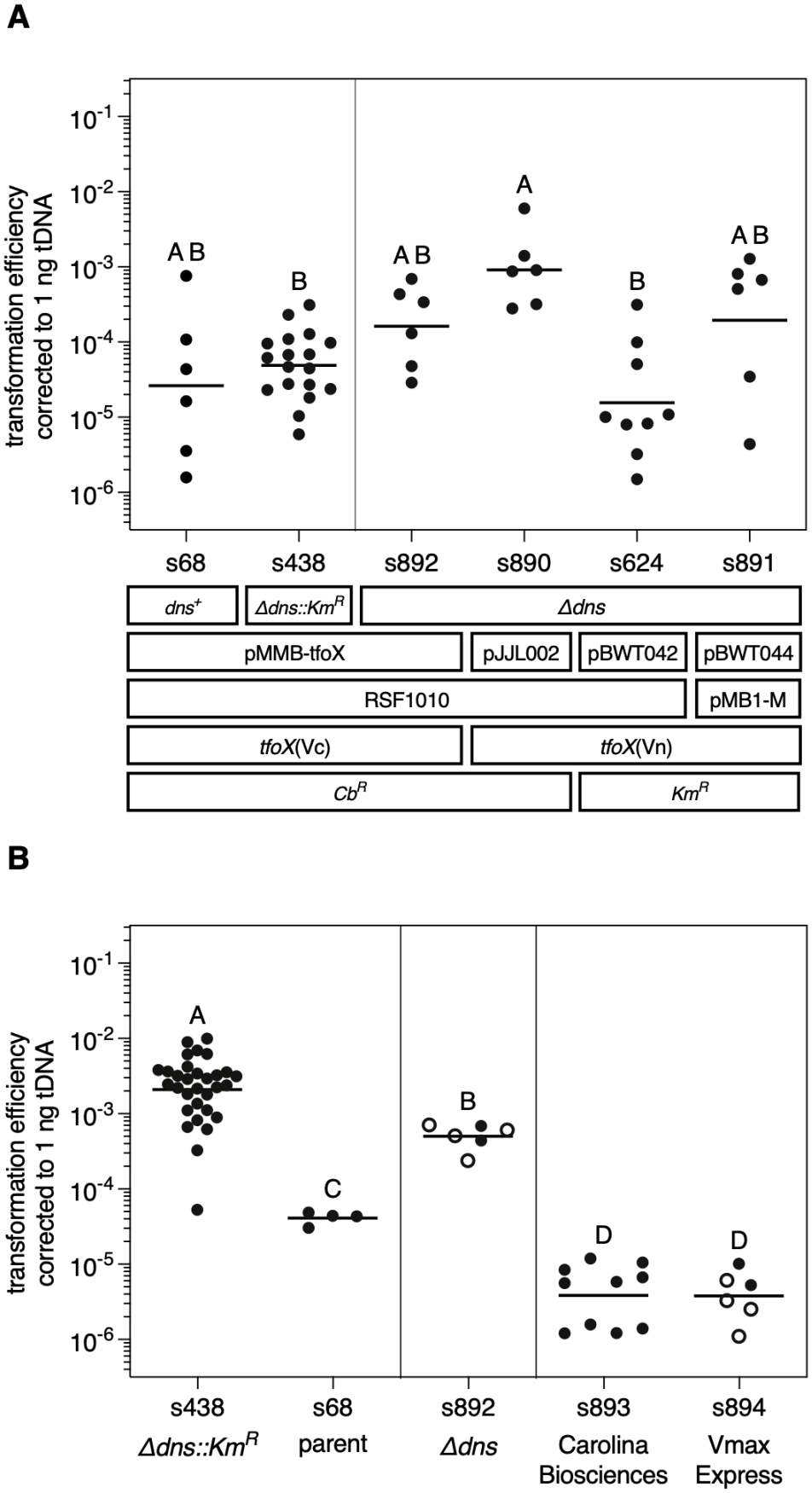
Plasmid and strain comparison. Bars show the mean value. Letters indicate results of multiple pairwise ANOVA comparisons between group mean values. Groups that share a letter do not have a significant difference in mean. (**A**) Comparison of tfoX expression plasmids. The indicated strains were transformed with varying amounts (1 - 46 ng) of RCA tDNA for pBWT127, which has a p15a origin and does not share substantial sequence identity with any resident plasmid in the strains. TEs are adjusted to 1 ng tDNA by subtracting the tDNA mass used multiplied by the slope of the fit line from Figure 10 for pBWT127. Strains s68 and s438 are isogenic aside from the *Δdns::Km^R^* modification, while the other strains are transformants of s609 with the indicated plasmids (see **Supplementary File 1** for detailed information). Note that plasmid pBWT044 expresses TfoX with a short C-terminal fusion due to a cloning error. See **Supplementary Table 1** for plasmid details. (**B**) Strain comparison. All strains contain pMMB-tfoX and were transformed with varying amounts (6 pg - 200 ng) of pMAO085 RCA tDNA (pMB1-M origin). Points shown as open circles were measured using 1 plate each to determine total and transformant CFU determination (rather than the usual triplicate plating). 32 of 58 total points represent distinct biological replicates (see **Supplementary File 2** for detailed information).

We also examined the effect of genetic background on RCA TE by comparing *V. natriegens* strains transformed with the same pMMB-tfoX plasmid (**Figure 5B**) using pMAO085 tDNA. Here, s68 showed significantly lower TE than its *Δdns* derivative s438 (adjusted p < 0.0001), though this was not the case with pBWT127 tDNA. Genetically diverse *V. natriegens* strains obtained from Carolina Biosciences (item # 155724) and SGI-DNA (Vmax Express), both *dns^+^*, had lower TE than both of the original strains. Despite the reduction in TE, both strains were capable of PNT with RCA tDNA, suggesting that this phenomenon is general across *V. natriegens* and that the high TE afforded by RCA tDNA may help compensate for low intrinsic competence.

Use of TE as a measurement of the intrinsic properties of a plasmid sequence assumes that each transformant that establishes the plasmid gives rise to a CFU. If some fraction of transformants is unable to grow under the selection conditions, and this fraction differs between plasmids, it will be convoluted with plasmid establishment rates in TE measurements. Use of different antibiotic resistance cassettes could cause this situation based on differences in antibiotic mechanism, dynamics of action, or minimum inhibitory concentration (MIC). These factors would interact with effector enzyme expression levels in transformant cells, which in turn would be influenced by plasmid replication rate, copy number, and/or context effects on expression. All of these issues would be modulated by antibiotic concentration in selective agar plates. We therefore set out to assess whether measured TE depends on antibiotic identity or concentration using several plasmids with diverse markers and *V. natriegens* copy numbers.

We first evaluated TE as a function of chloramphenicol (Cm) concentration for a single high-copy plasmid, pMAO085 (**Figure 6A**). When the same transformation mixture was plated on different Cm concentrations (shared colors), we found no significant difference in TE even when increasing our standard Cm concentration of 2 µg/mL 5-fold. We compared TE between pairs of plasmids that differed only in antibiotic resistance (**Figure 6B**) and saw no significant differences. We then tested the TE of several plasmids, plating transformations at half or double the standard concentration of antibiotic, and saw at most a 6% increase or 11% decrease and no negative correlation (**Figure 6C**). Taken together, these results suggest that different degrees of antibiotic resistance or antibiotic-related viability do not influence TE measurements. Moreover, we find that the antibiotic resistance cassette is not a major determinant of PNT efficiency across the plasmids tested.

**Figure 6.**
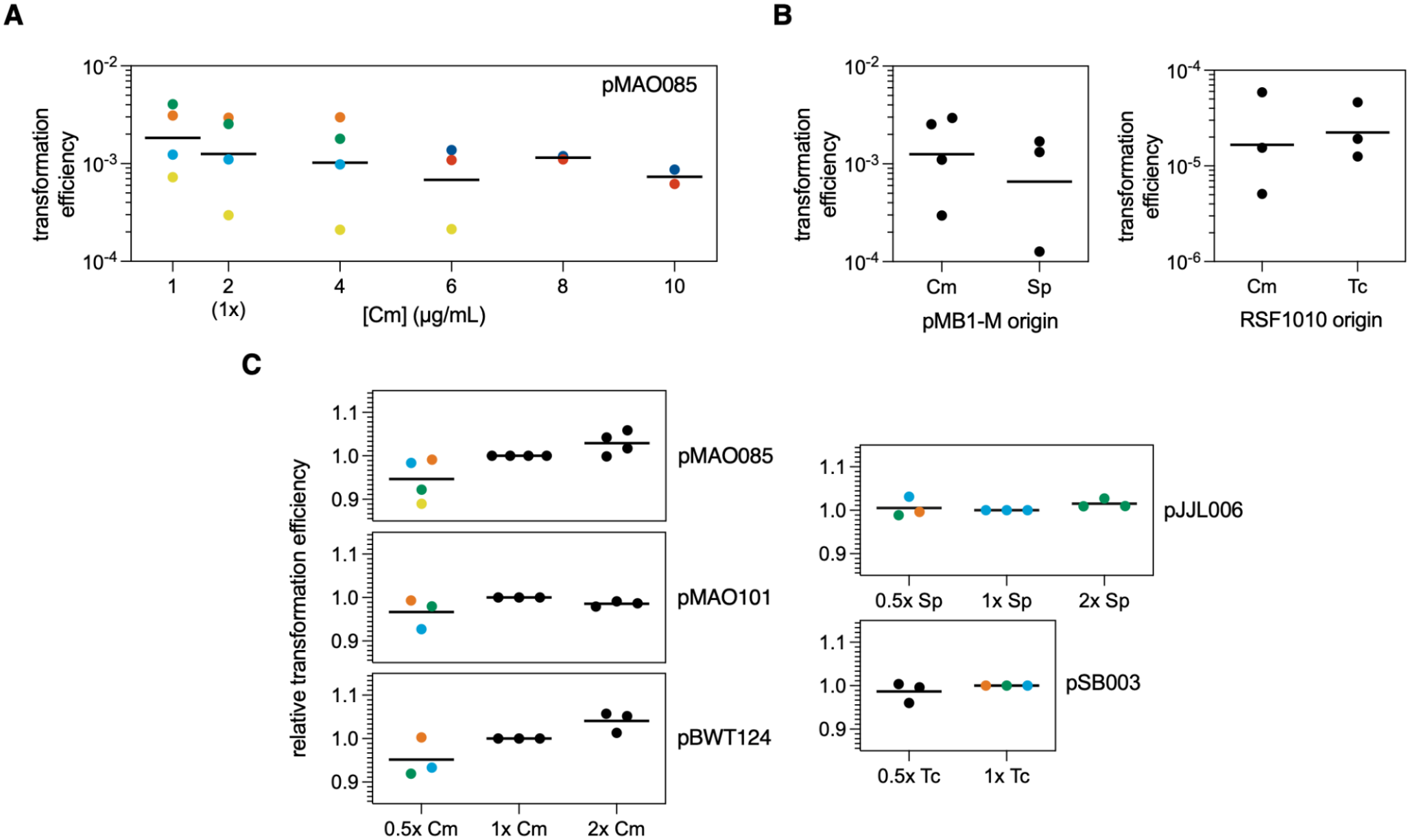
Antibiotic effects on TE measurement. (**A**) Transformation efficiency of pMAO085 RCA tDNA as a function of antibiotic concentration in agar plates. Platings from the same transformation mixture share a color. Bars represent the mean value at each concentration of antibiotic. There was no significant difference between the 1x Cm TE and any other TE. (**B**) Transformation efficiency as a function of antibiotic resistance marker. TE (using normal antibiotic concentrations) is compared for plasmids with identical compositions except for the resistance cassette. The pairs are pMAO085 / pJJL006 (pMB1-M origin) and pMAO101 / pSB003 (RSF1010 origin). The Sp and Tc resistance cassettes are 58 and 779 bp larger respectively than the Cm resistance cassette. No pair of plasmids had significantly different TE. (**C**) Relative transformation efficiency from RCAs of different plasmids plated at different antibiotic concentrations. Transformation mixtures for RCAs of the indicated plasmids were spread on agar plates containing half or double the standard antibiotic concentration. TEs on each plot are normalized to the average TE at the 1x antibiotic concentration for that plasmid and plotted on a linear scale. Platings from the same transformation mixture share a color. 1x Cm = 2 µg/mL chloramphenicol, 1x Sp = 150 µg/mL spectinomycin, 1x Tc = 10 µg/mL tetracycline. Between 10 and 100 µg/mL Sp, untransformed *V. natriegens* grows slowly alongside larger resistant colonies, while it does not grow at 150 µg/mL. The minimum inhibitory concentrations of Cm and Tc for untransformed cells were each between 0.5 and 1 µg/mL in our hands. There were no significant differences between antibiotic concentrations.

### PNT with RCA tDNA is high-fidelity and leads to the same plasmid multimerization states as PNT with monomer

We assembled a panel of diverse plasmids to assess the outcomes and efficiency of PNT across plasmid sequence composition (**Figure 7A**). For experimental simplicity, all plasmids conferred chloramphenicol resistance, and all but two expressed mCherry, a red fluorescent protein, constitutively to aid in confirmation of transformants and allow phenotypic screening. Plasmids ranged in size from 2.6 to 7.9 kb. We used a variety of origins, including two replicated by host DNA polymerase I and initiated and regulated by host transcription (pMB1-M and p15a) and two that encode their own replication initiation machinery and have distinct copy number regulation mechanisms (SC101 and RSF1010).[84,85] pBWT127, pMAO085 and pMAO101 are identical except for origin. Expected copy numbers in *V. natriegens* vary from very low to very high.[20,22] We also included a plasmid series, pBWT118/121/124, which are identical in sequence except for 1–3 coding mutations (2–6 bp) in the replication initiation protein RepA from the SC101 origin which have been shown to systematically vary copy number in *E. coli* by ∼20-fold, with pBWT124 the lowest-copy member of the engineered series and pBWT118 the highest-copy.[62, Supplementary Figure 7] This plasmid series bears a moderate mCherry expression cassette while pMAO085, pMAO101 and pBWT127 have a stronger version. Finally, pMCR020 is an analog of the high copy pBWT118 but with the mCherry cassette deleted. We used s438 as the recipient strain except that with pMAO101, which shares an origin with the s438 pMMB-tfoX plasmid, we used s624 instead (**Figure 5**).

**Figure 7.**
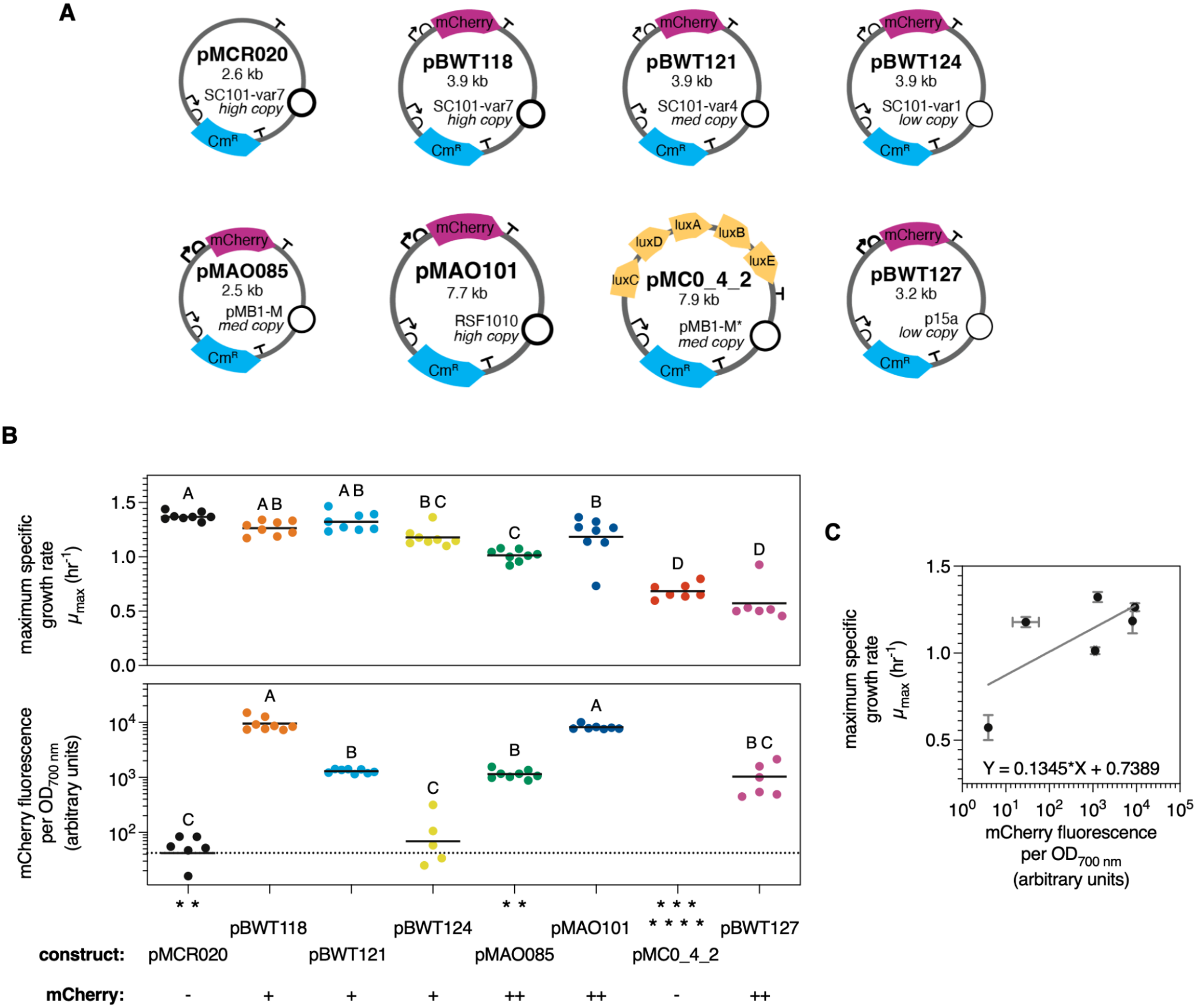
Plasmid panel and transformant phenotypes. (**A**) Plasmid panel maps. Plasmids pBWT118/pBWT121/pBWT124 are identical except that pBWT118 has RepA N99D E177G; pBWT121 has E93G; and pBWT124 E93V.[62, Supplementary Figure 7] pMCR020 is a subsequence of pBWT118 where the mCherry cassette is deleted. The mCherry (red fluorescent protein) cassette in pBWT118/121/124 differs from that of pMAO085/pMAO101/pBWT127; the former begins with a spacer and L3S1P53 terminator and is expected to give lower RFP expression since it uses pJ23107/B0034 instead of pJ23111/B0030.[22] pMC0_4_2 has a distinct version of the pMB1-M origin with an additional ∼100 bp flanking sequence on either side and T659C relative to pMAO085, and its chloramphenicol resistance gene has 3 silent point mutations relative to other plasmids. This plasmid contains a *Photorhabdus luminescens* luxCDABE operon with no leading promoter or RBS. Complete specifications and sequences of plasmids are given in **Supplementary Table 1**. Letters indicate results of multiple pairwise ANOVA comparisons between group mean values. Groups that share a letter do not have a significant difference in mean. (**B)** Maximum specific growth rates (top) and mCherry expression (bottom) in liquid culture. Measurements were made based on optical density at 700 nm and µ_max_ values extracted using the Welly tool.[72] Fluorescence and optical density were blank-corrected and averaged (separately) across the 3 time-points closest to the time at which the maximum specific growth rate occurred (mid-log phase). Raw data and processing are available in **Supplementary File 3**. Asterisks represent values of ≤10 units, which were not plotted. mCherry cassettes are indicated with - (none), + (medium expression, L3S1P53 terminator, pJ23107/B0034), or ++ (high expression, pJ23111/B0030).[22] Points show measurements of biological replicates assessed during a single experiment. Bars show the mean value. Letters indicate results of multiple pairwise ANOVA comparisons between group mean values. Groups that share a letter do not have a significant difference in mean. pMC0_4_2 mCherry fluorescence per OD_700_ values were all zero and were not included in the significance tests. **(C**) Correlation between mCherry expression and growth rates. Plasmids that lack the mCherry cassette were omitted. Error bars represent standard error of the mean. R^2^ is 0.39 for the linear regression shown (p <0.0001).

We first examined the phenotypes and genotypes of *V. natriegens* transformant colonies across our plasmid panel. Natural transformation is known to be a high-fidelity process, but little has been reported about the fidelity of plasmid natural transformation specifically, many foundational studies of the phenomenon having been conducted before modern sequencing techniques were available. Large-scale rearrangements, duplications, or deletions through recombination are rare provided the tDNA does not contain repeats[3] but point mutations or small indels are conceivably possible. Use of highly multimeric tDNA generated by RCA might also change the outcomes of PNT. Errors are not expected in the RCA product itself because the amplification of plasmid template by phi29 DNAP *in vitro* is modest (<1000-fold; **Figure 3B**) and phi29 DNAP is reported to have high fidelity,[53,55,56] but use of RCA tDNA could influence PNT mechanistic pathways and affect fidelity.

We first assessed PNT fidelity through phenotypic screening, using the mCherry cassettes on most of our plasmid panel. Expression of mCherry was clearly visible on plates for two plasmids (pMAO101, pBWT118) and for others could be visualized with green LED excitation and a red acrylic filter (pMAO085, pBWT121). *V. natriegens* transformant colony sizes varied between constructs and typically spanned a continuous range (**Supplementary Table 3**). We grew overnight cultures inoculated from colonies of various sizes and assessed their growth and fluorescence in liquid culture using a plate reader assay (**Figure 7B and C** and **Figure S4**). We found that colonies with different sizes on agar plates usually gave indistinguishable growth and fluorescence properties in liquid culture (**Figure S4**), but there were some exceptions (see below). Transformant growth rates spanned a wide range (2.4-fold) across plasmids, but many were similar and there was no clear trend with expected copy number or plasmid size. pBWT127 has a p15a origin which has been found to be low-copy (3 to 5 per genome) and unstable in *V. natriegens.*[20,22,86] We saw extremely long lag times for pBWT127 transformants (9–12 hours following dilution of overnight cultures, compared to 2–3 hours for other transformants; **Figure S4B**) and a substantial growth defect. Plating the liquid cultures measured in the plate reader assay gave slow growth similar to that of the original colonies, suggesting that the lag time was not due to mutation.

We observed significant differences in mCherry expression largely in line with expected plasmid copy numbers and cassette strengths (medium or high). The plasmids pBWT118, pBWT121 and pBWT124 form a series identical except for their expected copy number, and fluorescence data show relative expression levels of 139 : 19 : ∼1, agreeing in trend but not magnitude with *E. coli* data on this origin series.[62, Supplementary Figure 7] However, the lowest-copy plasmid pBWT124 gave mCherry expression too low to measure reliably (no significant difference from the no-RFP control pMCR020). Unexpectedly, pBWT127 transformants gave similar fluorescence to pMAO085 transformants despite the reported >10-fold lower cassette expression from the p15a origin relative to pMB1-M in a flow cytometry assay.[22]

There was a modest correlation between maximum specific growth rate and mCherry expression (**Figure 7C**), but surprisingly, it was positive, suggesting that the mCherry cassettes do not impose a meaningful fitness burden. This was clearly illustrated by the indistinguishable growth rates of pBWT118 and pMCR020 (± mCherry) and pBWT121 (lower copy). Instead, we speculate that faster growth under antibiotic selection might be supported by higher-copy and perhaps more-stable plasmids.

We carried out nanopore sequencing of plasmid isolated from selected colonies, focusing on plasmids which had copy numbers high enough that they could be assembled despite many reads mapping to the endogenous *tfoX* expression plasmid. Phenotypically normal colonies gave the expected sequence in every case regardless of the transformation method (chemical competence, electrocompetence, PNT of monomer, or PNT of RCA) (**Supplementary Table 2**). In total, we obtained 229 kbp of expected sequence for plasmids from PNT transformants with normal phenotypes. We specifically investigated colonies with atypical phenotypes (colony size and/or reporter expression level), which appeared at low frequencies (**Supplementary Table 3**) and found either point mutations (usually 1 per plasmid) or fully correct sequences (**Supplementary Table 2**). Some of these mutations appeared to originate from impurities in the original plasmid preparation derived from *E. coli* rather than arising during RCA or PNT; for example, in one case we observed an *E. coli* transposon insertion not found in the *V. natriegens* genome (**data not shown**) and we occasionally observed abnormal phenotypes using artificial transformation. We never observed any rearrangements, insertions, deletions, or duplications that might have arisen through recombination during plasmid establishment or through formation of chimeras during RCA. These may occur but be nonviable or selected against. Atypical phenotypes of transformants with apparently correct plasmid genotypes might arise from *V. natriegens* genome mutations or epigenetic effects. Plasmid multimerization states for such transformants were not unusual (**Supplementary Table 2**) and the resident *tfoX* expression plasmid was unaltered (**m4524, m4527-31**).

To test for chimera formation in RCA under our standard conditions, we digested two RCAs of pMAO085, with or without exonuclease V pretreatment (**p2260, p2261**), and obtained amplicon nanopore sequencing. Only the 2 expected fragments for the BsmBI digest were assembled and nearly all reads mapped to them, with a very minor additional peak in the read length histogram at the size expected for full-length plasmid (partial digest) (**Figure S5**). No sequence variants of the 875 bp fragment were detected at ≥5% prevalence out of 4,100 or 4,013 mapping reads for each sample.

Another important property of established plasmid is multimerization state, which is increasingly recognized as a functionally important parameter. Plasmid multimers can reduce stability, affect copy number, and increase cell fitness burden.[87–90] Multimerization could itself affect or be affected by TE, and would also influence the ability of established plasmid to serve as tDNA for further PNT events in natural settings. Recombination or inter/intramolecular duplex formation could lead to a range of different multimerization states for the established plasmid. Highly multimeric tDNA, such as RCA, might be expected to produce highly multimeric established plasmid. *V. natriegens* is *recA^+^*, which allows interconversion of multimeric forms,[91] so plasmid multimerization state can be dynamic following plasmid establishment.

We assessed the multimerization states of plasmid isolated from *V. natriegens* transformants by nanopore sequencing (**Figures 8 and 9**), which was practical only for high-copy plasmids which could be assembled from sequencing of mixtures with the resident *tfoX* expression plasmid. Isolating plasmid required at least the inoculation of a transformant colony and overnight growth in liquid culture; we defined this as plasmid isolate from a primary colony (0 restreaks). We looked for qualitative changes in the plasmid multimerization state distribution within populations of cells during propagation by serially restreaking colonies onto agar plates before inoculating in liquid culture and isolating plasmid DNA. To avoid introducing population bottlenecks, we picked and spread cells in continuous smears rather than colony purifying them.

**Figure 8.**
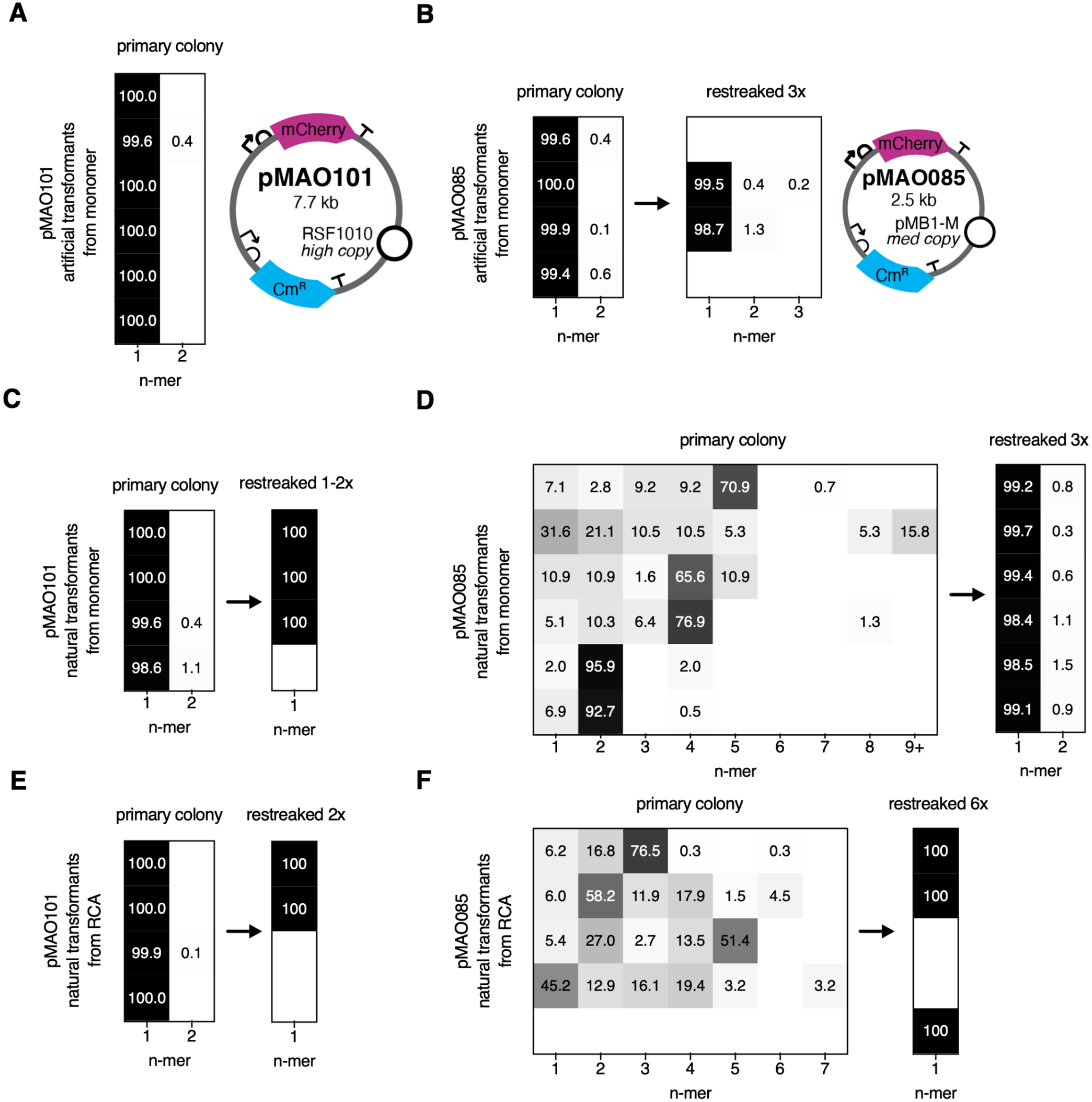
Multimerization state of pMAO101 and pMAO085 plasmids isolated from *V. natriegens* transformants. Shading and labels give the mol % of each plasmid multimer in mixtures isolated from transformants obtained by the indicated method and assessed by nanopore sequencing. Primary colonies were picked from transformation plates and used to inoculate cultures for plasmid miniprep (see Methods) as well as being restreaked onto agar plates the indicated number of times before inoculation, growth, plasmid isolation, and sequencing. Corresponding rows are derived from a common biological origin. Blank rows indicate missing data where there were insufficient reads to assemble the plasmid of interest. (**AB**) Artificial transformants of (A) pMAO101 (chemical competence) and (B) pMAO085 (electroporation). pMAO101 was transformed into s68 and pMAO085 into s609. (**CD**) Natural transformants from (C) pMAO101 and (D) pMAO085 using >99 mol% monomeric tDNA. Rows 1–2 in panel C were restreaked 1x and row 3 was restreaked 2x. (**EF**) Natural transformants from (E) pMAO101 and (F) pMAO085 RCA tDNA.

**Figure 9.**
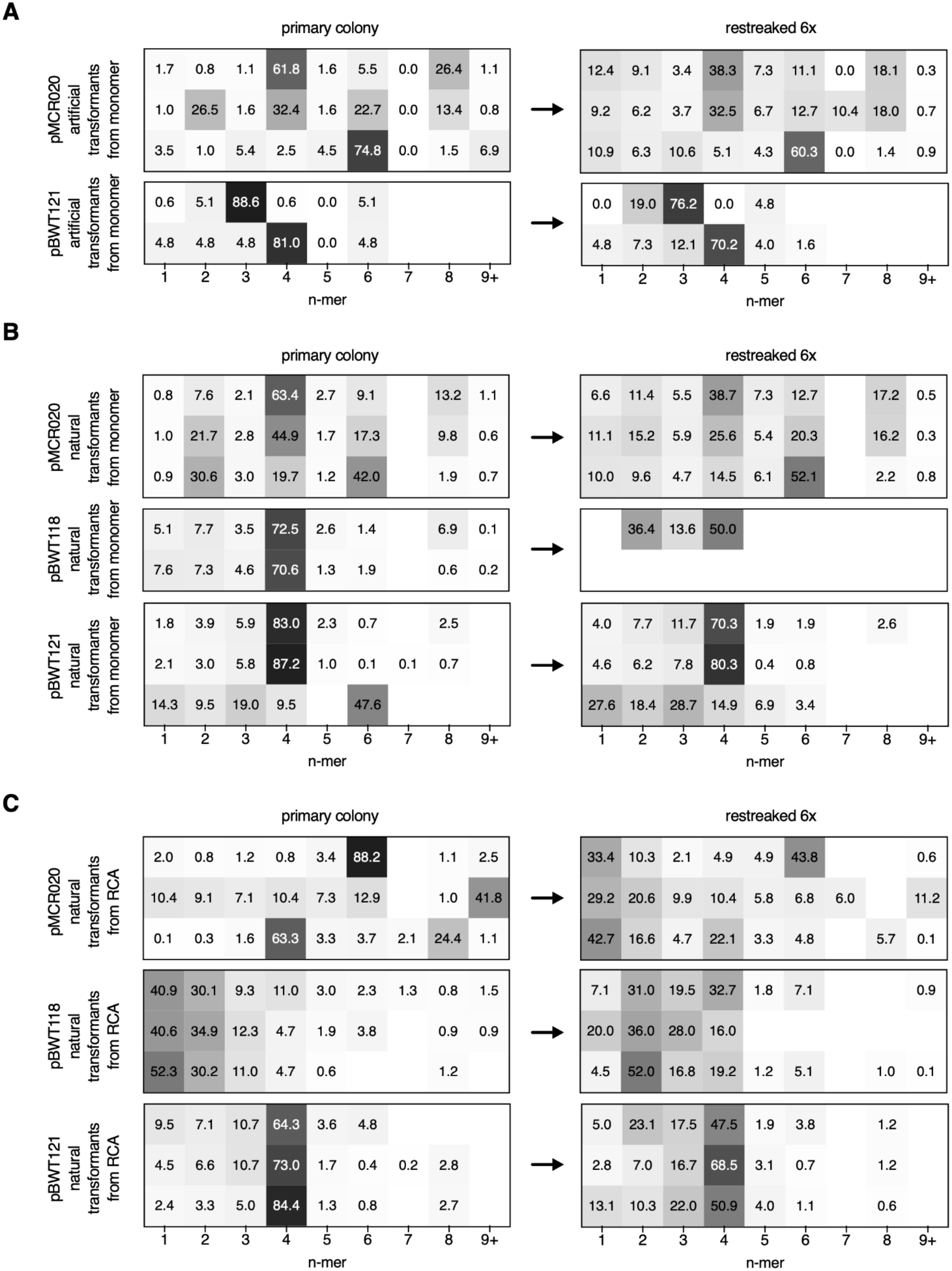
Multimerization state of SC101 origin plasmids (pMCR020, pBWT118, pBWT121) by transformation method. As in Figure 8, shading and labels give the mol % of each plasmid multimer in mixtures isolated from transformants obtained by the indicated method and assessed by nanopore sequencing. Primary colonies were picked from transformation plates and used to inoculate cultures for plasmid miniprep (see Methods) as well as being restreaked onto agar plates 6 times before inoculation, growth, plasmid isolation, and sequencing. Corresponding rows are derived from a common biological origin. Blank rows indicate missing data where there were insufficient reads to assemble the plasmid of interest. (**A**) Artificial transformants (electroporation). **(B**) Natural transformants from >99 mol% monomeric tDNA. (**C**) Natural transformants from RCA tDNA.

We examined 5 plasmids representing 3 distinct origin-of-replication families. We also compared artificial transformants, where monomeric plasmid was introduced by chemical competence or electroporation, with PNT using either >99% monomeric plasmid tDNA or RCA tDNA. We observed distinct population-level outcomes for each origin family.

Regardless of transformation method, pMAO101 plasmid was almost entirely monomeric and remained so upon propagation (**Figure 8A, 8C and 8E**). Notably, this was the case even when highly multimeric RCA tDNA was used (**Figure 8E**). We cannot distinguish among the possibilities that (1) the mechanism of plasmid establishment during natural transformation is very likely to produce monomer in the case of pMAO101; that (2) pMAO101 multimers can efficiently recombine to produce monomer in *V. natriegens*; or that (3) there is strong selection against multimeric pMAO101. The RSF1010 origin of pMAO101 contains functional mobilization proteins and an *oriT* sequence, and site-specific recombination by Mob proteins between direct repeats of *oriT* has been shown for single- or double-stranded DNA intermediates.[92,93] We observed indels or point mutations at *oriT* for some pMAO101 clones with atypical phenotypes (**Supplementary Table 2**) as might be expected if this is a recombination hot-spot *in vivo*.

When cells were artificially transformed using monomeric pMAO085, primary plasmid isolate was almost entirely monomeric (>99 mol%) and remained similar after 3 rounds of propagation on plates (**Figure 8B**). However, natural transformation with either monomeric or RCA tDNA gave highly multimerized primary plasmid with considerable heterogeneity between colonies (**Figure 8D and 8F**). Propagation of natural transformants on plates gave almost fully monomeric DNA (>98%). Taken together, these results suggest that pMAO085 does not spontaneously multimerize in *V. natriegens* and that the mechanism of establishment of this plasmid during natural transformation frequently involves formation of multimeric DNA in the cytoplasm, whether the tDNA itself is highly multimeric or not. Different population-level multimerization state distributions across colonies suggest founder effects from each initial transformant cell. The pMB1-M origin of pMAO085 is related to that of ColE1, a plasmid whose multimers are resolved by XerC-catalyzed site-specific recombination at a *cer* site. While *V. natriegens* has a XerC homolog (A0AAN0Y570_VIBNA), the pMB1-M origin sequence lacks both *cer* (X07185.1) and its minimal recombination site,[94] as do all plasmids used in the panel.

Transformants for plasmids pMCR020, pBWT118 or pBWT121, all of which have SC101 family origins of replication, also showed heterogeneous distributions with high multimerization states (**Figure 9**). For this series, multimers were observed even when plasmid was introduced by electroporation (**Figure 9A**). The distributions remained heterogeneous when transformants were propagated, with some lineages shifting to higher or lower multimerization state without a clear pattern. Because of the transformation method independence, we attribute heterogeneous multimerization to intrinsic behavior of the SC101 origin in a *recA^+^ V. natriegens* strain which can spontaneously multimerize it.[91] Although pSC101 itself contains a *psi* site analogous to *cer*,[95], the SC101 origin part used here does not. Plasmids pMCR020 and pBWT121 natural transformants broadened their multimerization state distribution upon propagation while pBWT118 narrowed it. Even n-mers, especially tetramers, were the most common forms observed in all but one lineage. This effect seems not to be tied to size since pMCR020 is one third smaller than pBWT118 and pBWT121.

Taking these results together, we conclude that PNT does not fundamentally alter the multimerization states of established plasmid, at least for the relatively high-copy plasmids in our test set. In the only case where electroporation gave different multimerization states compared to PNT (pMAO085, **Figure 8B, 8D and 8F**), we saw convergence between the methods upon further propagation. For all 5 plasmids and 3 origins we tested, use of highly multimeric RCA tDNA gave the same multimerization outcomes as monomeric tDNA in PNT.

### Plasmid sequence affects the relationship between transformation efficiency and tDNA concentration

With these results in hand, we turned to quantifying the TE of RCAs of our plasmid panel. We approached this goal by measuring TE as a function of tDNA mass. Besides providing more reliable parameter estimates, this relationship can in principle provide information about the molecularity of the plasmid establishment mechanism. Where the relationship between TE and tDNA amount is uniform, a plot of log(TE) vs. log(tDNA amount) can be fitted to a line:

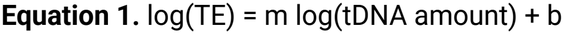

This can be rearranged to give the relationship between TE and tDNA amount:

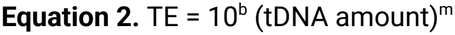

A linear relationship (m = 1) between establishment events (estimated through TE measurements) and tDNA amount suggests that a single tDNA molecule is capable of establishment through a unimolecular pathway. Alternatively, if two molecules are required in a bimolecular pathway, there should be a quadratic dependence on tDNA amount (m = 2). In *B. subtilis*, only multimeric plasmid DNA is capable of PNT and gives a linear relationship between TE and tDNA mass.[3] In *S. pneumoniae*[39] and Gram-negative *Acinetobacter*[2], multimeric plasmid DNA gives a linear dependence but monomeric plasmid DNA gives a quadratic dependence. Early studies in *Vibrio* spp. have compared monomeric and multimeric plasmids but with inconsistent results and no assessment of concentration dependence.[47–50]

Transformation efficiencies varied dramatically across plasmids in our panel, with 1 ng tDNA transforming 1.5% to 0.004% of total cells (a 400-fold span) based on linear fits (**Figure 10**). At the same time, some plasmids showed indistinguishable TE (pBWT118, pBWT121, and pMAO085). All but 1 plasmid (pMC0_4_2, further discussed below) showed a significant linear relationship across >3 orders of magnitude variation in tDNA mass, with R^2^ ranging from 0.75 to 0.94.

**Figure 10.**
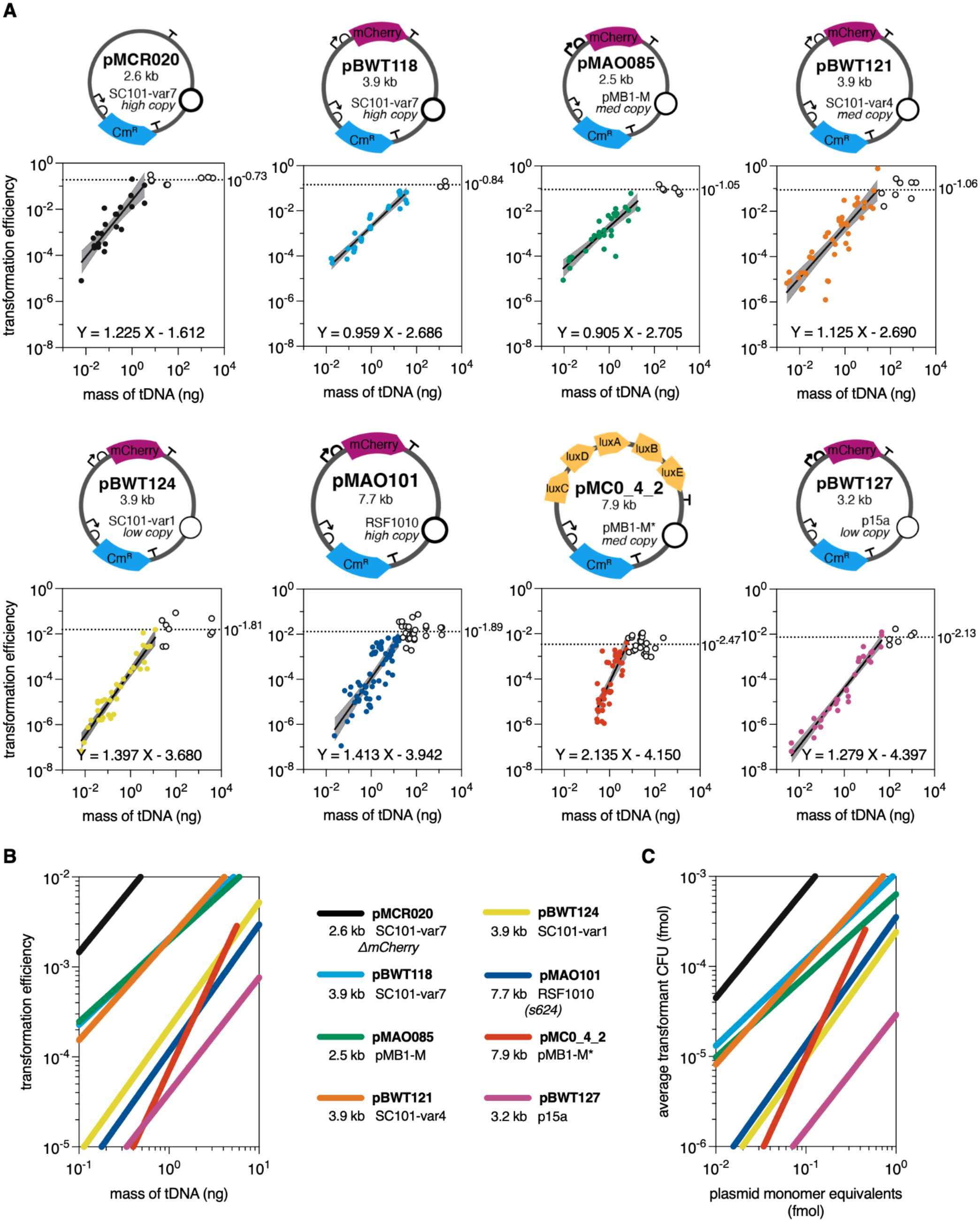
Transformation efficiency as a function of RCA tDNA amount for a series of plasmids. (**A**) Scatter plots of TE vs. ng tDNA. Lines of best fit are shown in black and the 95% confidence intervals for the fits are shown in gray. Fit equations are shown where Y = log(TE) and X = log(ng tDNA). The point at which TE becomes saturated (slope = 0) is determined by minimizing the overall sum of squared residuals while prioritizing continuity between the linear fit and the saturation value, which is labeled on the right y-axis and shown as a dotted horizontal line. Points at saturation are shown as open black circles. Points are derived from at least 3 distinct RCAs tested in at least 6 separate experiments for each plasmid. Concentrations were determined using the Quantifluor One dsDNA kit (see Methods) with 2–5 measurements per RCA. Slopes for the top row are not significantly different from 1, while those in the bottom row are significantly greater than 1. (**B**) Log-log linear fits of TE vs. ng RCA tDNA. The fit lines are reproduced from scatter plots in panel A. (**C**) Log-log linear fits of transformant CFU vs. plasmid monomer equivalents. The y-axis converts TE into average transformant CFU using the mode value of total CFU across the data in panel A (mode = 10^7.7^ CFU, standard deviation 10^0.59^, 10th percentile 10^7.2^, 90th percentile 10^8.8^) and gives the result in femtomols (1 fmol = 6.02 x 10^8^ CFU). The x-axis converts tDNA ng into femtomols using the molecular weight of each plasmid on a monomer basis (1 fmol = 0.658 ng/kbp dsDNA). See **Supplementary File 7** for calculations.

Roughly, the 8 plasmids we tested fell into 2 groups of 4 in high-TE and low-TE regimes. Linear fits of the log-log plot showed slopes for the 4 high-TE plasmids close to 1 (**Figure 10A, top row**). These slopes are consistent with a linear relationship between TE and tDNA concentration as expected from a unimolecular establishment model. Surprisingly, 3 of the 4 plasmids in the low-TE group had slopes modestly but significantly greater than 1 (1.28 – 1.41), while one plasmid, pMC0_4_2, had a slope of 2.14 ± 0.29 (standard error) for its linear region. We did not observe differences in average TE (corrected for tDNA mass using the fitted slope for each plasmid) based on modal multimer length of the RCAs used (**Figure S6**). We tested different concentrations of pMAO085 RCA tDNA using our full strain panel (**Figure 5**) and observed indistinguishable slopes but different vertical offsets between strains (**Figure S7**).

We observed saturation of TE at high tDNA mass for all plasmids (**open circles in Figure 10A**). For the high-TE group, saturation occurred at a TE of ∼10^-1^ (10% of cells), consistent with reports that only a subpopulation comprising about 10% of *Vibrio* cells becomes competent even with homogeneous *tfoX* overexpression.[23] Interestingly, the low-TE group showed saturation at ∼10^-2^ or lower (∼1% of cells or fewer). Although pMAO101 was tested using s624 rather than s438, the saturation TE appears to be dependent on the plasmid rather than the strain, since pBWT127 showed indistinguishable saturation TE when transformed into both s438 and s624 (**Figure S7**). Plasmid pMC0_4_2 had the lowest saturation TE (10^-2.47^) reached at the second lowest tDNA mass (11 ng). This plasmid is the largest in our test set but only 2% larger than pMAO101. We speculate that the lower saturation TEs and slopes significantly larger than 1 for these plasmids may indicate a difference in establishment mechanism.

Titration data can be plotted on a count (molar) basis to show the relationship between number of tDNA monomer equivalents for each plasmid and number of transformants obtained (**Figure 10C**). On this plot, the line y = x represents 1 transformant CFU obtained per plasmid monomer equivalent in the tDNA. The panel results range from ∼100 (pMCR020) to ∼100,000 (pBWT127) plasmid monomer equivalents required per transformant CFU depending on tDNA amount. Given that RCA multimer lengths include tens of monomer equivalents, the most efficiently transforming plasmid, pMCR020, may approach a ratio of 1 transformant per multimer.

Neither of the plasmid groups (high-TE and slope = 1 *vs.* low-TE and slope >1) is homogeneous with respect to plasmid origin, copy number, genetic cargo, or size. All plasmids in the high-TE group have relatively high copy number, but so does at least one of the four plasmids in the low-TE group (pMAO101). The low-TE group contains the two largest plasmids in the panel, but also the third smallest; pMCR020 and pMAO085 differ in size by 4% but in TE by 8-fold. Two of the three SC101 origin variants are in the high-TE group and are indistinguishable from the smaller and lower-copy pMAO085, while the lowest-copy variant, pBWT124, is in the low-TE group. The highest-TE plasmid in our series has no mCherry cassette, but the low-TE plasmid pMC0_4_2 is not expected to express its cargo operon, which lacks a promoter and leading RBS. Transformant growth rate showed some correlation with TE (**Figure S8**), driven by the two lowest-TE plasmids exhibiting the lowest transformant growth rates. There was no significant correlation between mCherry expression and TE (**Figure S8**).

## Discussion

Our results show that highly multimeric plasmid tDNA very efficiently transforms *V. natriegens* and that different plasmids show a wide range of efficiencies. Efficiency is affected not only by plasmid physical characteristics such as size, but by functional characteristics such as origin and copy number. The influence of functional plasmid characteristics on TE cannot be adequately explained by simple models for plasmid establishment and transformant CFU formation and raises numerous questions and directions for future work.

The most striking illustration of functional effects on TE is the comparison between pBWT121 and pBWT124 (**Figure 10**). We find that TE varies by 6.9-fold between these two plasmids, which are 99.9% identical in sequence and differ only by a GG to TT substitution within a coding sequence (RepA G93V). The consequences of this substitution are to alter the RepA dimerization interface and change the dissociation constant for the complex, thereby affecting plasmid replication initiation control and maintaining the plasmid at medium vs. low copy number. RepA is encoded by the plasmid, and presumably can only be expressed from double-stranded DNA freely accessible to RNA polymerase. Much of its function also depends on the presence of double-stranded circular plasmid. These factors suggest that effects of RepA dimerization on TE must somehow occur downstream of initial plasmid establishment, and the mechanism for this is not clear.

Prior direct work,[83] along with our (**Figure 4F**) and others’ findings[25] that recovery is dispensable for transformant survival on antibiotic plates, makes clear that new genetic material is not just integrated and established but even expressed during the transformation period. However, our results suggest that cells do not divide even during the recovery period in rich medium (**Figure 4F**), and TE is not sensitive to antibiotic concentration (**Figure 6**), so that effects of RepA on plasmid replication rate or copy number prior to plating would seem to be irrelevant to the number of antibiotic-resistant CFU at the time of plating. Quantification of plasmid and genome copy number over time during the transformation and recovery steps may provide some insight. Copy number can be manipulated using minimal sequence changes or *trans*-acting regulators for other origin families besides SC101,[19,96–99] with the effect mediated by RNA, DNA, or protein, and the TE of these systems could be examined. Our initial test panel was designed for breadth and did not systematically vary size, cargo expression, or plasmid-induced growth burden while holding other factors constant. Followup work is needed to better understand the role of these factors in PNT TE.

We found that many plasmids in our panel showed the first-order, linear, “single hit kinetics” establishment behavior (log-log plot slopes of 1) documented for plasmid multimers in other organisms.[2,3] Our results do not disambiguate the mechanism by which single multimers generate transformants, and there remain multiple possible explanations.

The inner membrane channel ComEC from *V. cholerae* has recently been structurally characterized and internalization (membrane traversal into the cytoplasm) of one DNA strand and degradation of the other have been shown to be simultaneous and highly processive events.[100] Each internalization event therefore generates a single linear ssDNA molecule regardless of the original form of the tDNA. This would seem to imply that one molecule of internalized multimeric ssDNA must be sufficient for plasmid establishment, with linear dependence of TE on tDNA concentration. This is most easily explained if second strand synthesis occurs in the cytoplasm following traversal of a single ssDNA multimer (**Figure 1B**, mechanism 2). In that case, differences in plasmid TE could be influenced by differences in second strand synthesis efficiency, potentially linked to the origin of replication and any primosome assembly sites present.[3,40]

If two cytoplasmic molecules are required to establish plasmid (one to provide each strand), quadratic dependence on multimer concentration (“two hit kinetics”) would be expected (**Figure 1B**, mechanism 1). However, this scenario could also be consistent with linear dependence. Traversal of ssDNA into the cytoplasm has been shown to occur independently from uptake of dsDNA into the periplasm in *V. cholerae*[100] or the equivalent space between the cell wall and membrane in *B. subtilis*.[101,102] Because TE varies with tDNA concentration across a wide concentration range and only the uptake step would be expected to show concentration dependence, it must be a limiting step in the establishment process. Even so, a single multimeric tDNA molecule taken up into the periplasm could be cleaved there (prior to and independent of traversal into the cytoplasm) and the double-stranded cleavage products could be subject to independent traversal events, each with a 50% chance of producing either ssDNA strand. This could give linear dependence of TE on multimeric tDNA concentration without invoking a strand switch during ComEC processing and traversal or implying that the uptake step is not limiting.

One pathway we can rule out for our experiments is “plasmid facilitation”, a process demonstrated in *B. subtilis* and *S. pneumoniae* in which short regions of sequence identity with resident DNA (“microhomology”) activate monomeric plasmid for establishment with linear concentration dependence.[51,52,103] In this scenario, a single RecA-facilitated crossover recombination event occurs between incoming ssDNA and resident dsDNA (plasmid or genome), enabling synthesis of the complementary strand and eventual recombination to generate the circular double-stranded plasmid. However, this mechanism does little to explain our results, which include uniformly low TE for plasmid monomers, consistency across *V. natriegens* strains, and distinct TEs between plasmid multimers with nearly identical sequences. The plasmids pBWT118, pBWT121, and pBWT124 have at most 5 single-base differences, while pMCR020 is a subsequence of pBWT118, so the ∼100-fold differences in TE across this series cannot be explained by sequence identity with resident DNA.

Large plasmid size was associated with low TE in our panel. We hypothesize that tDNA length may constrain TE for the largest plasmids we tested (pMAO101 at 7.7 kb and pMC0_4_2 at 7.9 kb). The plasmid establishment mechanism could reasonably be supposed to involve uptake of a distribution of lengths of tDNA multimers, which then recombine (inter- or intramolecularly) to eventually produce variable length circular plasmid multimers. Only a subset of uptake events might supply long enough tDNA to yield full-length plasmid. The length of internalized tDNA varies between species, averaging ∼12 kb in *B. subtilis*[3] but >50 kb in *V. cholerae*[104]. *V. natriegens* may well be able to consistently take up entire RCA multimers, but since e.g. dimeric pMAO101 is 15.2 kb in length, there may be meaningfully fewer complete repeats of pMAO101 per RCA multimer on average than are present for smaller plasmids. This in turn might provide statistically fewer annealing or recombination pathways for plasmid establishment. This hypothesis could be tested by comparing plasmids differing only in size and by experimentally manipulating RCA multimer lengths.

While it is tempting to connect the size of pMAO101 with its being almost entirely monomeric in transformants and perhaps in turn with its establishment mechanism, we have no evidence to support this. The multimerization state of established plasmid does not necessarily reflect that of the first circular double-stranded molecule that forms in the cell, which might on its own be sufficient for establishment. Our data set includes examples of multimer converting to monomer during propagation and vice versa, at least at the population level. Moreover, we obtained plasmid from a primary pMC0_4_2 transformant which was 93.8% dimeric (**p1981**) even though this plasmid is as large as pMAO101; its multimerization behavior resembles that of pMAO085 which has a similar origin.

The apparent quadratic relationship between TE and tDNA mass for pMC0_4_2 is notable and challenging to explain, since this plasmid shows a unique slope but is not unique in size, origin, or cargo expression level within our panel. If we infer from our results that these properties each individually reduce TE, it may be that in combination they alter TE enough to actually change the primary establishment mechanism. We are also unable to account for the observation that some plasmids in our panel – all within the low-TE group – have slopes for log(TE) vs. log(tDNA mass) that are between 1 and 2. These slopes are analogous to non-integer reaction orders, which in chemical kinetics indicate multistep mechanisms. This may relate to the as-yet unidentified steps that allow functional plasmid properties to affect TE.

Our results suggest that PNT with RCA tDNA should be highly suitable for creation of large libraries of transformants. The high fidelity and absence of recombination mean the large majority of transformants would be suitable for phenotypic screening or selection. The RCA method can be rendered mutagenic, analogous to error-prone PCR, or RCA could be used to amplify plasmid libraries generated through other methods. In this context, chimera and/or heteromultimer formation in RCA could be leveraged to increase and improve library diversity through gene shuffling.[105] To enable these applications, we are now assessing the behavior of PNT using RCA with heterogeneous input DNA and with mixtures of RCA tDNA. This approach could also illuminate details of plasmid establishment mechanisms. We envision that serial PNT on plasmid variant libraries could reveal sequences associated with higher TE and complement rationally designed experiments to identify TE determinants.

The efficiency of PNT with RCA tDNA is high, up to 8×10^8^ CFU/µg tDNA (for pMCR020). While many plasmids do not have constant efficiency across tDNA mass, the lowest-efficiency plasmid in our panel (pMC0_4_2) can still be transformed at ∼1×10^8^ CFU/µg at 1 ng tDNA. These values are nominally comparable to those of commercial high-efficiency chemically competent *E. coli*. However, in contrast to PNT, the TE of artificially competent cells (chemically competent[106] or electrocompetent[107]) declines if tDNA mass is above 1 ng or below 0.1 ng, making them intrinsically difficult to scale up. Preparation of artificially competent cells requires 100–1000x more culture medium than for naturally competent *V. natriegens*, and inducing highly efficient artificial competence at scale is both labor-intensive and challenging, while commercial competent cells are expensive. Overall, PNT is dramatically easier to scale up compared to artificial methods. A single RCA and a single overnight culture at our normal experimental scale can in principle provide >10^9^ transformant CFU in 0.5 L of media.

While much remains to be done, our results so far already provide some guidance for designing plasmids to undergo efficient PNT in *V. natriegens*, much of which is not intuitive. Small and high-copy plasmids showed the highest TE in our panel. This suggests that multigene engineered systems can best be introduced serially as a multiplasmid system rather than all at once; serial transformation should be effective for libraries because TE can routinely reach 10%. Transformant growth rate showed a positive correlation with TE in the panel, but multiple high-TE plasmids had slower growth rates and cargo expression level did not correlate with TE, so fitness burden imposed by an introduced plasmid can be tolerated. However, understanding the sequence and functional determinants of PNT efficiency will require more thorough and systematic investigation of the variables that our initial results suggest are important. In particular, our work here does little to examine how plasmid properties might interact to affect TE.

While we generated our multimeric DNA through *in vitro* RCA, multimers can also form (and persist) *in vivo* through recombination between plasmid copies[87] (as demonstrated for *V. natriegens* in **Figure 9**); as part of plasmid or phagemid replication through rolling circle mechanisms and/or in exonuclease- or recombinase-deficient genetic backgrounds;[108,109] or as part of the SOS response.[110] Multimeric plasmid DNA produced *in vivo* in *E. coli* has been shown to effectively transform naturally competent *B. subtilis* in coculture, and bioinformatic analysis suggests such transfers have also occurred in nature.[110] Because of the large PNT efficiency advantage of multimeric tDNA and its occurrence in natural systems, multimers likely play an important role in horizontal plasmid transfer by natural transformation in the environment.[2] The contribution of natural transformation to horizontal gene transfer is commonly discussed only in terms of homology-based recombination with genomic integration of transgenes. Our findings add to the evidence[2,110–112] that this is too limited a picture and that PNT contributes meaningfully to the spread of plasmids between bacteria. The relationship between plasmid sequence and transformation efficiency is therefore likely to influence which plasmids are efficiently transferred through environmental HGT.

## Author contributions

**Conceptualization:** B W. Thuronyi.

**Data curation:** Ida Fan, Joshua Lee, Madeline Ohl, Aspen Pierson, Evelyn Qi, Mawusi Sefogbe, Arnav Singh, Maliha Rashid, Katherine Yu, Simms Berdy, Michelle Laker, and B W. Thuronyi.

**Formal analysis:** Ida Fan, Joshua Lee, Madeline Ohl, Aspen Pierson, Evelyn Qi, Shaoyang Ning, and B W. Thuronyi.

**Funding acquisition:** B W. Thuronyi.

**Investigation:** Ida Fan, Joshua Lee, Madeline Ohl, Aspen Pierson, Evelyn Qi, Madeline Jiang, Sofija Ortiz, Mawusi Sefogbe, Arnav Singh, Maliha Rashid, Katherine Yu, Simms Berdy, Sky Chui, Lily Clemens, Michelle Laker, Ashrita Iyengar, Ethan Jeon, Linden Niedeck, Shaoyang Ning, and B W. Thuronyi.

**Methodology:** Joshua Lee, Madeline Ohl, Aspen Pierson, Evelyn Qi, and B W. Thuronyi.

**Project administration:** B W. Thuronyi.

**Resources:** B W. Thuronyi.

**Supervision:** B W. Thuronyi.

**Validation:** Ida Fan, Joshua Lee, Madeline Ohl, Aspen Pierson, Evelyn Qi, Madeline Jiang, Sofija Ortiz, Mawusi Sefogbe, Arnav Singh, Maliha Rashid, Katherine Yu, Simms Berdy, Sky Chui, Lily Clemens, Michelle Laker, Ashrita Iyengar, Ethan Jeon, Linden Niedeck, and B W. Thuronyi.

**Visualization:** Ida Fan, Joshua Lee, Madeline Ohl, Aspen Pierson, Evelyn Qi, Arnav Singh, Maliha Rashid, Katherine Yu, and B W. Thuronyi.

**Writing - original draft:** B W. Thuronyi.

**Writing - review & editing:** Ida Fan, Joshua Lee, Madeline Ohl, Aspen Pierson, Evelyn Qi, Katherine Yu, Michelle Laker, Shaoyang Ning, and B W. Thuronyi.

## Acknowledgements

This work was supported by RUI Award 2401332 from the U.S. National Science Foundation to BWT and by funding from Williams College including Roche Research Fellowship awards to AP and ML. The authors thank Thuronyi lab group members from 2019–2026 for DNA construction, experimental, logistical, and moral support, and Justine Beringer, Dawn Schoorlemmer, and Deborah Morandi for administrative support. BWT thanks Dr. Ankur Dalia, Dr. Tanya Tschirhart, and Dr. David Specht for materials and advice, the Vnat Conference and Vnat Community Forum members, Cultivarium for organizing and executing the Vnat Community Sequencing Project, and Dr. Stephen DiFazio, Dr. David Rockcliffe, Dr. Clifford Weil, Dr. Diana Chu, and anonymous NSF reviewers, Dr. Jane Liu, Dr. Sarah Goh, Dr. Briana Burton, and Brenda Thomas MS for feedback on research proposals. BWT thanks PinkPantheress, Carly Rae Jepsen, Bad Snacks, Dua Lipa, Ninajirachi, and underscores for their assistance in preparing the manuscript. They are grateful to the owners of Sunset Cottage (Pleasant Lake, Statford NY) and to Dr. Anna Goldstein and Dr. Kyle Broaders for hosting them for writing retreats.

## Data availability statement

The data underlying this article are available in the article and in its online supplementary material. Key plasmids used in this work are available from Addgene as described in Supplementary Table 1. Genome annotations for sequenced *V. natriegens* strains are available in Supplementary File 1.

## References

1. Stewart GJ, Carlson CA. The biology of natural transformation. Annu Rev Microbiol 1986;40:211–35. 10.1146/annurev.mi.40.100186.001235.

2. Lorenz MG, Wackernagel W. Bacterial gene transfer by natural genetic transformation in the environment. Microbiol Rev 1994;58(3):563–602. 10.1128/mmbr.58.3.563-602.1994.

3. Kidane D, Ayora S, Sweasy JB et al. The cell pole: the site of cross talk between the DNA uptake and genetic recombination machinery. Crit Rev Biochem Mol Biol 2012;47(6):531–55. 10.3109/10409238.2012.729562.

4. Gryczan TJ, Contente S, Dubnau D. Characterization of Staphylococcus aureus plasmids introduced by transformation into Bacillus subtilis. J Bacteriol 1978;134(1):318–29. 10.1128/jb.134.1.318-329.1978.

5. Singer JT, Tuijl JJ van, Finnerty WR. Transformation and mobilization of cloning vectors in Acinetobacter spp. J Bacteriol 1986;165(1):301–3. 10.1128/jb.165.1.301-303.1986.

6. Vojcic L, Despotovic D, Martinez R et al. An efficient transformation method for Bacillus subtilis DB104. Appl Microbiol Biotechnol 2012;94(2):487–93. 10.1007/s00253-012-3987-2.

7. Falkenberg KB, Mol V, Maza Larrea AS de la et al. The ProUSER2.0 toolbox: Genetic parts and highly customizable plasmids for synthetic biology in Bacillus subtilis. ACS Synth Biol 2021;10(12):3278–89. 10.1021/acssynbio.1c00130.

8. Rodd AM, Jawad A, Nano FE. Bacillus subtilis small replicative plasmid collection incorporating five distinct origins of replication and compatible with Golden Gate DNA assembly. FEMS Microbiol Lett 2023;370:fnad039. 10.1093/femsle/fnad039.

9. Lee HH, Ostrov N, Wong BG et al. Vibrio natriegens, a new genomic powerhouse. In: bioRxiv. Preprint, 12 June 2016, 058487. 10.1101/058487.

10. Lee HH, Ostrov N, Wong BG et al. Functional genomics of the rapidly replicating bacterium Vibrio natriegens by CRISPRi. Nat Microbiol 2019;4(7):1105–13. 10.1038/s41564-019-0423-8.

11. Hoff J, Daniel B, Stukenberg D et al. Vibrio natriegens: an ultrafast-growing marine bacterium as emerging synthetic biology chassis. Environ Microbiol 2020;22(10):4394–408. 10.1111/1462-2920.15128.

12. Weinstock MT, Hesek ED, Wilson CM et al. Vibrio natriegens as a fast-growing host for molecular biology. Nat Methods 2016;13(10):849–51. 10.1038/nmeth.3970.

13. Hädrich M, Schulze C, Hoff J et al. Vibrio natriegens: Application of a Fast-Growing Halophilic Bacterium. Adv Biochem Eng Biotechnol published online 12 Nov. 2024. 10.1007/10_2024_271.

14. Hädrich M, Hoff J, Blombach B. Advances in metabolic engineering of Vibrio natriegens as an unconventional host for biotechnology. Metab Eng published online 18 Aug. 2025. 10.1016/j.ymben.2025.08.008.

15. Zhang Y, Sun Q, Liu Y et al. Development of a plasmid stabilization system in Vibrio natriegens for the high production of 1,3-propanediol and 3-hydroxypropionate. Bioresour Bioprocess 2021;8(1):125. 10.1186/s40643-021-00485-0.

16. Tietze L, Mangold A, Hoff MW et al. Identification and Cross-Characterisation of Artificial Promoters and 5’ Untranslated Regions in Vibrio natriegens. Front Bioeng Biotechnol 2022;10:826142. 10.3389/fbioe.2022.826142.

17. Carrillo Rincón AF, Farny NG. Unlocking the strength of inducible promoters in Gram-negative bacteria. Microb Biotechnol published online 3 Feb. 2023. 10.1111/1751-7915.14219.

18. Carrillo Rincón AF, Cabral AJ, Gyorgy A et al. A dual-inducible control system for multistep biosynthetic pathways. J Biol Eng 2024;18(1):68. 10.1186/s13036-024-00462-z.

19. Yong C, Rincón AFC, Joshi SHN et al. Plasmid copy number control offers a versatile tool in synthetic biology applications. Trends Biotechnol published online 23 Sept. 2026. 10.1016/j.tibtech.2026.07.005.

20. Tschirhart T, Shukla V, Kelly EE et al. Synthetic biology tools for the fast-growing marine bacterium Vibrio natriegens. ACS Synth Biol 2019;8(9):2069–79. 10.1021/acssynbio.9b00176.

21. Wu F, Chen W, Peng Y et al. Design and reconstruction of regulatory parts for fast-growing Vibrio natriegens synthetic biology. ACS Synth Biol July 2020;(acssynbio.0c00158). 10.1021/acssynbio.0c00158.

22. Stukenberg D, Hensel T, Hoff J et al. The Marburg Collection: A Golden Gate DNA Assembly Framework for Synthetic Biology Applications in Vibrio natriegens. ACS Synth Biol 2021;10(8):1904–19. 10.1021/acssynbio.1c00126.

23. Simpson CA, Podicheti R, Rusch DB et al. Diversity in natural transformation frequencies and regulation across Vibrio species. MBio 2019;10(6):e02788–19. 10.1128/mBio.02788-19.

24. Dalia TN, Hayes CA, Stolyar S et al. Multiplex Genome Editing by Natural Transformation (MuGENT) for Synthetic Biology in Vibrio natriegens. ACS Synth Biol 2017;6(9):1650–5. 10.1021/acssynbio.7b00116.

25. Specht DA, Sheppard TJ, Kennedy F et al. Efficient natural plasmid transformation of Vibrio natriegens enables zero-capital molecular biology. PNAS Nexus 2024;3(2):gad444. 10.1093/pnasnexus/pgad444.

26. Su C, Cui H, Wang W et al. Bioremediation of complex organic pollutants by engineered Vibrio natriegens. Nature 2025;642(8069):1024–33. 10.1038/s41586-025-08947-7.

27. Shin J, Rychel K, Palsson BO. Systems biology of competency in Vibrio natriegens is revealed by applying novel data analytics to the transcriptome. Cell Rep 2023;42(6):112619. 10.1016/j.celrep.2023.112619.

28. Stukenberg D, Hoff J, Faber A et al. NT-CRISPR, combining natural transformation and CRISPR-Cas9 counterselection for markerless and scarless genome editing in Vibrio natriegens. Commun Biol 2022;5(1):265. 10.1038/s42003-022-03150-0.

29. Wei E, Louie M, Dessimoz E et al. Outpacing *E. coli* : Development of *Vibrio natriegens* as a Next-Generation Cloning Host. In: bioRxiv. Preprint, bioRxiv, 12 Feb. 2026, 2026.02.11.705132. 10.64898/2026.02.11.705132.

30. Suckow G, Seitz P, Blokesch M. Quorum sensing contributes to natural transformation of Vibrio cholerae in a species-specific manner. J Bacteriol 2011;193(18):4914–24. 10.1128/JB.05396-11.

31. Matthey N, Blokesch M. The DNA-Uptake Process of Naturally Competent Vibrio cholerae. Trends Microbiol 2016;24(2):98–110. 10.1016/j.tim.2015.10.008.

32. Dubnau D, Blokesch M. Mechanisms of DNA Uptake by Naturally Competent Bacteria. Annu Rev Genet 2019;53:217–37. 10.1146/annurev-genet-112618-043641.

33. Chen I, Dubnau D. DNA uptake during bacterial transformation. Nat Rev Microbiol 2004;2(3):241–9. 10.1038/nrmicro844.

34. Seitz P, Blokesch M. DNA-uptake machinery of naturally competent Vibrio cholerae. Proc Natl Acad Sci U S A 2013;110(44):17987–92. 10.1073/pnas.1315647110.

35. Serrano E, Carrasco B, Gilmore JL et al. RecA Regulation by RecU and DprA During Bacillus subtilis Natural Plasmid Transformation. Front Microbiol 2018;9:1514. 10.3389/fmicb.2018.01514.

36. Dalia TN, Dalia AB. SbcB facilitates natural transformation in Vibrio cholerae in an exonuclease-independent manner. J Bacteriol 2025;207(1):e0041924. 10.1128/jb.00419-24.

37. Martin B, García P, Castanié MP et al. The recA gene of Streptococcus pneumoniae is part of a competence-induced operon and controls lysogenic induction. Mol Microbiol 1995;15(2):367–79. 10.1111/j.1365-2958.1995.tb02250.x.

38. Hu Y, Zheng J, Zhang J. Natural transformation in Acinetobacter baumannii W068: A genetic analysis reveals the involvements of the CRP, XcpV, XcpW, TsaP, and TonB2. Front Microbiol 2021;12:738034. 10.3389/fmicb.2021.738034.

39. Saunders CW, Guild WR. Monomer plasmid DNA transforms Streptococcus pneumoniae. Mol Gen Genet 1981;181(1):57–62. 10.1007/bf00339005.

40. Kidane D, Carrasco B, Manfredi C et al. Evidence for different pathways during horizontal gene transfer in competent Bacillus subtilis cells. PLoS Genet 2009;5(9):e1000630. 10.1371/journal.pgen.1000630.

41. Bikard D, Loot C, Baharoglu Z et al. Folded DNA in action: hairpin formation and biological functions in prokaryotes. Microbiol Mol Biol Rev 2010;74(4):570–88. 10.1128/MMBR.00026-10.

42. Michel B, Niaudet B, Ehrlich SD. Intramolecular recombination during plasmid transformation of Bacillus subtilis competent cells. EMBO J 1982;1(12):1565–71. 10.1002/j.1460-2075.1982.tb01356.x.

43. Mottes M, Grandi G, Sgaramella V et al. Different specific activities of the monomeric and oligomeric forms of plasmid DNA in transformation of B. subtilis and E. coli. Mol Gen Genet 1979;174(3):281–6. 10.1007/BF00267800.

44. Canosi U, Morelli G, Trautner TA. The relationship between molecular structure and transformation efficiency of some S. aureus plasmids isolated from B. subtilis. Mol Gen Genet 1978;166(3):259–67. 10.1007/BF00267617.

45. Jiang X, Palazzotto E, Wybraniec E et al. Automating Cloning by Natural Transformation. ACS Synth Biol Nov. 2020;(acssynbio.0c00240). 10.1021/acssynbio.0c00240.

46. Nero TM, Dalia TN, Wang JCY et al. ComM is a hexameric helicase that promotes branch migration during natural transformation in diverse Gram-negative species. Nucleic Acids Res 2018;46(12):6099–111. 10.1093/nar/gky343.

47. Paul JH, Thurmond JM, Frischer ME et al. Intergeneric natural plasmid transformation between E. coli and a marine Vibrio species. Mol Ecol 1992;1(1):37–46. 10.1111/j.1365-294x.1992.tb00153.x.

48. Frischer ME, Thurmond JM, Paul JH. Natural plasmid transformation in a high-frequency-of-transformation marine Vibrio strain. Appl Environ Microbiol 1990;56(11):3439–44. 10.1128/aem.56.11.3439-3444.1990.

49. Jeffrey WH, Paul JH, Gregory J. Stewart. Natural Transformation of a Marine Vibrio Species by Plasmid DNA. Microb Ecol 1990;19(3):259–68. http://www.jstor.org/stable/4251122.

50. Frischer ME, Stewart GJ, Paul JH. Plasmid transfer to indigenous marine bacterial populations by natural transformation. FEMS Microbiol Ecol 1994;15(1–2):127–35. 10.1111/j.1574-6941.1994.tb00237.x.

51. Canosi U, Iglesias A, Trautner TA. Plasmid transformation in Bacillus subtilis: effects of insertion of Bacillus subtilis DNA into plasmid pC194. Mol Gen Genet 1981;181(4):434–40. 10.1007/BF00428732.

52. Bensi G, Iglesias A, Canosi U et al. Plasmid transformation in Bacillus subtilis. The significance of partial homology between plasmid and recipient cell DNAs. Mol Gen Genet 1981;184(3):400–4. 10.1007/BF00352512.

53. Esteban JA, Salas M, Blanco L. Fidelity of phi 29 DNA polymerase. Comparison between protein-primed initiation and DNA polymerization. J Biol Chem 1993;268(4):2719–26. 10.1016/s0021-9258(18)53833-3.

54. Blanco L, Bernad A, Lázaro JM et al. Highly efficient DNA synthesis by the phage phi 29 DNA polymerase. Symmetrical mode of DNA replication. J Biol Chem 1989;264(15):8935–40. https://www.ncbi.nlm.nih.gov/pubmed/2498321.

55. Nelson JR, Cai YC, Giesler TL et al. TempliPhi, phi29 DNA polymerase based rolling circle amplification of templates for DNA sequencing. Biotechniques 2002;**Suppl**:44–7. https://www.ncbi.nlm.nih.gov/pubmed/12083397.

56. Dean FB, Nelson JR, Giesler TL et al. Rapid amplification of plasmid and phage DNA using Phi 29 DNA polymerase and multiply-primed rolling circle amplification. Genome Res 2001;11(6):1095–9. 10.1101/gr.180501.

57. Gestal AM, Liew EF, Coleman NV. Natural transformation with synthetic gene cassettes: new tools for integron research and biotechnology. Microbiology 2011;157(Pt 12):3349–60. 10.1099/mic.0.051623-0.

58. Zhang XZ, Zhang YHP. Simple, fast and high-efficiency transformation system for directed evolution of cellulase in Bacillus subtilis. Microb Biotechnol 2011;4(1):98–105. 10.1111/j.1751-7915.2010.00230.x.

59. Shafikhani S, Siegel RA, Ferrari E et al. Generation of large libraries of random mutants in Bacillus subtilis by PCR-based plasmid multimerization. Biotechniques 1997;23(2):304–10. 10.2144/97232rr01.

60. You C, Zhang XZ, Zhang YHP. Simple cloning via direct transformation of PCR product (DNA Multimer) to Escherichia coli and Bacillus subtilis. Appl Environ Microbiol 2012;78(5):1593–5. 10.1128/AEM.07105-11.

61. Jeon E, Shen Z, Christ S et al. CloneCoordinate: Open-source software for collaborative DNA construction. ACS Synth Biol 2025;14(12):4802–18. 10.1021/acssynbio.5c00582.

62. Segall-Shapiro TH, Sontag ED, Voigt CA. Engineered promoters enable constant gene expression at any copy number in bacteria. Nat Biotechnol 2018;36(4):352–8. 10.1038/nbt.4111.

63. Faber A, Politan RJ, Stukenberg D et al. Expanding genetic engineering capabilities in Vibrio natriegens with the Vnat Collection. Nucleic Acids Res 2025;53(13):gkaf580. 10.1093/nar/gkaf580.

64. Cavaleiro AM, Kim SH, Seppälä S et al. Accurate DNA Assembly and Genome Engineering with Optimized Uracil Excision Cloning. ACS Synth Biol 2015;4(9):1042–6. 10.1021/acssynbio.5b00113.

65. Nisson PE, Rashtchian A, Watkins PC. Rapid and efficient cloning of Alu-PCR products using uracil DNA glycosylase. PCR Methods Appl 1991;1(2):120–3. 10.1101/gr.1.2.120.

66. Smith C, Day PJ, Walker MR. Generation of cohesive ends on PCR products by UDG-mediated excision of dU, and application for cloning into restriction digest-linearized vectors. PCR Methods Appl 1993;2(4):328–32. 10.1101/gr.2.4.328.

67. Singhal H, Ren YR, Kern SE. Improved DNA electrophoresis in conditions favoring polyborates and lewis acid complexation. PLoS One 2010;5(6):e11318. 10.1371/journal.pone.0011318.

68 Mitchell K. Faster, Even Cooler DNA Gels! Bitesize Bio. Science Squared Ltd., 9 July 2016. https://bitesizebio.com/25078/faster-even-cooler-dna-gels/ (1 July 2025, date last accessed).

69. Tschirhart T, Wang Z, Leary DH et al. Genetic transformation of the model quorum sensing bacterium Vibrio campbellii by electroporation. Genes (Basel) 2025;16(6):626. 10.3390/genes16060626.

70. Jett BD, Hatter KL, Huycke MM et al. Simplified agar plate method for quantifying viable bacteria. Biotechniques 1997;23(4):648–50. 10.2144/97234bm22.

71. Hecht A, Endy D, Salit M et al. When wavelengths collide: Bias in cell abundance measurements due to expressed fluorescent proteins. ACS Synth Biol 2016;5(9):1024–7. 10.1021/acssynbio.6b00072.

72. Meier F, Williams T, Paulsen I. Welly: a web-tool for visualizing growth curves from microplate data. Bioinform Adv 2025;5(1):vbaf038. 10.1093/bioadv/vbaf038.

73. Holcombe AO, Kovacs M, Aust F et al. Documenting contributions to scholarly articles using CRediT and tenzing. PLoS One 2020;15(12):e0244611. 10.1371/journal.pone.0244611.

74. Lo Scrudato M, Blokesch M. The regulatory network of natural competence and transformation of Vibrio cholerae. PLoS Genet 2012;8(6):e1002778. 10.1371/journal.pgen.1002778.

75. Blokesch M, Schoolnik GK. The extracellular nuclease Dns and its role in natural transformation of Vibrio cholerae. J Bacteriol 2008;190(21):7232–40. 10.1128/JB.00959-08.

76. Dalia TN, Yoon SH, Galli E et al. Enhancing Multiplex Genome Editing by Natural Transformation (MuGENT) via inactivation of ssDNA exonucleases. In: Cold Spring Harbor Laboratory. Preprint, 21 May 2017, 127308. 10.1101/127308.

77. Agilent Technologies Inc. Agilent Genomic DNA ScreenTape Data Sheet. 2017. https://www.agilent.com/cs/library/datasheets/public/5991-2115EN.pdf (22 Nov. 2026, date last accessed).

78. Wu F, Liang Y, Zhang Y et al. [Construction of seamless genome editing system for fast-growing Vibrio natriegens]. Sheng Wu Gong Cheng Xue Bao 2020;36(11):2387–97. 10.13345/j.cjb.200157.

79. Glasgo LD, Lukasiak KL, Zinser ER. Expanding the capabilities of MuGENT for large-scale genetic engineering of the fastest-replicating species, Vibrio natriegens. Microbiol Spectr 2024;12(6):e0396423. 10.1128/spectrum.03964-23.

80. Forsten E, Gerdes S, Petri R et al. Unraveling the impact of pH, sodium concentration, and medium osmolality on Vibrio natriegens in batch processes. BMC Biotechnol 2024;24(1):63. 10.1186/s12896-024-00897-8.

81. Coppens L, Tschirhart T, Leary DH et al. Vibrio natriegens genome-scale modeling reveals insights into halophilic adaptations and resource allocation. Mol Syst Biol 2023;19(4):e10523. 10.15252/msb.202110523.

82. Smith AD, Tschirhart T, Compton J et al. Rapid, high-titer biosynthesis of melanin using the marine bacterium Vibrio natriegens. Front Bioeng Biotechnol 2023;11:1239756. 10.3389/fbioe.2023.1239756.

83. Dalia AB, Dalia TN. Spatiotemporal analysis of DNA integration during natural transformation reveals a mode of nongenetic inheritance in bacteria. Cell 2019;179(7):1499–1511.e10. 10.1016/j.cell.2019.11.021.

84. Manen D, Caro L. The replication of plasmid pSC101. Mol Microbiol 1991;5(2):233–7. 10.1111/j.1365-2958.1991.tb02103.x.

85. Honda Y, Sakai H, Hiasa H et al. Functional division and reconstruction of a plasmid replication origin: molecular dissection of the oriV of the broad-host-range plasmid RSF1010. Proc Natl Acad Sci U S A 1991;88(1):179–83. 10.1073/pnas.88.1.179.

86. Shao B, Rammohan J, Anderson DA et al. Single-cell measurement of plasmid copy number and promoter activity. Nat Commun 2021;12(1):1–9. 10.1038/s41467-021-21734-y.

87. Crozat E, Fournes F, Cornet F et al. Resolution of multimeric forms of circular plasmids and chromosomes. In: Plasmids: Biology and Impact in Biotechnology and Discovery. n.p.: American Society of Microbiology, 2015, 157–73. 10.1128/microbiolspec.plas-0025-2014.

88. Summers DK, Sherratt DJ. Multimerization of high copy number plasmids causes instability: Cole 1 encodes a determinant essential for plasmid monomerization and stability. Cell 1984;36(4):1097–103. 10.1016/0092-8674(84)90060-6.

89. Summers DK, Beton CW, Withers HL. Multicopy plasmid instability: the dimer catastrophe hypothesis. Mol Microbiol 1993;8(6):1031–8. 10.1111/j.1365-2958.1993.tb01648.x.

90. Field CM, Summers DK. Multicopy plasmid stability: revisiting the dimer catastrophe. J Theor Biol 2011;291:119–27. 10.1016/j.jtbi.2011.09.006.

91. Bedbrook JR, Ausubel FM. Recombination between bacterial plasmids leading to the formation of plasmid multimers. Cell 1976;9(4 PT 2):707–16. 10.1016/0092-8674(76)90134-3.

92. Meyer R. Replication and conjugative mobilization of broad host-range IncQ plasmids. Plasmid 2009;62(2):57–70. 10.1016/j.plasmid.2009.05.001.

93. Meyer R. Site-specific recombination at oriT of plasmid R1162 in the absence of conjugative transfer. J Bacteriol 1989;171(2):799–806. 10.1128/jb.171.2.799-806.1989.

94. Zakova N, Szatmari GB. Site-specific recombination between ColE1 cer and NTP16 nmr sites in vivo. Mol Gen Genet 1995;247(4):509–14. 10.1007/bf00293154.

95. Cornet F, Mortier I, Patte J et al. Plasmid pSC101 harbors a recombination site, psi, which is able to resolve plasmid multimers and to substitute for the analogous chromosomal Escherichia coli site dif. J Bacteriol 1994;176(11):3188–95. 10.1128/jb.176.11.3188-3195.1994.

96. Kittleson JT, Cheung S, Anderson JC. Rapid optimization of gene dosage in E. coli using DIAL strains. J Biol Eng 2011;5(1):10. 10.1186/1754-1611-5-10.

97. Joshi SHN, Yong C, Gyorgy A. Inducible plasmid copy number control for synthetic biology in commonly used E. coli strains. Nat Commun 2022;13(1). 10.1038/s41467-022-34390-7.

98. Rouches MV, Xu Y, Cortes LBG et al. A plasmid system with tunable copy number. Nat Commun 2022;13(1):3908. 10.1038/s41467-022-31422-0.

99. Liu B, Seet ZRD, Peng X et al. Engineering plasmids with synthetic origins of replication. Nat Commun 2026;17(1):2255. 10.1038/s41467-026-68907-1.

100. Stedman MJM, Deselaers S, Braus SAG et al. Molecular interplay between ComEC domains allows for selective degradation of the non-translocating strand during natural transformation. Nucleic Acids Res 2025;53(18):gkaf932. 10.1093/nar/gkaf932.

101. Hahn J, DeSantis M, Dubnau D. Mechanisms of Transforming DNA Uptake to the Periplasm of Bacillus subtilis. MBio 2021;12(3):e0106121. 10.1128/mBio.01061-21.

102. Burghard-Schrod M, Kilb A, Krämer K et al. Single-Molecule Dynamics of DNA Receptor ComEA, Membrane Permease ComEC, and Taken-Up DNA in Competent Bacillus subtilis Cells. J Bacteriol 2022;204(3):e0057221. 10.1128/jb.00572-21.

103. Lopez P, Espinosa M, Stassi DL et al. Facilitation of plasmid transfer in Streptococcus pneumoniae by chromosomal homology. J Bacteriol 1982;150(2):692–701. 10.1128/jb.150.2.692-701.1982.

104. Matthey N, Stutzmann S, Stoudmann C et al. Neighbor predation linked to natural competence fosters the transfer of large genomic regions in Vibrio cholerae. Elife 2019;8. 10.7554/eLife.48212.

105. Stemmer WP. Rapid evolution of a protein in vitro by DNA shuffling. Nature 1994;370(6488):389–91. 10.1038/370389a0.

106. New England Biolabs. Table 10 on NEB® 5-alpha Competent E. coli (High Efficiency) | DH5α | NEB. n.d. https://www.neb.com/en-us/products/c2987-neb-5-alpha-competent-e-coli-high-efficiency (23 Nov. 2026, date last accessed).

107. New England Biolabs. Table 1 on NEB® 10-beta Electrocompetent E. coli | NEB. n.d. https://www.neb.com/en-us/products/c3020-neb-10-beta-electrocompetent-e-coli (23 Nov. 2026, date last accessed).

108. Viret JF, Alonso JC. Generation of linear multigenome-length plasmid molecules in Bacillus subtilis. Nucleic Acids Res 1987;15(16):6349–67. 10.1093/nar/15.16.6349.

109. Viret JF, Bravo A, Alonso JC. Recombination-dependent concatemeric plasmid replication. Microbiol Rev 1991;55(4):675–83. 10.1128/mmbr.55.4.675-683.1991.

110. Cheng YY, Zhou Z, Papadopoulos JM et al. Efficient plasmid transfer via natural competence in a microbial co-culture. Mol Syst Biol 30 Jan. 2023:e11406. 10.15252/msb.202211406.

111. Fondi M, Bacci G, Brilli M et al. Exploring the evolutionary dynamics of plasmids: the Acinetobacter pan-plasmidome. BMC Evol Biol 2010;10(1):59. 10.1186/1471-2148-10-59.

112. Keen EC, Bliskovsky VV, Malagon F et al. Novel “Superspreader” Bacteriophages Promote Horizontal Gene Transfer by Transformation. MBio 2017;8(1). 10.1128/mBio.02115-16.

