## Supplementary Figures S1-S8 for "Sequences of plasmids strongly influence their natural transformation efficiency in *Vibrio natriegens*"

### Supplementary Information for: “Sequences of plasmids strongly influence their natural transformation efficiency in *Vibrio natriegens*”


Ida Fan [1†], Joshua Lee [1†], Madeline Ohl [1†], Aspen Pierson [1†], Evelyn Qi [1†], Madeline Jiang [1], Sofija Ortiz [1], Mawusi Sefogbe [1], Arnav Singh [1], Maliha Rashid [1], Katherine Yu [1], Simms Berdy [1], Sky Chui [1], Lily Clemens [1], Michelle Laker [1], Ashrita Iyengar [1], Ethan Jeon [1], Linden Niedeck [1], Shaoyang Ning [1], B W. Thuronyi [1]

[1] Williams College, Williamstown, MA 01267, USA  [†] These authors contributed equally to this work.

Correspondence should be addressed to B W. Thuronyi; E-mail: bwt2@williams.edu.


#### Supplementary Files and Tables List

**Supplementary File 1.** Strains of *V. natriegens* used in this work and their genotypes based on nanopore sequencing (.xls)

**Supplementary Table 1.** Plasmid sequences (.xls)

**Supplementary Table 2.** Sequencing results for plasmids isolated from *V. natriegens* transformants (.xls)

**Supplementary Table 3.** Transformant phenotypes tabulation (.xls)

**Supplementary File 2.** Transformation efficiency data and RCA and tDNA information (.xls)

**Supplementary File 3.** Plate reader experiment raw data and analysis (.xls)

**Supplementary File 4.** Welly growth analysis reports for plate reader experiment (.zip of .html files)

**Supplementary File 5.** CloneCoordinate cloning data for plasmids and other DNA samples used in this work (gSheet): CloneCoordinate Fan et al 2026

**Supplementary File 6.** Prism files for all Figures (.zip of .prism files)

**Supplementary File 7.** Data processing and calculations (.xls)

**Supplementary File 8.** Electropherograms of RCAs from genomic DNA ScreenTape analysis (.pdf)

#### Supplementary Figures (this document):


**Figure S1.** Agarose gel electrophoresis of PCR amplicons for pMAO085 ... 2

**Figure S2.** RCA performance over time ... 3

**Figure S3.** Effects of ExoV pretreatment of template DNA before RCA ... 4

**Figure S4.** Growth and reporter expression for transformants with atypical phenotypes on solid media. 5

**Figure S5.** Read length histograms for Plasmidsaurus nanopore sequencing of two BsmBI-digested pMAO085 RCAs ... 6

**Figure S6.** Transformation efficiency vs. modal multimer length for RCAs used in titrations ... 7

**Figure S7.** Comparison across competent strains of transformation efficiency as a function of RCA tDNA amount ... 8

**Figure S8.** Transformation efficiency correlation with transformant physiology ... 9

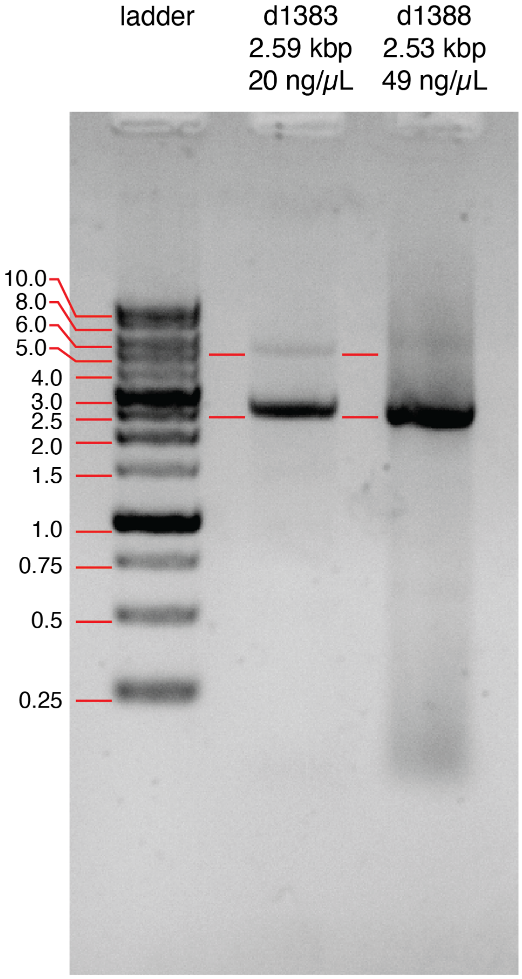


**Figure S1.** Agarose gel electrophoresis of PCR amplicons for pMAO085. Ladder bands are labeled in kbp. Pairs of red lines between lanes are at the same vertical position. Amplicon d1383 contains the full sequence of pMAO085 and ends with a repeat of the first 55 bp. Amplicon d1388 contains all but 4 bp of pMAO085 (the deletion is between the mCherry cassette terminator and the origin) so that there is no overlap between its ends. Concentrations were determined by absorbance at 260 nm. 3 µL of each amplicon was loaded on the gel. 2 µL of each amplicon (40 ng and 98 ng respectively) was tested in PNT of s438 and no transformant CFU were observed in 100 µL plated (TE $< 10^{-7.6}$).

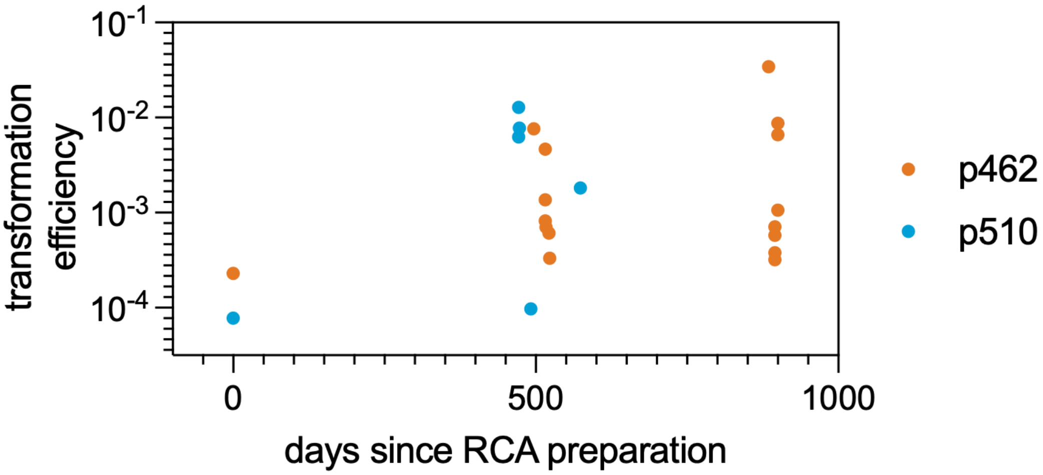


**Figure S2.** RCA performance over time. Each point represents a TE measurement using 2 µL of the indicated RCA of pMAO085. 15 of 22 points represent biological replicates while the remainder are repeat transformations using the same overnight culture. Neither individual RCA nor the combined data show a significant linear relationship with time.

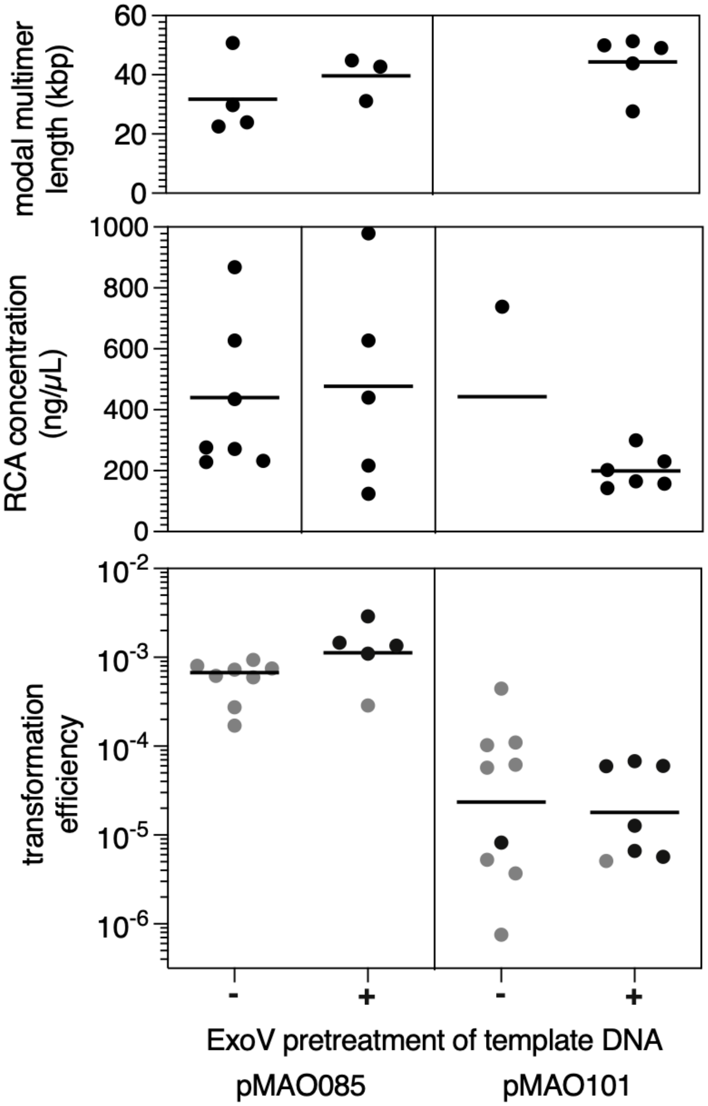


**Figure S3.** Effects of ExoV pretreatment of template DNA before RCA. Each data point represents a distinct RCA. Points in black represent mean TE from at least 2 measurements while points in gray represent single TE measurements. Bars show the mean value. Concentration of dsDNA in each RCA mixture is the mean of at least 2 measurements. Transformation efficiency was measured using 2 µL of RCA. pMAO085 bears the pMB1-M origin, which is high copy in *E. coli*, and nanopore sequencing of minipreps showed <5% of reads mapping to the *E. coli* genome. pMAO101 bears the RSF1010 origin, making it low copy in *E. coli* (although in *V. natriegens* both plasmids are high copy)[1], and minipreps routinely showed >10% of nanopore sequencing reads mapping to the *E. coli* genome (median 13.5%, n=8, **m2724, 14.8 m2748, 19.1 m3213, 15 m3259, 12.8 m3537, 13 m3976, 14 m3977, 7 m3975, 0% gDNA Plasmidsaurus**) There is no significant difference in modal multimer length, concentration, or TE from ExoV pretreatment for either plasmid.

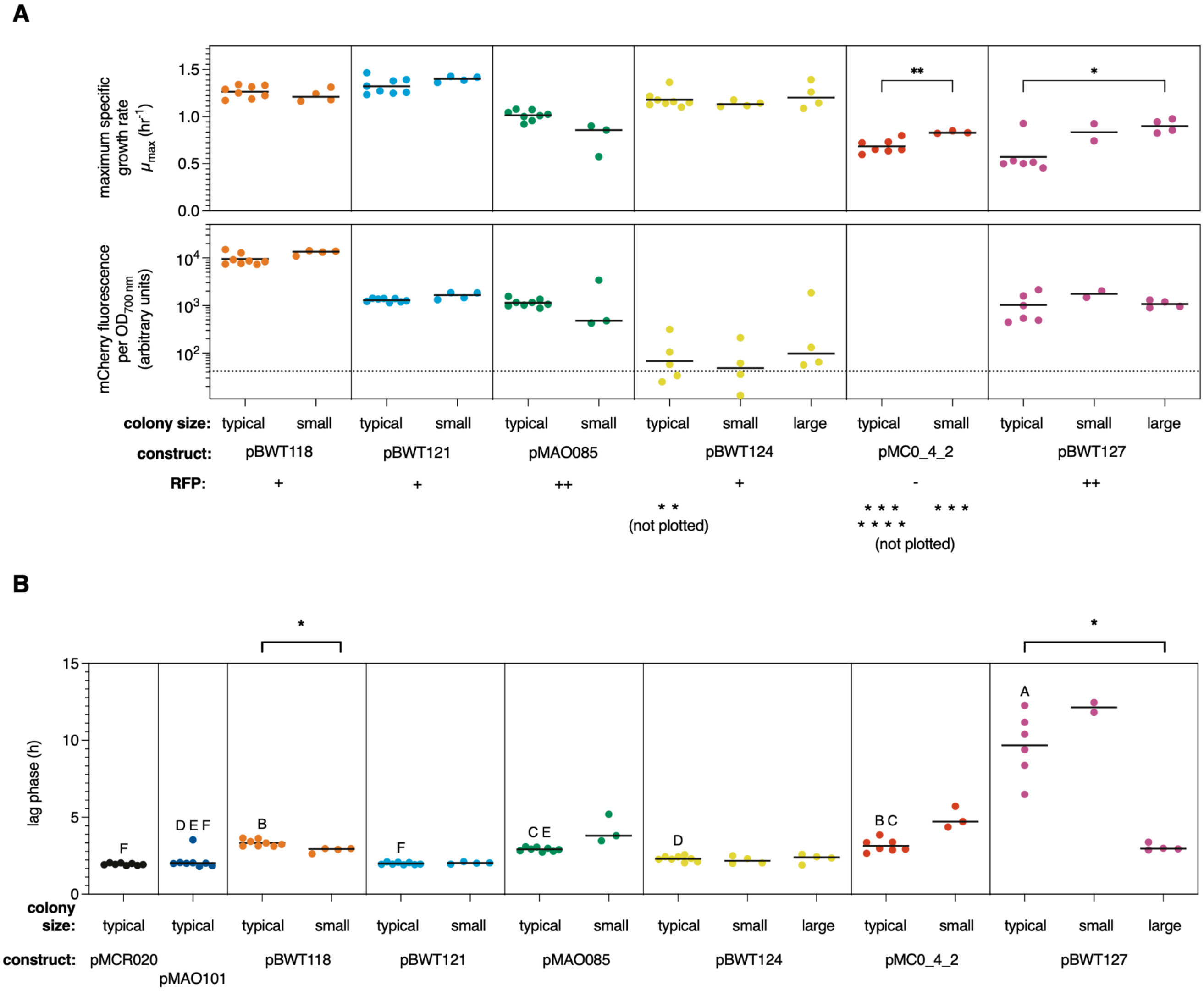


**Figure S4.** Growth and reporter expression for transformants with atypical phenotypes on solid media. (**A**) Maximum specific growth rates (top) and mCherry expression (bottom) in liquid culture. Measurements were made as described in **Figure 7B** and values for typical colony sizes are reproduced from that Figure. Asterisks represent values of ≤10 units, which were not plotted. mCherry cassettes are indicated with - (none), + (medium expression, L3S1P53 terminator, pJ23107/B0034), or ++ (high expression, pJ23111/B0030).[1] Points show measurements of biological replicates assessed during a single experiment. Bars show the mean value. Mean values were compared for colony types of the same construct. pMC0_4_2 and pBWT127 (typical *vs.* large) colonies showed significant differences in maximum growth rate. No mCherry fluorescence per $OD_{700}$ mean values were significantly different.[STATS] pMC0_4_2 mCherry fluorescence per $OD_{700}$ values were all zero and were not included in the significance tests. (**B**) Lag phase lengths for typical and atypical-phenotype transformants. Time = 0 corresponds to the start of incubation at 30 ºC. Lag phase lengths were determined using Welly default parameters (tangent-intercept method).[2]

**A**

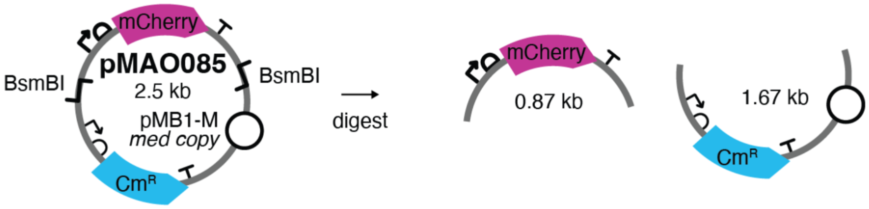


**B**

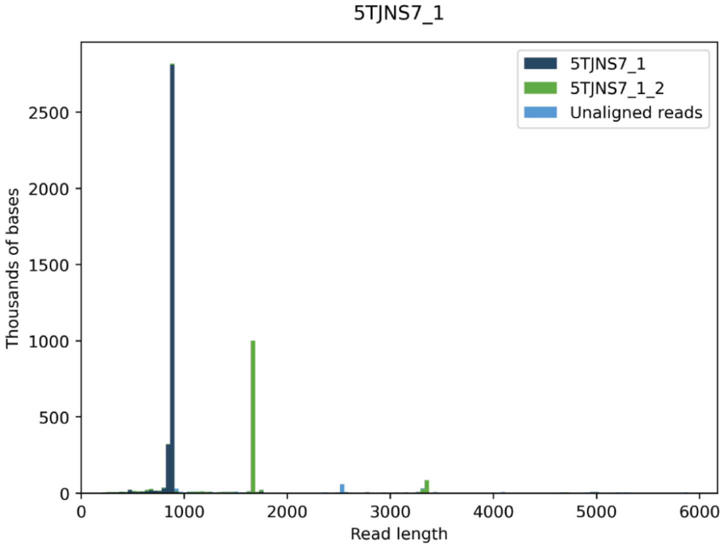


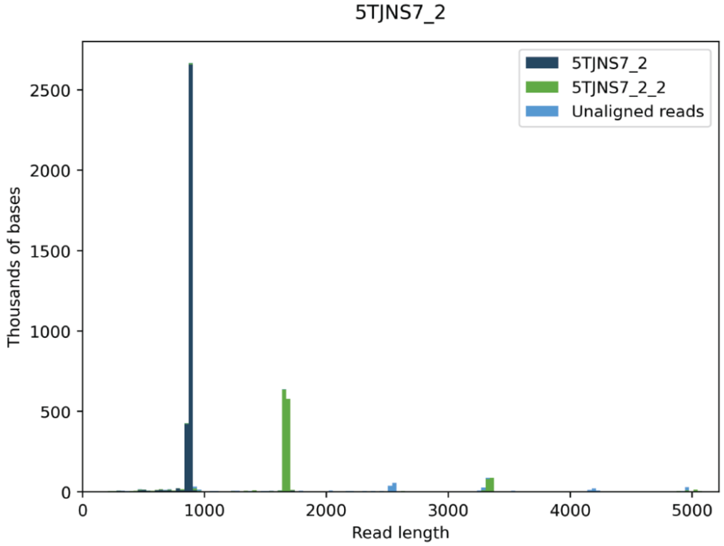


**Figure S5. (A**) Map of pMAO085 and location of BsmBI sites. (**B**) Read length histograms for Plasmidsaurus nanopore sequencing of two independently prepared and sequenced BsmBI-digested pMAO085 RCAs (top and bottom). The navy and green bars represent the two expected BsmBI digest fragments of pMAO085. Unaligned reads are in light blue. Some unaligned reads represent full-length plasmid (cut on either side but not internally).

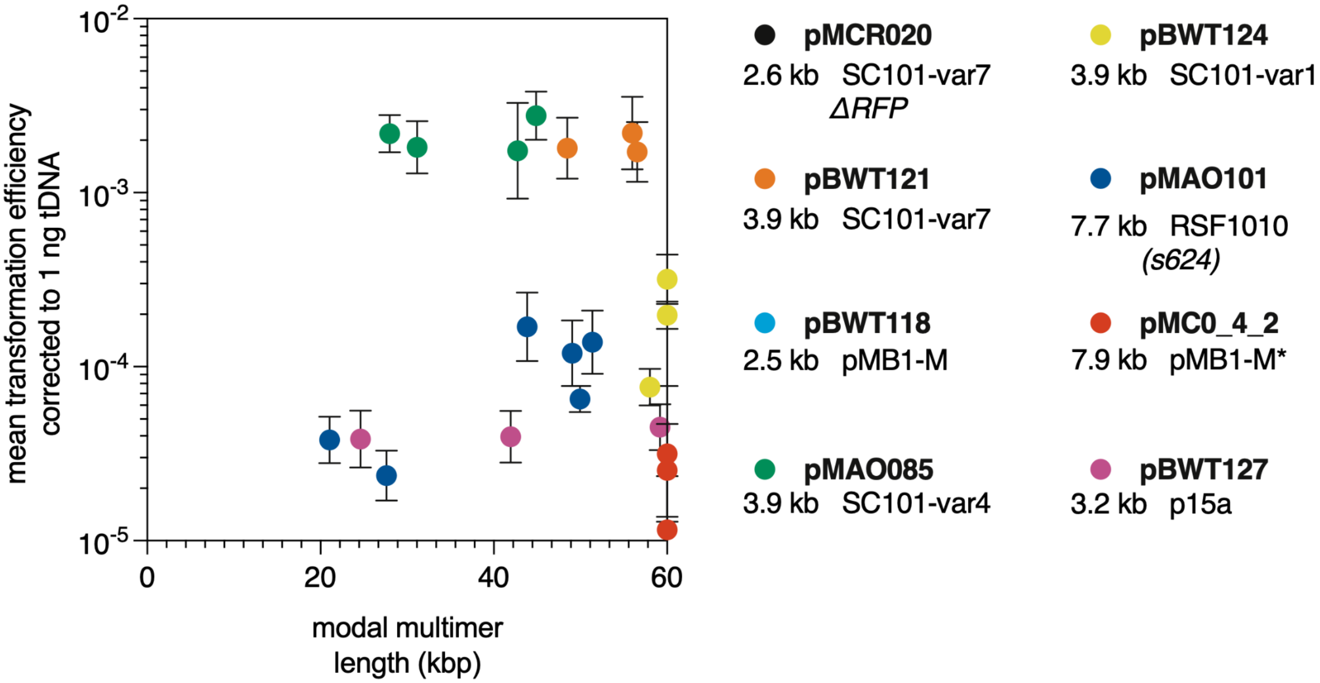



**Figure S6.** Transformation efficiency vs. modal multimer length for RCAs used in titrations. Each point represents an independent RCA used in the titrations in **Figure 10**. TEs from **Figure 10** are each adjusted to 1 ng tDNA by subtracting the tDNA mass used for each data point multiplied by the slope of the fit line for that plasmid. Points show the mean values and error bars represent the standard error of the mean. Linear regressions for pMAO101 ($p = 0.0012$) and pBWT124 ($p = 0.0014$) showed significant slopes, with $R^2$ values of 0.16 and 0.29 respectively.

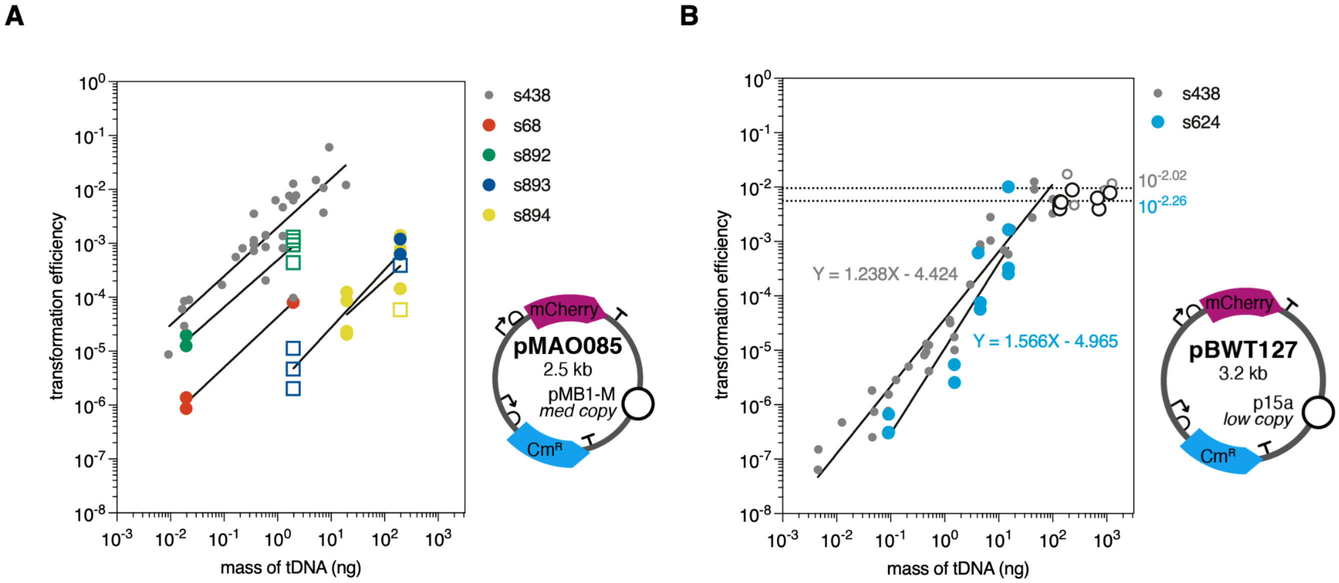


**Figure S7.** Comparison across competent strains of transformation efficiency as a function of RCA tDNA amount. (**A**) Titration of pMAO085 tDNA. The points and fit line from **Figure 10** (s438) are shown in gray. Points for other strains are derived from a single RCA tested in 2 (s68) or 3 (other strains) separate experiments. Points shown as open squares were measured using 1 plate each to determine total and transformant CFU determination (rather than the usual triplicate plating). There is no significant difference in slope for any of the fit lines across strains. (**B**) Titration of pBWT127 tDNA. The points and fit line from **Figure 10** (s438) are shown in gray. Filled points for s624 (light blue) are derived from 5 distinct RCAs tested in 7 separate experiments. The point at which TE becomes saturated (no slope) is determined by minimizing the overall sum of squared residuals while prioritizing continuity between the linear fit and the saturation value, which is labeled on the right y-axis and shown as a dotted horizontal line. Points at saturation are shown as open black circles (s624) or open gray circles (s438). There is no significant difference in slope between the fit lines or the saturation TE between strains (n=4 points per strain).

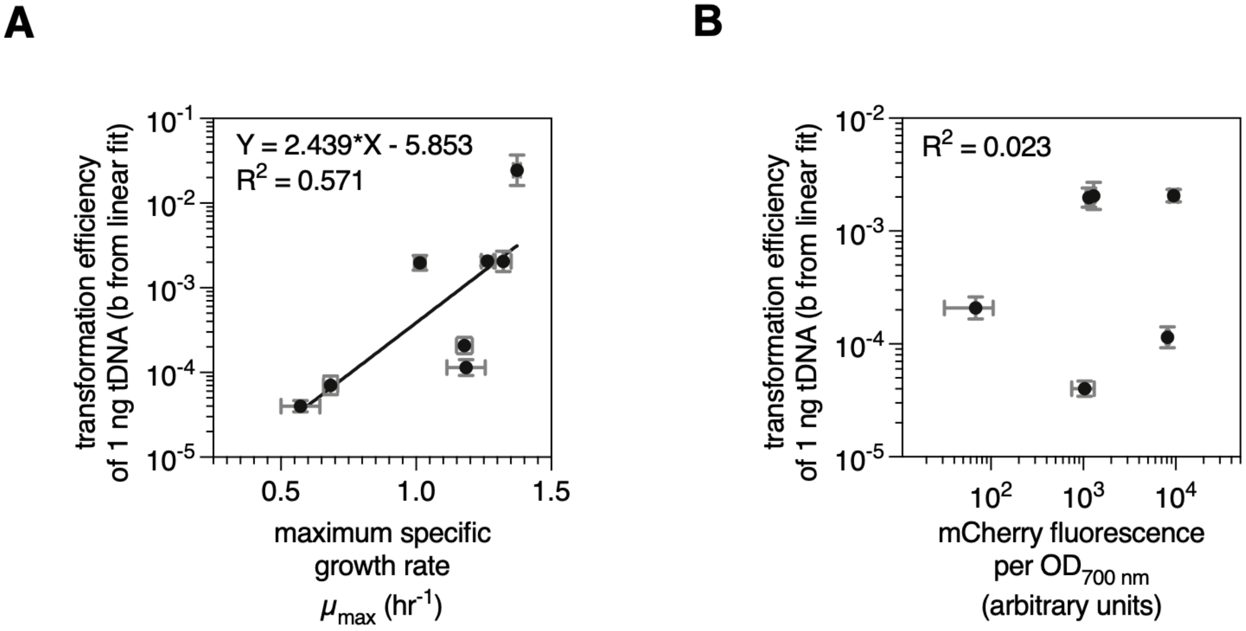


**Figure S8.** Transformation efficiency correlation with transformant physiology. Plot y-axes show the y-intercept from the regression lines in **Figure 10**, which gives the TE of 1 ng tDNA, while x-axes show mean values from **Figure 7B**. Vertical error bars represent the standard error of the intercepts from linear regression. Horizontal error bars represent standard error of the mean. (**A**) TE as a function of growth rate. The linear regression shown has a significant slope ($p = 0.029$). If the two lowest-TE plasmids are omitted, $R^2 = 0.20$ and the slope is not significantly different from zero ($p = 0.37$). (**B**) TE as a function of mCherry expression. Slope was not significant for a linear fit to the data.

### References


1. Stukenberg D, Hensel T, Hoff J *et al.* The Marburg Collection: A Golden Gate DNA Assembly Framework for Synthetic Biology Applications in Vibrio natriegens. *ACS Synth Biol* 2021;**10**(8):1904–19. https://doi.org/10.1021/acssynbio.1c00126.

2. Meier F, Williams T, Paulsen I. Welly: a web-tool for visualizing growth curves from microplate data. *Bioinform Adv* 2025;**5**(1):vbaf038. https://doi.org/10.1093/bioadv/vbaf038.
