## Supplementary Files 1-8 and Tables S1-S3 for "Sequences of plasmids strongly influence their natural transformation efficiency in *Vibrio natriegens*": Welly growth_analysis_report - individual.html


### Growth Analysis Report

Generated by Welly — Bacterial Growth Curve Analysis Tool


#### Figure 1  Individual Well Growth Curves

Growth curves (OD600nm vs time) for each well, arranged in plate layout. All wells share the same y-axis scale.


#### Figure 2  Maximum OD Heatmap

Heatmap of the maximum OD600nm reached per well. Colour scale: YlOrRd.

---


#### Figure 3  Growth Curves (Mean ± SD)

Optical density at 600 nm over time, grouped by sample. Error bars represent ±1 SD across replicates.

#### Figure 4  Log-Transformed Growth Curves

Natural logarithm of OD vs time. Linear regions indicate exponential growth phase.

---


#### Figure 5  Specific Growth Rate (μ) Kinetics

Instantaneous specific growth rate at each time point, calculated as the slope of ln(OD) vs time
using a 5-point sliding window linear regression. Units: h^−1^.

#### Figure 6  Growth Parameters (Mean ± SD)

**a)** μ_max_: max slope of ln(OD) vs time (5-pt window). Units: h^−1^.

**b)** Doubling time: t_d_ = ln(2)/μ_max_. Units: h.

**c)** Lag phase (λ): tangent intercept method at μ_max_. Units: h.

**d)** Area under the curve (AUC): trapezoidal integration of OD vs time. Units: OD·h.

Report generated by **Welly** — Growth Curve Analysis Tool for 96- and 384-well Microplate Readers.  
For comments or feature requests, please email felix.meier@mq.edu.au.
