## Supplementary Files 1-8 and Tables S1-S3 for "Sequences of plasmids strongly influence their natural transformation efficiency in *Vibrio natriegens*": Supplementary File 8 Electropherograms of RCA samples from genomic DNA ScreenTape analysis.pdf

### Filename: 2026-03-09 - 13.17.53 - manual ladder adj 260908 BWT.gDNA

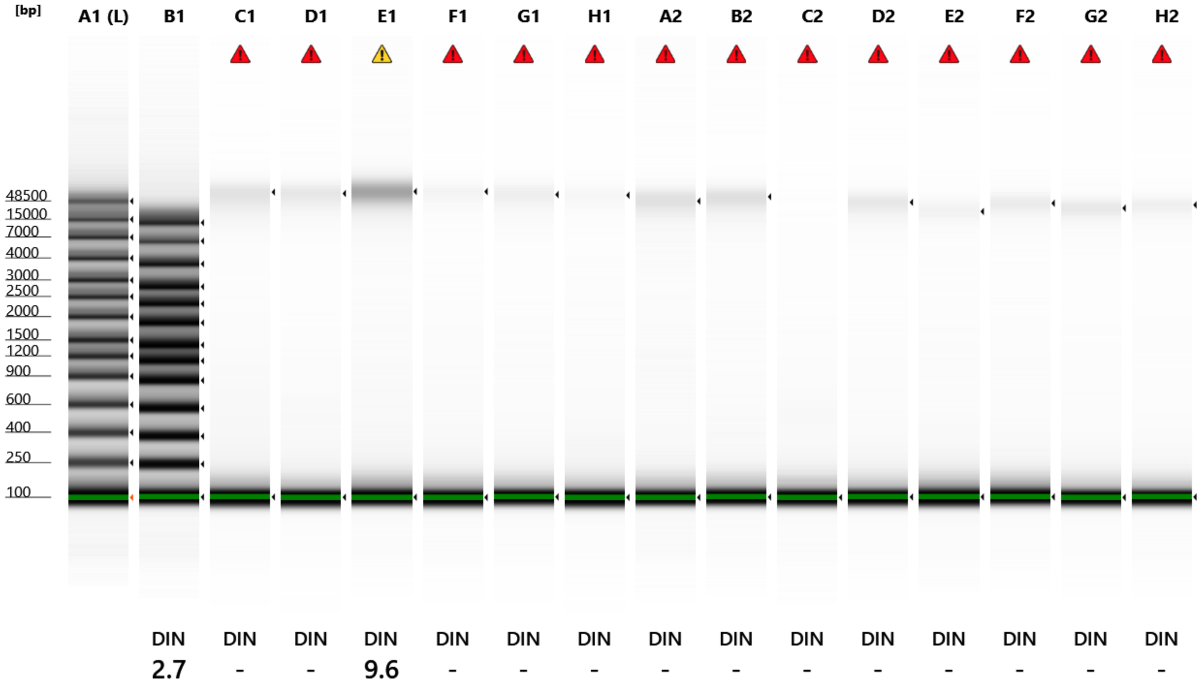


Default image (Contrast 100%)

#### A1: Ladder

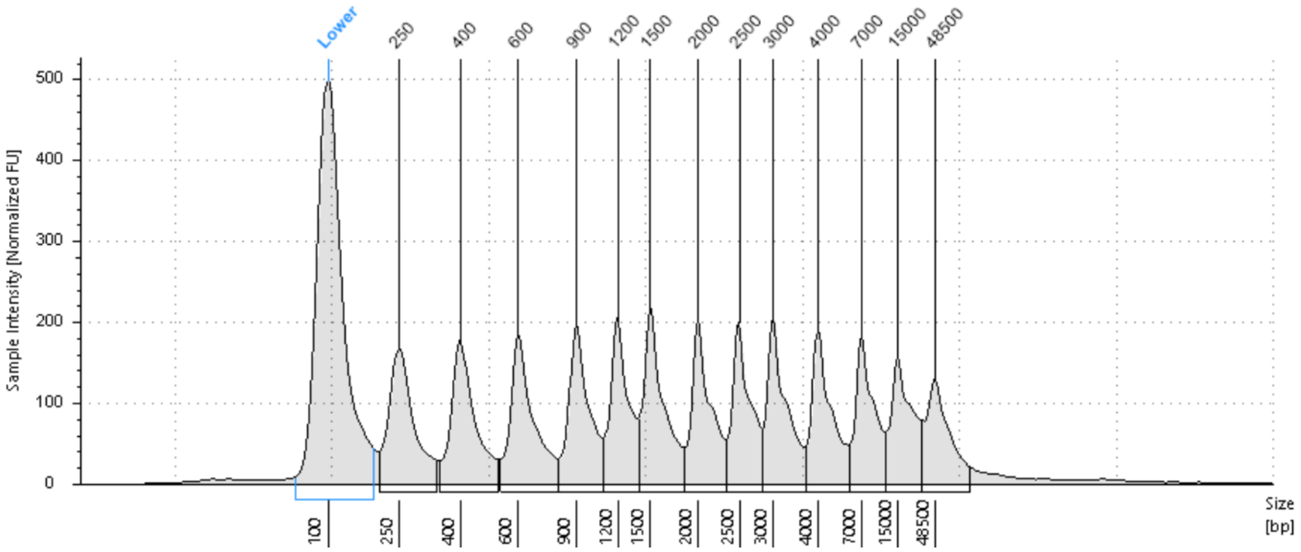


##### Sample Table

| Well | DIN | Conc. [ng/µl] | Sample Description | Alert | Observations |
| --- | --- | --- | --- | --- | --- |
| A1 | - | 32.4 | Ladder | | Ladder; Sizing Changed |

##### Peak Table

| Size [bp] | Calibrated Conc. [ng/µl] | Assigned Conc. [ng/µl] | % Integrated Area | From [bp] | To [bp] | Peak Comment | Observations |
| --- | --- | --- | --- | --- | --- | --- | --- |
| 100 | 8.50 | 8.50 | - | 66 | 179 | | Lower Marker |
| 250 | 2.68 | - | 8.37 | 195 | 332 | | |
| 400 | 2.68 | - | 8.37 | 339 | 523 | | |
| 600 | 2.71 | - | 8.48 | 527 | 793 | | |
| 900 | 2.56 | - | 8.00 | 793 | 1087 | | |
| 1200 | 2.43 | - | 7.61 | 1087 | 1384 | | |
| 1500 | 2.86 | - | 8.96 | 1384 | 1836 | | |
| 2000 | 2.49 | - | 7.80 | 1836 | 2332 | | |
| 2500 | 2.33 | - | 7.29 | 2332 | 2836 | | |
| 3000 | 2.56 | - | 8.01 | 2836 | 3684 | | |
| 4000 | 2.37 | - | 7.42 | 3684 | 6009 | | |
| 7000 | 2.22 | - | 6.93 | 6009 | 11670 | | |
| 15000 | 2.11 | - | 6.61 | 11670 | 24838 | | |
| 48500 | 1.97 | - | 6.15 | 24838 | 78749 | | |

## C1: p305

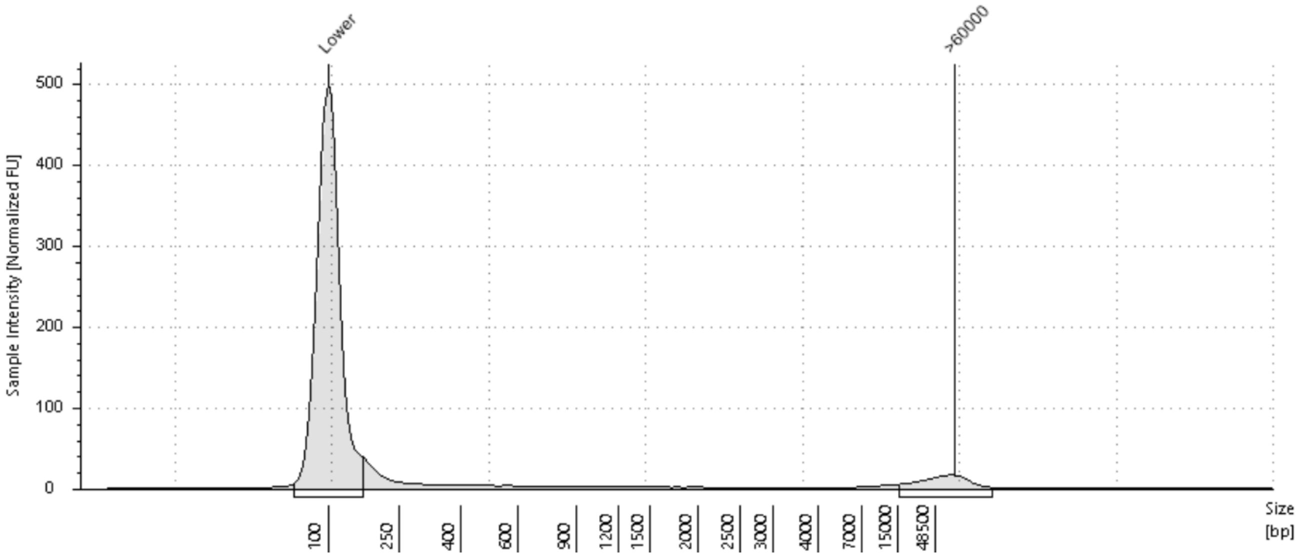


##### Sample Table

| Well | DIN | Conc. [ng/µl] | Sample Description | Alert | Observations |
| --- | --- | --- | --- | --- | --- |
| C1 | - | 1.93 | p305 | ⚠ | Sample concentration outside functional range for DIN and the assay; DIN Edited (Ladder sizing changed) |

##### Peak Table

| Size [bp] | Calibrated Conc. [ng/µl] | Assigned Conc. [ng/µl] | % Integrated Area | From [bp] | To [bp] | Peak Comment | Observations |
| --- | --- | --- | --- | --- | --- | --- | --- |
| 100 | 8.50 | 8.50 | - | 63 | 155 | | Lower Marker |
| >60000 | 0.583 | - | 64.91 | 15037 | >60000 | | |
| - | - | - | - | - | - | | Sample Well |

# D1: p306

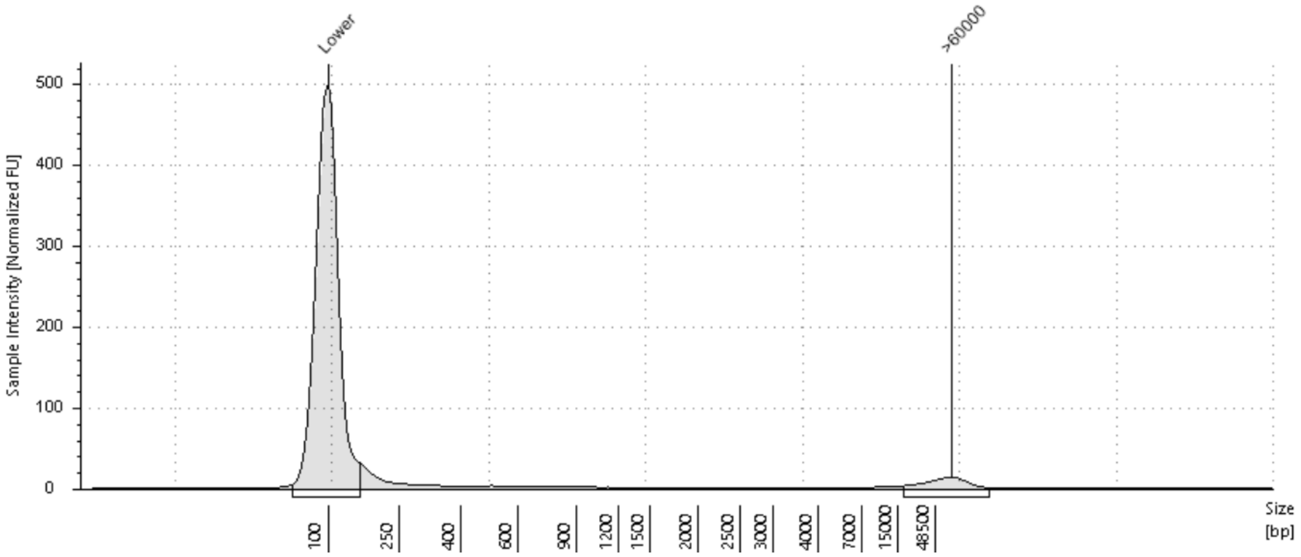


#### Sample Table

| Well | DIN | Conc. [ng/µl] | Sample Description | Alert | Observations |
| --- | --- | --- | --- | --- | --- |
| D1 | - | 1.48 | p306 | 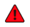 | Sample concentration outside functional range for DIN and the assay; DIN Edited (Ladder sizing changed) |

#### Peak Table

| Size [bp] | Calibrated Conc. [ng/µl] | Assigned Conc. [ng/µl] | % Integrated Area | From [bp] | To [bp] | Peak Comment | Observations |
| --- | --- | --- | --- | --- | --- | --- | --- |
| 100 | 8.50 | 8.50 | - | 63 | 151 | | Lower Marker |
| >60000 | 0.434 | - | 63.56 | 16635 | >60000 | | |
| - | - | - | - | - | - | | Sample Well |

# E1: p307

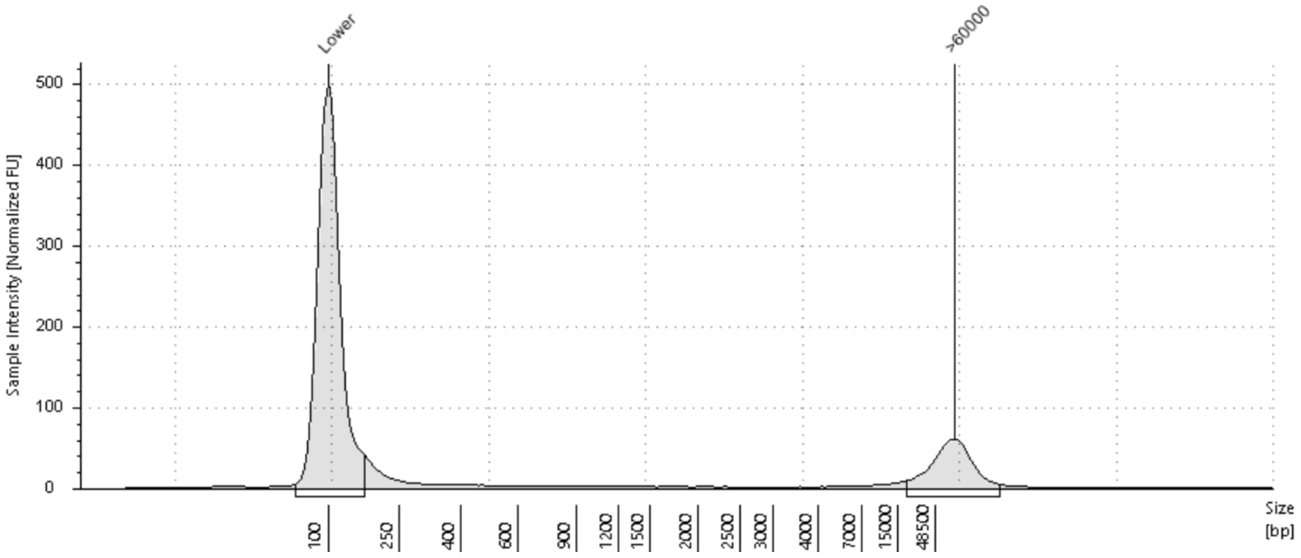


#### Sample Table

| Well | DIN | Conc. [ng/µl] | Sample Description | Alert | Observations |
| --- | --- | --- | --- | --- | --- |
| E1 | 9.6 | 3.65 | p307 | ⚠ | Sample concentration outside functional range for DIN and the assay; DIN Edited (Ladder sizing changed) |

#### Peak Table

| Size [bp] | Calibrated Conc. [ng/µl] | Assigned Conc. [ng/µl] | % Integrated Area | From [bp] | To [bp] | Peak Comment | Observations |
| --- | --- | --- | --- | --- | --- | --- | --- |
| 100 | 8.50 | 8.50 | - | 66 | 160 | | Lower Marker |
| >60000 | 1.82 | - | 48.96 | 18140 | >60000 | | |
| - | - | - | - | - | - | | Sample Well |

## F1: p319

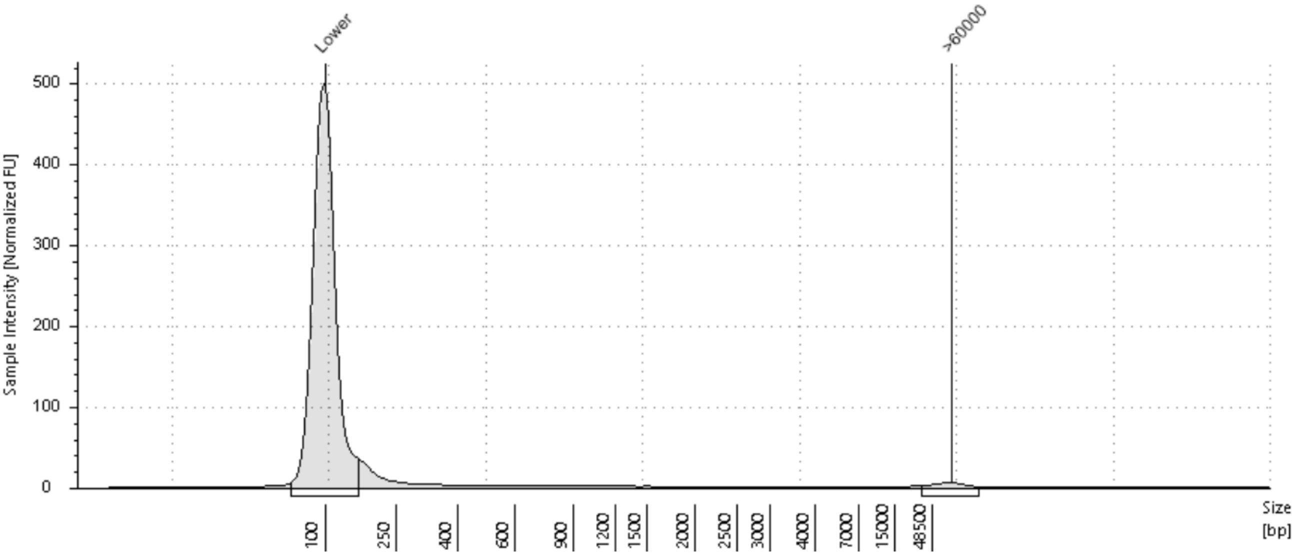


##### Sample Table

| Well | DIN | Conc. [ng/µl] | Sample Description | Alert | Observations |
| --- | --- | --- | --- | --- | --- |
| F1 | - | 1.32 | p319 | 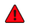 | Sample concentration outside functional range for DIN and the assay; DIN Edited (Ladder sizing changed) |

##### Peak Table

| Size [bp] | Calibrated Conc. [ng/µl] | Assigned Conc. [ng/µl] | % Integrated Area | From [bp] | To [bp] | Peak Comment | Observations |
| --- | --- | --- | --- | --- | --- | --- | --- |
| 100 | 8.50 | 8.50 | - | 65 | 152 | | Lower Marker |
| >60000 | 0.146 | - | 69.87 | 26216 | >60000 | | |
| - | - | - | - | - | - | | Sample Well |

## G1: p320

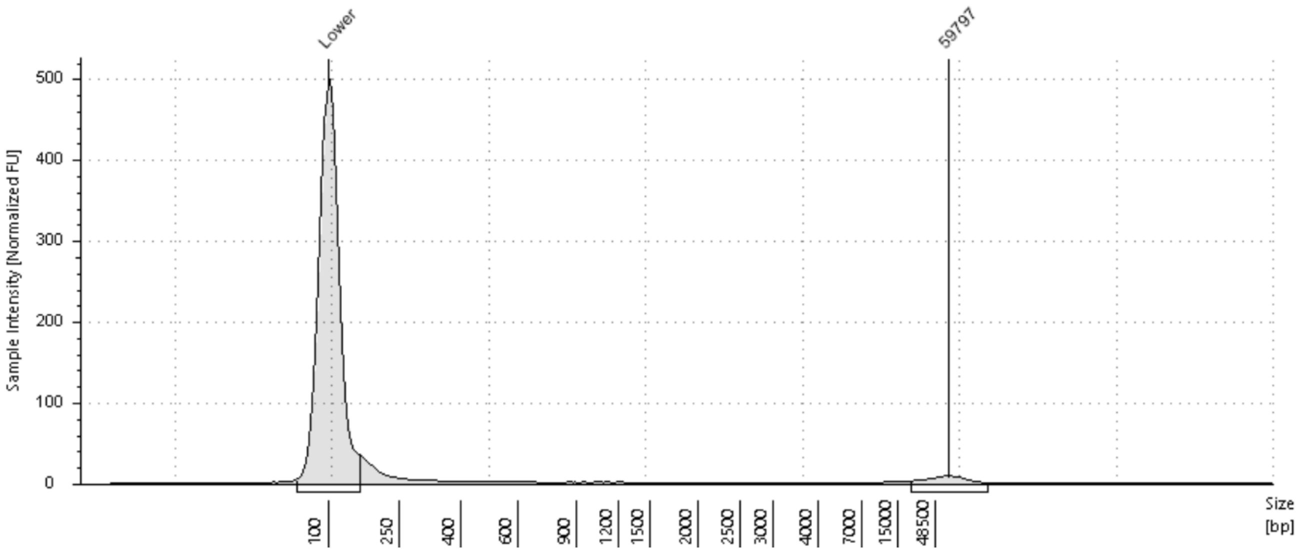


##### Sample Table

| Well | DIN | Conc. [ng/µl] | Sample Description | Alert | Observations |
| --- | --- | --- | --- | --- | --- |
| G1 | - | 1.45 | p320 | 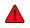 | Sample concentration outside functional range for DIN and the assay; DIN Edited (Ladder sizing changed) |

##### Peak Table

| Size [bp] | Calibrated Conc. [ng/µl] | Assigned Conc. [ng/µl] | % Integrated Area | From [bp] | To [bp] | Peak Comment | Observations |
| --- | --- | --- | --- | --- | --- | --- | --- |
| 100 | 8.50 | 8.50 | - | 66 | 150 | | Lower Marker |
| 59797 | 0.301 | - | 41.93 | 19291 | >60000 | | |
| - | - | - | - | - | - | | Sample Well |



© Agilent Technologies, Inc. 2023

# H1: p346

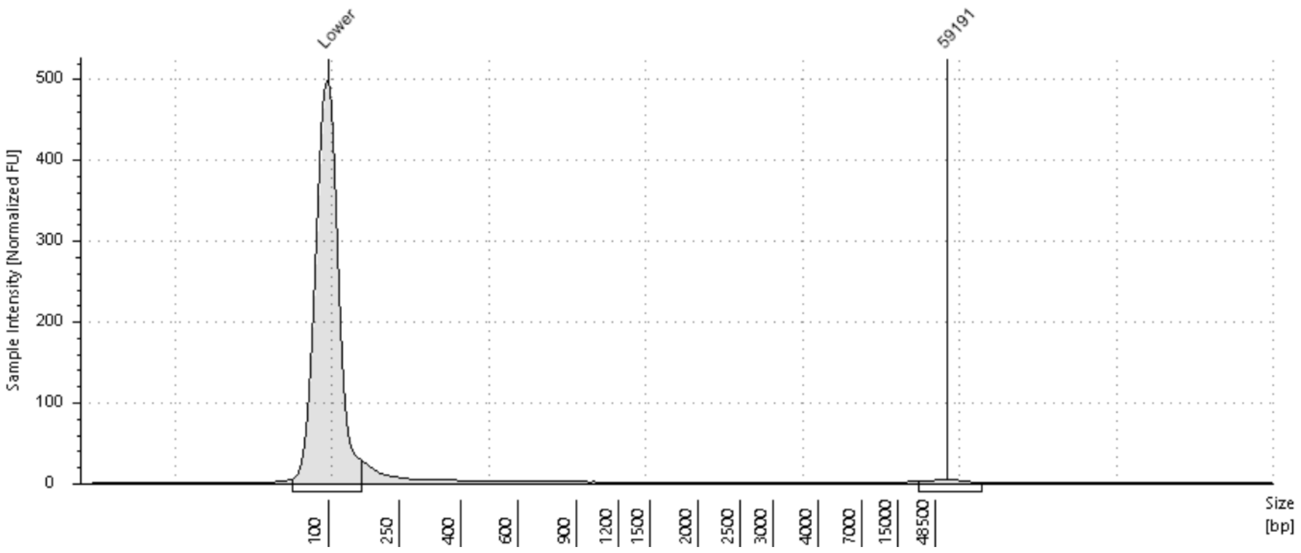


#### Sample Table

| Well | DIN | Conc. [ng/µl] | Sample Description | Alert | Observations |
|---|---|---|---|---|---|
| H1 | - | 1.18 | p346 | 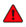 | Sample concentration outside functional range for DIN and the assay; DIN Edited (Ladder sizing changed) |

#### Peak Table

| Size [bp] | Calibrated Conc. [ng/µl] | Assigned Conc. [ng/µl] | % Integrated Area | From [bp] | To [bp] | Peak Comment | Observations |
|---|---|---|---|---|---|---|---|
| 100 | 8.50 | 8.50 | - | 63 | 153 | | Lower Marker |
| 59191 | 0.116 | - | 100.00 | 22854 | >60000 | | |

## A2: p332

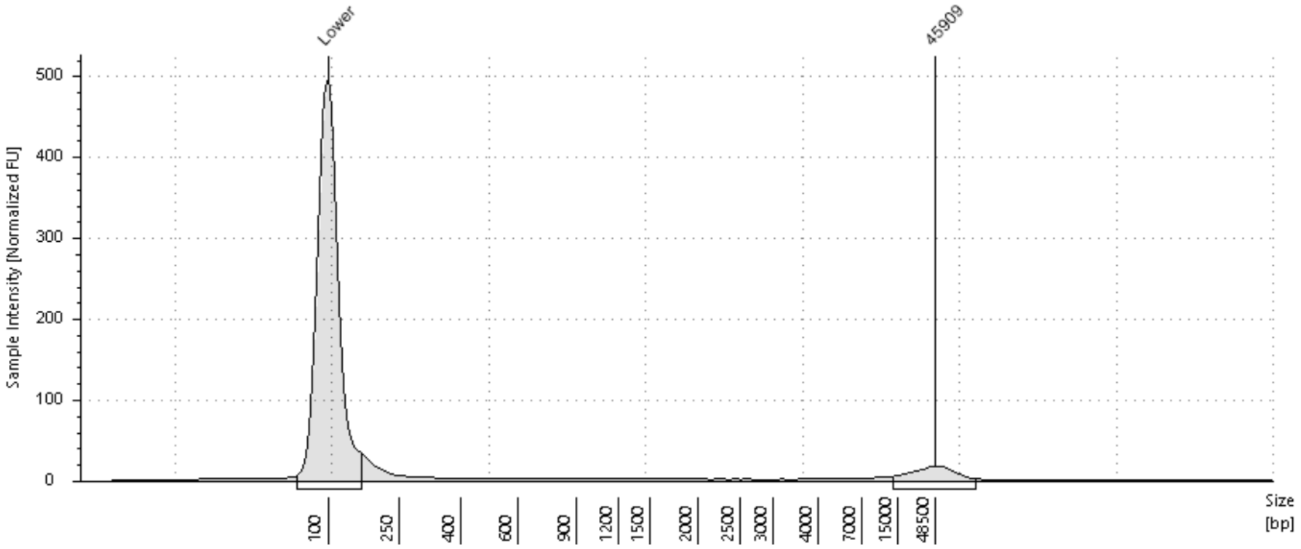


##### Sample Table

| Well | DIN | Conc. [ng/µl] | Sample Description | Alert | Observations |
| --- | --- | --- | --- | --- | --- |
| A2 | - | 2.26 | p332 | 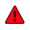 | Sample concentration outside functional range for DIN and the assay; DIN Edited (Ladder sizing changed) |

##### Peak Table

| Size [bp] | Calibrated Conc. [ng/µl] | Assigned Conc. [ng/µl] | % Integrated Area | From [bp] | To [bp] | Peak Comment | Observations |
| --- | --- | --- | --- | --- | --- | --- | --- |
| 100 | 8.50 | 8.50 | - | 67 | 152 | | Lower Marker |
| 45909 | 0.611 | - | 35.05 | 13548 | >60000 | | |
| - | - | - | - | - | - | | Sample Well |

# B2: p338

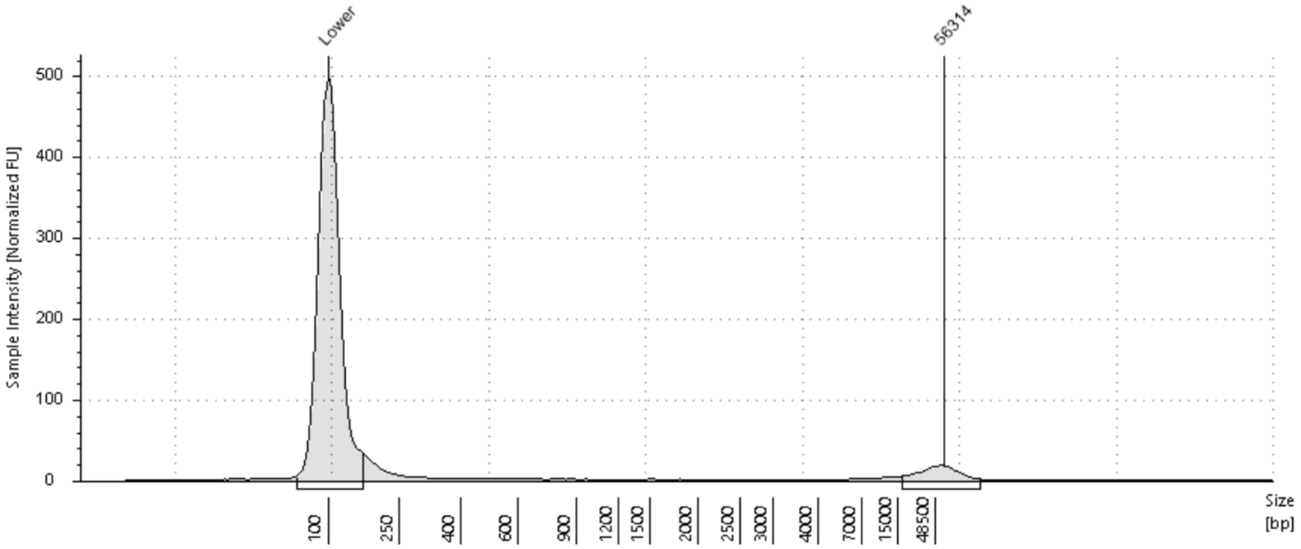


#### Sample Table

| Well | DIN | Conc. [ng/µl] | Sample Description | Alert | Observations |
|---|---|---|---|---|---|
| B2 | - | 1.94 | p338 | ⚠ | Sample concentration outside functional range for DIN and the assay; DIN Edited (Ladder sizing changed) |

#### Peak Table

| Size [bp] | Calibrated Conc. [ng/µl] | Assigned Conc. [ng/µl] | % Integrated Area | From [bp] | To [bp] | Peak Comment | Observations |
|---|---|---|---|---|---|---|---|
| 100 | 8.50 | 8.50 | - | 66 | 154 | | Lower Marker |
| 56314 | 0.574 | - | 44.21 | 16049 | >60000 | | |
| - | - | - | - | - | - | | Sample Well |

## D2: p309

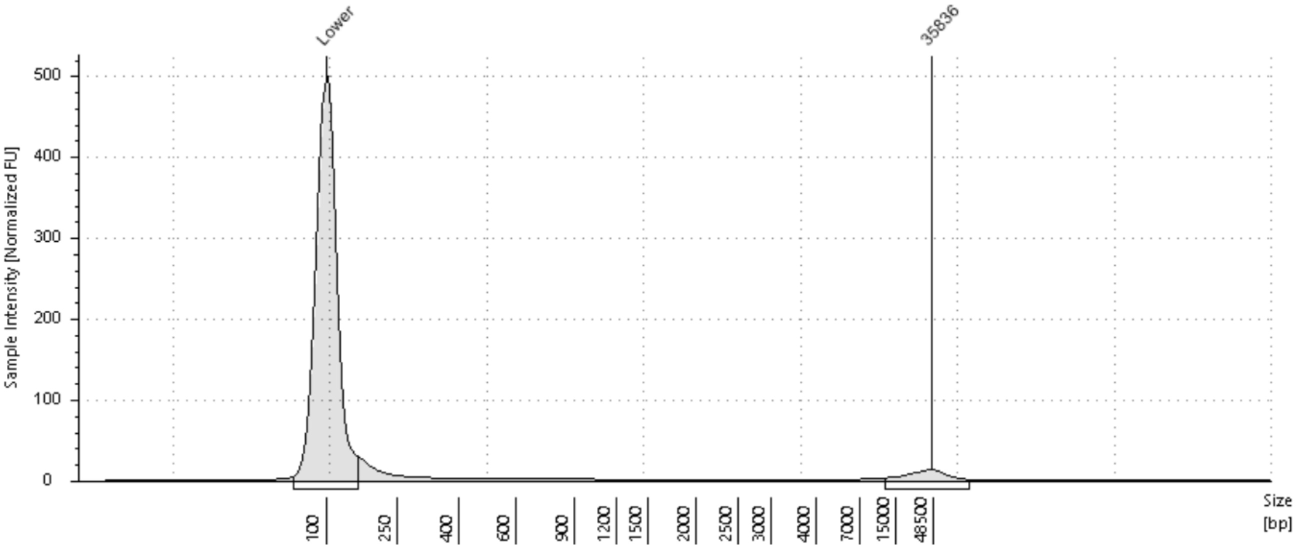



##### Sample Table

| Well | DIN | Conc. [ng/µl] | Sample Description | Alert | Observations |
|---|---|---|---|---|---|
| D2 | - | 1.57 | p309 | 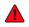 | Sample concentration outside functional range for DIN and the assay; DIN Edited (Ladder sizing changed) |

##### Peak Table

| Size [bp] | Calibrated Conc. [ng/µl] | Assigned Conc. [ng/µl] | % Integrated Area | From [bp] | To [bp] | Peak Comment | Observations |
|---|---|---|---|---|---|---|---|
| 100 | 8.50 | 8.50 | - | 66 | 150 | | Lower Marker |
| 35836 | 0.432 | - | 66.87 | 11761 | >60000 | | |
| - | - | - | - | - | - | | Sample Well |

## E2: p310

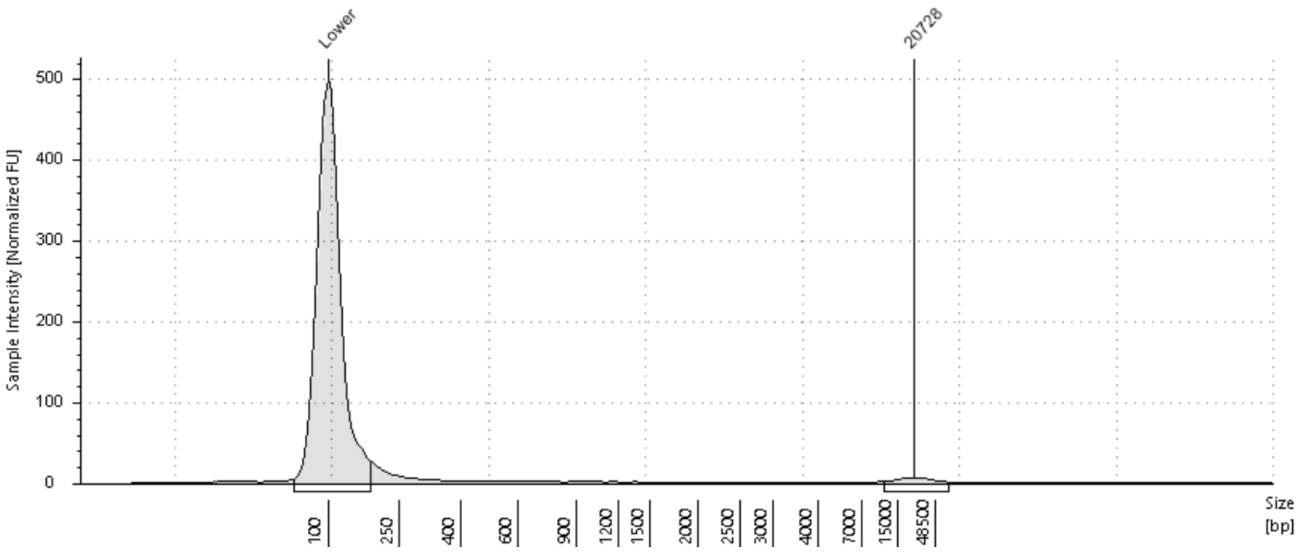


##### Sample Table

| Well | DIN | Conc. [ng/µl] | Sample Description | Alert | Observations |
| --- | --- | --- | --- | --- | --- |
| E2 | - | 1.14 | p310 | ⚠ | Sample concentration outside functional range for DIN and the assay; DIN Edited (Ladder sizing changed) |

##### Peak Table

| Size [bp] | Calibrated Conc. [ng/µl] | Assigned Conc. [ng/µl] | % Integrated Area | From [bp] | To [bp] | Peak Comment | Observations |
| --- | --- | --- | --- | --- | --- | --- | --- |
| 100 | 8.50 | 8.50 | - | 64 | 171 | | Lower Marker |
| 20728 | 0.174 | - | 100.00 | 11129 | 59221 | | |



© Agilent Technologies, Inc. 2023

## F2: p311

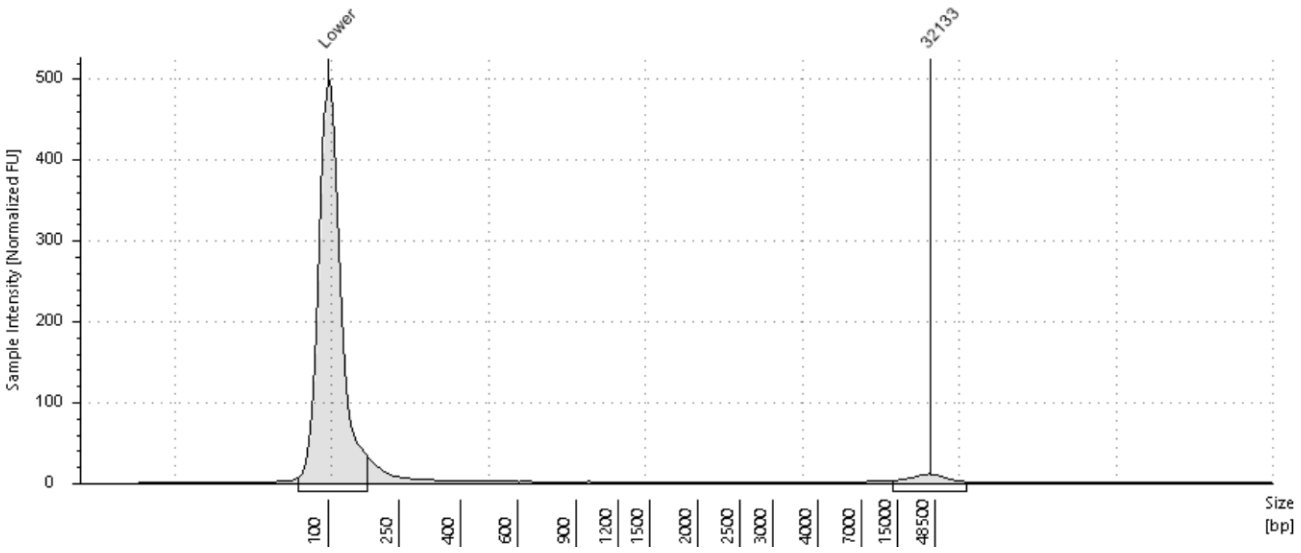


##### Sample Table

| Well | DIN | Conc. [ng/µl] | Sample Description | Alert | Observations |
|---|---|---|---|---|---|
| F2 | - | 1.27 | p311 | 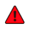 | Sample concentration outside functional range for DIN and the assay; DIN Edited (Ladder sizing changed) |

##### Peak Table

| Size [bp] | Calibrated Conc. [ng/µl] | Assigned Conc. [ng/µl] | % Integrated Area | From [bp] | To [bp] | Peak Comment | Observations |
|---|---|---|---|---|---|---|---|
| 100 | 8.50 | 8.50 | - | 67 | 165 | | Lower Marker |
| 32133 | 0.305 | - | 73.27 | 13448 | >60000 | | |
| - | - | - | - | - | - | | Sample Well |

## G2: p312

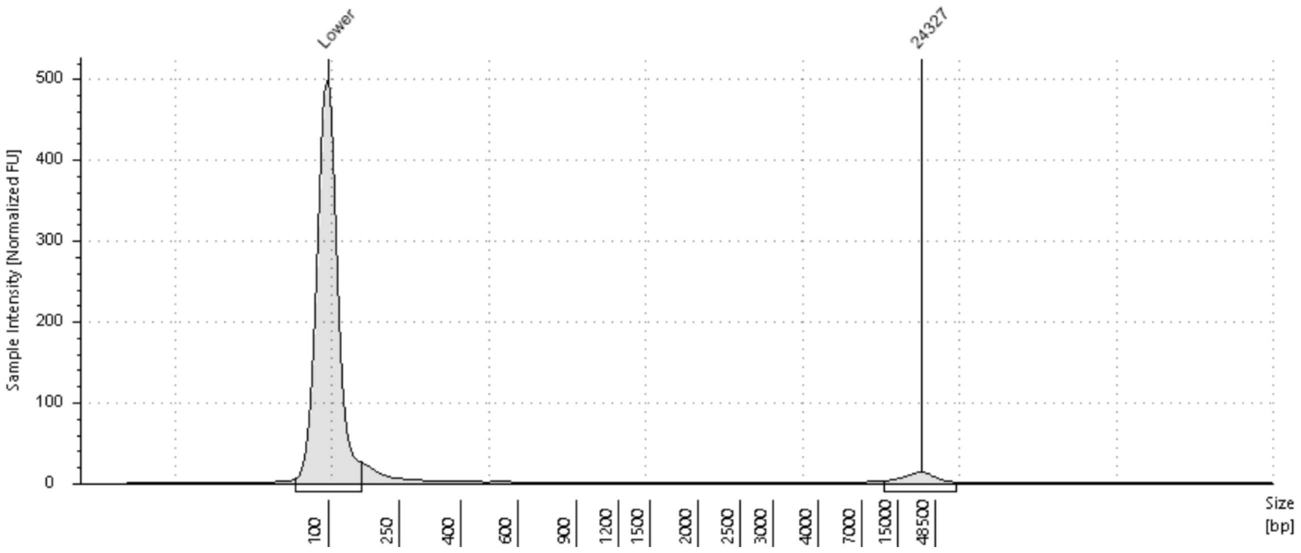



##### Sample Table

| Well | DIN | Conc. [ng/µl] | Sample Description | Alert | Observations |
| --- | --- | --- | --- | --- | --- |
| G2 | - | 1.31 | p312 | ⚠ | Sample concentration outside functional range for DIN and the assay; DIN Edited (Ladder sizing changed) |

##### Peak Table

| Size [bp] | Calibrated Conc. [ng/µl] | Assigned Conc. [ng/µl] | % Integrated Area | From [bp] | To [bp] | Peak Comment | Observations |
| --- | --- | --- | --- | --- | --- | --- | --- |
| 100 | 8.50 | 8.50 | - | 66 | 152 | | Lower Marker |
| 24327 | 0.365 | - | 91.40 | 11338 | >60000 | | |
| - | - | - | - | - | - | | Sample Well |

### Filename: 2026-03-16 - 11.16.50.gDNA

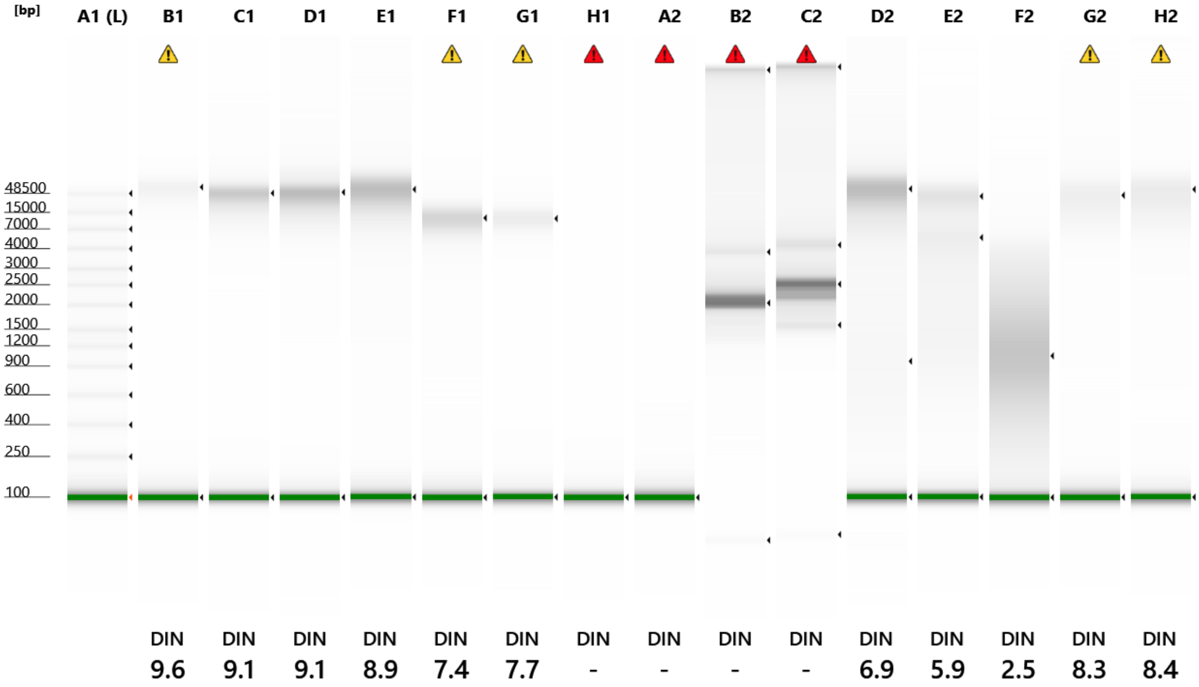


Default image (Contrast 100%)

### A1: Ladder

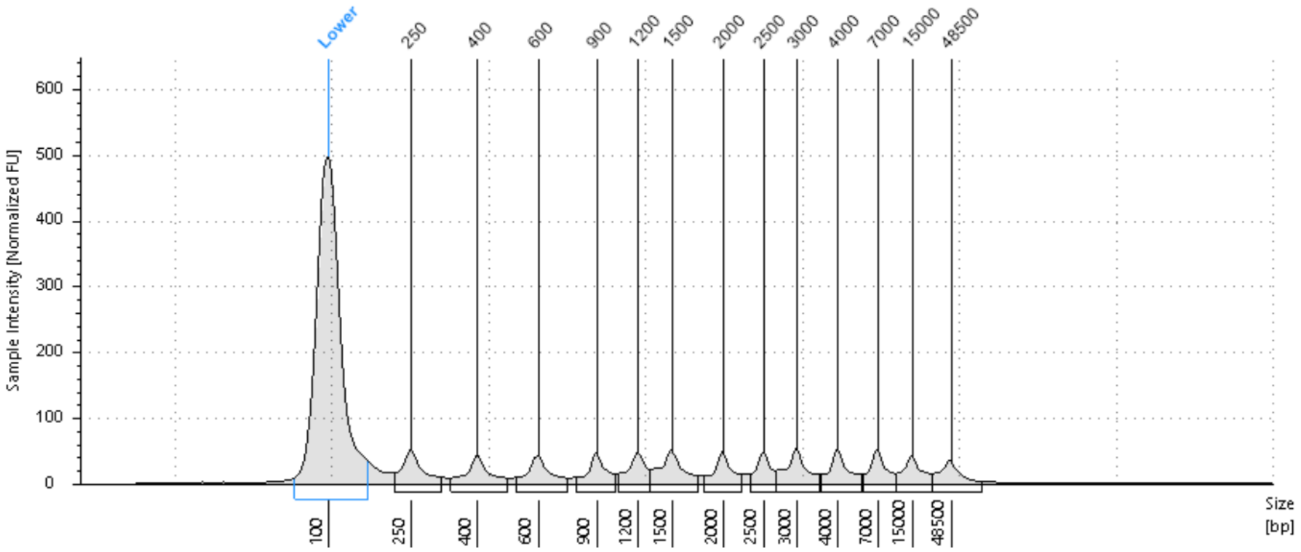


#### Sample Table

| Well | DIN | Conc. [ng/µl] | Sample Description | Alert | Observations |
| --- | --- | --- | --- | --- | --- |
| A1 | - | 8.55 | Ladder | | Ladder |

#### Peak Table

| Size [bp] | Calibrated Conc. [ng/µl] | Assigned Conc. [ng/µl] | % Integrated Area | From [bp] | To [bp] | Peak Comment | Observations |
| --- | --- | --- | --- | --- | --- | --- | --- |
| 100 | 8.50 | 8.50 | - | 69 | 154 | | Lower Marker |
| 250 | 0.732 | - | 9.28 | 208 | 310 | | |
| 400 | 0.636 | - | 8.07 | 331 | 488 | | |
| 600 | 0.595 | - | 7.54 | 518 | 732 | | |
| 900 | 0.547 | - | 6.94 | 779 | 1021 | | |
| 1200 | 0.560 | - | 7.10 | 1039 | 1296 | | |
| 1500 | 0.790 | - | 10.02 | 1296 | 1738 | | |
| 2000 | 0.564 | - | 7.15 | 1791 | 2212 | | |
| 2500 | 0.484 | - | 6.14 | 2326 | 2682 | | |
| 3000 | 0.732 | - | 9.28 | 2682 | 3513 | | |
| 4000 | 0.632 | - | 8.01 | 3545 | 5536 | | |
| 7000 | 0.579 | - | 7.34 | 5637 | 10552 | | |
| 15000 | 0.537 | - | 6.81 | 10552 | 23286 | | |
| 48500 | 0.499 | - | 6.33 | 23286 | 75300 | | |

## B1: p316

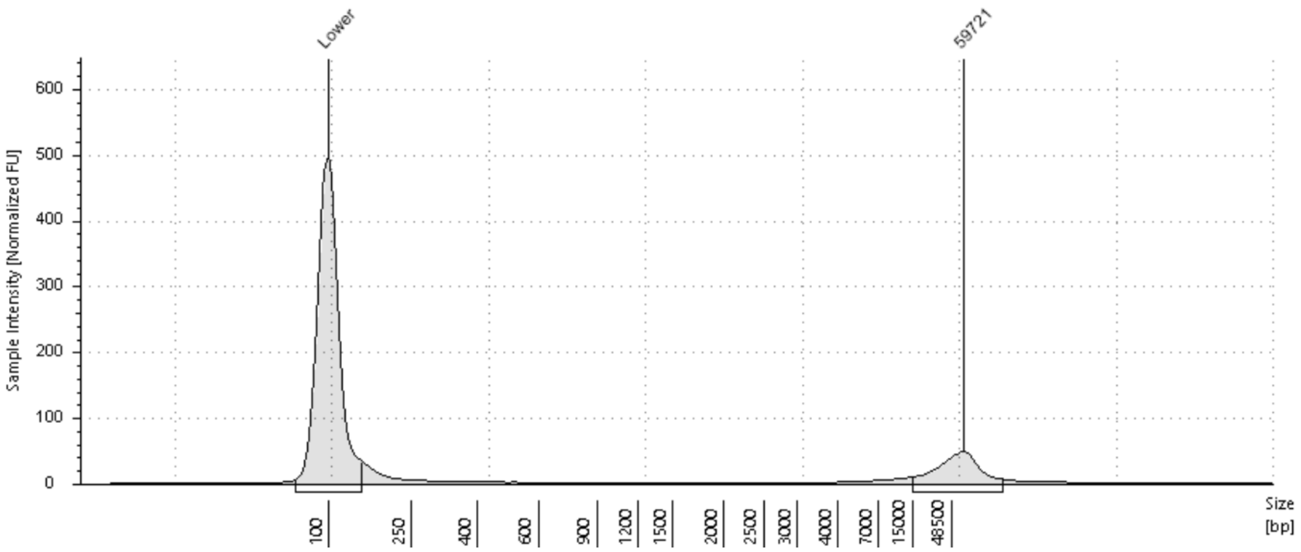


##### Sample Table

| Well | DIN | Conc. [ng/µl] | Sample Description | Alert | Observations |
| --- | --- | --- | --- | --- | --- |
| B1 | 9.6 | 3.82 | p316 | ⚠ | Sample concentration outside functional range for DIN and the assay |

##### Peak Table

| Size [bp] | Calibrated Conc. [ng/µl] | Assigned Conc. [ng/µl] | % Integrated Area | From [bp] | To [bp] | Peak Comment | Observations |
| --- | --- | --- | --- | --- | --- | --- | --- |
| 100 | 8.50 | 8.50 | - | 70 | 145 | | Lower Marker |
| 59721 | 1.58 | - | 21.86 | 15394 | >60000 | | |
| - | - | - | - | - | - | | Sample Well |

# C1: p317

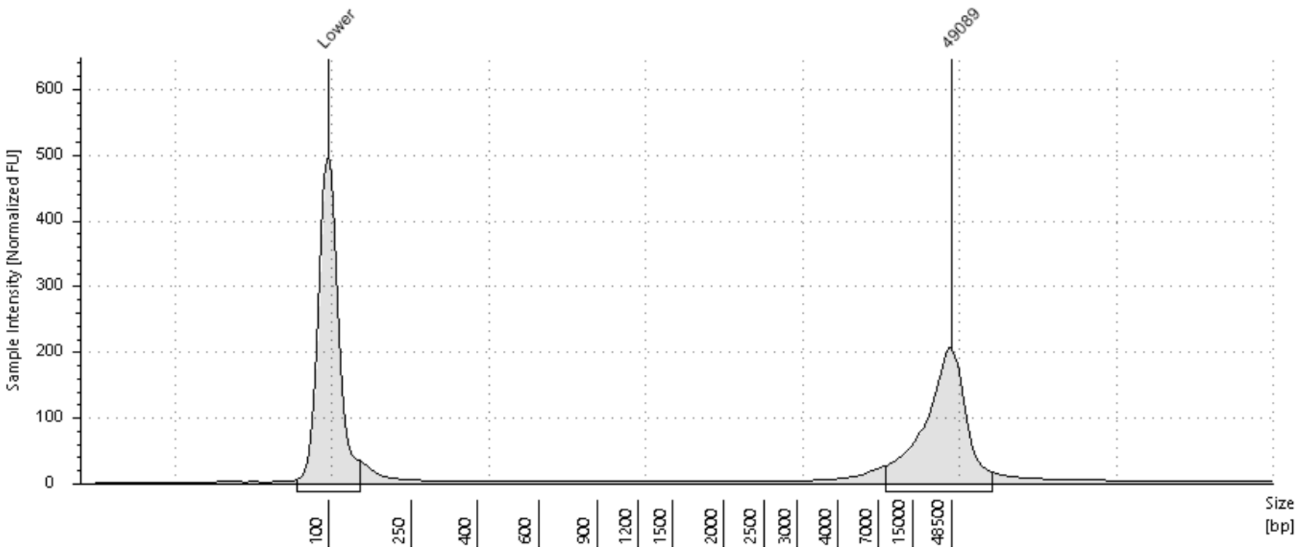


#### Sample Table

| Well | DIN | Conc. [ng/µl] | Sample Description | Alert | Observations |
| --- | --- | --- | --- | --- | --- |
| C1 | 9.1 | 12.3 | p317 | | |

#### Peak Table

| Size [bp] | Calibrated Conc. [ng/µl] | Assigned Conc. [ng/µl] | % Integrated Area | From [bp] | To [bp] | Peak Comment | Observations |
| --- | --- | --- | --- | --- | --- | --- | --- |
| 100 | 8.50 | 8.50 | - | 72 | 142 | | Lower Marker |
| 49089 | 7.14 | - | 32.00 | 8306 | >60000 | | |
| - | - | - | - | - | - | | Sample Well |

# D1: p318

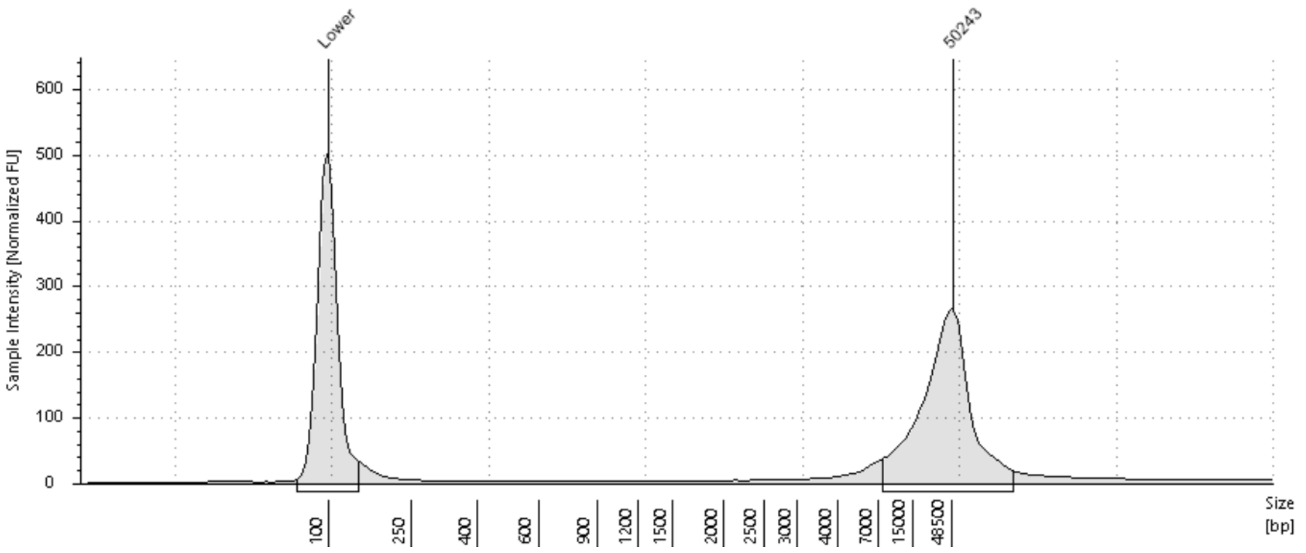


#### Sample Table

| Well | DIN | Conc. [ng/µl] | Sample Description | Alert | Observations |
| --- | --- | --- | --- | --- | --- |
| D1 | 9.1 | 16.9 | p318 | | |

#### Peak Table

| Size [bp] | Calibrated Conc. [ng/µl] | Assigned Conc. [ng/µl] | % Integrated Area | From [bp] | To [bp] | Peak Comment | Observations |
| --- | --- | --- | --- | --- | --- | --- | --- |
| 100 | 8.50 | 8.50 | - | 70 | 140 | | Lower Marker |
| 50243 | 10.5 | - | 32.12 | 7752 | >60000 | | |
| - | - | - | - | - | - | | Sample Well |

# E1: p315

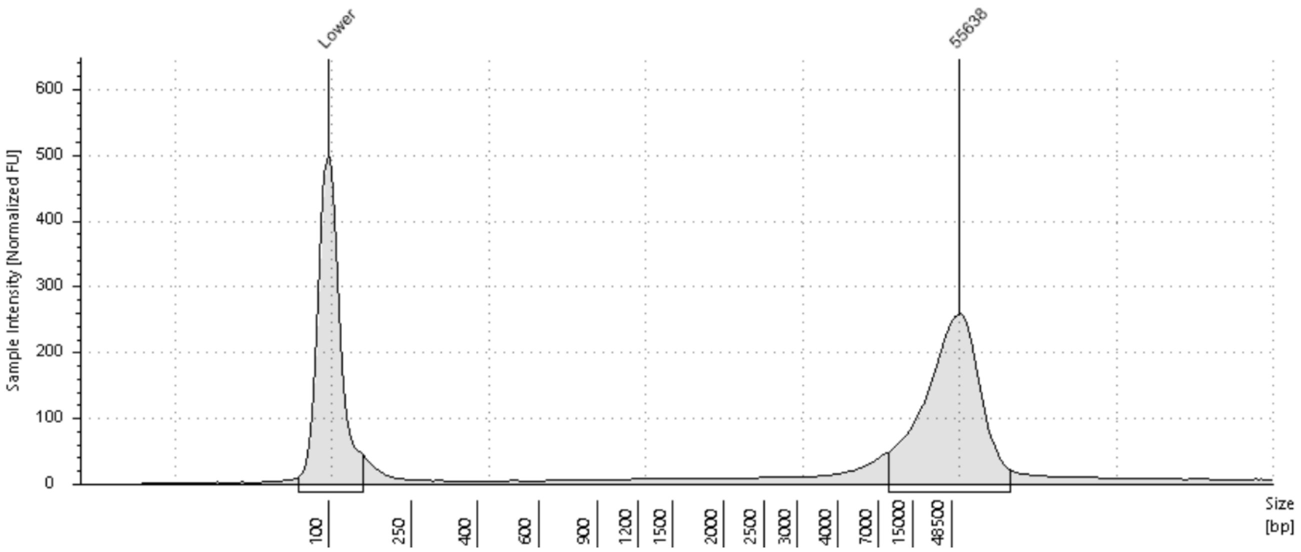


#### Sample Table

| Well | DIN | Conc. [ng/µl] | Sample Description | Alert | Observations |
| --- | --- | --- | --- | --- | --- |
| E1 | 8.9 | 17.9 | p315 | | |

#### Peak Table

| Size [bp] | Calibrated Conc. [ng/µl] | Assigned Conc. [ng/µl] | % Integrated Area | From [bp] | To [bp] | Peak Comment | Observations |
| --- | --- | --- | --- | --- | --- | --- | --- |
| 100 | 8.50 | 8.50 | - | 71 | 146 | | Lower Marker |
| 55638 | 11.0 | - | 58.12 | 8884 | >60000 | | |
| - | - | - | - | - | - | | Sample Well |

# F1: p517

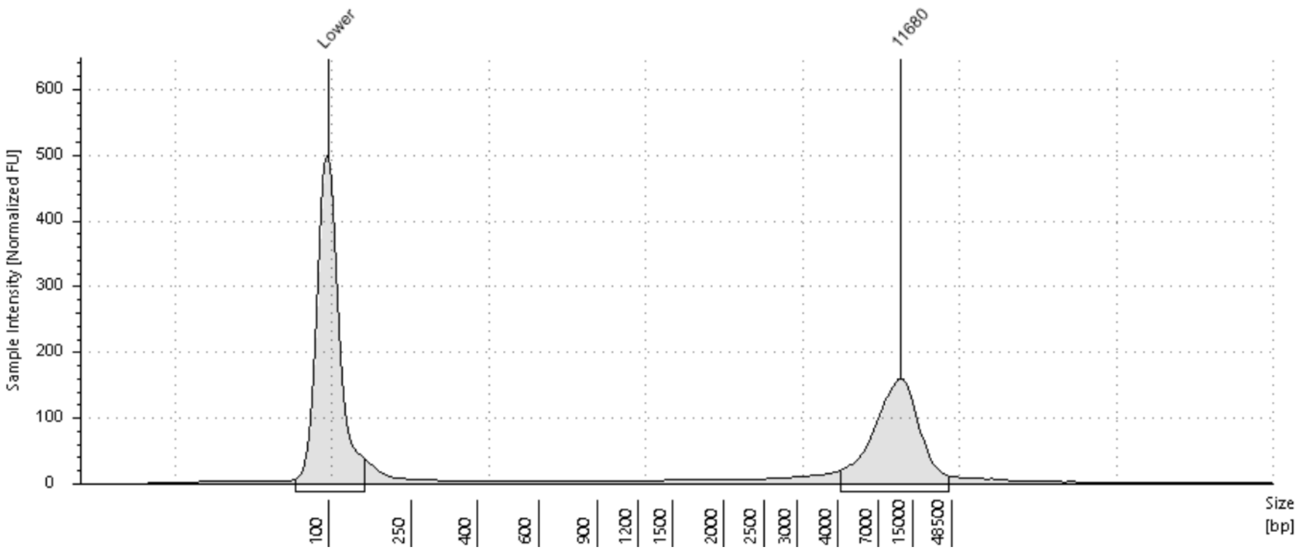


#### Sample Table

| Well | DIN | Conc. [ng/µl] | Sample Description | Alert | Observations |
| --- | --- | --- | --- | --- | --- |
| F1 | 7.4 | 8.27 | p517 | ⚠ | Sample concentration outside recommended range |

#### Peak Table

| Size [bp] | Calibrated Conc. [ng/µl] | Assigned Conc. [ng/µl] | % Integrated Area | From [bp] | To [bp] | Peak Comment | Observations |
| --- | --- | --- | --- | --- | --- | --- | --- |
| 100 | 8.50 | 8.50 | - | 70 | 149 | | Lower Marker |
| 11680 | 5.62 | - | 92.94 | 4151 | 39428 | | |
| - | - | - | - | - | - | | Sample Well |

# G1: p518

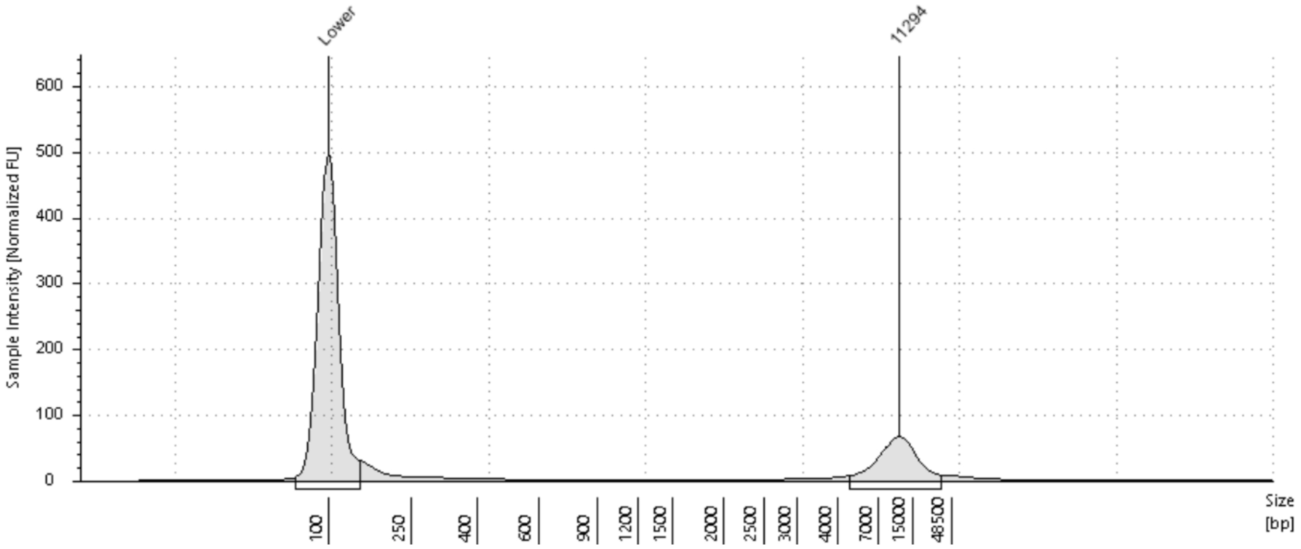


#### Sample Table

| Well | DIN | Conc. [ng/µl] | Sample Description | Alert | Observations |
| --- | --- | --- | --- | --- | --- |
| G1 | 7.7 | 3.74 | p518 | 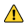 | Sample concentration outside functional range for DIN and the assay |

#### Peak Table

| Size [bp] | Calibrated Conc. [ng/µl] | Assigned Conc. [ng/µl] | % Integrated Area | From [bp] | To [bp] | Peak Comment | Observations |
| --- | --- | --- | --- | --- | --- | --- | --- |
| 100 | 8.50 | 8.50 | - | 69 | 141 | | Lower Marker |
| 11294 | 2.18 | - | 100.00 | 4676 | 28906 | | |

### Filename: 2026-04-15 - 11.02.56.gDNA

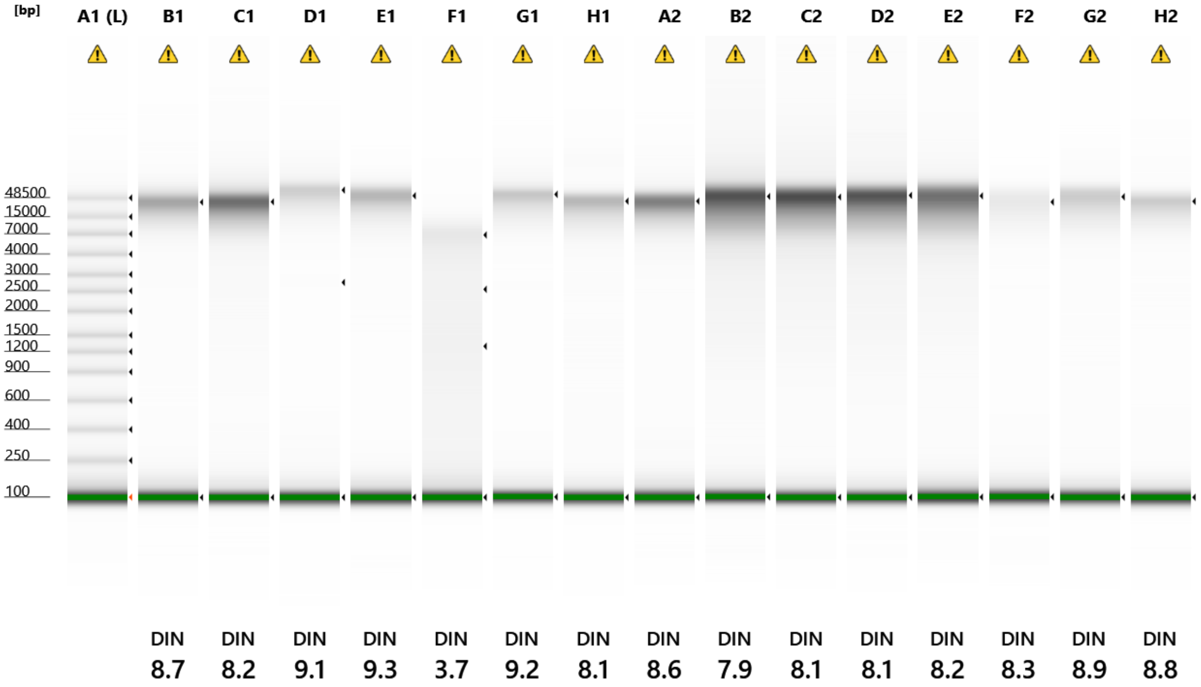


Default image (Contrast 100%)

### A1: Ladder

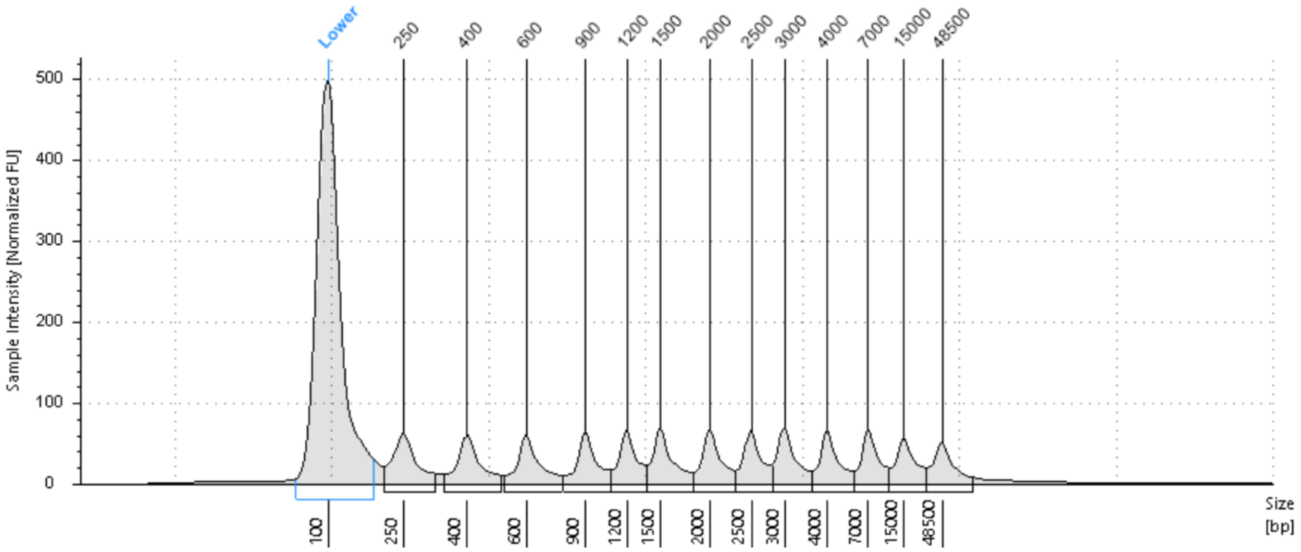


#### Sample Table

| Well | DIN | Conc. [ng/µl] | Sample Description | Alert | Observations |
| --- | --- | --- | --- | --- | --- |
| A1 | - | 11.5 | Ladder | 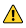 | Caution! Expired ScreenTape device; Ladder |

#### Peak Table

| Size [bp] | Calibrated Conc. [ng/µl] | Assigned Conc. [ng/µl] | % Integrated Area | From [bp] | To [bp] | Peak Comment | Observations |
| --- | --- | --- | --- | --- | --- | --- | --- |
| 100 | 8.50 | 8.50 | - | 67 | 174 | | Lower Marker |
| 250 | 1.02 | - | 9.13 | 197 | 315 | | |
| 400 | 0.908 | - | 8.16 | 337 | 503 | | |
| 600 | 0.892 | - | 8.01 | 512 | 765 | | |
| 900 | 0.849 | - | 7.62 | 772 | 1068 | | |
| 1200 | 0.828 | - | 7.44 | 1068 | 1365 | | |
| 1500 | 0.952 | - | 8.55 | 1365 | 1813 | | |
| 2000 | 0.849 | - | 7.62 | 1813 | 2299 | | |
| 2500 | 0.820 | - | 7.36 | 2299 | 2797 | | |
| 3000 | 0.879 | - | 7.89 | 2797 | 3623 | | |
| 4000 | 0.837 | - | 7.51 | 3623 | 5775 | | |
| 7000 | 0.804 | - | 7.22 | 5775 | 10996 | | |
| 15000 | 0.771 | - | 6.92 | 10996 | 24954 | | |
| 48500 | 0.730 | - | 6.56 | 24954 | 75300 | | |

# B1: p375

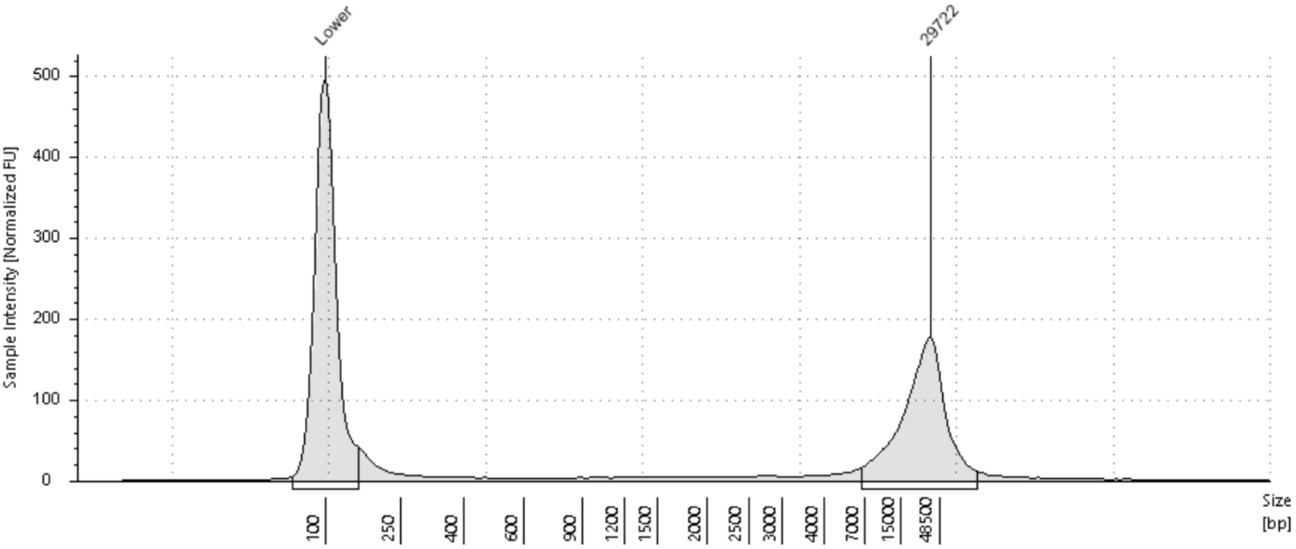


#### Sample Table

| Well | DIN | Conc. [ng/µl] | Sample Description | Alert | Observations |
|---|---|---|---|---|---|
| B1 | 8.7 | 8.55 | p375 | ⚠ | Caution! Expired ScreenTape device; Sample concentration outside recommended range |

#### Peak Table

| Size [bp] | Calibrated Conc. [ng/µl] | Assigned Conc. [ng/µl] | % Integrated Area | From [bp] | To [bp] | Peak Comment | Observations |
|---|---|---|---|---|---|---|---|
| 100 | 8.50 | 8.50 | - | 67 | 151 | | Lower Marker |
| 29722 | 5.93 | - | 81.26 | 6677 | >60000 | | |
| - | - | - | - | - | - | | Sample Well |

# C1: p376

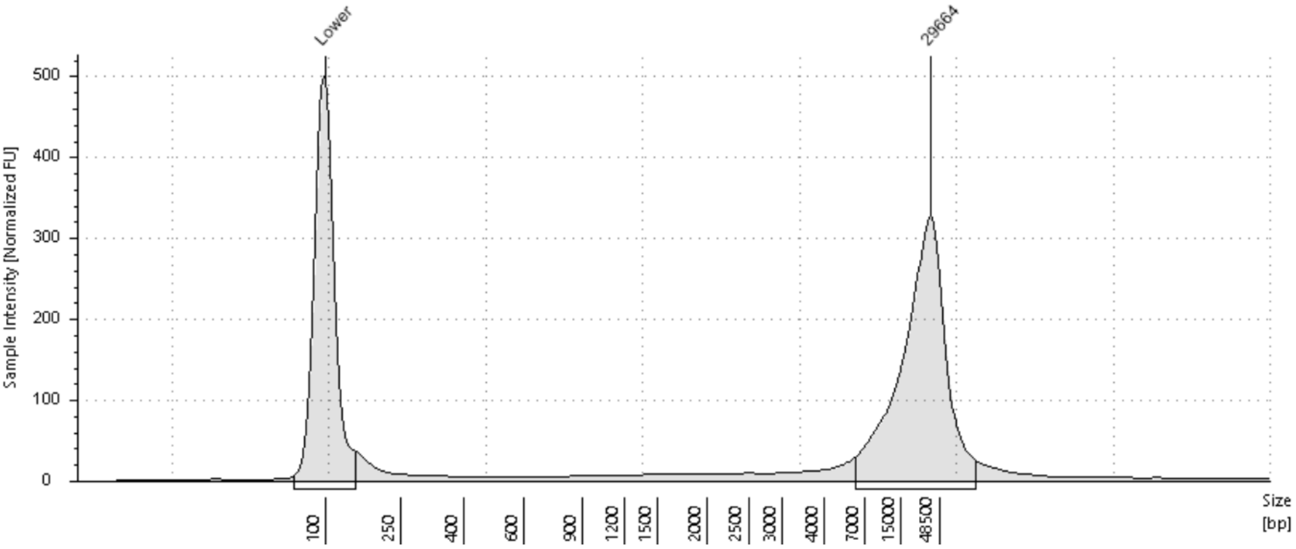


#### Sample Table

| Well | DIN | Conc. [ng/µl] | Sample Description | Alert | Observations |
| --- | --- | --- | --- | --- | --- |
| C1 | 8.2 | 16.9 | p376 | ⚠ | Caution! Expired ScreenTape device |

#### Peak Table

| Size [bp] | Calibrated Conc. [ng/µl] | Assigned Conc. [ng/µl] | % Integrated Area | From [bp] | To [bp] | Peak Comment | Observations |
| --- | --- | --- | --- | --- | --- | --- | --- |
| 100 | 8.50 | 8.50 | - | 68 | 144 | | Lower Marker |
| 29664 | 12.1 | - | 83.89 | 6084 | >60000 | | |
| - | - | - | - | - | - | | Sample Well |

# D1: p377

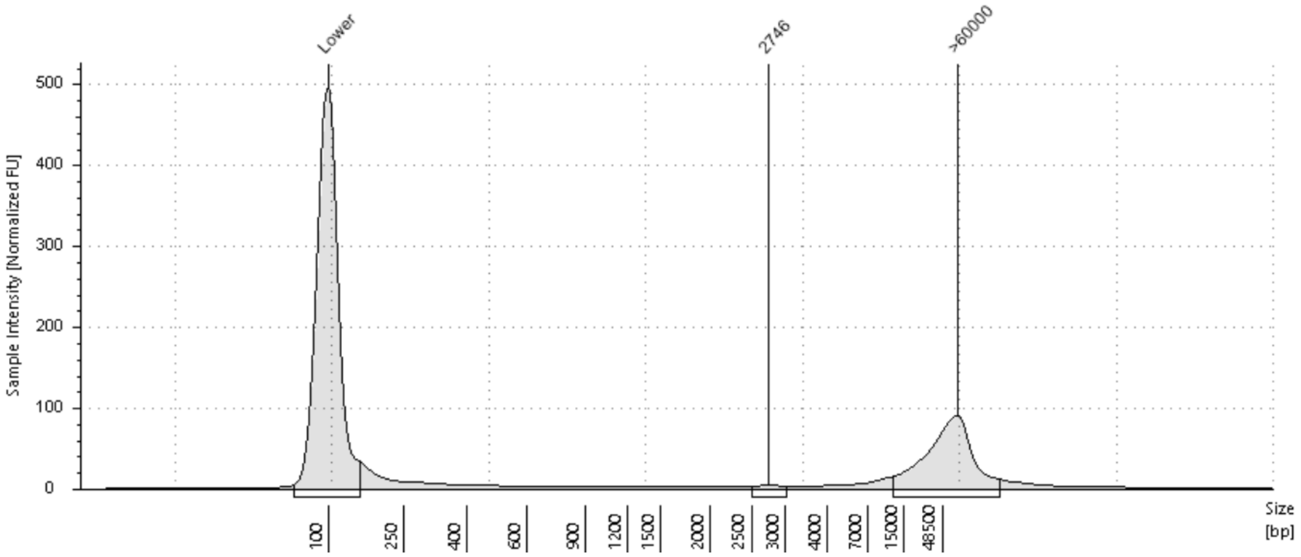


#### Sample Table

| Well | DIN | Conc. [ng/µl] | Sample Description | Alert | Observations |
| --- | --- | --- | --- | --- | --- |
| D1 | 9.1 | 5.67 | p377 | ⚠ | Caution! Expired ScreenTape device; Sample concentration outside recommended range |

#### Peak Table

| Size [bp] | Calibrated Conc. [ng/µl] | Assigned Conc. [ng/µl] | % Integrated Area | From [bp] | To [bp] | Peak Comment | Observations |
| --- | --- | --- | --- | --- | --- | --- | --- |
| 100 | 8.50 | 8.50 | - | 66 | 147 | | Lower Marker |
| 2746 | 0.0866 | - | 2.00 | 2502 | 3017 | | |
| >60000 | 3.19 | - | 73.64 | 12031 | >60000 | | |
| - | - | - | - | - | - | | Sample Well |

# E1: p378

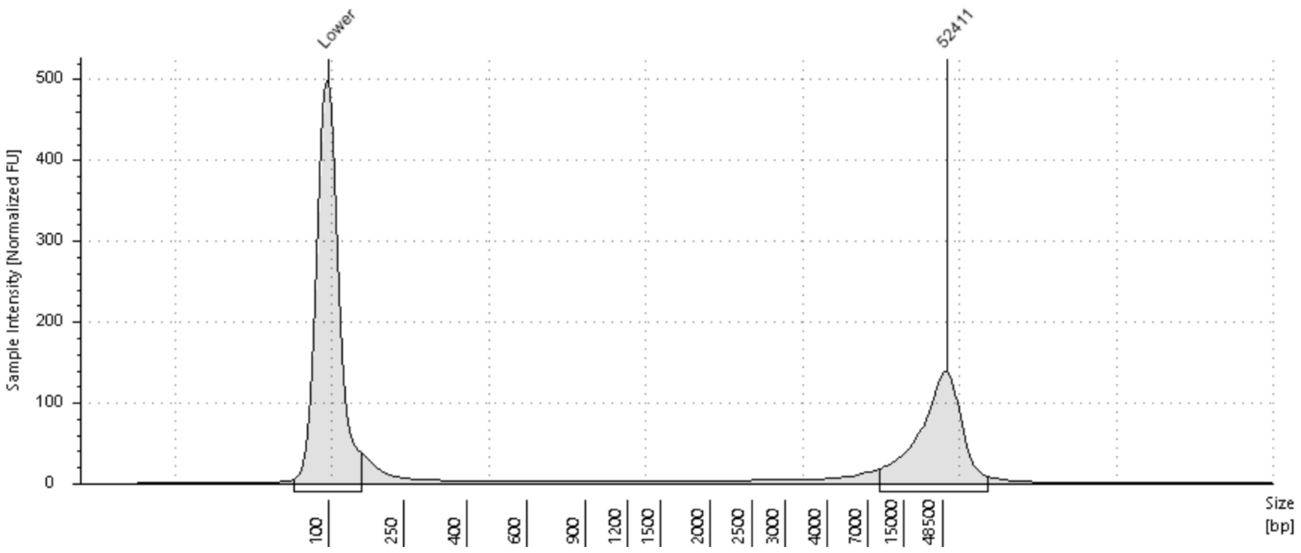



#### Sample Table

| Well | DIN | Conc. [ng/µl] | Sample Description | Alert | Observations |
| --- | --- | --- | --- | --- | --- |
| E1 | 9.3 | 6.45 | p378 | ⚠ | Caution! Expired ScreenTape device; Sample concentration outside recommended range |

#### Peak Table

| Size [bp] | Calibrated Conc. [ng/µl] | Assigned Conc. [ng/µl] | % Integrated Area | From [bp] | To [bp] | Peak Comment | Observations |
| --- | --- | --- | --- | --- | --- | --- | --- |
| 100 | 8.50 | 8.50 | - | 66 | 151 | | Lower Marker |
| 52411 | 4.43 | - | 79.75 | 9167 | >60000 | | |
| - | - | - | - | - | - | | Sample Well |

## F1: p379

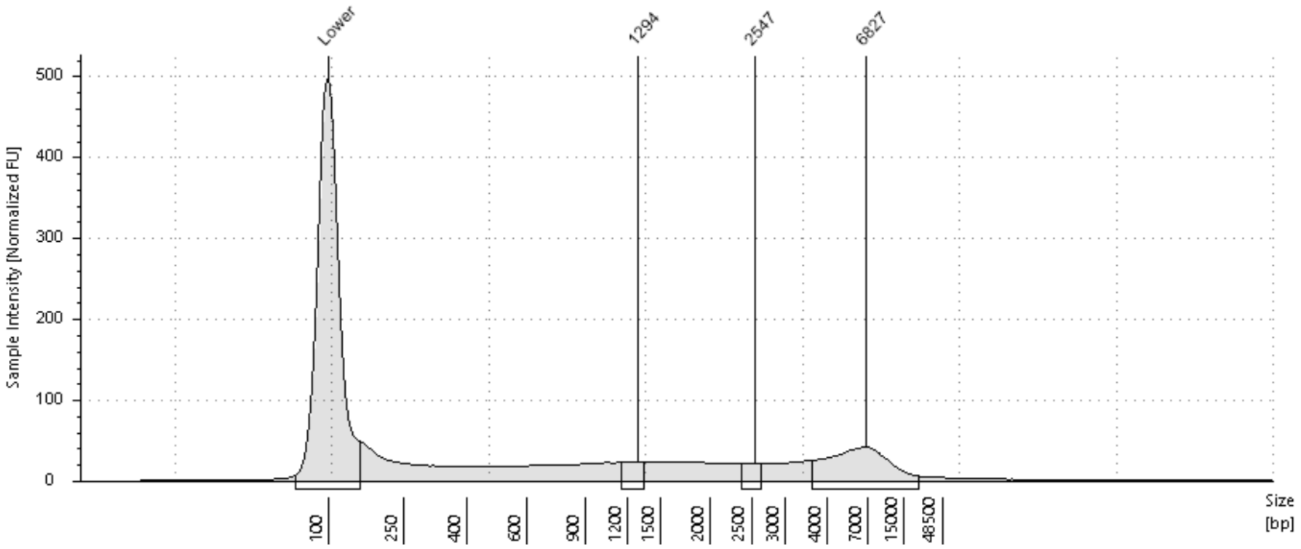


##### Sample Table

| Well | DIN | Conc. [ng/µl] | Sample Description | Alert | Observations |
|---|---|---|---|---|---|
| F1 | 3.7 | 8.97 | p379 | ⚠ | Caution! Expired ScreenTape device; Sample concentration outside recommended range |

##### Peak Table

| Size [bp] | Calibrated Conc. [ng/µl] | Assigned Conc. [ng/µl] | % Integrated Area | From [bp] | To [bp] | Peak Comment | Observations |
|---|---|---|---|---|---|---|---|
| 100 | 8.50 | 8.50 | - | 67 | 148 | | Lower Marker |
| 1294 | 0.371 | - | 13.70 | 1155 | 1339 | | |
| 2547 | 0.306 | - | 11.32 | 2375 | 2638 | | |
| 6827 | 2.03 | - | 74.98 | 3611 | 21361 | | |

# G1: p380

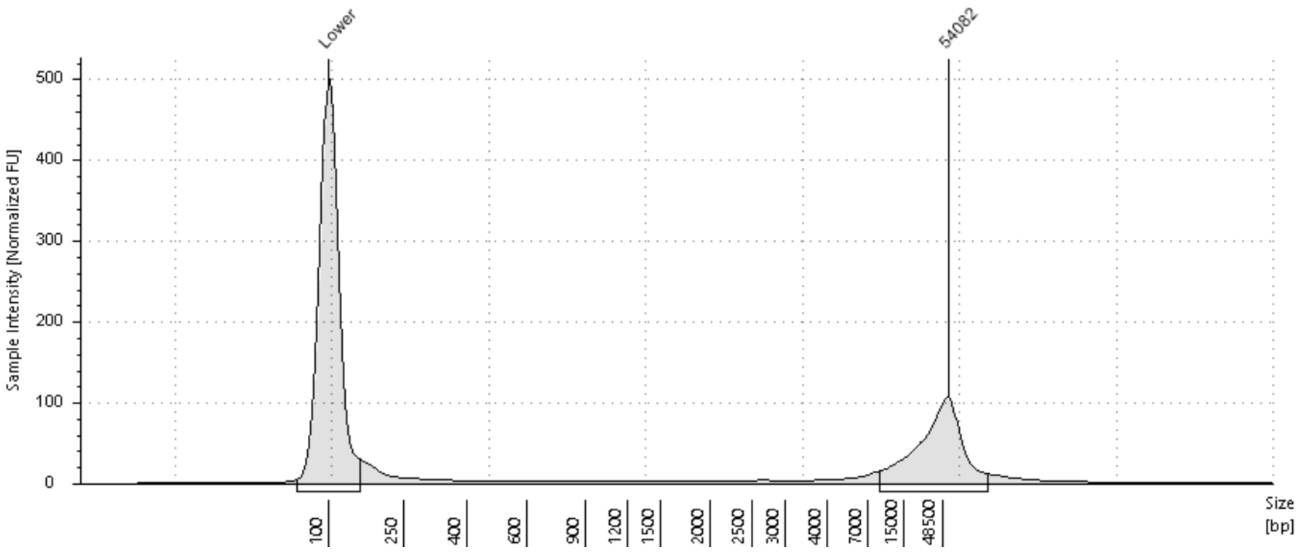


#### Sample Table

| Well | DIN | Conc. [ng/µl] | Sample Description | Alert | Observations |
| --- | --- | --- | --- | --- | --- |
| G1 | 9.2 | 6.21 | p380 | ⚠ | Caution! Expired ScreenTape device; Sample concentration outside recommended range |

#### Peak Table

| Size [bp] | Calibrated Conc. [ng/µl] | Assigned Conc. [ng/µl] | % Integrated Area | From [bp] | To [bp] | Peak Comment | Observations |
| --- | --- | --- | --- | --- | --- | --- | --- |
| 100 | 8.50 | 8.50 | - | 67 | 146 | | Lower Marker |
| 54082 | 3.75 | - | 77.46 | 8745 | >60000 | | |
| >60000 | 0.0574 | - | 1.19 | >60000 | >60000 | | |
| - | - | - | - | - | - | | Sample Well |

## H1: p381

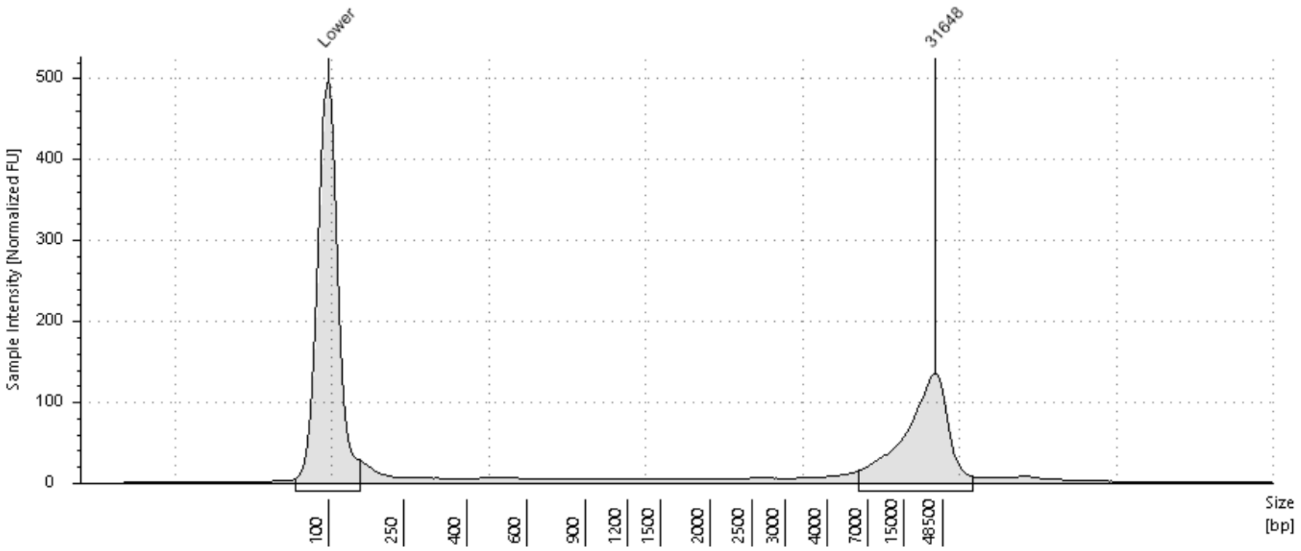


##### Sample Table

| Well | DIN | Conc. [ng/µl] | Sample Description | Alert | Observations |
| --- | --- | --- | --- | --- | --- |
| H1 | 8.1 | 7.74 | p381 | 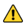 | Caution! Expired ScreenTape device; Sample concentration outside recommended range |

##### Peak Table

| Size [bp] | Calibrated Conc. [ng/µl] | Assigned Conc. [ng/µl] | % Integrated Area | From [bp] | To [bp] | Peak Comment | Observations |
| --- | --- | --- | --- | --- | --- | --- | --- |
| 100 | 8.50 | 8.50 | - | 67 | 147 | | Lower Marker |
| 31648 | 4.85 | - | 83.89 | 6130 | >60000 | | |
| - | - | - | - | - | - | | Sample Well |

# A2: p382

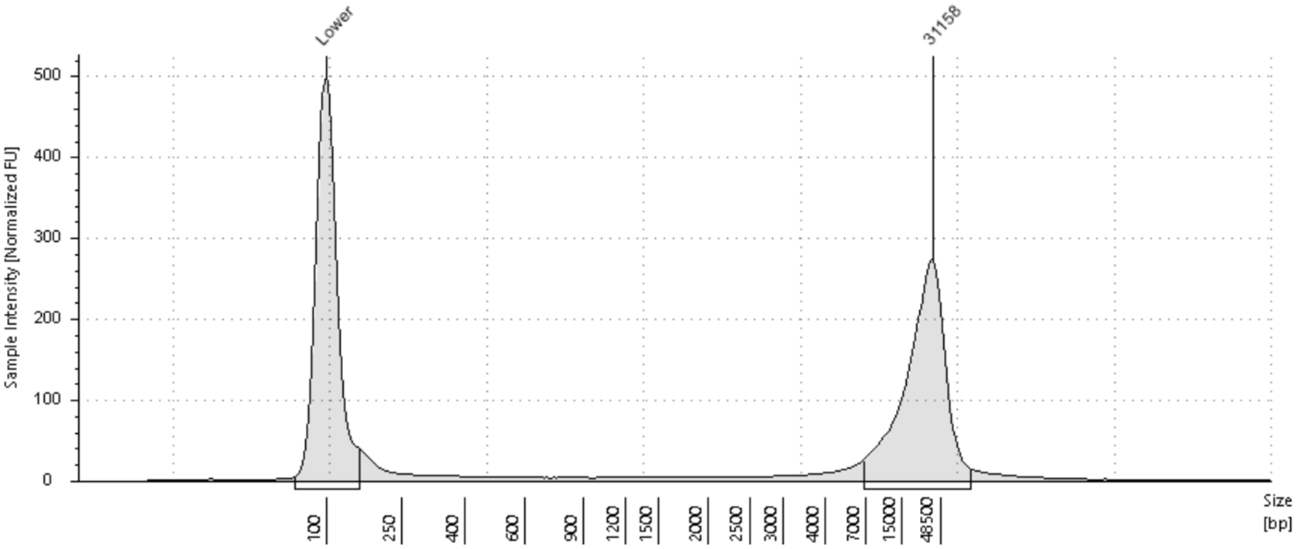


#### Sample Table

| Well | DIN | Conc. [ng/µl] | Sample Description | Alert | Observations |
| --- | --- | --- | --- | --- | --- |
| A2 | 8.6 | 11.5 | p382 | ⚠ | Caution! Expired ScreenTape device |

#### Peak Table

| Size [bp] | Calibrated Conc. [ng/µl] | Assigned Conc. [ng/µl] | % Integrated Area | From [bp] | To [bp] | Peak Comment | Observations |
| --- | --- | --- | --- | --- | --- | --- | --- |
| 100 | 8.50 | 8.50 | - | 69 | 150 | | Lower Marker |
| 31158 | 8.53 | - | 84.37 | 6756 | >60000 | | |
| >60000 | 0.216 | - | 2.14 | >60000 | >60000 | | |
| - | - | - | - | - | - | | Sample Well |

## B2: p401

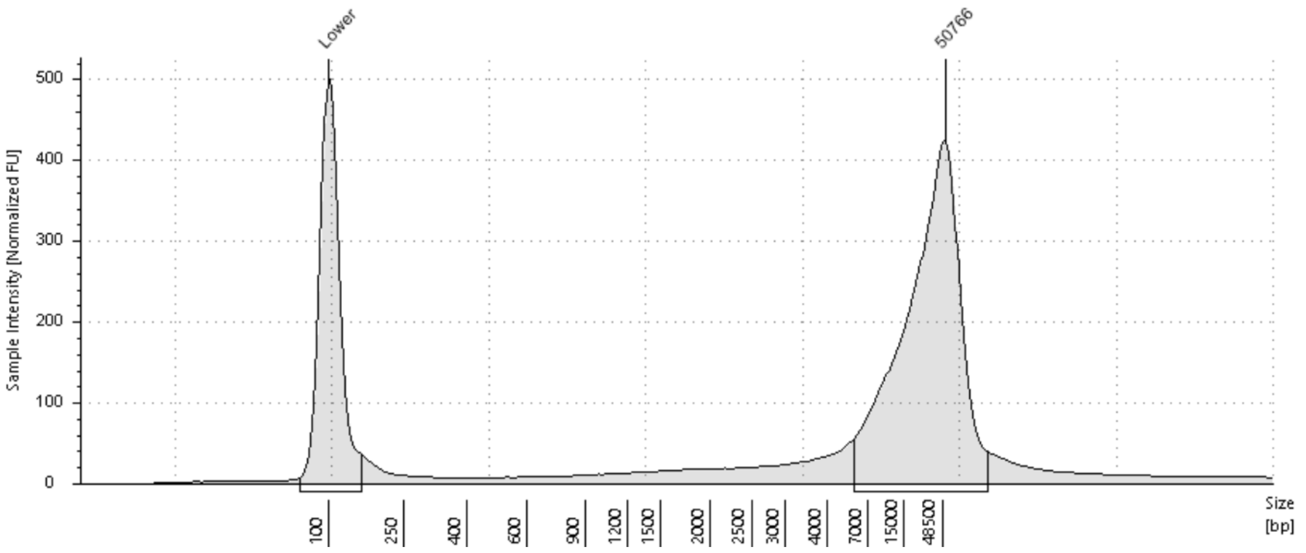



##### Sample Table

| Well | DIN | Conc. [ng/µl] | Sample Description | Alert | Observations |
| --- | --- | --- | --- | --- | --- |
| B2 | 7.9 | 31.0 | p401 | ⚠ | Caution! Expired ScreenTape device |

##### Peak Table

| Size [bp] | Calibrated Conc. [ng/µl] | Assigned Conc. [ng/µl] | % Integrated Area | From [bp] | To [bp] | Peak Comment | Observations |
| --- | --- | --- | --- | --- | --- | --- | --- |
| 100 | 8.50 | 8.50 | - | 70 | 148 | | Lower Marker |
| 50766 | 19.3 | - | 55.67 | 5737 | >60000 | | |
| >60000 | 2.29 | - | 6.61 | >60000 | >60000 | | |
| - | - | - | - | - | - | | Sample Well |

## C2: p402

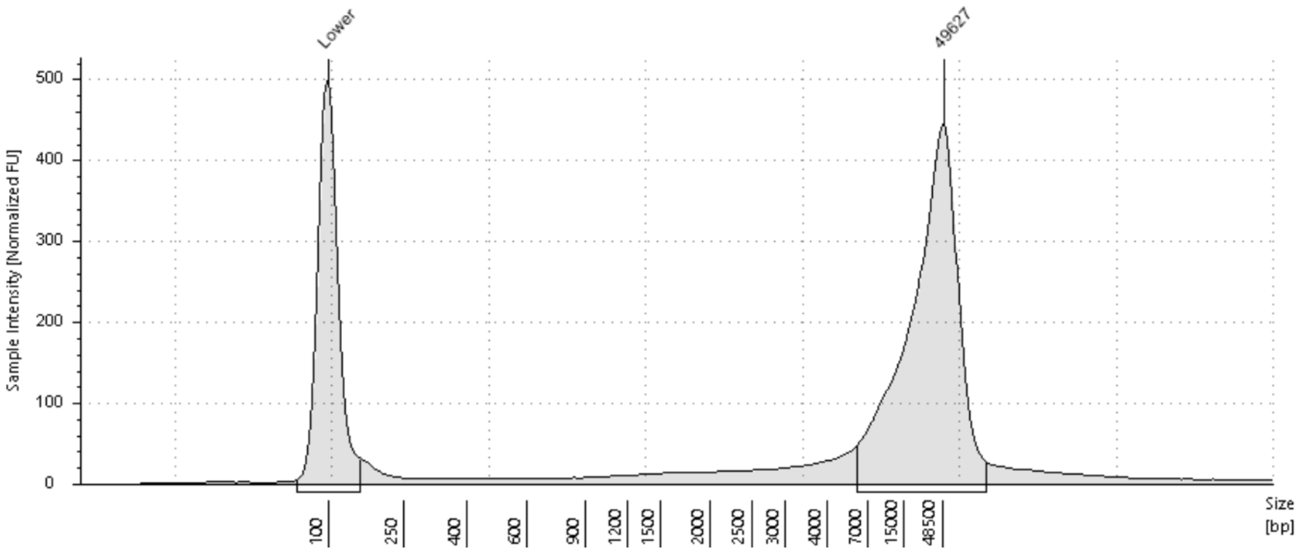


##### Sample Table

| Well | DIN | Conc. [ng/µl] | Sample Description | Alert | Observations |
| --- | --- | --- | --- | --- | --- |
| C2 | 8.1 | 26.0 | p402 | ⚠ | Caution! Expired ScreenTape device |

##### Peak Table

| Size [bp] | Calibrated Conc. [ng/µl] | Assigned Conc. [ng/µl] | % Integrated Area | From [bp] | To [bp] | Peak Comment | Observations |
| --- | --- | --- | --- | --- | --- | --- | --- |
| 100 | 8.50 | 8.50 | - | 68 | 148 | | Lower Marker |
| 49627 | 17.9 | - | 79.60 | 5996 | >60000 | | |
| - | - | - | - | - | - | | Sample Well |

# D2: p403

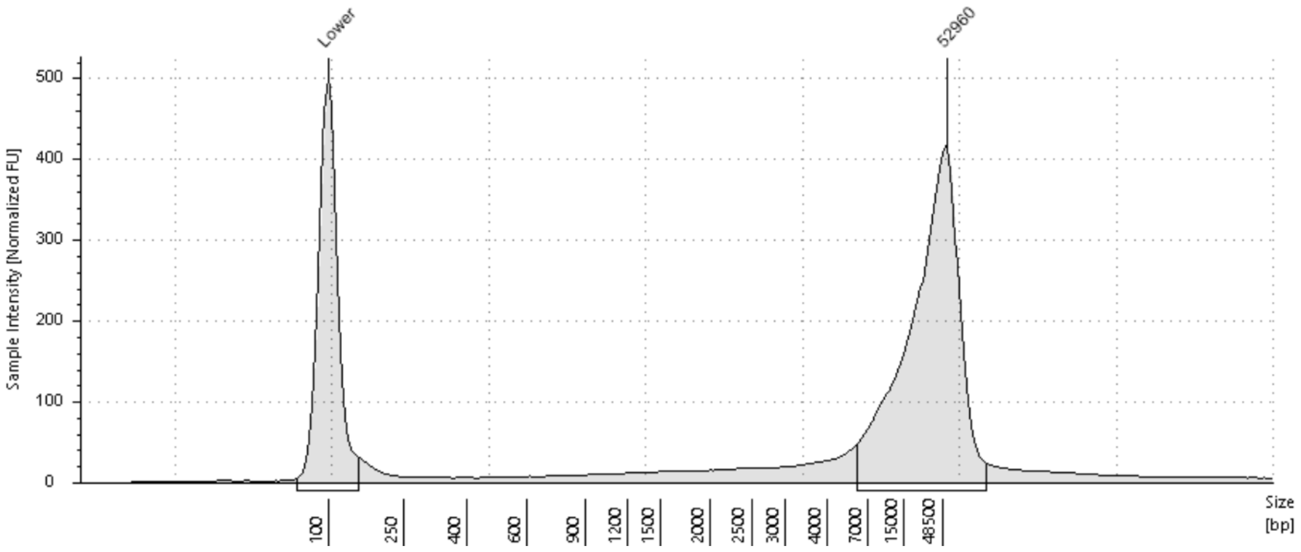



#### Sample Table

| Well | DIN | Conc. [ng/µl] | Sample Description | Alert | Observations |
| --- | --- | --- | --- | --- | --- |
| D2 | 8.1 | 27.8 | p403 | 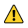 | Caution! Expired ScreenTape device |

#### Peak Table

| Size [bp] | Calibrated Conc. [ng/µl] | Assigned Conc. [ng/µl] | % Integrated Area | From [bp] | To [bp] | Peak Comment | Observations |
| --- | --- | --- | --- | --- | --- | --- | --- |
| 100 | 8.50 | 8.50 | - | 68 | 144 | | Lower Marker |
| 52960 | 18.0 | - | 66.56 | 6055 | >60000 | | |
| >60000 | 0.825 | - | 3.05 | >60000 | >60000 | | |
| >60000 | 1.74 | - | 6.44 | >60000 | >60000 | | |
| - | - | - | - | - | - | | Sample Well |

# E2: p404

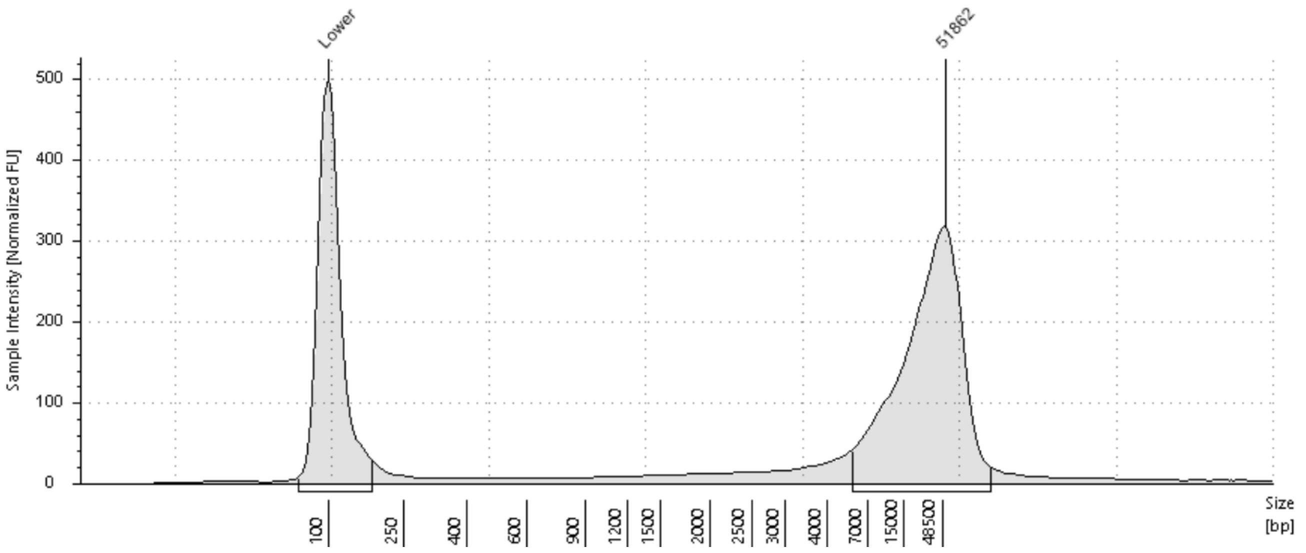


#### Sample Table

| Well | DIN | Conc. [ng/µl] | Sample Description | Alert | Observations |
| --- | --- | --- | --- | --- | --- |
| E2 | 8.2 | 18.5 | p404 | 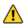 | Caution! Expired ScreenTape device |

#### Peak Table

| Size [bp] | Calibrated Conc. [ng/µl] | Assigned Conc. [ng/µl] | % Integrated Area | From [bp] | To [bp] | Peak Comment | Observations |
| --- | --- | --- | --- | --- | --- | --- | --- |
| 100 | 8.50 | 8.50 | - | 69 | 168 | | Lower Marker |
| 51862 | 13.7 | - | 77.23 | 5607 | >60000 | | |
| >60000 | 0.620 | - | 3.51 | >60000 | >60000 | | |
| - | - | - | - | - | - | | Sample Well |

## F2: p405

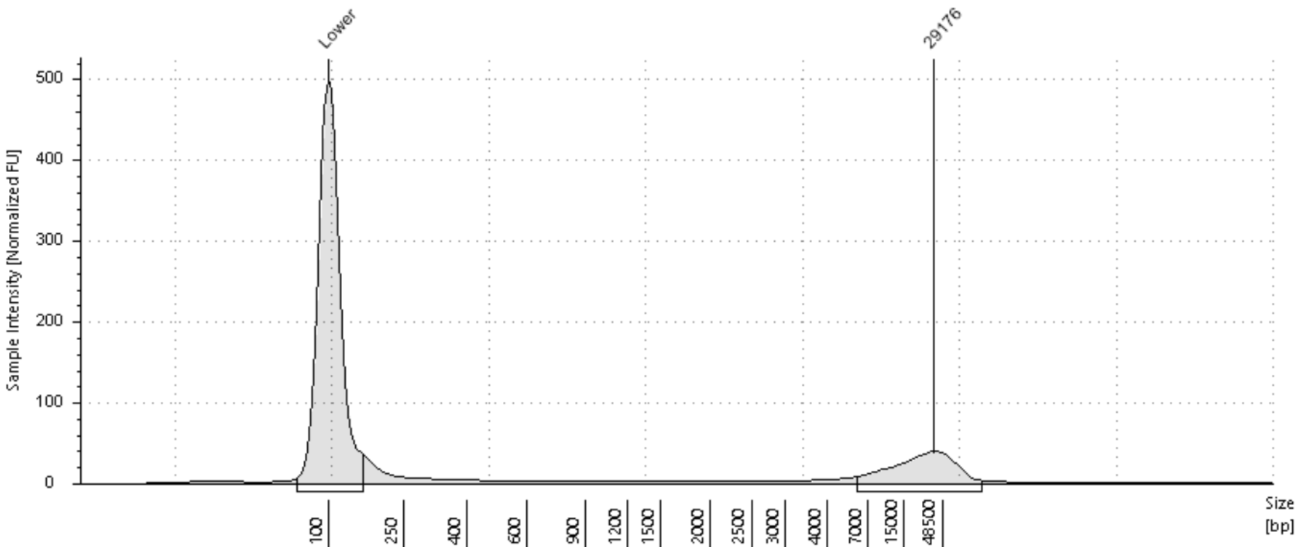


##### Sample Table

| Well | DIN | Conc. [ng/µl] | Sample Description | Alert | Observations |
|---|---|---|---|---|---|
| F2 | 8.3 | 3.58 | p405 | 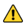 | Caution! Expired ScreenTape device; Sample concentration outside functional range for DIN and the assay |

##### Peak Table

| Size [bp] | Calibrated Conc. [ng/µl] | Assigned Conc. [ng/µl] | % Integrated Area | From [bp] | To [bp] | Peak Comment | Observations |
|---|---|---|---|---|---|---|---|
| 100 | 8.50 | 8.50 | - | 67 | 151 | | Lower Marker |
| 29176 | 1.88 | - | 85.19 | 5965 | >60000 | | |
| - | - | - | - | - | - | | Sample Well |

## G2: p406

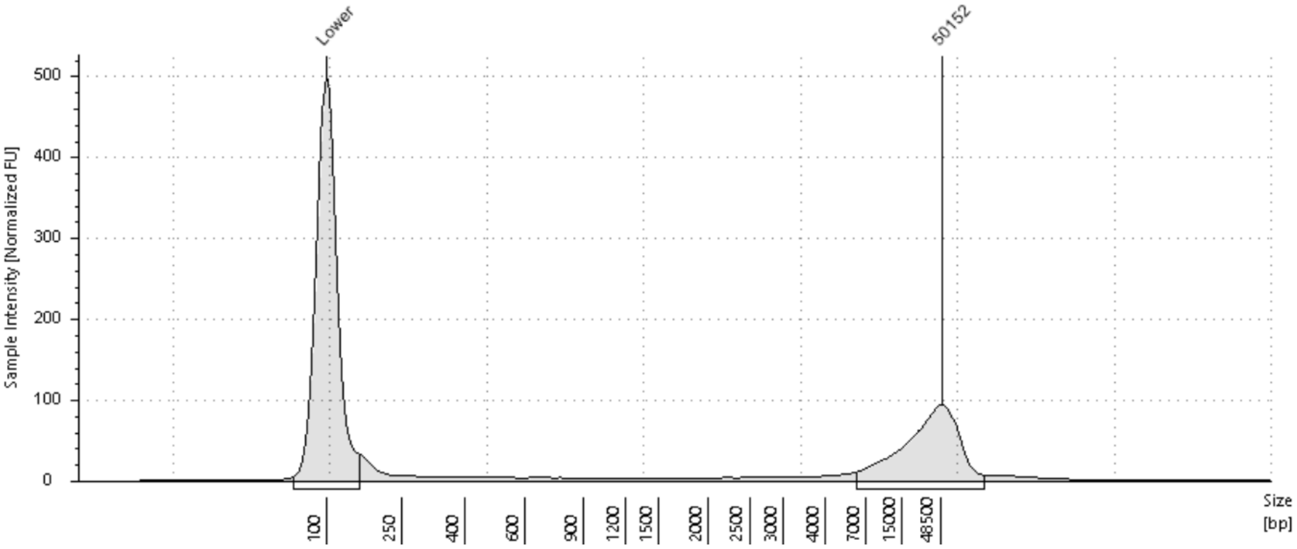


##### Sample Table

| Well | DIN | Conc. [ng/µl] | Sample Description | Alert | Observations |
| --- | --- | --- | --- | --- | --- |
| G2 | 8.9 | 6.17 | p406 | ⚠ | Caution! Expired ScreenTape device; Sample concentration outside recommended range |

##### Peak Table

| Size [bp] | Calibrated Conc. [ng/µl] | Assigned Conc. [ng/µl] | % Integrated Area | From [bp] | To [bp] | Peak Comment | Observations |
| --- | --- | --- | --- | --- | --- | --- | --- |
| 100 | 8.50 | 8.50 | - | 67 | 149 | | Lower Marker |
| 50152 | 4.02 | - | 80.94 | 6100 | >60000 | | |
| - | - | - | - | - | - | | Sample Well |

## H2: p407

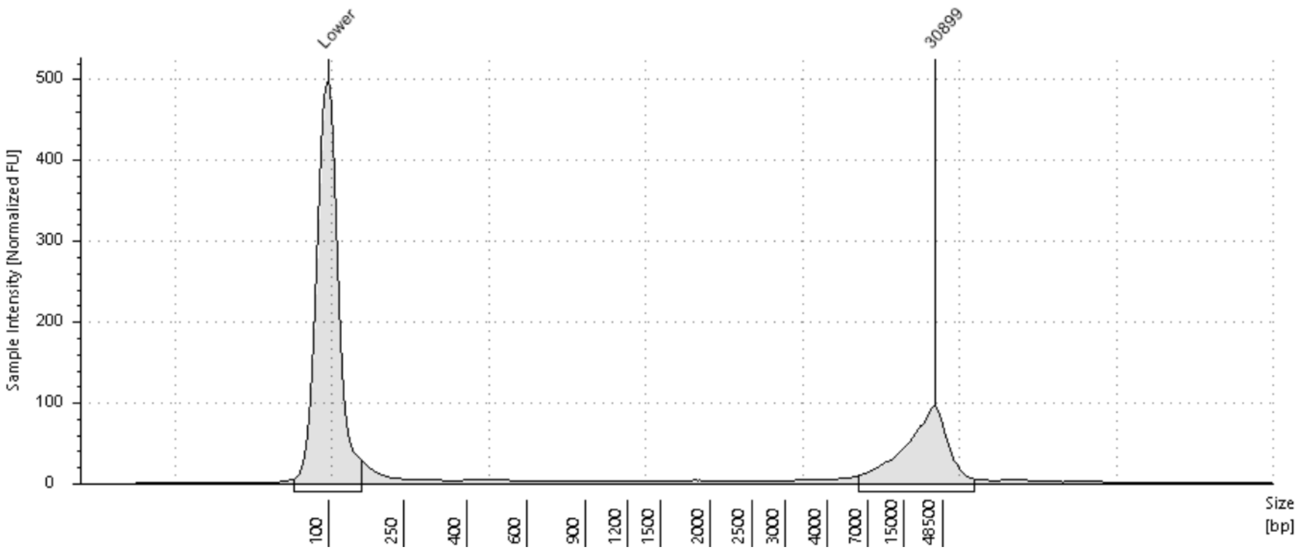


##### Sample Table

| Well | DIN | Conc. [ng/µl] | Sample Description | Alert | Observations |
| --- | --- | --- | --- | --- | --- |
| H2 | 8.8 | 5.00 | p407 | 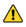 | Caution! Expired ScreenTape device; Sample concentration outside recommended range |

##### Peak Table

| Size [bp] | Calibrated Conc. [ng/µl] | Assigned Conc. [ng/µl] | % Integrated Area | From [bp] | To [bp] | Peak Comment | Observations |
| --- | --- | --- | --- | --- | --- | --- | --- |
| 100 | 8.50 | 8.50 | - | 66 | 149 | | Lower Marker |
| 30899 | 3.26 | - | 87.43 | 6177 | >60000 | | |
| - | - | - | - | - | - | | Sample Well |


© Agilent Technologies, Inc. 2023

### Filename: 2026-04-15 - 11.40.02.gDNA

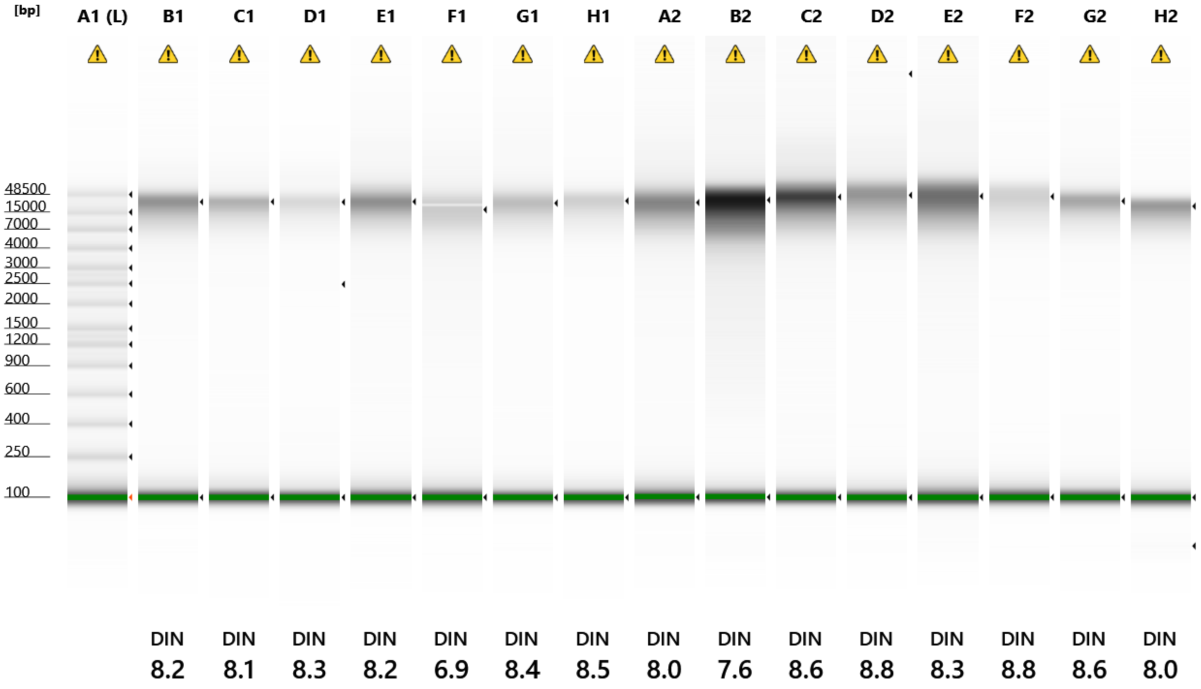



Default image (Contrast 100%)

#### A1: Ladder

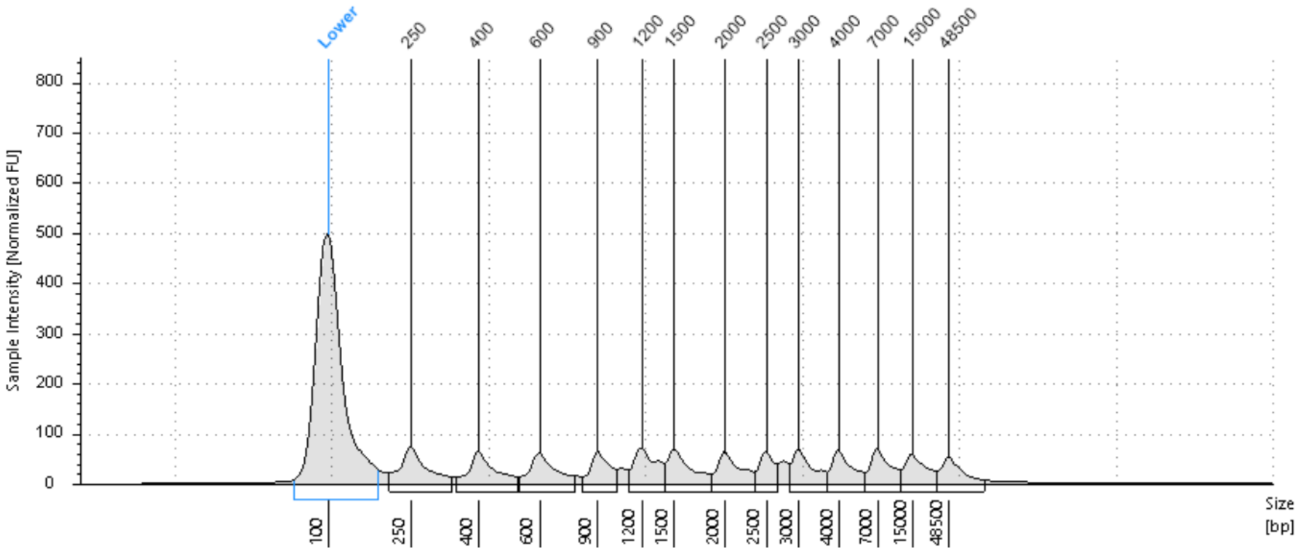


##### Sample Table

| Well | DIN | Conc. [ng/µl] | Sample Description | Alert | Observations |
|---|---|---|---|---|---|
| A1 | - | 12.2 | Ladder | ⚠ | Caution! Expired ScreenTape device; Ladder |

##### Peak Table

| Size [bp] | Calibrated Conc. [ng/µl] | Assigned Conc. [ng/µl] | % Integrated Area | From [bp] | To [bp] | Peak Comment | Observations |
|---|---|---|---|---|---|---|---|
| 100 | 8.50 | 8.50 | - | 68 | 175 | | Lower Marker |
| 250 | 1.20 | - | 10.41 | 196 | 331 | | |
| 400 | 1.01 | - | 8.73 | 343 | 518 | | |
| 600 | 0.941 | - | 8.16 | 523 | 765 | | |
| 900 | 0.761 | - | 6.60 | 808 | 1022 | | |
| 1200 | 1.01 | - | 8.75 | 1103 | 1409 | | |
| 1500 | 0.970 | - | 8.41 | 1409 | 1858 | | |
| 2000 | 0.891 | - | 7.73 | 1858 | 2348 | | |
| 2500 | 0.630 | - | 5.47 | 2348 | 2670 | | |
| 3000 | 0.890 | - | 7.72 | 2851 | 3679 | | |
| 4000 | 0.845 | - | 7.33 | 3679 | 5809 | | |
| 7000 | 0.882 | - | 7.65 | 5809 | 11635 | | |
| 15000 | 0.802 | - | 6.96 | 11635 | 25761 | | |
| 48500 | 0.702 | - | 6.09 | 25761 | 80804 | | |

# B1: p429

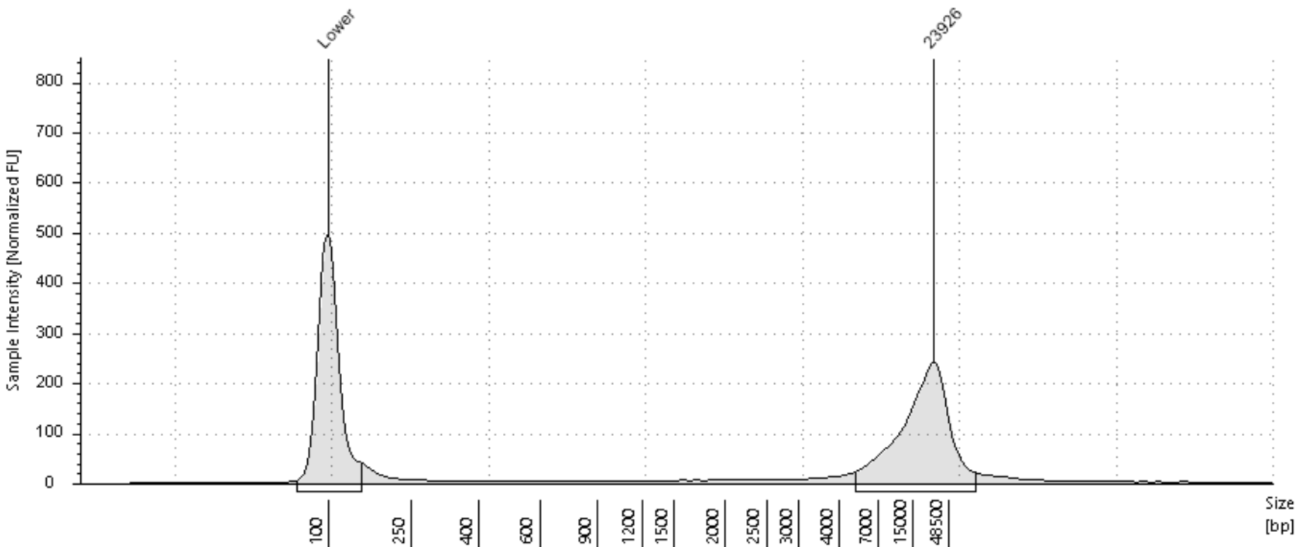


#### Sample Table

| Well | DIN | Conc. [ng/µl] | Sample Description | Alert | Observations |
|---|---|---|---|---|---|
| B1 | 8.2 | 12.5 | p429 | ⚠ | Caution! Expired ScreenTape device |

#### Peak Table

| Size [bp] | Calibrated Conc. [ng/µl] | Assigned Conc. [ng/µl] | % Integrated Area | From [bp] | To [bp] | Peak Comment | Observations |
|---|---|---|---|---|---|---|---|
| 100 | 8.50 | 8.50 | - | 71 | 145 | | Lower Marker |
| 23926 | 9.02 | - | 82.58 | 5058 | >60000 | | |
| - | - | - | - | - | - | | Sample Well |

# C1: p430

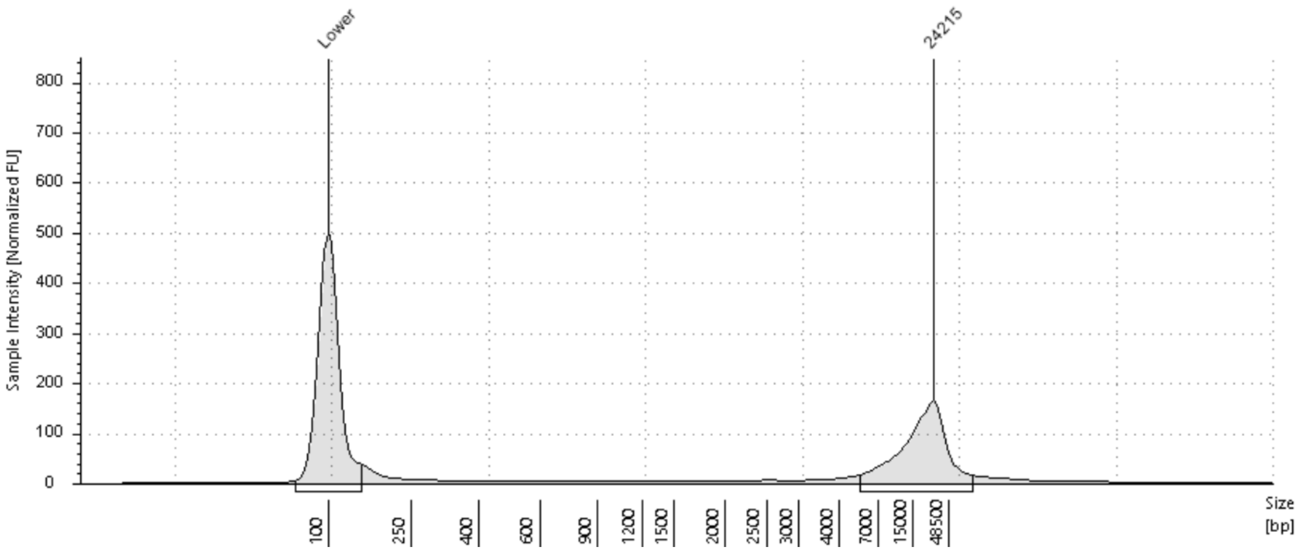


#### Sample Table

| Well | DIN | Conc. [ng/µl] | Sample Description | Alert | Observations |
| --- | --- | --- | --- | --- | --- |
| C1 | 8.1 | 8.69 | p430 | ⚠ | Caution! Expired ScreenTape device; Sample concentration outside recommended range |

#### Peak Table

| Size [bp] | Calibrated Conc. [ng/µl] | Assigned Conc. [ng/µl] | % Integrated Area | From [bp] | To [bp] | Peak Comment | Observations |
| --- | --- | --- | --- | --- | --- | --- | --- |
| 100 | 8.50 | 8.50 | - | 70 | 143 | | Lower Marker |
| 24215 | 5.51 | - | 84.52 | 5449 | >60000 | | |
| - | - | - | - | - | - | | Sample Well |

# D1: p431

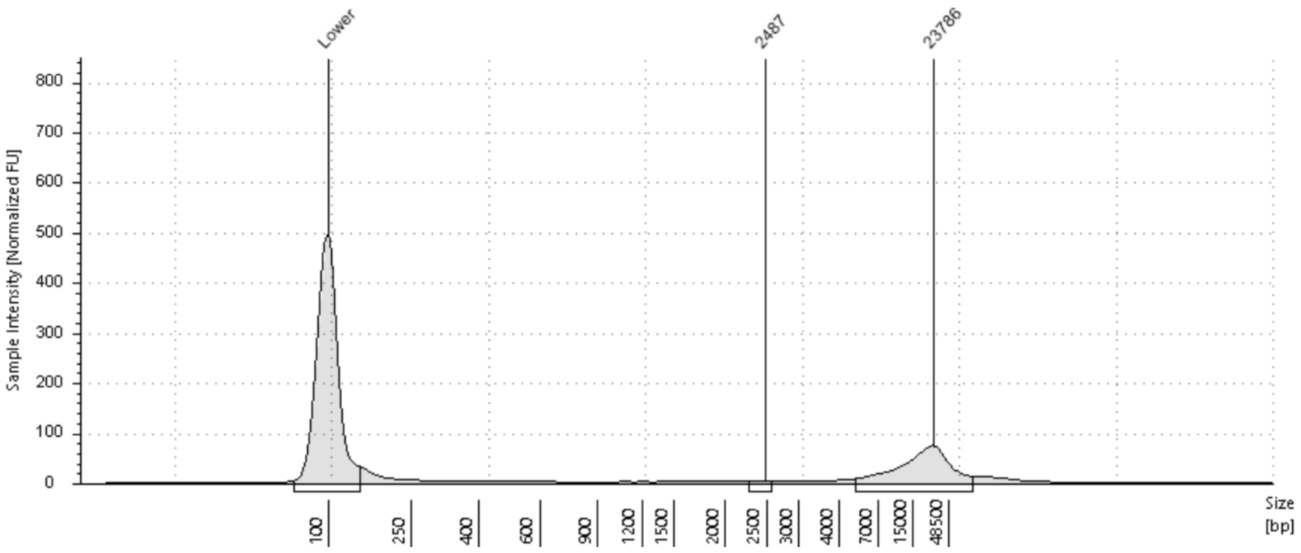


#### Sample Table

| Well | DIN | Conc. [ng/µl] | Sample Description | Alert | Observations |
| --- | --- | --- | --- | --- | --- |
| D1 | 8.3 | 5.31 | p431 | ⚠ | Caution! Expired ScreenTape device; Sample concentration outside recommended range |

#### Peak Table

| Size [bp] | Calibrated Conc. [ng/µl] | Assigned Conc. [ng/µl] | % Integrated Area | From [bp] | To [bp] | Peak Comment | Observations |
| --- | --- | --- | --- | --- | --- | --- | --- |
| 100 | 8.50 | 8.50 | - | 69 | 142 | | Lower Marker |
| 2487 | 0.0620 | - | 1.71 | 2285 | 2581 | | |
| 23786 | 2.91 | - | 80.38 | 5133 | >60000 | | |
| - | - | - | - | - | - | | Sample Well |

# E1: p432

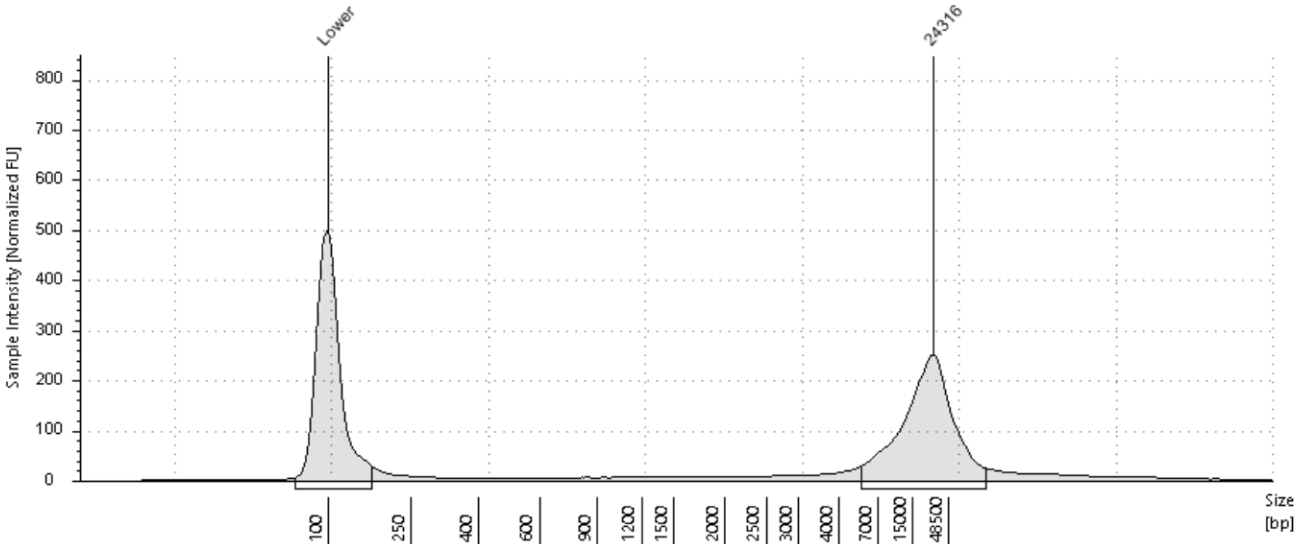


#### Sample Table

| Well | DIN | Conc. [ng/µl] | Sample Description | Alert | Observations |
|---|---|---|---|---|---|
| E1 | 8.2 | 12.9 | p432 | ⚠ | Caution! Expired ScreenTape device |

#### Peak Table

| Size [bp] | Calibrated Conc. [ng/µl] | Assigned Conc. [ng/µl] | % Integrated Area | From [bp] | To [bp] | Peak Comment | Observations |
|---|---|---|---|---|---|---|---|
| 100 | 8.50 | 8.50 | - | 70 | 162 | | Lower Marker |
| 24316 | 8.97 | - | 80.11 | 5536 | >60000 | | |
| - | - | - | - | - | - | | Sample Well |

## F1: p433

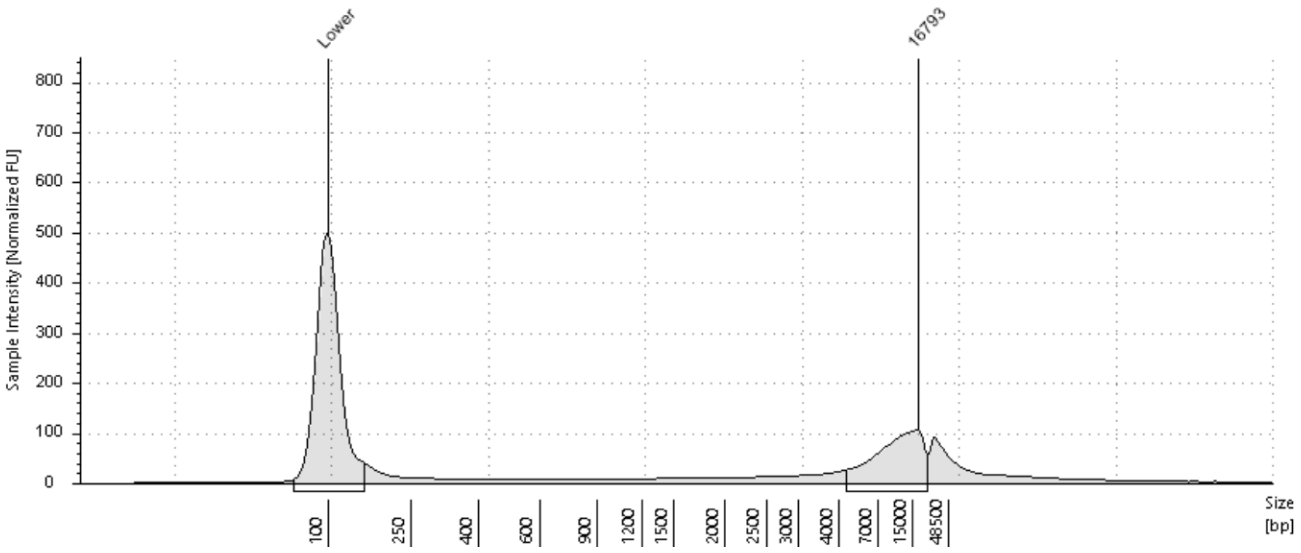


##### Sample Table

| Well | DIN | Conc. [ng/µl] | Sample Description | Alert | Observations |
|---|---|---|---|---|---|
| F1 | 6.9 | 9.61 | p433 | ⚠ | Caution! Expired ScreenTape device; Sample concentration outside recommended range |

##### Peak Table

| Size [bp] | Calibrated Conc. [ng/µl] | Assigned Conc. [ng/µl] | % Integrated Area | From [bp] | To [bp] | Peak Comment | Observations |
|---|---|---|---|---|---|---|---|
| 100 | 8.50 | 8.50 | - | 68 | 149 | | Lower Marker |
| 16793 | 3.46 | - | 71.95 | 4474 | 21048 | | |
| - | - | - | - | - | - | | Sample Well |

# G1: p446

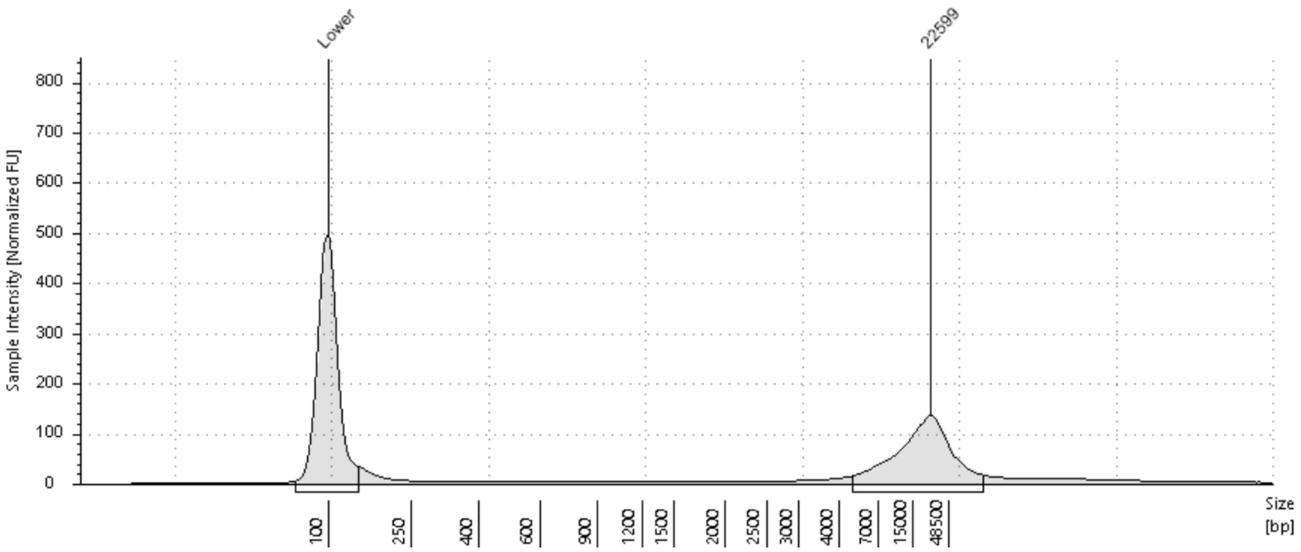


#### Sample Table

| Well | DIN | Conc. [ng/µl] | Sample Description | Alert | Observations |
| --- | --- | --- | --- | --- | --- |
| G1 | 8.4 | 9.57 | p446 | ⚠ | Caution! Expired ScreenTape device; Sample concentration outside recommended range |

#### Peak Table

| Size [bp] | Calibrated Conc. [ng/µl] | Assigned Conc. [ng/µl] | % Integrated Area | From [bp] | To [bp] | Peak Comment | Observations |
| --- | --- | --- | --- | --- | --- | --- | --- |
| 100 | 8.50 | 8.50 | - | 70 | 141 | | Lower Marker |
| 22599 | 6.05 | - | 47.35 | 4873 | >60000 | | |
| - | - | - | - | - | - | | Sample Well |



© Agilent Technologies, Inc. 2023

# H1: p447

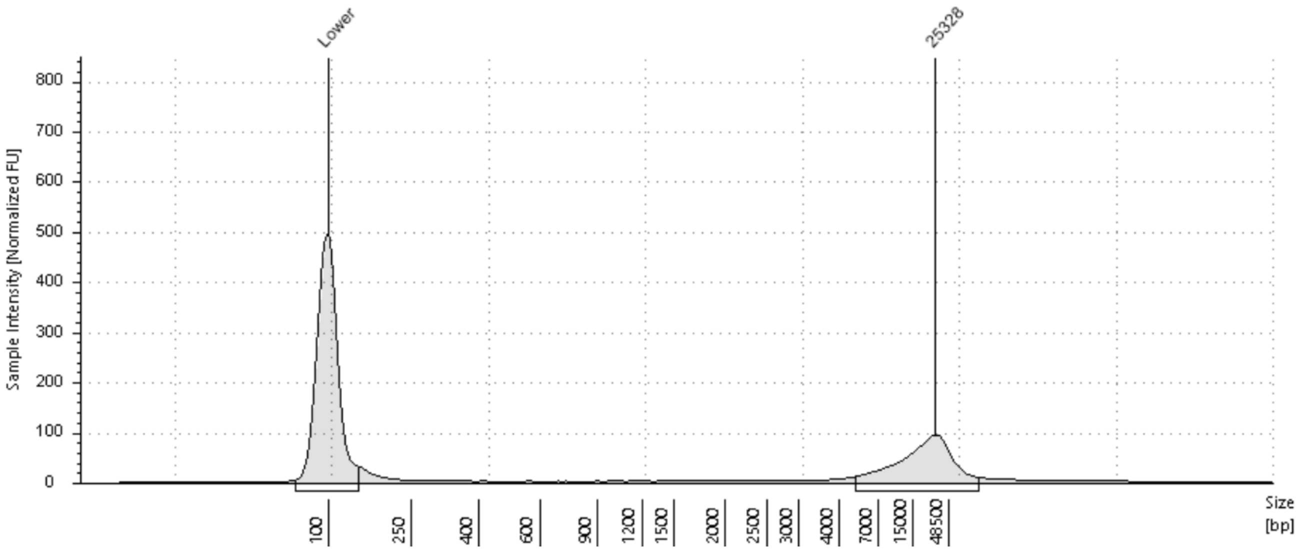


#### Sample Table

| Well | DIN | Conc. [ng/µl] | Sample Description | Alert | Observations |
|---|---|---|---|---|---|
| H1 | 8.5 | 6.51 | p447 | ⚠ | Caution! Expired ScreenTape device; Sample concentration outside recommended range |

#### Peak Table

| Size [bp] | Calibrated Conc. [ng/µl] | Assigned Conc. [ng/µl] | % Integrated Area | From [bp] | To [bp] | Peak Comment | Observations |
|---|---|---|---|---|---|---|---|
| 100 | 8.50 | 8.50 | - | 70 | 141 | | Lower Marker |
| 25328 | 3.94 | - | 67.59 | 5109 | >60000 | | |
| - | - | - | - | - | - | | Sample Well |

# A2: p448

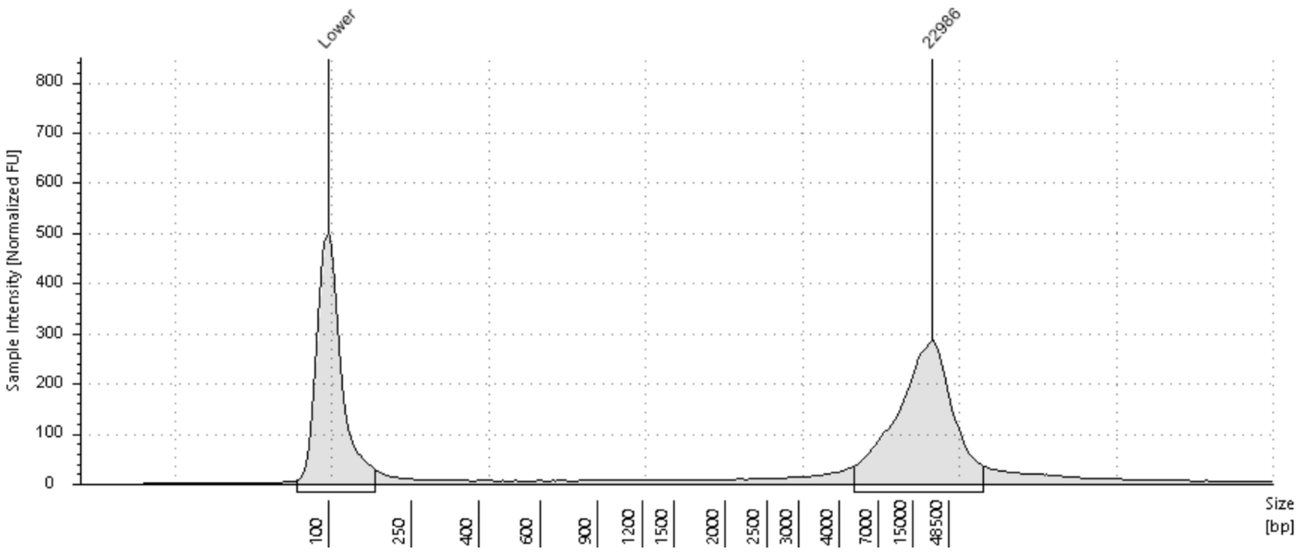


#### Sample Table

| Well | DIN | Conc. [ng/µl] | Sample Description | Alert | Observations |
| --- | --- | --- | --- | --- | --- |
| A2 | 8.0 | 16.2 | p448 | ⚠ | Caution! Expired ScreenTape device |

#### Peak Table

| Size [bp] | Calibrated Conc. [ng/µl] | Assigned Conc. [ng/µl] | % Integrated Area | From [bp] | To [bp] | Peak Comment | Observations |
| --- | --- | --- | --- | --- | --- | --- | --- |
| 100 | 8.50 | 8.50 | - | 70 | 167 | | Lower Marker |
| 22986 | 11.0 | - | 76.03 | 4968 | >60000 | | |
| - | - | - | - | - | - | | Sample Well |

## B2: p449

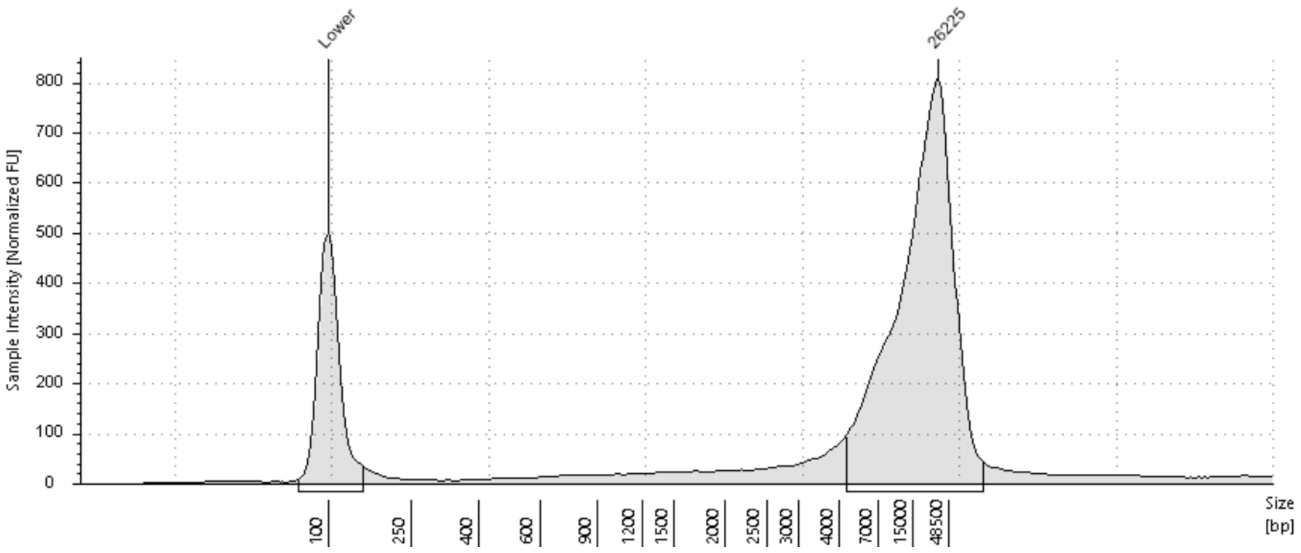


##### Sample Table

| Well | DIN | Conc. [ng/µl] | Sample Description | Alert | Observations |
|---|---|---|---|---|---|
| B2 | 7.6 | 48.7 | p449 | ⚠ | Caution! Expired ScreenTape device |

##### Peak Table

| Size [bp] | Calibrated Conc. [ng/µl] | Assigned Conc. [ng/µl] | % Integrated Area | From [bp] | To [bp] | Peak Comment | Observations |
|---|---|---|---|---|---|---|---|
| 100 | 8.50 | 8.50 | - | 71 | 147 | | Lower Marker |
| 26225 | 34.4 | - | 67.56 | 4480 | >60000 | | |
| - | - | - | - | - | - | | Sample Well |

## C2: p450

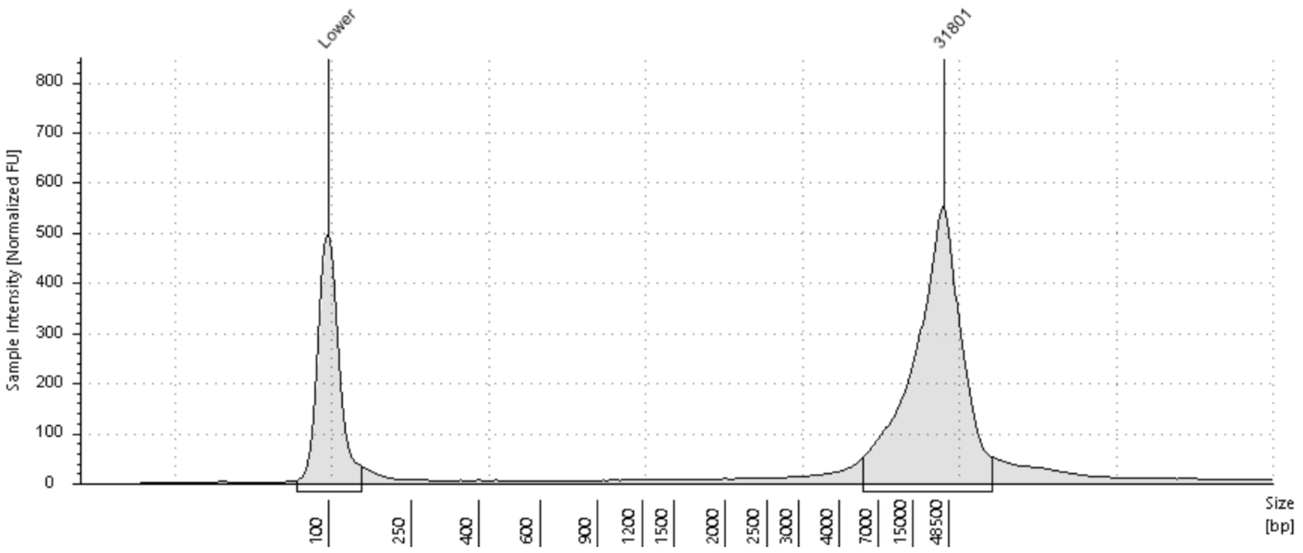


##### Sample Table

| Well | DIN | Conc. [ng/µl] | Sample Description | Alert | Observations |
| --- | --- | --- | --- | --- | --- |
| C2 | 8.6 | 30.3 | p450 | ⚠ | Caution! Expired ScreenTape device |

##### Peak Table

| Size [bp] | Calibrated Conc. [ng/µl] | Assigned Conc. [ng/µl] | % Integrated Area | From [bp] | To [bp] | Peak Comment | Observations |
| --- | --- | --- | --- | --- | --- | --- | --- |
| 100 | 8.50 | 8.50 | - | 71 | 145 | | Lower Marker |
| 31801 | 21.4 | - | 58.70 | 5625 | >60000 | | |
| - | - | - | - | - | - | | Sample Well |

# D2: p451

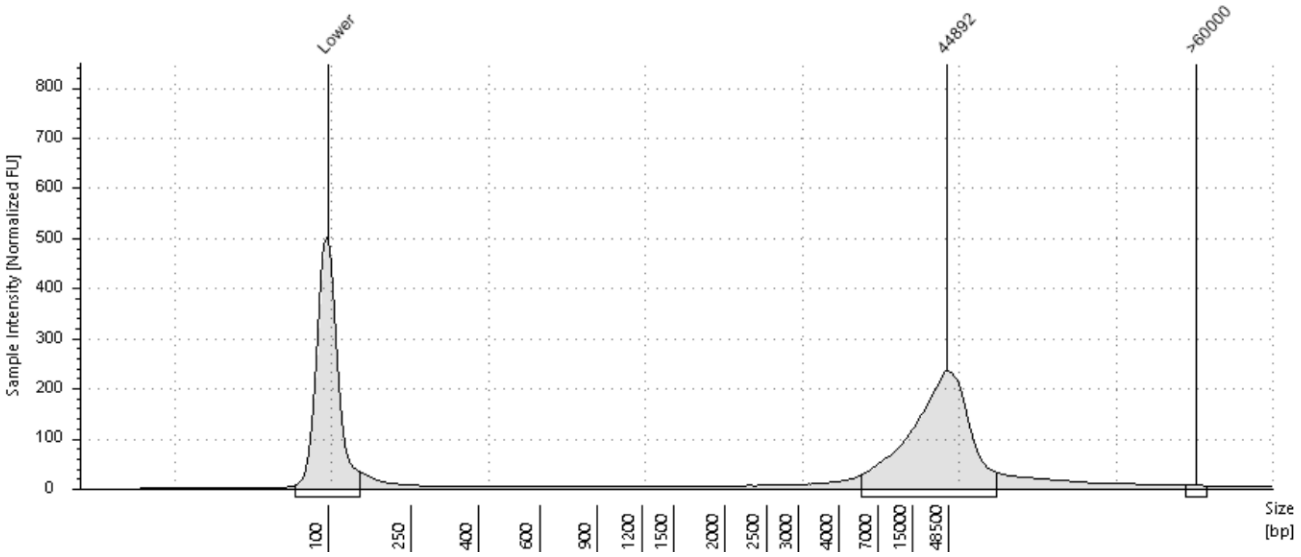



#### Sample Table

| Well | DIN | Conc. [ng/µl] | Sample Description | Alert | Observations |
|---|---|---|---|---|---|
| D2 | 8.8 | 16.2 | p451 | ⚠ | Caution! Expired ScreenTape device |

#### Peak Table

| Size [bp] | Calibrated Conc. [ng/µl] | Assigned Conc. [ng/µl] | % Integrated Area | From [bp] | To [bp] | Peak Comment | Observations |
|---|---|---|---|---|---|---|---|
| 100 | 8.50 | 8.50 | - | 70 | 143 | | Lower Marker |
| 44892 | 11.2 | - | 47.43 | 5612 | >60000 | | |
| >60000 | 0.0961 | - | 0.41 | >60000 | >60000 | | |
| - | - | - | - | - | - | | Sample Well |

## E2: p452

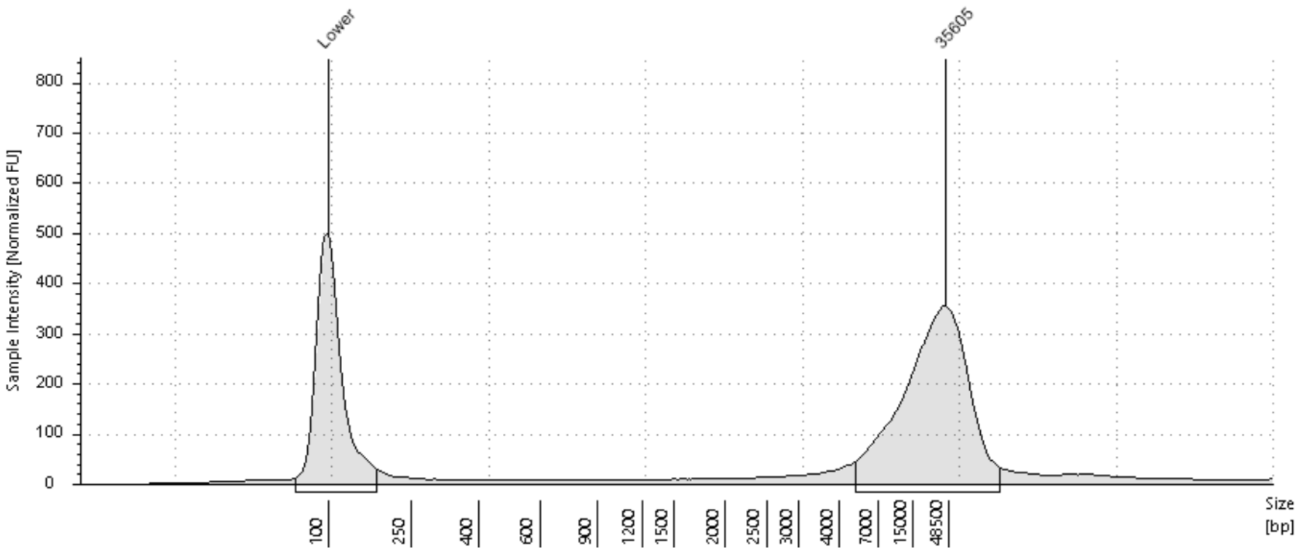


##### Sample Table

| Well | DIN | Conc. [ng/µl] | Sample Description | Alert | Observations |
| --- | --- | --- | --- | --- | --- |
| E2 | 8.3 | 22.9 | p452 | ⚠ | Caution! Expired ScreenTape device |

##### Peak Table

| Size [bp] | Calibrated Conc. [ng/µl] | Assigned Conc. [ng/µl] | % Integrated Area | From [bp] | To [bp] | Peak Comment | Observations |
| --- | --- | --- | --- | --- | --- | --- | --- |
| 100 | 8.50 | 8.50 | - | 70 | 170 | | Lower Marker |
| 35605 | 15.4 | - | 60.70 | 5153 | >60000 | | |
| >60000 | 0.795 | - | 3.12 | >60000 | >60000 | | |
| >60000 | 1.35 | - | 5.30 | >60000 | >60000 | | |
| - | - | - | - | - | - | | Sample Well |

# F2: p453

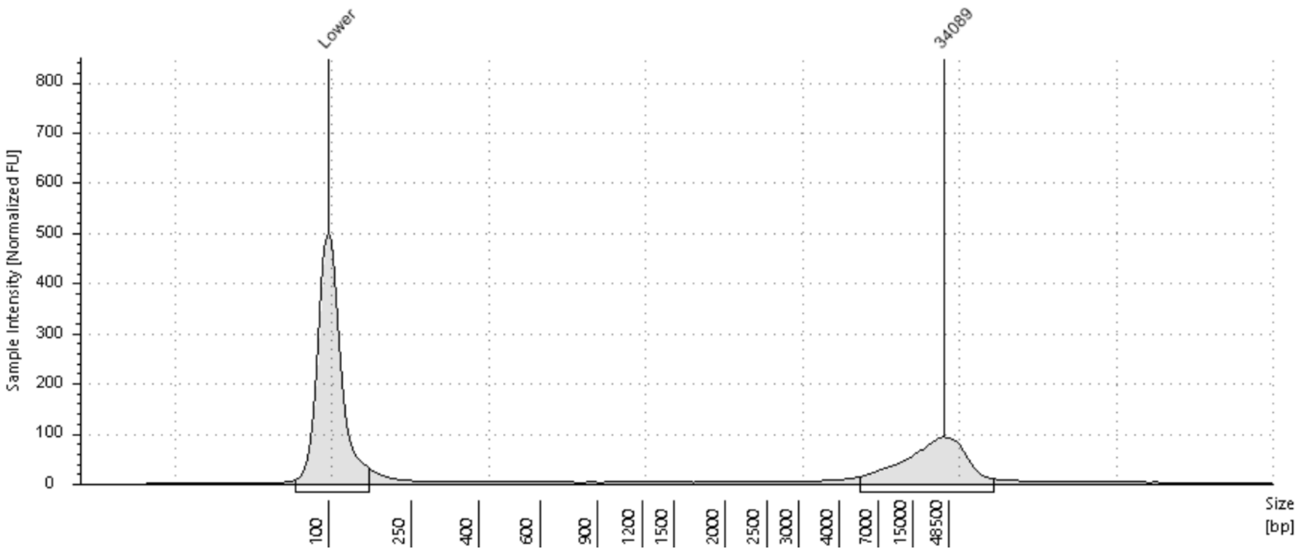


#### Sample Table

| Well | DIN | Conc. [ng/µl] | Sample Description | Alert | Observations |
| --- | --- | --- | --- | --- | --- |
| F2 | 8.8 | 6.78 | p453 | ⚠ | Caution! Expired ScreenTape device; Sample concentration outside recommended range |

#### Peak Table

| Size [bp] | Calibrated Conc. [ng/µl] | Assigned Conc. [ng/µl] | % Integrated Area | From [bp] | To [bp] | Peak Comment | Observations |
| --- | --- | --- | --- | --- | --- | --- | --- |
| 100 | 8.50 | 8.50 | - | 69 | 156 | | Lower Marker |
| 34089 | 4.21 | - | 63.50 | 5478 | >60000 | | |
| >60000 | 0.445 | - | 6.72 | >60000 | >60000 | | |
| - | - | - | - | - | - | | Sample Well |

## G2: p454

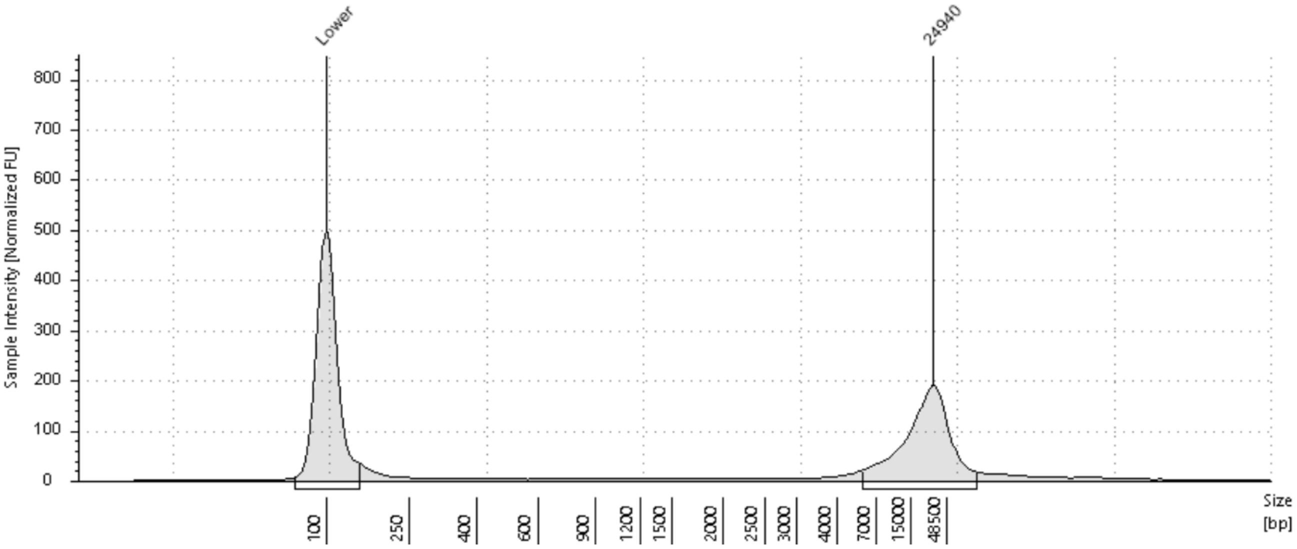


##### Sample Table

| Well | DIN | Conc. [ng/µl] | Sample Description | Alert | Observations |
| --- | --- | --- | --- | --- | --- |
| G2 | 8.6 | 9.85 | p454 | ⚠ | Caution! Expired ScreenTape device; Sample concentration outside recommended range |

##### Peak Table

| Size [bp] | Calibrated Conc. [ng/µl] | Assigned Conc. [ng/µl] | % Integrated Area | From [bp] | To [bp] | Peak Comment | Observations |
| --- | --- | --- | --- | --- | --- | --- | --- |
| 100 | 8.50 | 8.50 | - | 71 | 145 | | Lower Marker |
| 24940 | 6.66 | - | 81.51 | 5764 | >60000 | | |
| - | - | - | - | - | - | | Sample Well |

# H2: p482

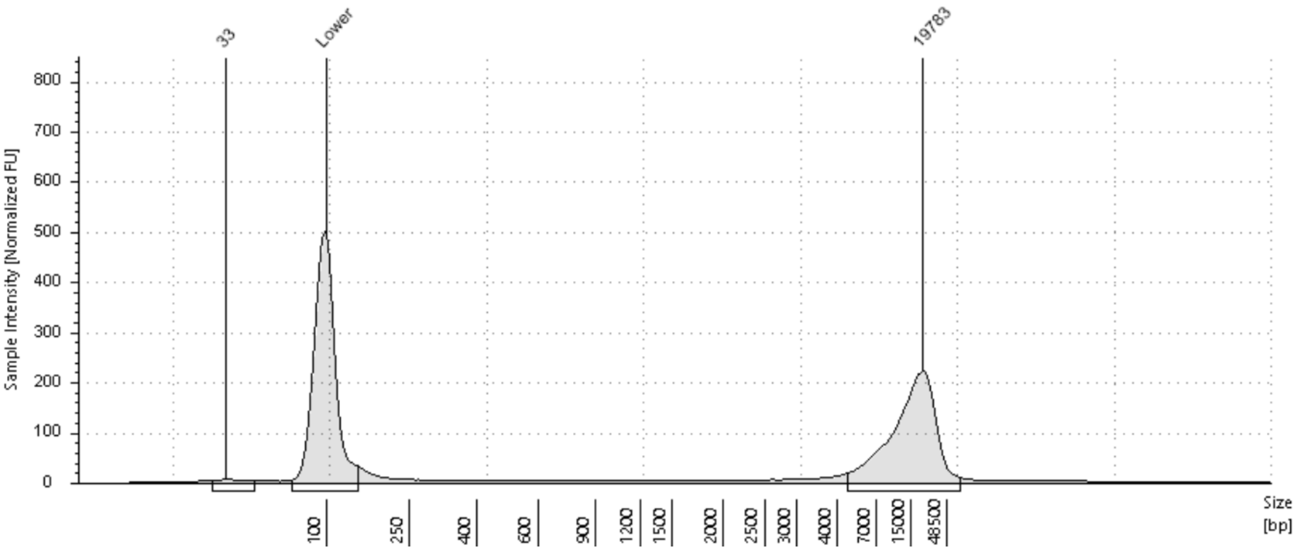


#### Sample Table

| Well | DIN | Conc. [ng/µl] | Sample Description | Alert | Observations |
|---|---|---|---|---|---|
| H2 | 8.0 | 10.7 | p482 | ⚠ | Caution! Expired ScreenTape device; Peak out of Sizing Range |

#### Peak Table

| Size [bp] | Calibrated Conc. [ng/µl] | Assigned Conc. [ng/µl] | % Integrated Area | From [bp] | To [bp] | Peak Comment | Observations |
|---|---|---|---|---|---|---|---|
| 33 | 0.146 | - | 1.58 | 28 | 45 | | Peak outside of Sizing Range |
| 100 | 8.50 | 8.50 | - | 69 | 142 | | Lower Marker |
| 19783 | 7.66 | - | 83.07 | 4661 | >60000 | | |
| - | - | - | - | - | - | | Sample Well |

### Filename: 2026-04-20 - 11.32.53.gDNA

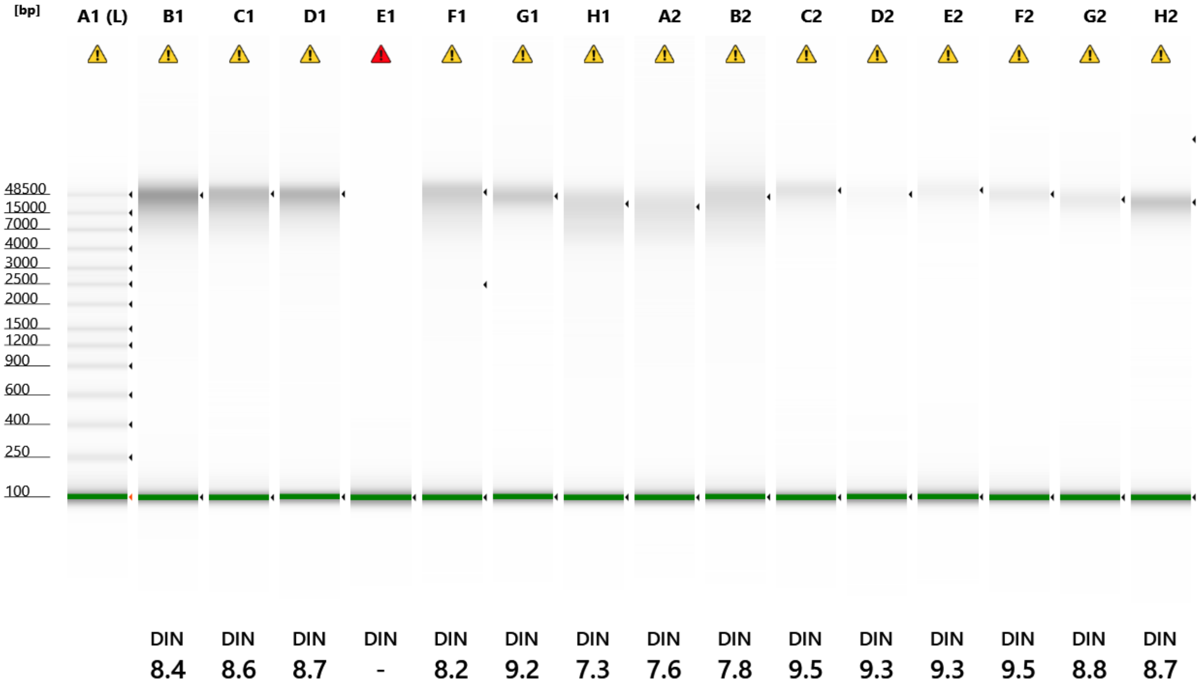


Default image (Contrast 100%)

### A1: Ladder

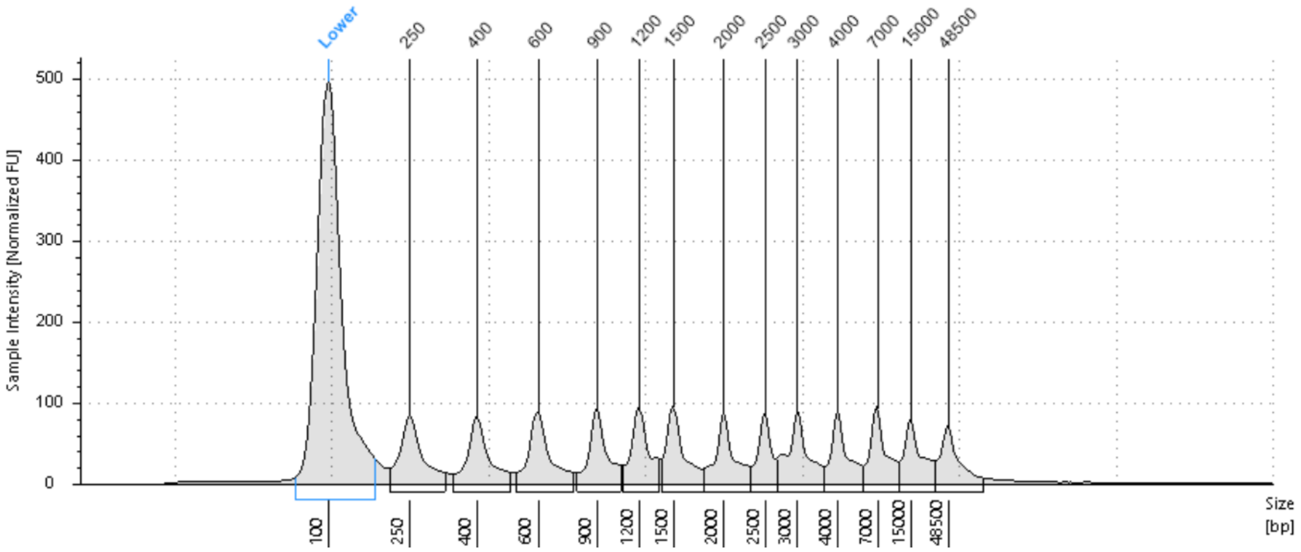


#### Sample Table

| Well | DIN | Conc. [ng/µl] | Sample Description | Alert | Observations |
| --- | --- | --- | --- | --- | --- |
| A1 | - | 14.0 | Ladder | ⚠ | Caution! Expired ScreenTape device; Ladder |

#### Peak Table

| Size [bp] | Calibrated Conc. [ng/µl] | Assigned Conc. [ng/µl] | % Integrated Area | From [bp] | To [bp] | Peak Comment | Observations |
| --- | --- | --- | --- | --- | --- | --- | --- |
| 100 | 8.50 | 8.50 | - | 69 | 169 | | Lower Marker |
| 250 | 1.27 | - | 9.32 | 198 | 319 | | |
| 400 | 1.17 | - | 8.62 | 337 | 501 | | |
| 600 | 1.19 | - | 8.74 | 518 | 761 | | |
| 900 | 1.07 | - | 7.85 | 782 | 1053 | | |
| 1200 | 1.05 | - | 7.70 | 1071 | 1365 | | |
| 1500 | 1.08 | - | 7.92 | 1388 | 1777 | | |
| 2000 | 1.05 | - | 7.70 | 1777 | 2315 | | |
| 2500 | 0.778 | - | 5.71 | 2315 | 2670 | | |
| 3000 | 1.20 | - | 8.81 | 2670 | 3646 | | |
| 4000 | 0.967 | - | 7.10 | 3646 | 5739 | | |
| 7000 | 1.01 | - | 7.40 | 5739 | 11522 | | |
| 15000 | 0.915 | - | 6.71 | 11522 | 25458 | | |
| 48500 | 0.876 | - | 6.43 | 25458 | 79690 | | |

## B1: p506

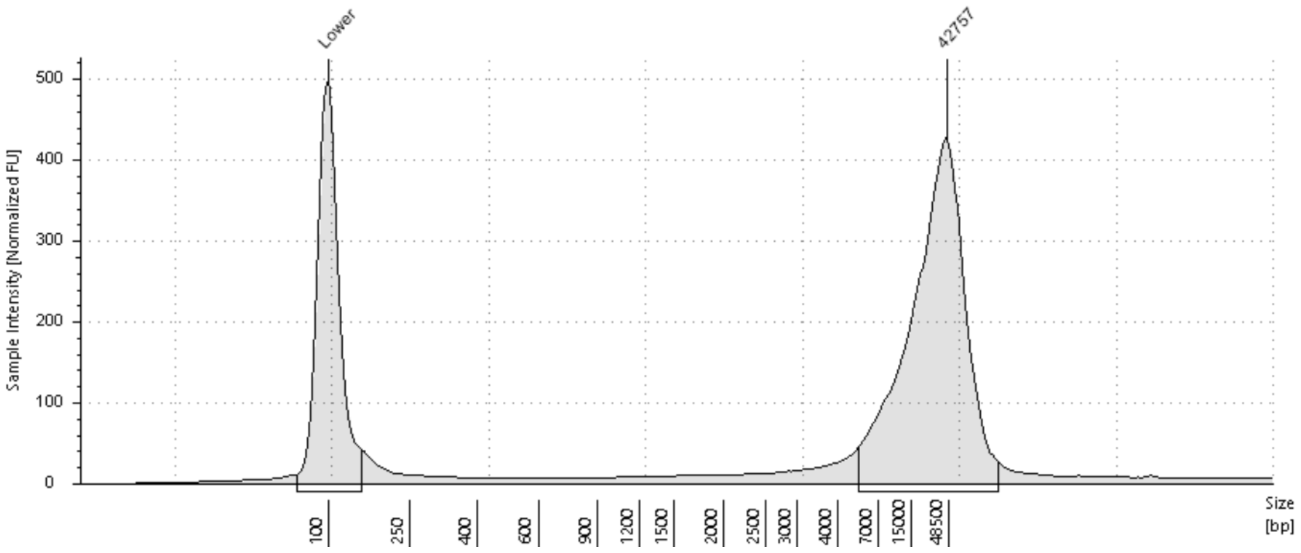


##### Sample Table

| Well | DIN | Conc. [ng/µl] | Sample Description | Alert | Observations |
|---|---|---|---|---|---|
| B1 | 8.4 | 24.2 | p506 | ⚠ | Caution! Expired ScreenTape device |

##### Peak Table

| Size [bp] | Calibrated Conc. [ng/µl] | Assigned Conc. [ng/µl] | % Integrated Area | From [bp] | To [bp] | Peak Comment | Observations |
|---|---|---|---|---|---|---|---|
| 100 | 8.50 | 8.50 | - | 70 | 146 | | Lower Marker |
| 42757 | 18.2 | - | 63.87 | 5408 | >60000 | | |
| - | - | - | - | - | - | | Sample Well |

## C1: p507

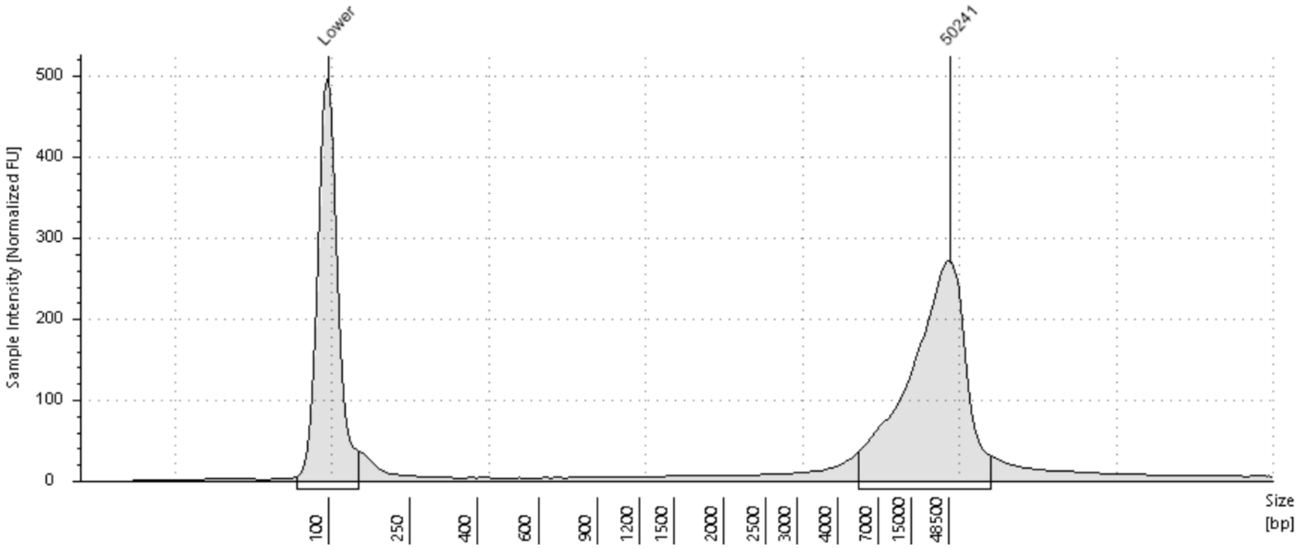


##### Sample Table

| Well | DIN | Conc. [ng/µl] | Sample Description | Alert | Observations |
| --- | --- | --- | --- | --- | --- |
| C1 | 8.6 | 18.9 | p507 | ⚠ | Caution! Expired ScreenTape device |

##### Peak Table

| Size [bp] | Calibrated Conc. [ng/µl] | Assigned Conc. [ng/µl] | % Integrated Area | From [bp] | To [bp] | Peak Comment | Observations |
| --- | --- | --- | --- | --- | --- | --- | --- |
| 100 | 8.50 | 8.50 | - | 70 | 140 | | Lower Marker |
| 50241 | 13.1 | - | 61.42 | 5436 | >60000 | | |
| - | - | - | - | - | - | | Sample Well |

## D1: p514

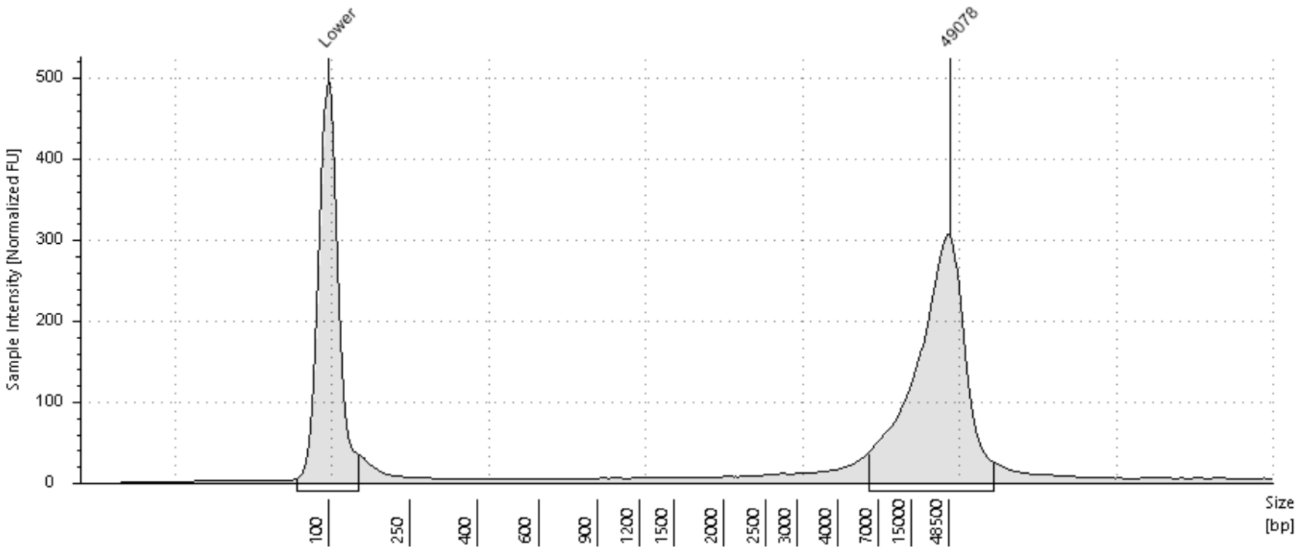


##### Sample Table

| Well | DIN | Conc. [ng/µl] | Sample Description | Alert | Observations |
| --- | --- | --- | --- | --- | --- |
| D1 | 8.7 | 24.2 | p514 | ⚠ | Caution! Expired ScreenTape device |

##### Peak Table

| Size [bp] | Calibrated Conc. [ng/µl] | Assigned Conc. [ng/µl] | % Integrated Area | From [bp] | To [bp] | Peak Comment | Observations |
| --- | --- | --- | --- | --- | --- | --- | --- |
| 100 | 8.50 | 8.50 | - | 70 | 140 | | Lower Marker |
| 49078 | 13.0 | - | 25.42 | 6115 | >60000 | | |
| >60000 | 6.18 | - | 12.11 | >60000 | >60000 | | |
| - | - | - | - | - | - | | Sample Well |

## F1: p554

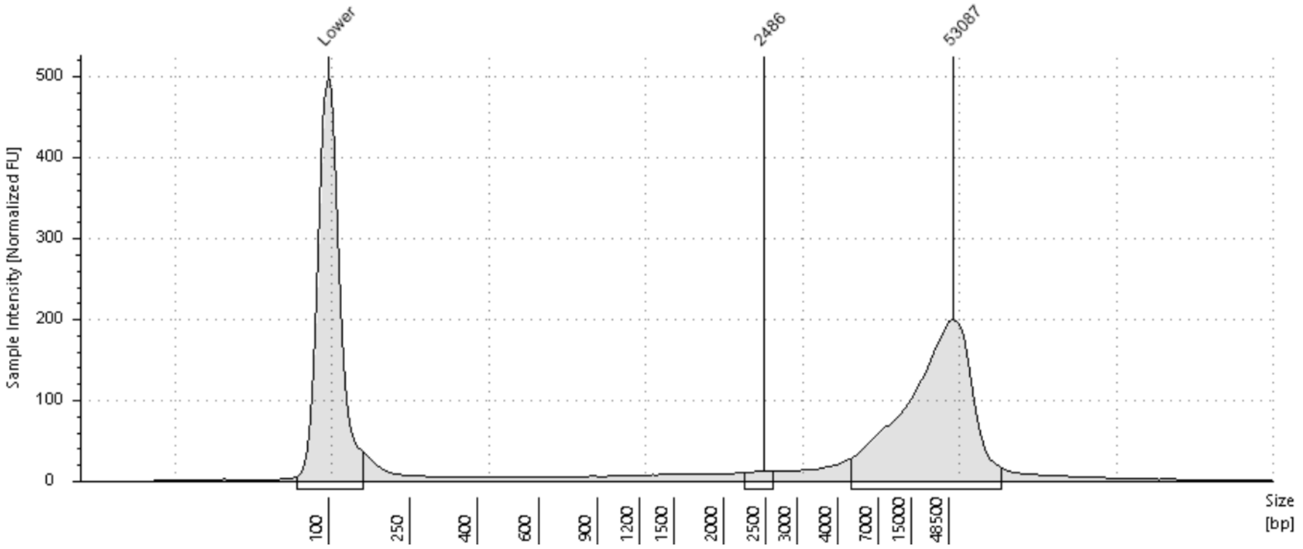


##### Sample Table

| Well | DIN | Conc. [ng/µl] | Sample Description | Alert | Observations |
| --- | --- | --- | --- | --- | --- |
| F1 | 8.2 | 13.4 | p554 | ⚠ | Caution! Expired ScreenTape device |

##### Peak Table

| Size [bp] | Calibrated Conc. [ng/µl] | Assigned Conc. [ng/µl] | % Integrated Area | From [bp] | To [bp] | Peak Comment | Observations |
| --- | --- | --- | --- | --- | --- | --- | --- |
| 100 | 8.50 | 8.50 | - | 71 | 148 | | Lower Marker |
| 2486 | 0.215 | - | 2.09 | 2241 | 2614 | | |
| 53087 | 10.1 | - | 97.91 | 4846 | >60000 | | |

# H1: p972

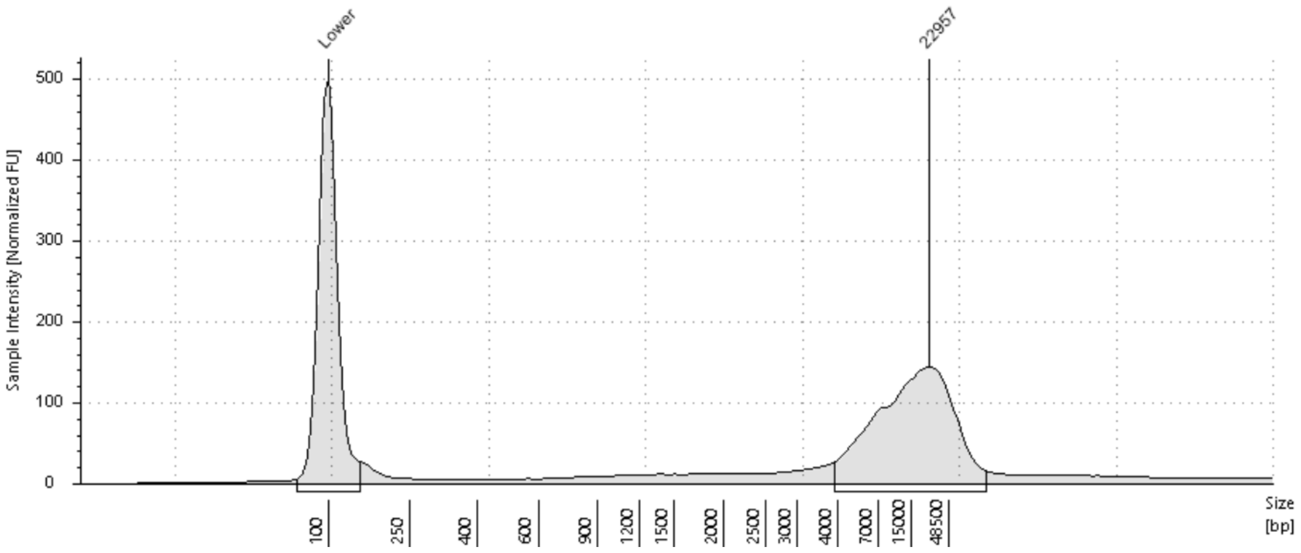


#### Sample Table

| Well | DIN | Conc. [ng/µl] | Sample Description | Alert | Observations |
| --- | --- | --- | --- | --- | --- |
| H1 | 7.3 | 16.3 | p972 | ⚠ | Caution! Expired ScreenTape device |

#### Peak Table

| Size [bp] | Calibrated Conc. [ng/µl] | Assigned Conc. [ng/µl] | % Integrated Area | From [bp] | To [bp] | Peak Comment | Observations |
| --- | --- | --- | --- | --- | --- | --- | --- |
| 100 | 8.50 | 8.50 | - | 71 | 142 | | Lower Marker |
| 22957 | 10.0 | - | 56.95 | 3912 | >60000 | | |
| - | - | - | - | - | - | | Sample Well |

# A2: p973

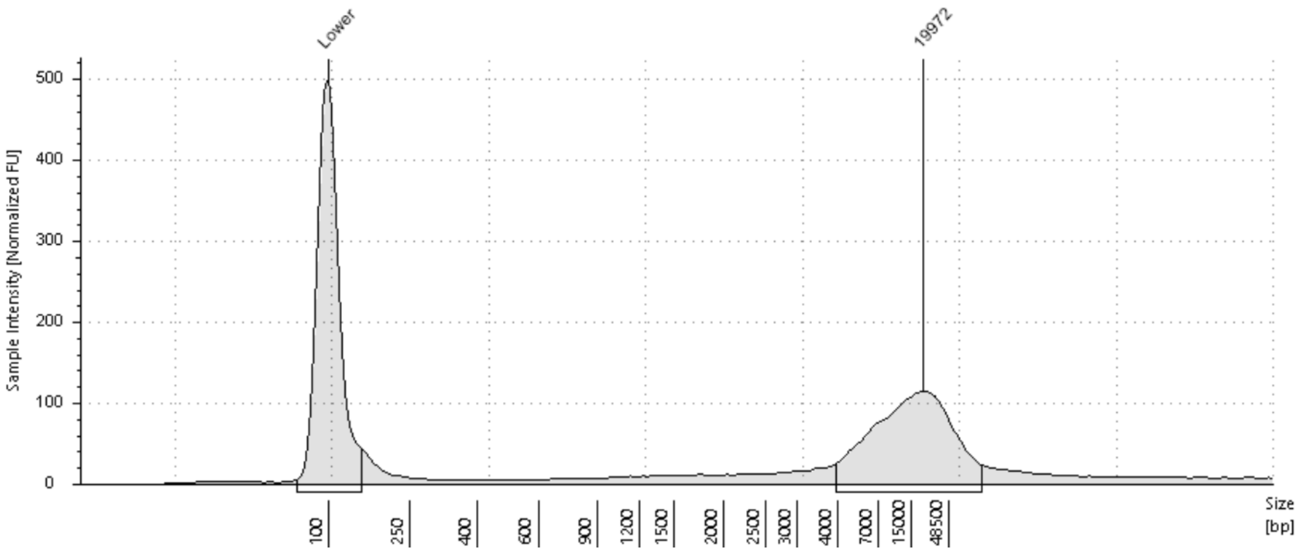


#### Sample Table

| Well | DIN | Conc. [ng/µl] | Sample Description | Alert | Observations |
| --- | --- | --- | --- | --- | --- |
| A2 | 7.6 | 15.0 | p973 | 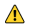 | Caution! Expired ScreenTape device |

#### Peak Table

| Size [bp] | Calibrated Conc. [ng/µl] | Assigned Conc. [ng/µl] | % Integrated Area | From [bp] | To [bp] | Peak Comment | Observations |
| --- | --- | --- | --- | --- | --- | --- | --- |
| 100 | 8.50 | 8.50 | - | 71 | 145 | | Lower Marker |
| 19972 | 6.97 | - | 19.40 | 3952 | >60000 | | |
| - | - | - | - | - | - | | Sample Well |



© Agilent Technologies, Inc. 2023

# B2: p974

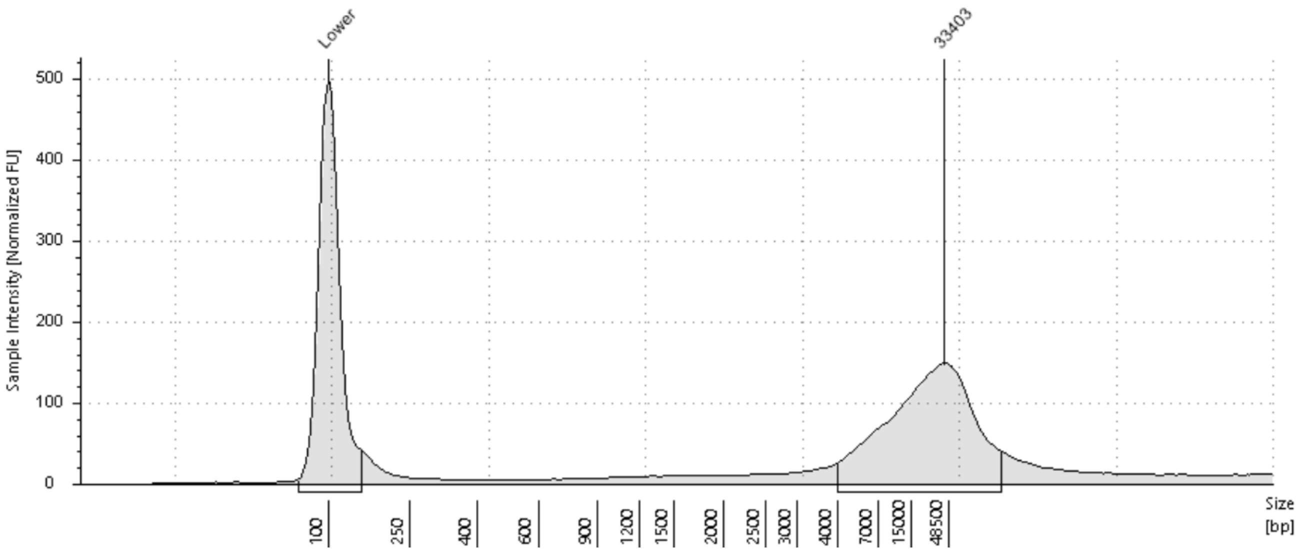



#### Sample Table

| Well | DIN | Conc. [ng/µl] | Sample Description | Alert | Observations |
| --- | --- | --- | --- | --- | --- |
| B2 | 7.8 | 17.5 | p974 | ⚠ | Caution! Expired ScreenTape device |

#### Peak Table

| Size [bp] | Calibrated Conc. [ng/µl] | Assigned Conc. [ng/µl] | % Integrated Area | From [bp] | To [bp] | Peak Comment | Observations |
| --- | --- | --- | --- | --- | --- | --- | --- |
| 100 | 8.50 | 8.50 | - | 71 | 144 | | Lower Marker |
| 33403 | 10.1 | - | 54.60 | 3983 | >60000 | | |
| - | - | - | - | - | - | | Sample Well |

## C2: p1125

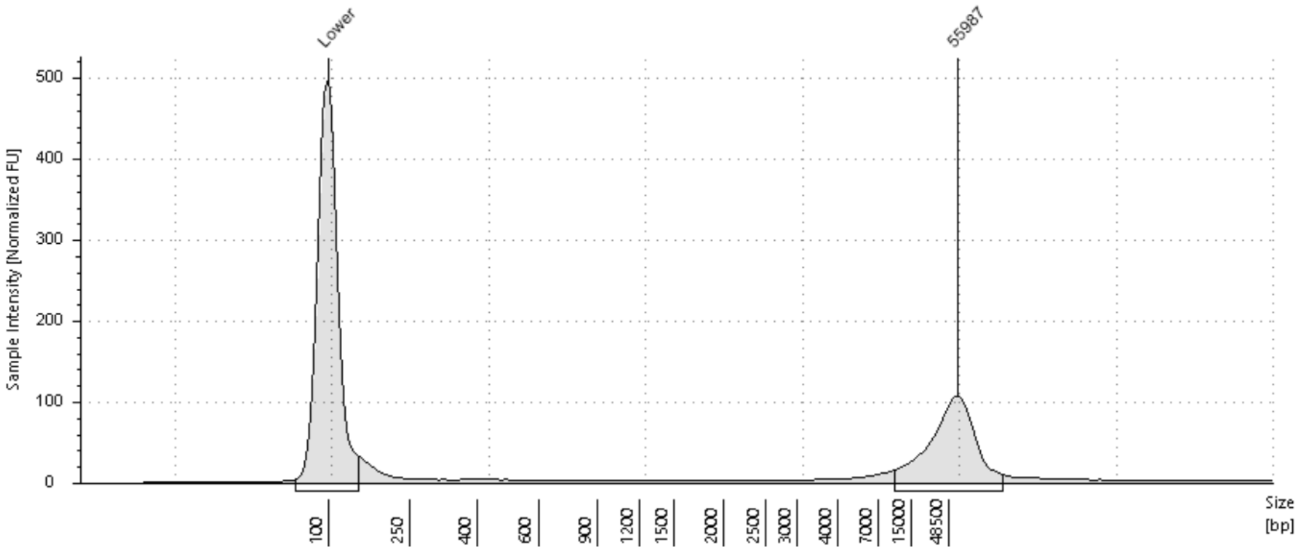


##### Sample Table

| Well | DIN | Conc. [ng/µl] | Sample Description | Alert | Observations |
| --- | --- | --- | --- | --- | --- |
| C2 | 9.5 | 7.32 | p1125 | ⚠ | Caution! Expired ScreenTape device; Sample concentration outside recommended range |

##### Peak Table

| Size [bp] | Calibrated Conc. [ng/µl] | Assigned Conc. [ng/µl] | % Integrated Area | From [bp] | To [bp] | Peak Comment | Observations |
| --- | --- | --- | --- | --- | --- | --- | --- |
| 100 | 8.50 | 8.50 | - | 70 | 142 | | Lower Marker |
| 55987 | 4.00 | - | 53.24 | 10138 | >60000 | | |
| - | - | - | - | - | - | | Sample Well |

## D2: p1126

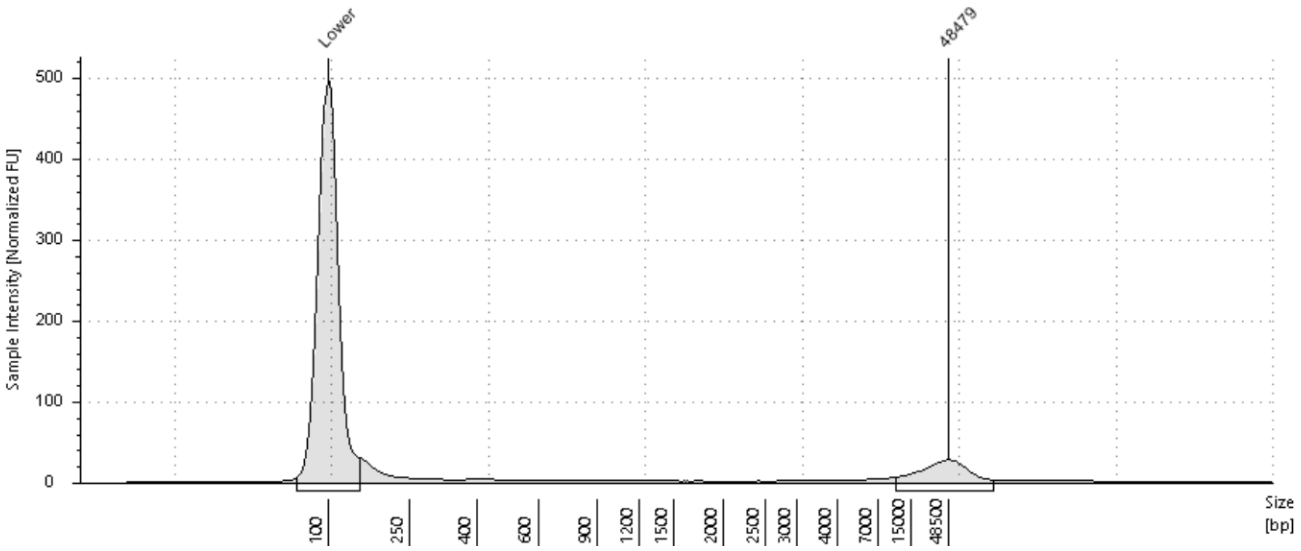


##### Sample Table

| Well | DIN | Conc. [ng/µl] | Sample Description | Alert | Observations |
|---|---|---|---|---|---|
| D2 | 9.3 | 3.13 | p1126 | ⚠ | Caution! Expired ScreenTape device; Sample concentration outside functional range for DIN and the assay |

##### Peak Table

| Size [bp] | Calibrated Conc. [ng/µl] | Assigned Conc. [ng/µl] | % Integrated Area | From [bp] | To [bp] | Peak Comment | Observations |
|---|---|---|---|---|---|---|---|
| 100 | 8.50 | 8.50 | - | 69 | 142 | | Lower Marker |
| 48479 | 1.06 | - | 36.65 | 10471 | >60000 | | |
| >60000 | 0.152 | - | 5.26 | >60000 | >60000 | | |
| >60000 | 0.206 | - | 7.15 | >60000 | >60000 | | |
| - | - | - | - | - | - | | Sample Well |

# E2: p1127

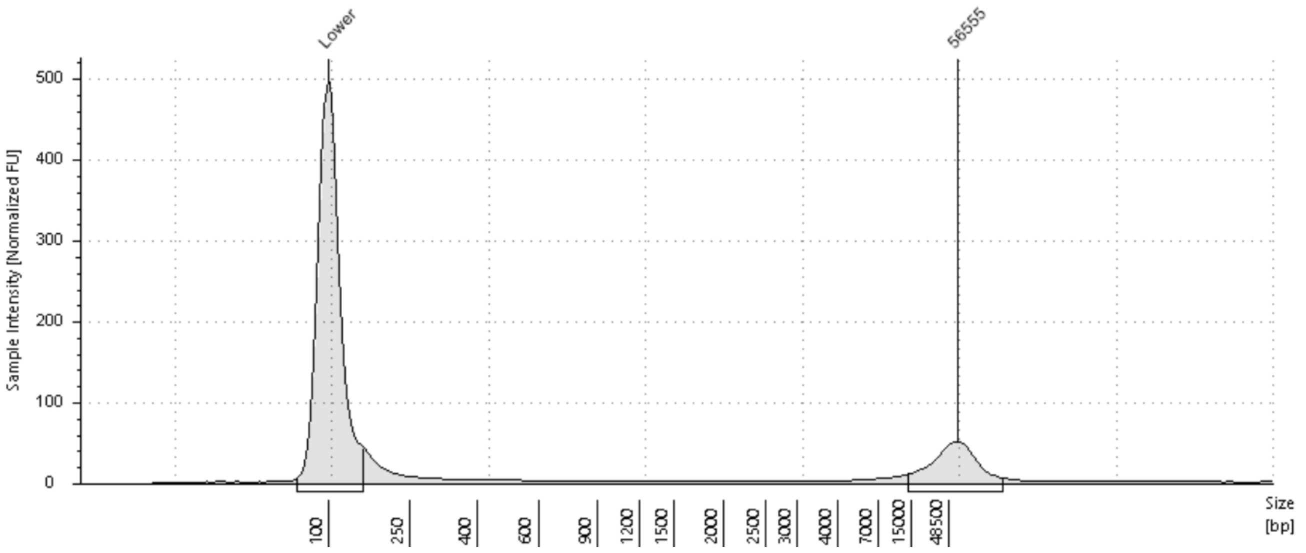


#### Sample Table

| Well | DIN | Conc. [ng/µl] | Sample Description | Alert | Observations |
|---|---|---|---|---|---|
| E2 | 9.3 | 4.68 | p1127 | 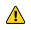 | Caution! Expired ScreenTape device; Sample concentration outside functional range for DIN and the assay |

#### Peak Table

| Size [bp] | Calibrated Conc. [ng/µl] | Assigned Conc. [ng/µl] | % Integrated Area | From [bp] | To [bp] | Peak Comment | Observations |
|---|---|---|---|---|---|---|---|
| 100 | 8.50 | 8.50 | - | 70 | 148 | | Lower Marker |
| 56555 | 1.71 | - | 33.85 | 13792 | >60000 | | |
| >60000 | 0.344 | - | 6.82 | >60000 | >60000 | | |
| >60000 | 0.260 | - | 5.16 | >60000 | >60000 | | |
| - | - | - | - | - | - | | Sample Well |

# G2: p1134

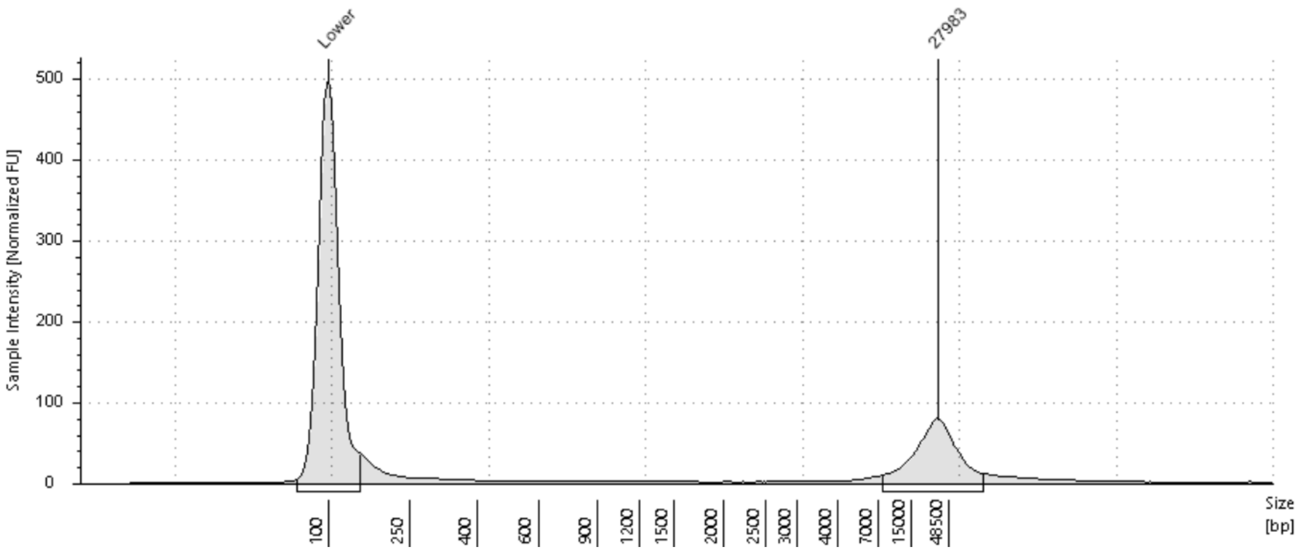


#### Sample Table

| Well | DIN | Conc. [ng/µl] | Sample Description | Alert | Observations |
| --- | --- | --- | --- | --- | --- |
| G2 | 8.8 | 5.35 | p1134 | ⚠ | Caution! Expired ScreenTape device; Sample concentration outside recommended range |

#### Peak Table

| Size [bp] | Calibrated Conc. [ng/µl] | Assigned Conc. [ng/µl] | % Integrated Area | From [bp] | To [bp] | Peak Comment | Observations |
| --- | --- | --- | --- | --- | --- | --- | --- |
| 100 | 8.50 | 8.50 | - | 70 | 144 | | Lower Marker |
| 27983 | 2.78 | - | 44.97 | 7846 | >60000 | | |
| - | - | - | - | - | - | | Sample Well |

## H2: p1135

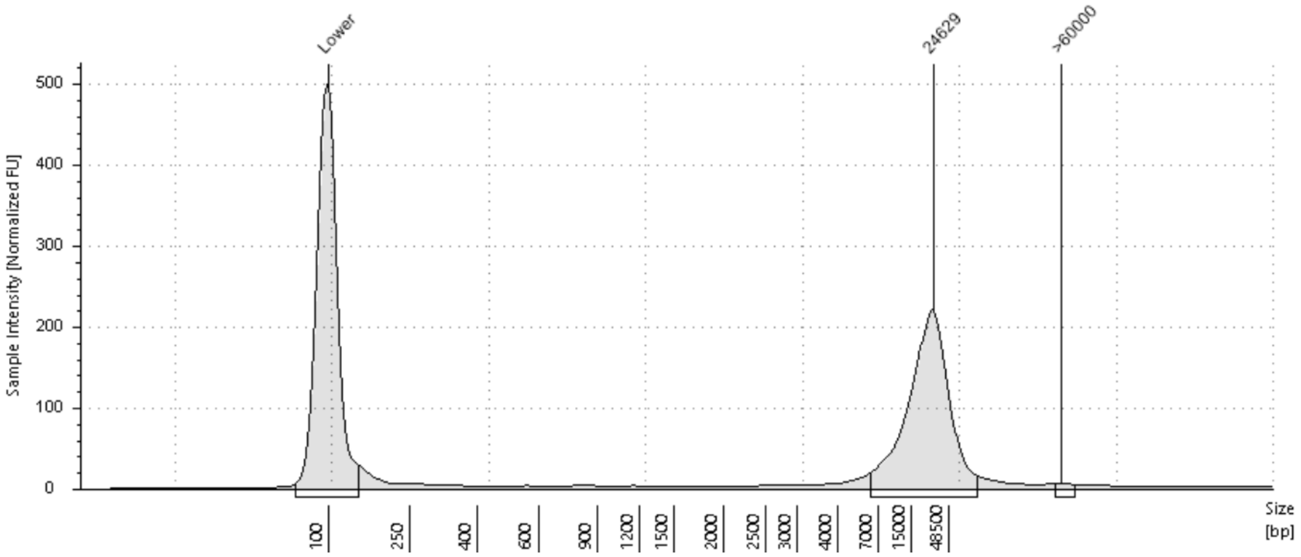


##### Sample Table

| Well | DIN | Conc. [ng/µl] | Sample Description | Alert | Observations |
|---|---|---|---|---|---|
| H2 | 8.7 | 10.9 | p1135 | ⚠ | Caution! Expired ScreenTape device |

##### Peak Table

| Size [bp] | Calibrated Conc. [ng/µl] | Assigned Conc. [ng/µl] | % Integrated Area | From [bp] | To [bp] | Peak Comment | Observations |
|---|---|---|---|---|---|---|---|
| 100 | 8.50 | 8.50 | - | 69 | 140 | | Lower Marker |
| 24629 | 7.44 | - | 67.82 | 6337 | >60000 | | |
| >60000 | 0.0819 | - | 0.75 | >60000 | >60000 | | |
| - | - | - | - | - | - | | Sample Well |

### Filename: 2026-04-20 - 12.32.45.gDNA

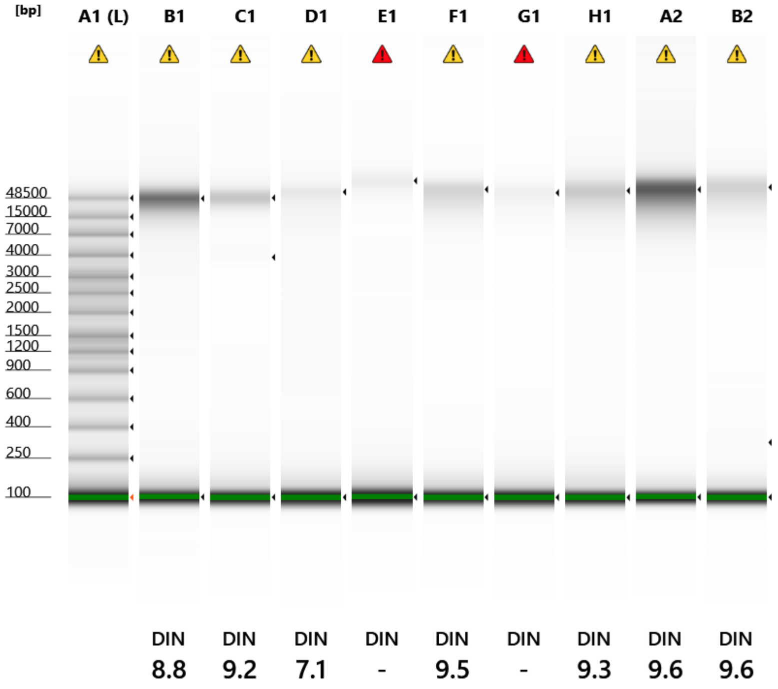



Default image (Contrast 100%)

### A1: Ladder

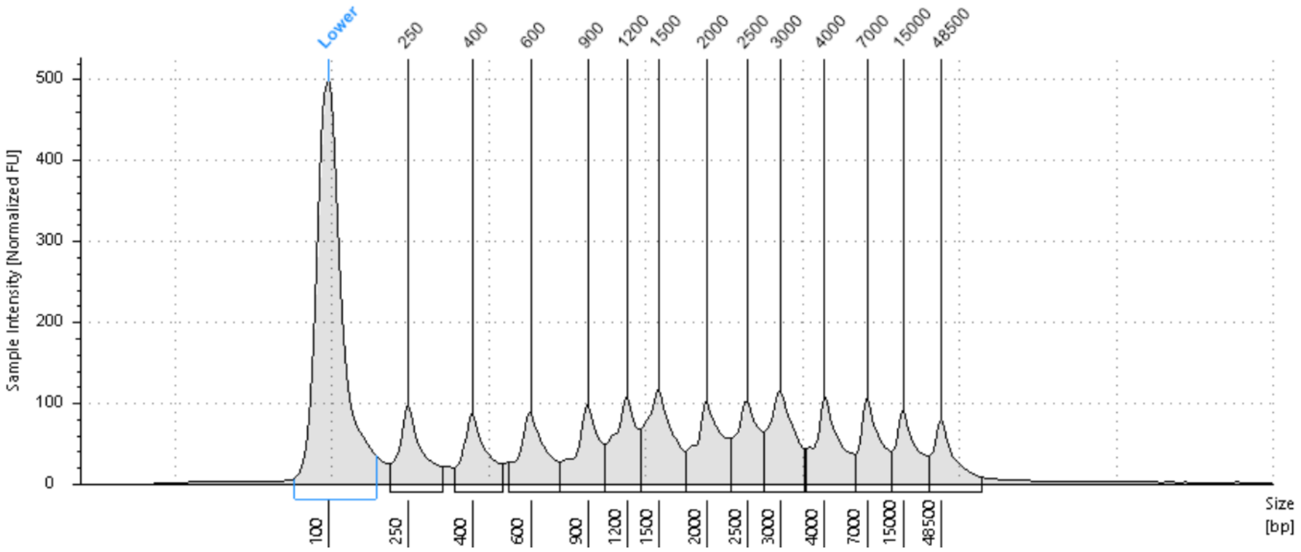


#### Sample Table

| Well | DIN | Conc. [ng/µl] | Sample Description | Alert | Observations |
| --- | --- | --- | --- | --- | --- |
| A1 | - | 20.2 | Ladder | ⚠ | Caution! Expired ScreenTape device; Ladder |

#### Peak Table

| Size [bp] | Calibrated Conc. [ng/µl] | Assigned Conc. [ng/µl] | % Integrated Area | From [bp] | To [bp] | Peak Comment | Observations |
| --- | --- | --- | --- | --- | --- | --- | --- |
| 100 | 8.50 | 8.50 | - | 68 | 173 | | Lower Marker |
| 250 | 1.44 | - | 7.25 | 203 | 322 | | |
| 400 | 1.27 | - | 6.41 | 351 | 492 | | |
| 600 | 1.43 | - | 7.23 | 515 | 738 | | |
| 900 | 1.45 | - | 7.33 | 738 | 1019 | | |
| 1200 | 1.56 | - | 7.87 | 1019 | 1312 | | |
| 1500 | 2.09 | - | 10.53 | 1312 | 1752 | | |
| 2000 | 1.77 | - | 8.91 | 1752 | 2293 | | |
| 2500 | 1.47 | - | 7.40 | 2293 | 2739 | | |
| 3000 | 1.91 | - | 9.66 | 2739 | 3523 | | |
| 4000 | 1.74 | - | 8.76 | 3553 | 6009 | | |
| 7000 | 1.39 | - | 7.02 | 6009 | 11741 | | |
| 15000 | 1.23 | - | 6.20 | 11741 | 25942 | | |
| 48500 | 1.08 | - | 5.43 | 25942 | 83117 | | |

## B1: p1136

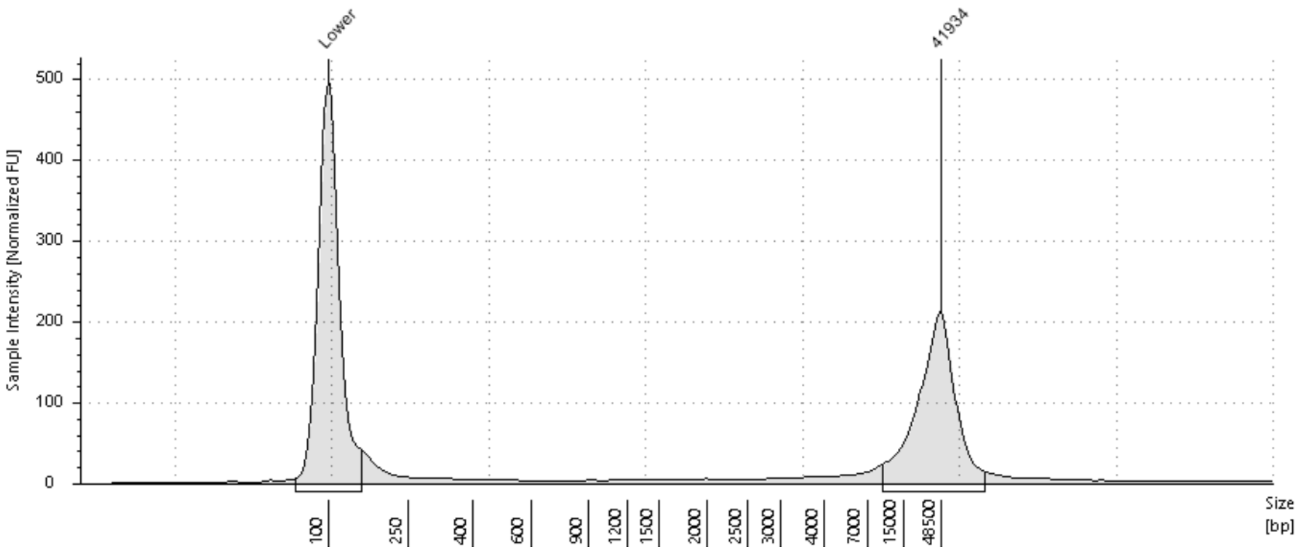


##### Sample Table

| Well | DIN | Conc. [ng/µl] | Sample Description | Alert | Observations |
|---|---|---|---|---|---|
| B1 | 8.8 | 10.1 | p1136 | ⚠ | Caution! Expired ScreenTape device |

##### Peak Table

| Size [bp] | Calibrated Conc. [ng/µl] | Assigned Conc. [ng/µl] | % Integrated Area | From [bp] | To [bp] | Peak Comment | Observations |
|---|---|---|---|---|---|---|---|
| 100 | 8.50 | 8.50 | - | 69 | 146 | | Lower Marker |
| 41934 | 6.40 | - | 77.28 | 9712 | >60000 | | |
| - | - | - | - | - | - | | Sample Well |

## D1: p1155

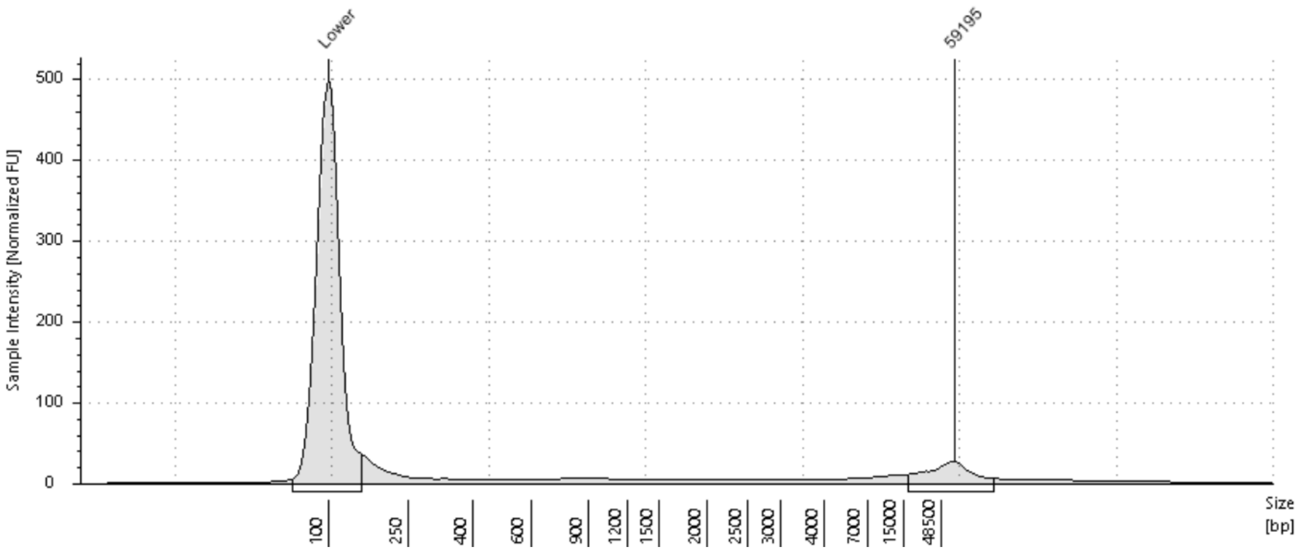


##### Sample Table

| Well | DIN | Conc. [ng/µl] | Sample Description | Alert | Observations |
| --- | --- | --- | --- | --- | --- |
| D1 | 7.1 | 4.09 | p1155 | ⚠ | Caution! Expired ScreenTape device; Sample concentration outside functional range for DIN and the assay |

##### Peak Table

| Size [bp] | Calibrated Conc. [ng/µl] | Assigned Conc. [ng/µl] | % Integrated Area | From [bp] | To [bp] | Peak Comment | Observations |
| --- | --- | --- | --- | --- | --- | --- | --- |
| 100 | 8.50 | 8.50 | - | 67 | 146 | | Lower Marker |
| 59195 | 0.843 | - | 25.64 | 16634 | >60000 | | |
| - | - | - | - | - | - | | Sample Well |

## E1: p1206

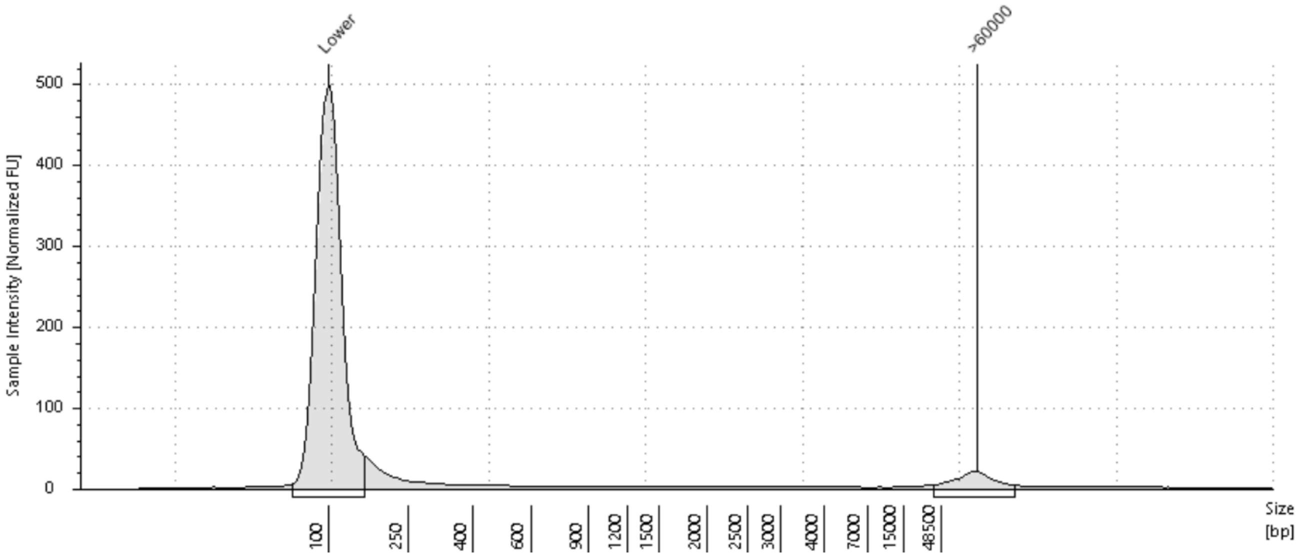


##### Sample Table

| Well | DIN | Conc. [ng/µl] | Sample Description | Alert | Observations |
| --- | --- | --- | --- | --- | --- |
| E1 | - | 2.01 | p1206 | 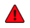 | Caution! Expired ScreenTape device; Sample concentration outside functional range for DIN and the assay |

##### Peak Table

| Size [bp] | Calibrated Conc. [ng/µl] | Assigned Conc. [ng/µl] | % Integrated Area | From [bp] | To [bp] | Peak Comment | Observations |
| --- | --- | --- | --- | --- | --- | --- | --- |
| 100 | 8.50 | 8.50 | - | 66 | 151 | | Lower Marker |
| >60000 | 0.520 | - | 89.97 | 29076 | >60000 | | |
| - | - | - | - | - | - | | Sample Well |

## F1: p1207

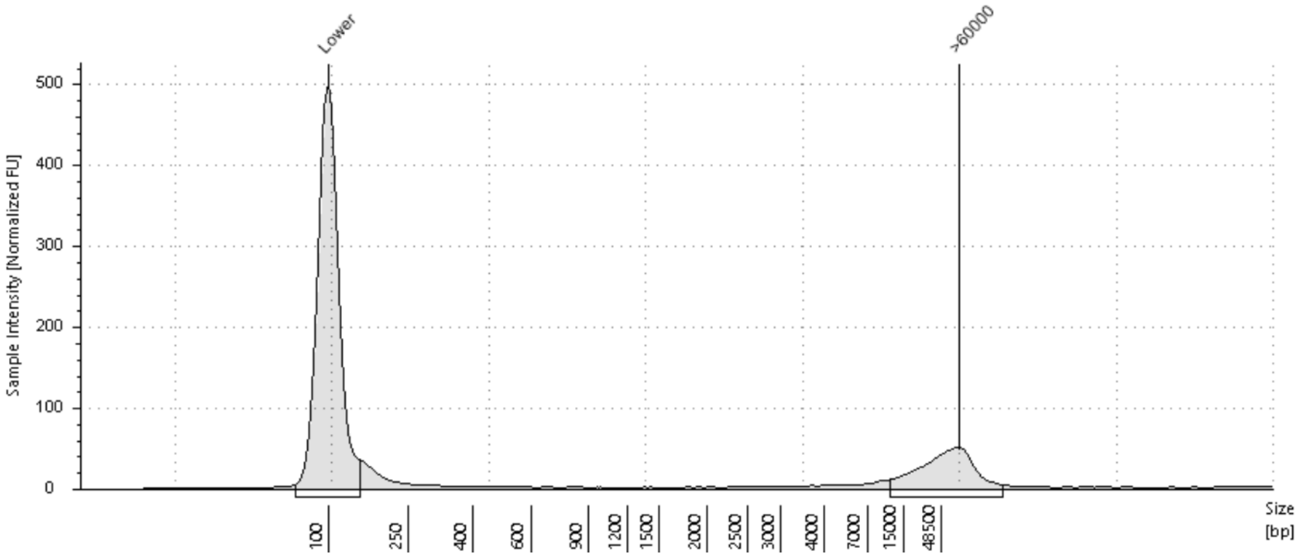


##### Sample Table

| Well | DIN | Conc. [ng/µl] | Sample Description | Alert | Observations |
| --- | --- | --- | --- | --- | --- |
| F1 | 9.5 | 4.37 | p1207 | ⚠ | Caution! Expired ScreenTape device; Sample concentration outside functional range for DIN and the assay |

##### Peak Table

| Size [bp] | Calibrated Conc. [ng/µl] | Assigned Conc. [ng/µl] | % Integrated Area | From [bp] | To [bp] | Peak Comment | Observations |
| --- | --- | --- | --- | --- | --- | --- | --- |
| 100 | 8.50 | 8.50 | - | 68 | 145 | | Lower Marker |
| >60000 | 2.12 | - | 49.55 | 11256 | >60000 | | |
| - | - | - | - | - | - | | Sample Well |

## G1: p1208

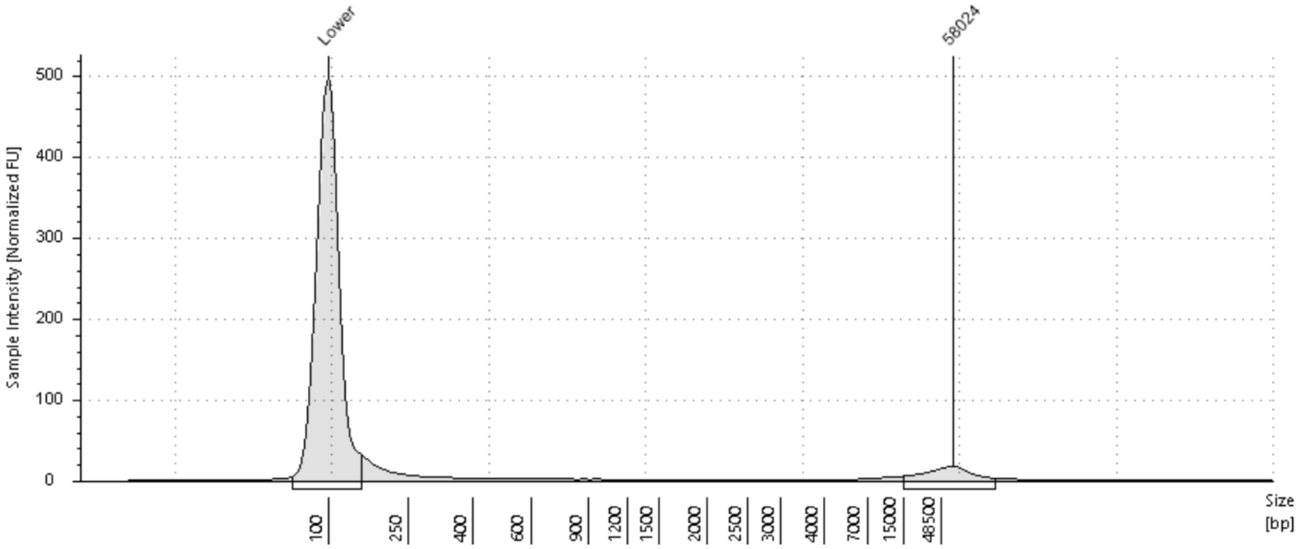


##### Sample Table

| Well | DIN | Conc. [ng/µl] | Sample Description | Alert | Observations |
| --- | --- | --- | --- | --- | --- |
| G1 | - | 1.89 | p1208 | 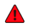 | Caution! Expired ScreenTape device; Sample concentration outside functional range for DIN and the assay |

##### Peak Table

| Size [bp] | Calibrated Conc. [ng/µl] | Assigned Conc. [ng/µl] | % Integrated Area | From [bp] | To [bp] | Peak Comment | Observations |
| --- | --- | --- | --- | --- | --- | --- | --- |
| 100 | 8.50 | 8.50 | - | 67 | 145 | | Lower Marker |
| 58024 | 0.596 | - | 79.83 | 15457 | >60000 | | |
| - | - | - | - | - | - | | Sample Well |

## H1: p1209

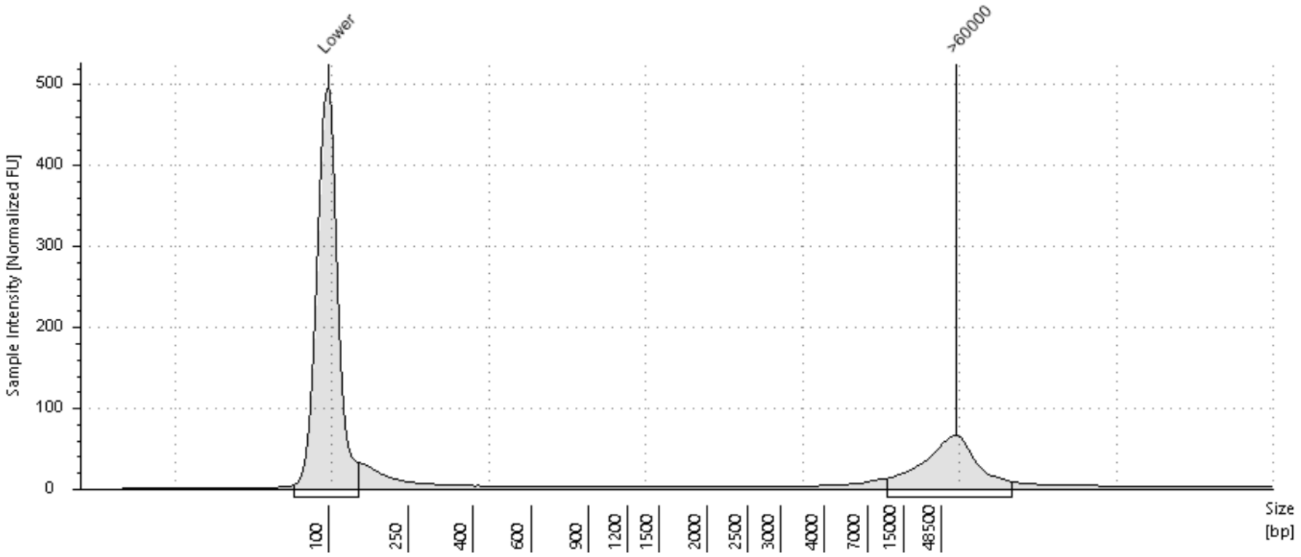


##### Sample Table

| Well | DIN | Conc. [ng/µl] | Sample Description | Alert | Observations |
| --- | --- | --- | --- | --- | --- |
| H1 | 9.3 | 6.31 | p1209 | ⚠ | Caution! Expired ScreenTape device; Sample concentration outside recommended range |

##### Peak Table

| Size [bp] | Calibrated Conc. [ng/µl] | Assigned Conc. [ng/µl] | % Integrated Area | From [bp] | To [bp] | Peak Comment | Observations |
| --- | --- | --- | --- | --- | --- | --- | --- |
| 100 | 8.50 | 8.50 | - | 68 | 141 | | Lower Marker |
| >60000 | 2.93 | - | 54.21 | 10836 | >60000 | | |
| - | - | - | - | - | - | | Sample Well |

## A2: p1210

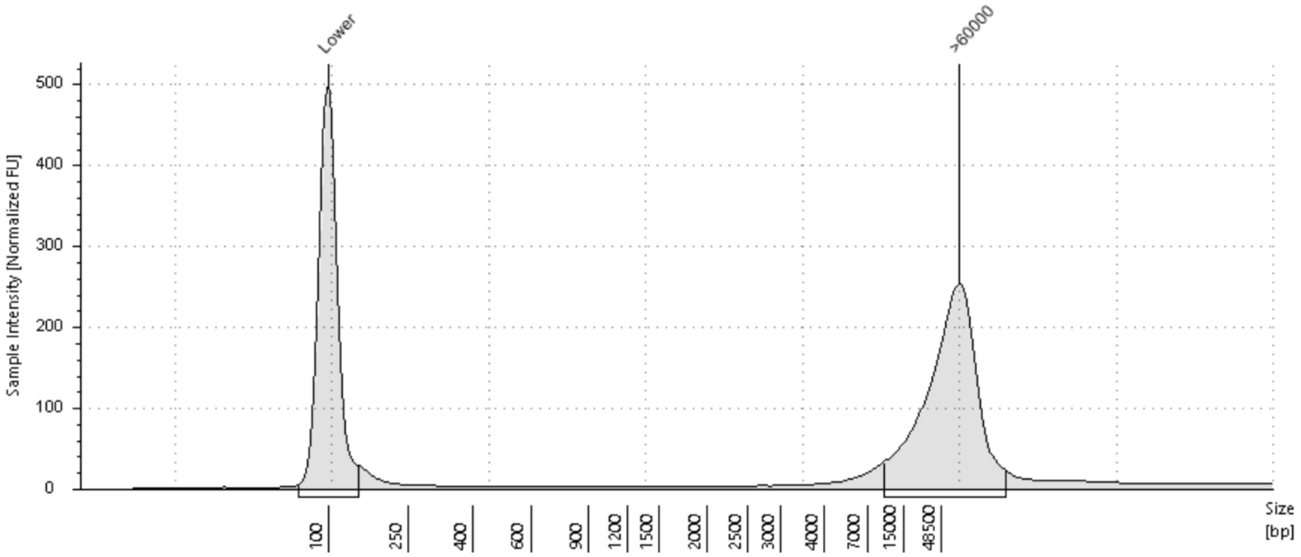


##### Sample Table

| Well | DIN | Conc. [ng/µl] | Sample Description | Alert | Observations |
| --- | --- | --- | --- | --- | --- |
| A2 | 9.6 | 16.1 | p1210 | ⚠ | Caution! Expired ScreenTape device |

##### Peak Table

| Size [bp] | Calibrated Conc. [ng/µl] | Assigned Conc. [ng/µl] | % Integrated Area | From [bp] | To [bp] | Peak Comment | Observations |
| --- | --- | --- | --- | --- | --- | --- | --- |
| 100 | 8.50 | 8.50 | - | 71 | 141 | | Lower Marker |
| >60000 | 11.2 | - | 50.12 | 10065 | >60000 | | |
| - | - | - | - | - | - | | Sample Well |

## B2: p1211

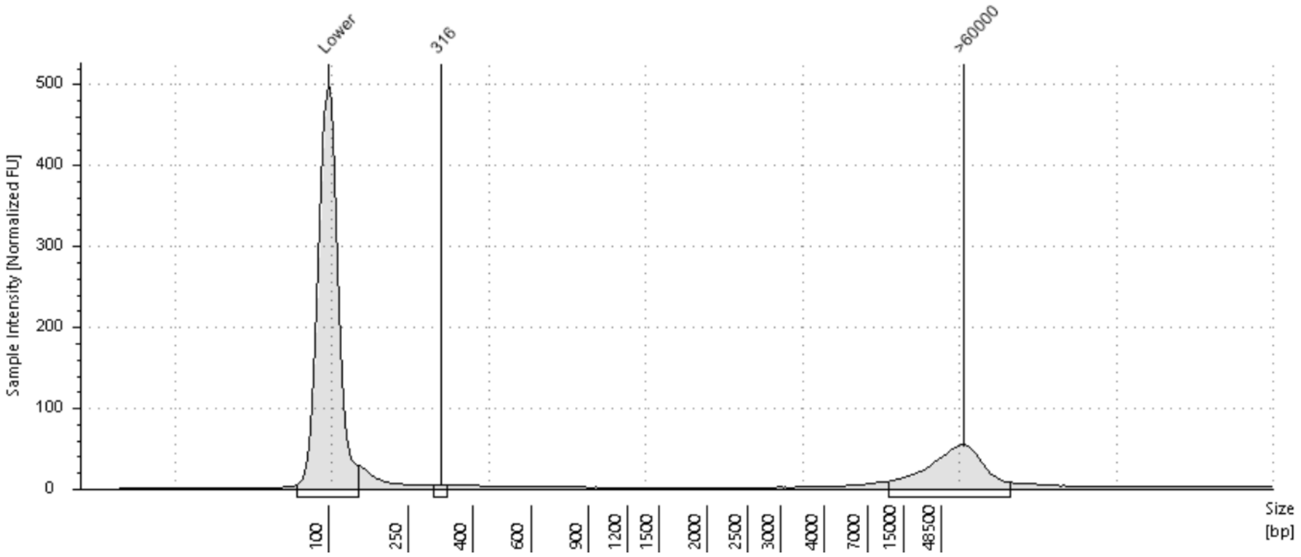


##### Sample Table

| Well | DIN | Conc. [ng/µl] | Sample Description | Alert | Observations |
| --- | --- | --- | --- | --- | --- |
| B2 | 9.6 | 5.57 | p1211 | ⚠ | Caution! Expired ScreenTape device; Sample concentration outside recommended range |

##### Peak Table

| Size [bp] | Calibrated Conc. [ng/µl] | Assigned Conc. [ng/µl] | % Integrated Area | From [bp] | To [bp] | Peak Comment | Observations |
| --- | --- | --- | --- | --- | --- | --- | --- |
| 100 | 8.50 | 8.50 | - | 70 | 141 | | Lower Marker |
| 316 | 0.0500 | - | 0.75 | 302 | 332 | | |
| >60000 | 2.54 | - | 38.39 | 10941 | >60000 | | |
| - | - | - | - | - | - | | Sample Well |

### Filename: 2026-05-11 - 10.29.54 - fixed ladder 260908 BWT.gDNA

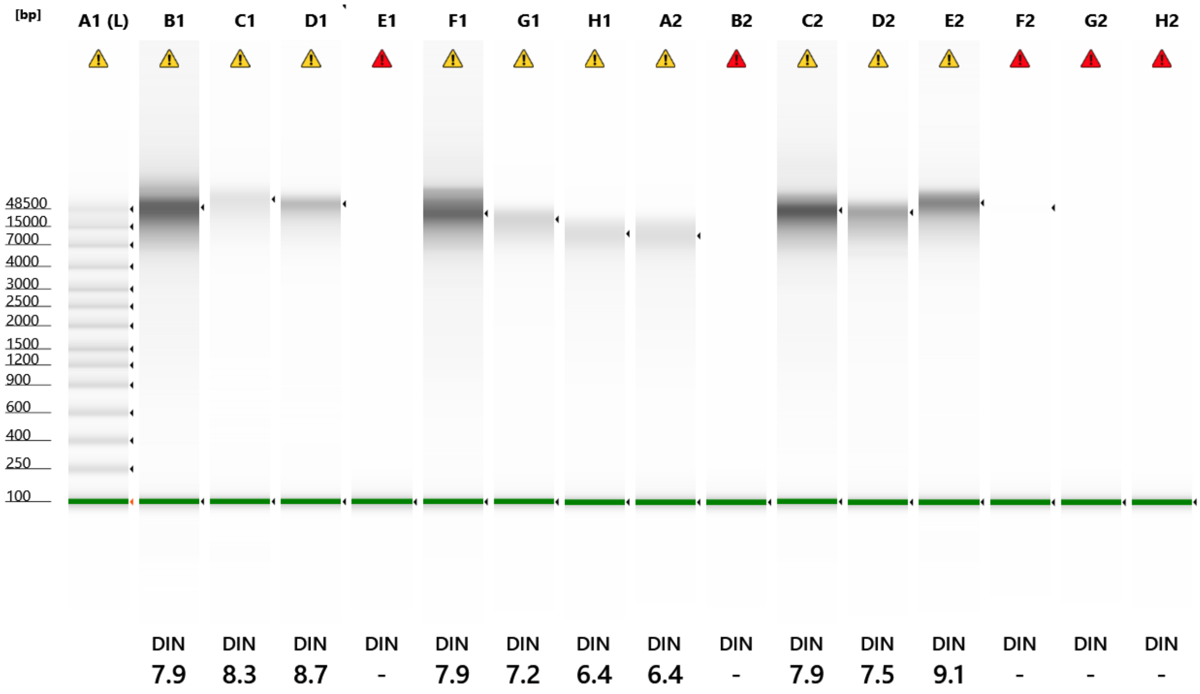


Default image (Contrast 100%)

#### A1: Ladder

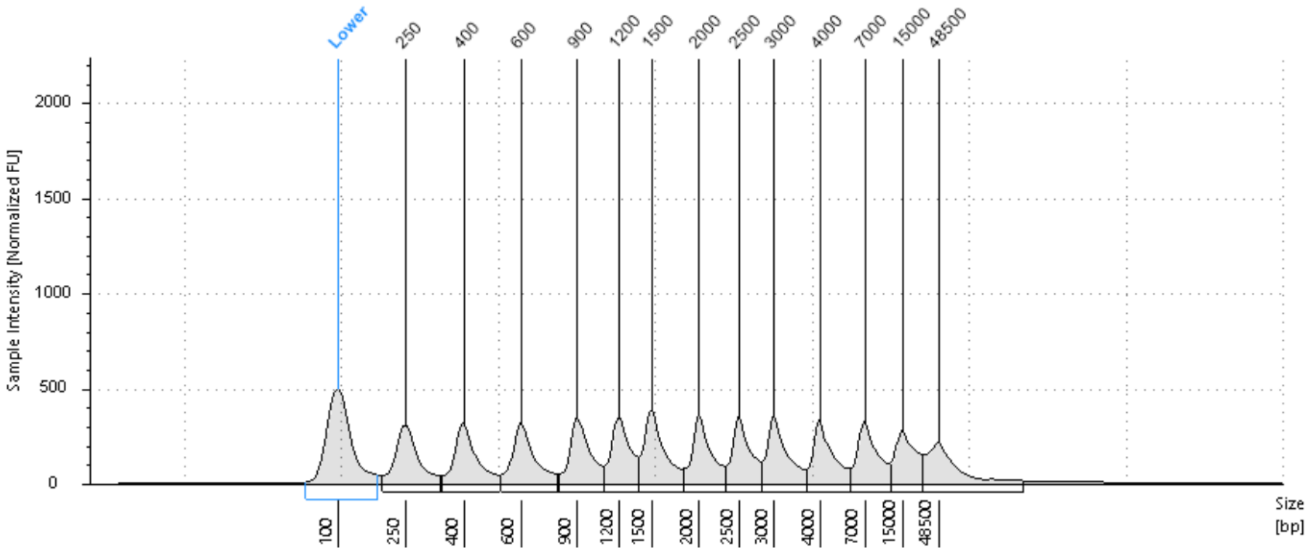


##### Sample Table

| Well | DIN | Conc. [ng/µl] | Sample Description | Alert | Observations |
| --- | --- | --- | --- | --- | --- |
| A1 | - | 61.1 | Ladder | ⚠ | Caution! Expired ScreenTape device; Ladder; Sizing Changed |

##### Peak Table

| Size [bp] | Calibrated Conc. [ng/µl] | Assigned Conc. [ng/µl] | % Integrated Area | From [bp] | To [bp] | Peak Comment | Observations |
| --- | --- | --- | --- | --- | --- | --- | --- |
| 100 | 8.50 | 8.50 | - | 64 | 168 | | Lower Marker |
| 250 | 4.77 | - | 7.80 | 181 | 330 | | |
| 400 | 4.87 | - | 7.97 | 334 | 516 | | |
| 600 | 4.95 | - | 8.10 | 521 | 781 | | |
| 900 | 4.79 | - | 7.84 | 789 | 1084 | | |
| 1200 | 4.52 | - | 7.39 | 1084 | 1372 | | |
| 1500 | 5.44 | - | 8.91 | 1372 | 1817 | | |
| 2000 | 4.79 | - | 7.84 | 1817 | 2321 | | |
| 2500 | 4.46 | - | 7.30 | 2321 | 2804 | | |
| 3000 | 5.02 | - | 8.21 | 2804 | 3654 | | |
| 4000 | 4.49 | - | 7.35 | 3654 | 5777 | | |
| 7000 | 4.50 | - | 7.37 | 5777 | 11830 | | |
| 15000 | 4.03 | - | 6.59 | 11830 | 22870 | | |
| 48500 | 4.48 | - | 7.33 | 22870 | 127088 | | |

## B1: p342

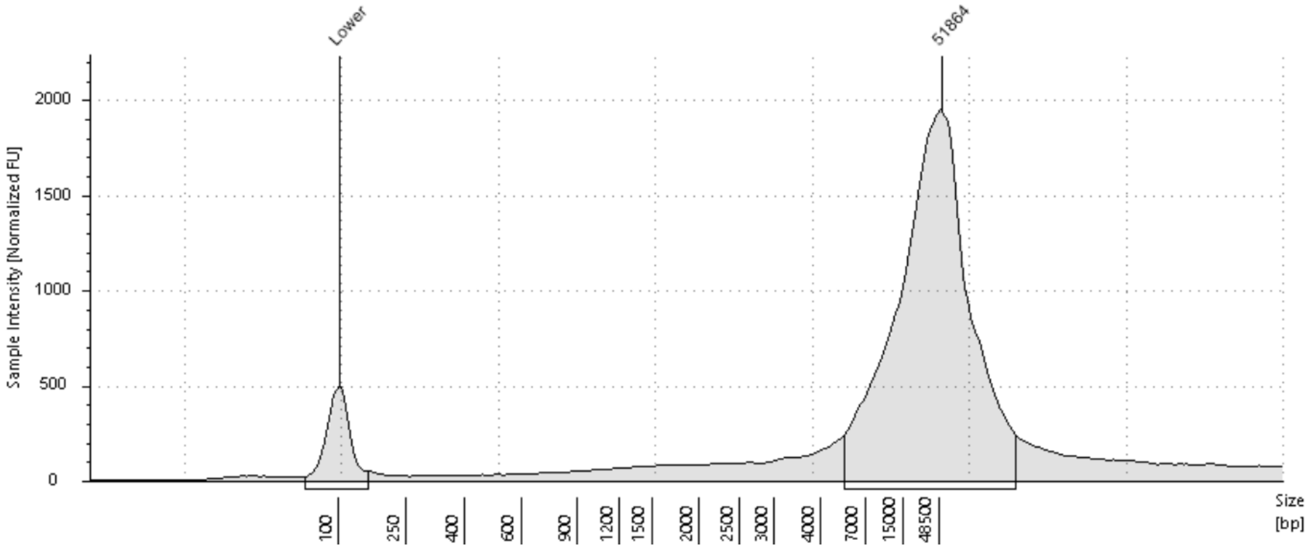


##### Sample Table

| Well | DIN | Conc. [ng/µl] | Sample Description | Alert | Observations |
|---|---|---|---|---|---|
| B1 | 7.9 | 154 | p342 | ⚠ | Caution! Expired ScreenTape device; Sample concentration outside recommended range; DIN Edited (Ladder sizing changed) |

##### Peak Table

| Size [bp] | Calibrated Conc. [ng/µl] | Assigned Conc. [ng/µl] | % Integrated Area | From [bp] | To [bp] | Peak Comment | Observations |
|---|---|---|---|---|---|---|---|
| 100 | 8.50 | 8.50 | - | 62 | 149 | | Lower Marker |
| 51864 | 105 | - | 51.22 | 5400 | >60000 | | |
| - | - | - | - | - | - | | Sample Well |

# C1: p329

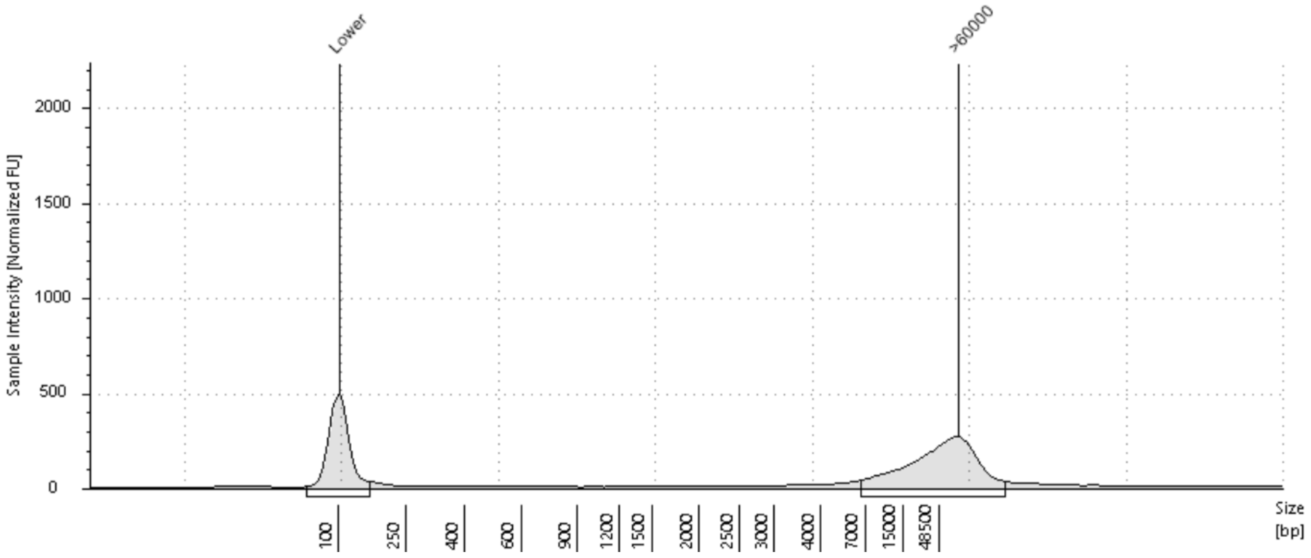



#### Sample Table

| Well | DIN | Conc. [ng/µl] | Sample Description | Alert | Observations |
| --- | --- | --- | --- | --- | --- |
| C1 | 8.3 | 37.2 | p329 | ⚠ | Caution! Expired ScreenTape device; DIN Edited (Ladder sizing changed) |

#### Peak Table

| Size [bp] | Calibrated Conc. [ng/µl] | Assigned Conc. [ng/µl] | % Integrated Area | From [bp] | To [bp] | Peak Comment | Observations |
| --- | --- | --- | --- | --- | --- | --- | --- |
| 100 | 8.50 | 8.50 | - | 64 | 152 | | Lower Marker |
| >60000 | 14.6 | - | 22.81 | 6555 | >60000 | | |
| >60000 | 10.5 | - | 16.36 | >60000 | >60000 | | |
| - | - | - | - | - | - | | Sample Well |

# D1: p335

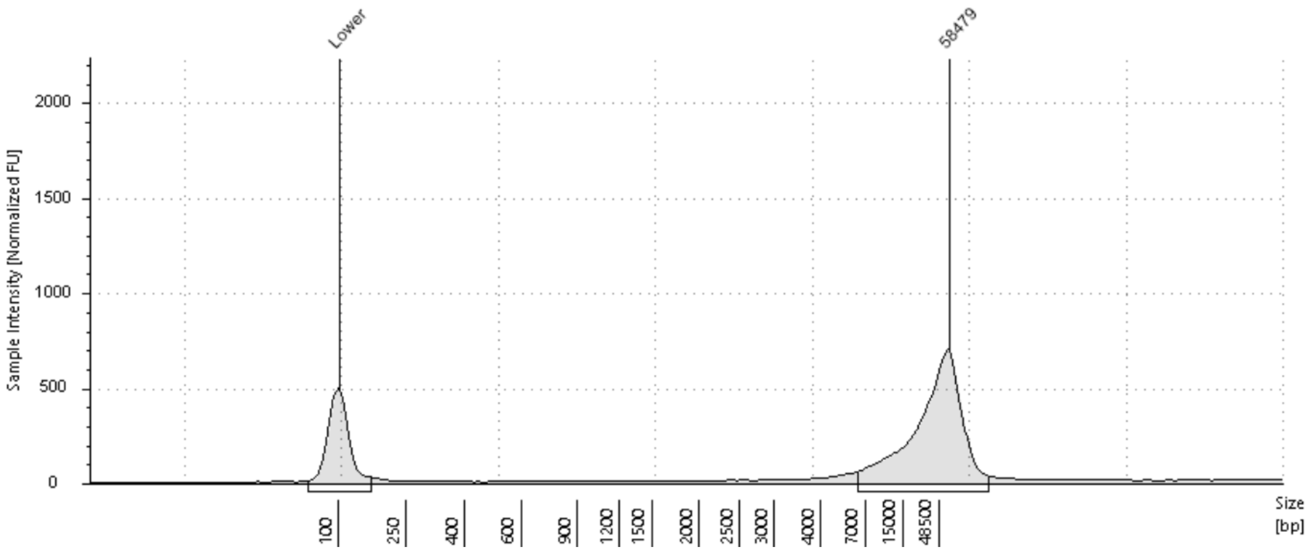


#### Sample Table

| Well | DIN | Conc. [ng/µl] | Sample Description | Alert | Observations |
| --- | --- | --- | --- | --- | --- |
| D1 | 8.7 | 36.7 | p335 | ⚠ | Caution! Expired ScreenTape device; DIN Edited (Ladder sizing changed) |

#### Peak Table

| Size [bp] | Calibrated Conc. [ng/µl] | Assigned Conc. [ng/µl] | % Integrated Area | From [bp] | To [bp] | Peak Comment | Observations |
| --- | --- | --- | --- | --- | --- | --- | --- |
| 100 | 8.50 | 8.50 | - | 65 | 154 | | Lower Marker |
| 58479 | 25.3 | - | 34.10 | 6439 | >60000 | | |
| >60000 | 0.638 | - | 0.86 | >60000 | >60000 | | |
| - | - | - | - | - | - | | Sample Well |


© Agilent Technologies, Inc. 2023

# D2: p301

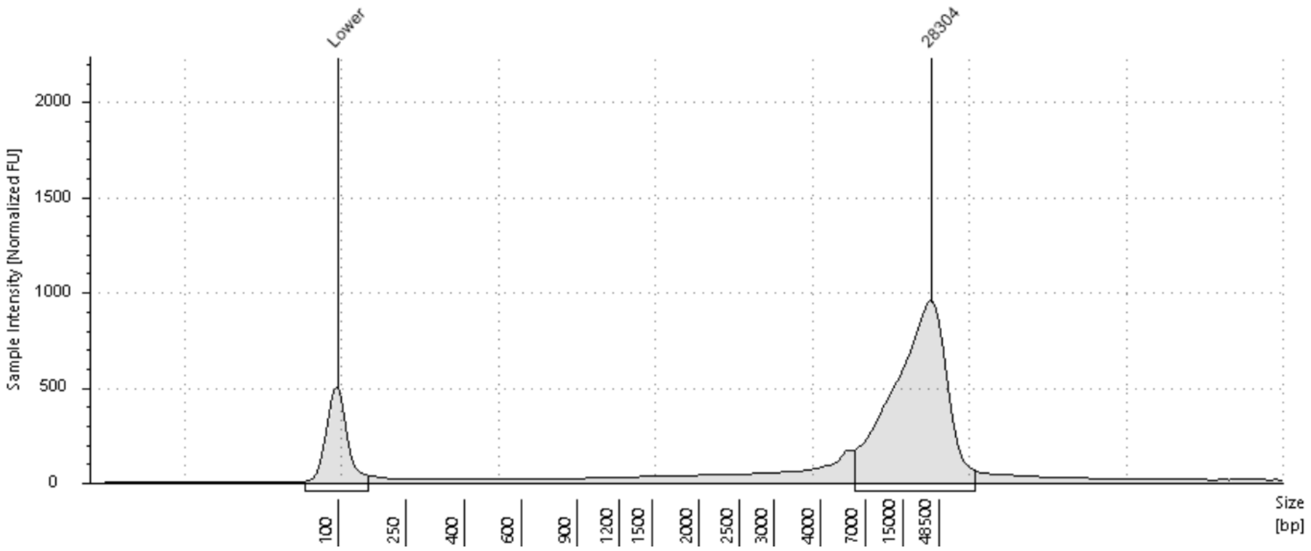


#### Sample Table

| Well | DIN | Conc. [ng/µl] | Sample Description | Alert | Observations |
|---|---|---|---|---|---|
| D2 | 7.5 | 63.9 | p301 | ⚠ | Caution! Expired ScreenTape device; DIN Edited (Ladder sizing changed) |

#### Peak Table

| Size [bp] | Calibrated Conc. [ng/µl] | Assigned Conc. [ng/µl] | % Integrated Area | From [bp] | To [bp] | Peak Comment | Observations |
|---|---|---|---|---|---|---|---|
| 100 | 8.50 | 8.50 | - | 64 | 152 | | Lower Marker |
| 28304 | 42.0 | - | 74.52 | 6125 | >60000 | | |
| - | - | - | - | - | - | | Sample Well |

## E2: p302

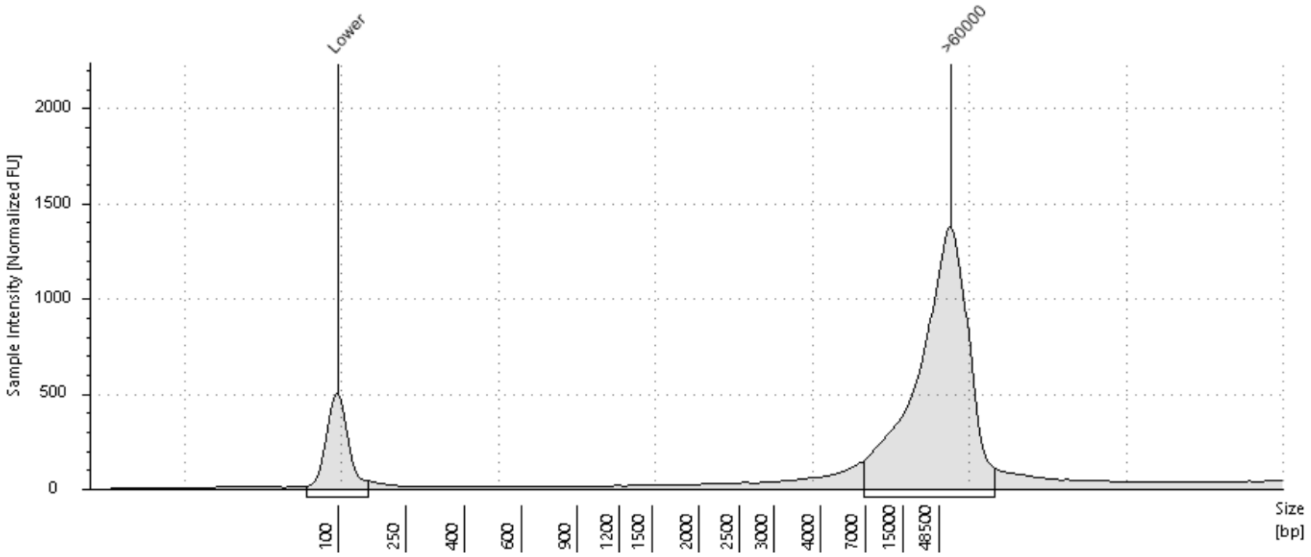


##### Sample Table

| Well | DIN | Conc. [ng/µl] | Sample Description | Alert | Observations |
| --- | --- | --- | --- | --- | --- |
| E2 | 9.1 | 104 | p302 | 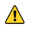 | Caution! Expired ScreenTape device; Sample concentration outside recommended range; DIN Edited (Ladder sizing changed) |

##### Peak Table

| Size [bp] | Calibrated Conc. [ng/µl] | Assigned Conc. [ng/µl] | % Integrated Area | From [bp] | To [bp] | Peak Comment | Observations |
| --- | --- | --- | --- | --- | --- | --- | --- |
| 100 | 8.50 | 8.50 | - | 65 | 152 | | Lower Marker |
| >60000 | 55.8 | - | 33.36 | 6872 | >60000 | | |
| >60000 | 4.12 | - | 2.46 | >60000 | >60000 | | |
| >60000 | 2.05 | - | 1.23 | >60000 | >60000 | | |
| >60000 | 25.2 | - | 15.08 | >60000 | >60000 | | |
| - | - | - | - | - | - | | Sample Well |

## F2: p303

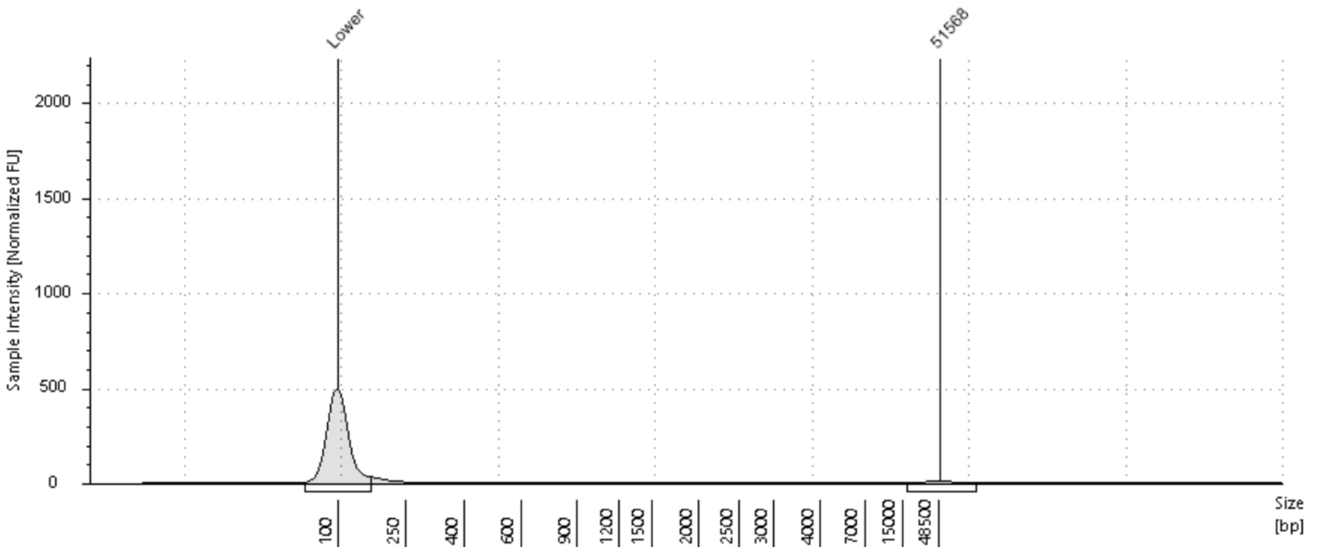


##### Sample Table

| Well | DIN | Conc. [ng/µl] | Sample Description | Alert | Observations |
| --- | --- | --- | --- | --- | --- |
| F2 | - | 1.43 | p303 | 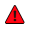 | Caution! Expired ScreenTape device; Sample concentration outside functional range for DIN and the assay; DIN Edited (Ladder sizing changed) |

##### Peak Table

| Size [bp] | Calibrated Conc. [ng/µl] | Assigned Conc. [ng/µl] | % Integrated Area | From [bp] | To [bp] | Peak Comment | Observations |
| --- | --- | --- | --- | --- | --- | --- | --- |
| 100 | 8.50 | 8.50 | - | 64 | 159 | | Lower Marker |
| 51568 | 0.292 | - | 61.17 | 16651 | >60000 | | |
| - | - | - | - | - | - | | Sample Well |

### Calibration

#### Molecular Weight Settings

Fitting type: Genomic DNA Sizing
Alignment type: From lower marker

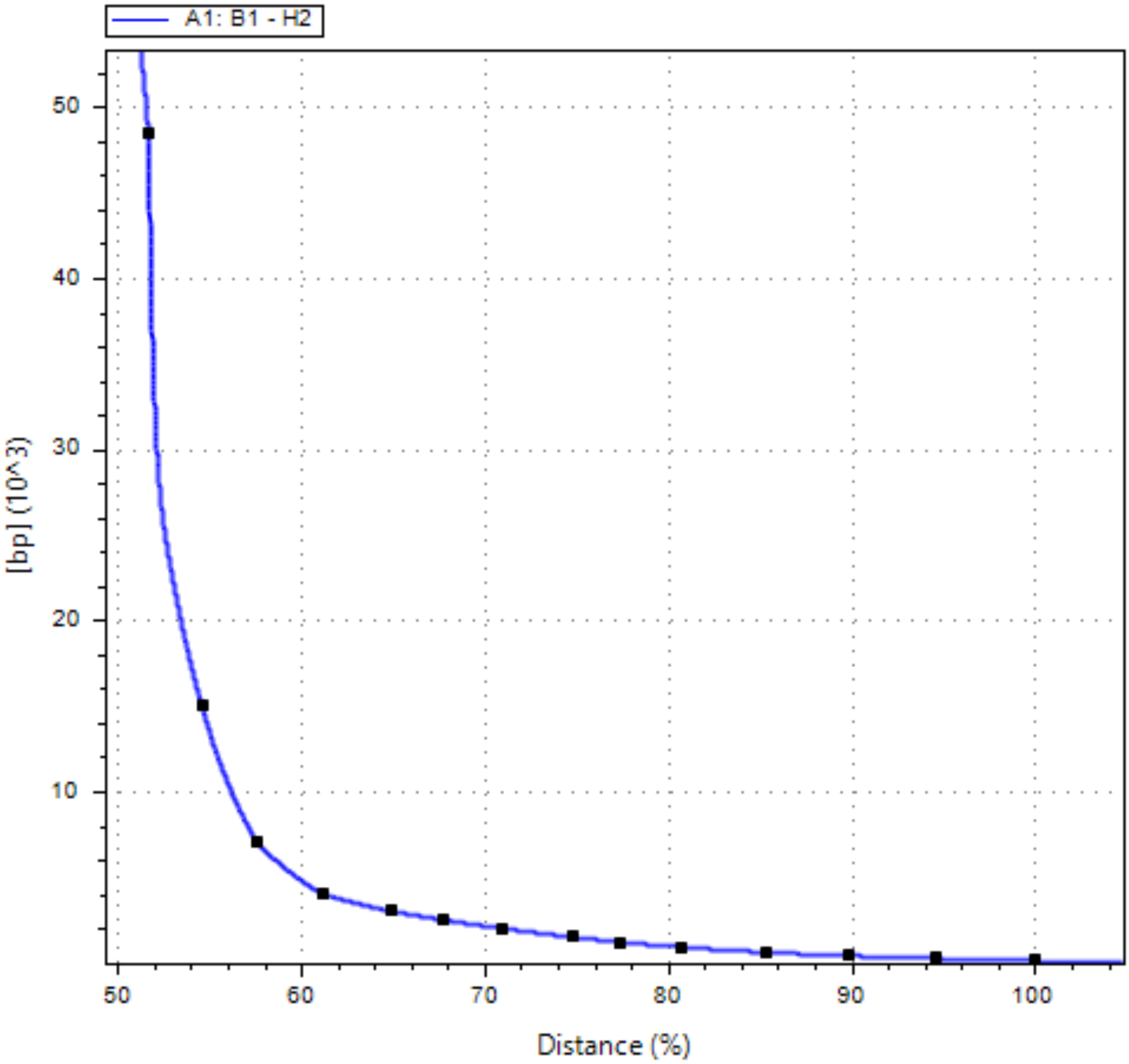

### Filename: 2026-05-11 - 11.55.44.gDNA

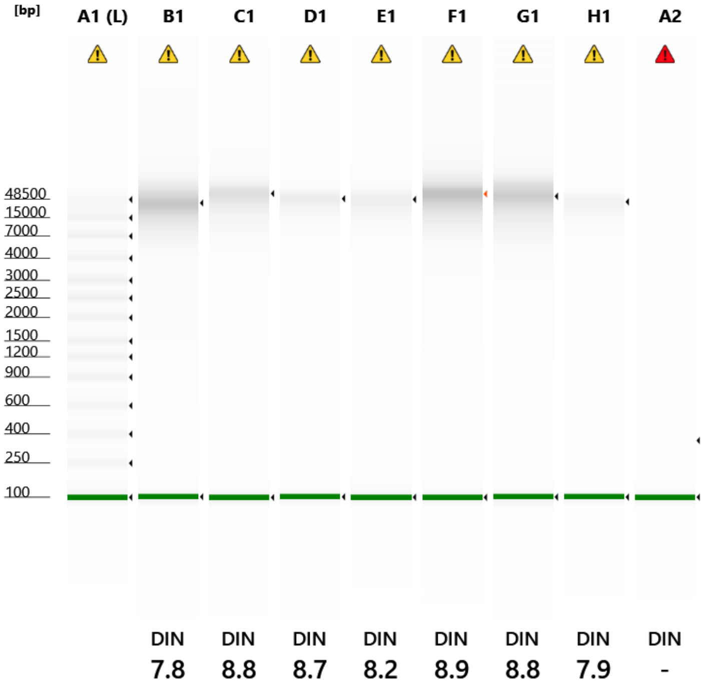


Default image (Contrast 100%)

#### A1: Ladder

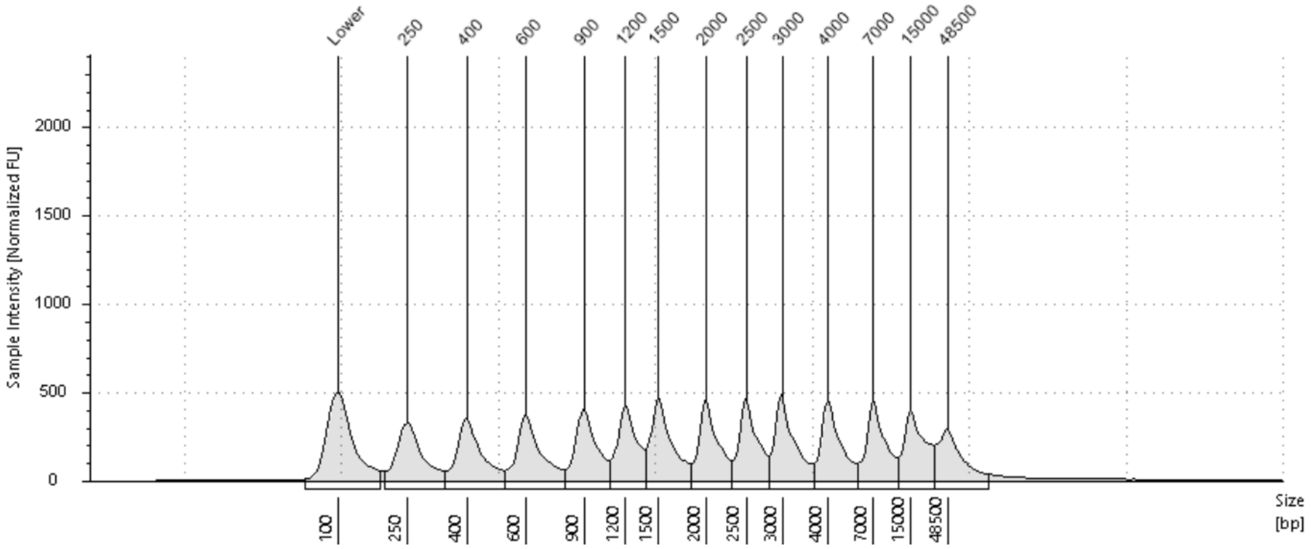


##### Sample Table

| Well | DIN | Conc. [ng/µl] | Sample Description | Alert | Observations |
| --- | --- | --- | --- | --- | --- |
| A1 | - | 72.8 | Ladder | ⚠ | Caution! Expired ScreenTape device; Ladder |

##### Peak Table

| Size [bp] | Calibrated Conc. [ng/µl] | Assigned Conc. [ng/µl] | % Integrated Area | From [bp] | To [bp] | Peak Comment | Observations |
| --- | --- | --- | --- | --- | --- | --- | --- |
| 100 | 8.50 | 8.50 | - | 65 | 175 | | Lower Marker |
| 250 | 5.30 | - | 7.32 | 184 | 336 | | |
| 400 | 5.44 | - | 7.52 | 336 | 519 | | |
| 600 | 5.71 | - | 7.89 | 519 | 786 | | |
| 900 | 5.49 | - | 7.59 | 786 | 1077 | | |
| 1200 | 5.45 | - | 7.53 | 1077 | 1384 | | |
| 1500 | 6.30 | - | 8.71 | 1384 | 1822 | | |
| 2000 | 5.68 | - | 7.85 | 1822 | 2310 | | |
| 2500 | 5.57 | - | 7.70 | 2310 | 2811 | | |
| 3000 | 6.11 | - | 8.44 | 2811 | 3654 | | |
| 4000 | 5.64 | - | 7.79 | 3654 | 5778 | | |
| 7000 | 5.57 | - | 7.70 | 5778 | 11533 | | |
| 15000 | 5.45 | - | 7.52 | 11533 | 24112 | | |
| 48500 | 4.67 | - | 6.46 | 24112 | 84310 | | |

## C1: p330

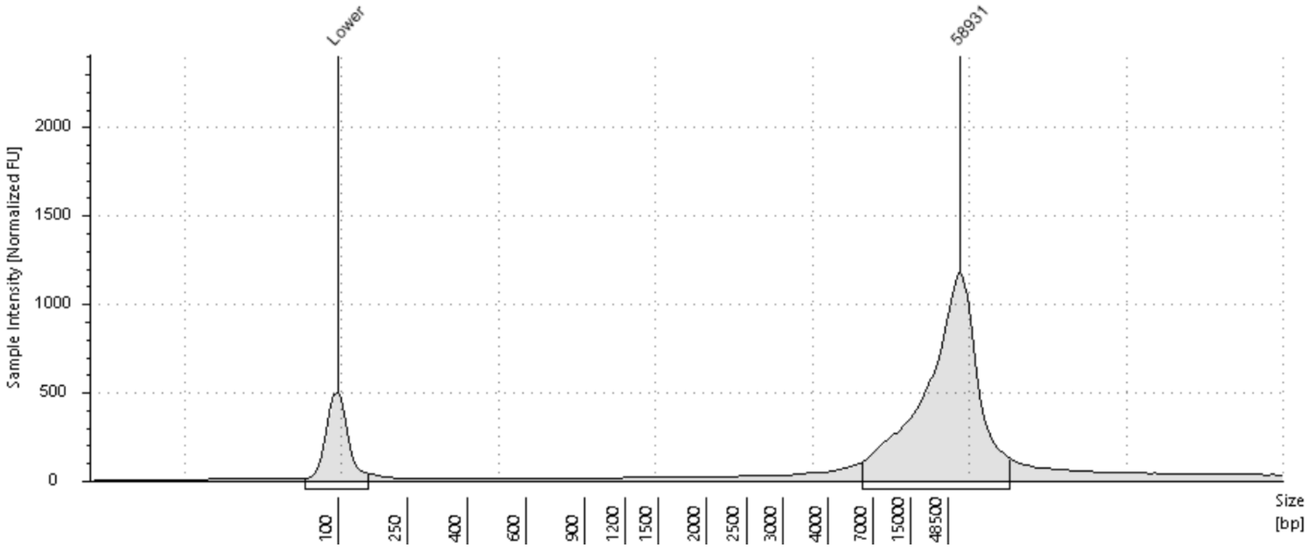


##### Sample Table

| Well | DIN | Conc. [ng/µl] | Sample Description | Alert | Observations |
| --- | --- | --- | --- | --- | --- |
| C1 | 8.8 | 82.1 | p330 | ⚠ | Caution! Expired ScreenTape device |

##### Peak Table

| Size [bp] | Calibrated Conc. [ng/µl] | Assigned Conc. [ng/µl] | % Integrated Area | From [bp] | To [bp] | Peak Comment | Observations |
| --- | --- | --- | --- | --- | --- | --- | --- |
| 100 | 8.50 | 8.50 | - | 66 | 149 | | Lower Marker |
| 58931 | 48.0 | - | 25.61 | 6143 | >60000 | | |
| >60000 | 12.7 | - | 6.80 | >60000 | >60000 | | |
| - | - | - | - | - | - | | Sample Well |

## D1: p336

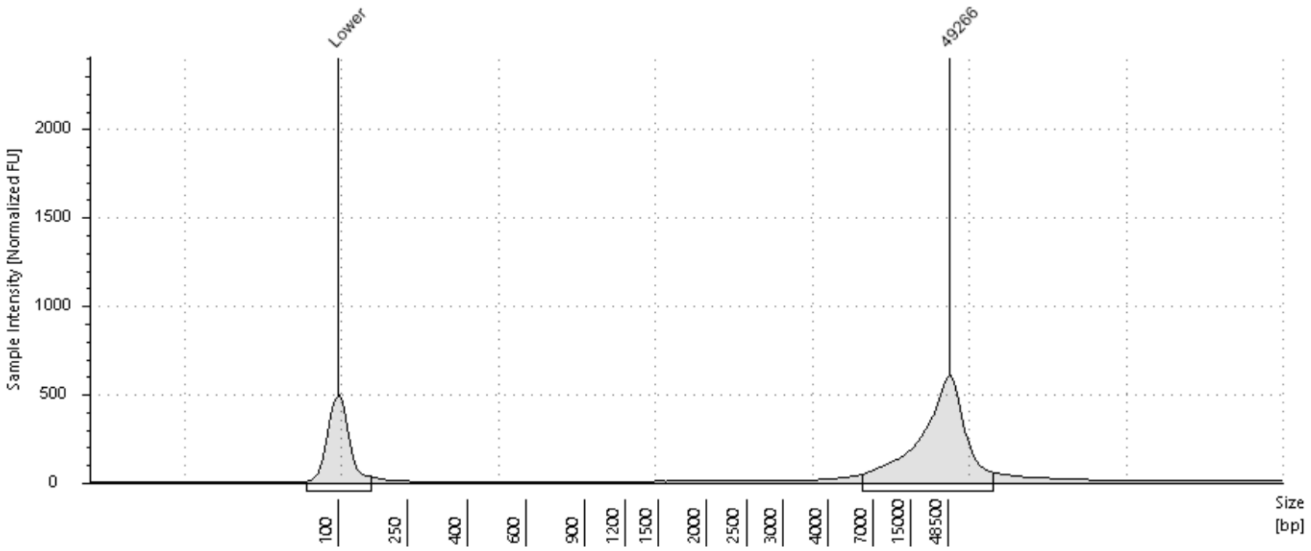


##### Sample Table

| Well | DIN | Conc. [ng/µl] | Sample Description | Alert | Observations |
| --- | --- | --- | --- | --- | --- |
| D1 | 8.7 | 33.1 | p336 | ⚠ | Caution! Expired ScreenTape device |

##### Peak Table

| Size [bp] | Calibrated Conc. [ng/µl] | Assigned Conc. [ng/µl] | % Integrated Area | From [bp] | To [bp] | Peak Comment | Observations |
| --- | --- | --- | --- | --- | --- | --- | --- |
| 100 | 8.50 | 8.50 | - | 65 | 153 | | Lower Marker |
| 49266 | 21.3 | - | 39.02 | 6017 | >60000 | | |
| - | - | - | - | - | - | | Sample Well |

## E1: p343

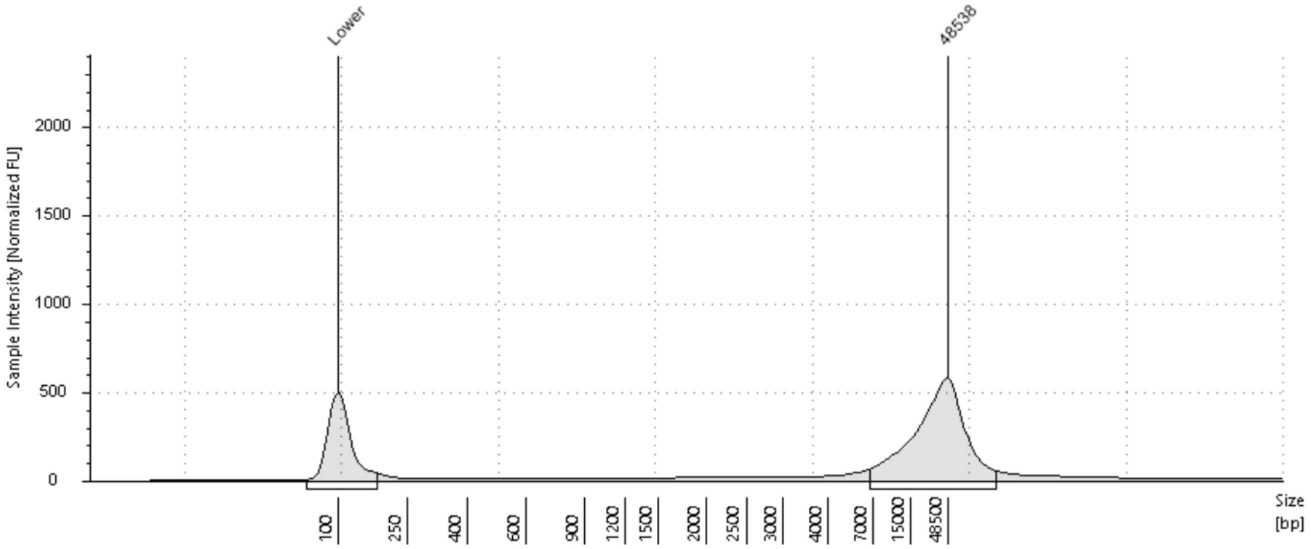


##### Sample Table

| Well | DIN | Conc. [ng/µl] | Sample Description | Alert | Observations |
|---|---|---|---|---|---|
| E1 | 8.2 | 31.0 | p343 | ⚠ | Caution! Expired ScreenTape device |

##### Peak Table

| Size [bp] | Calibrated Conc. [ng/µl] | Assigned Conc. [ng/µl] | % Integrated Area | From [bp] | To [bp] | Peak Comment | Observations |
|---|---|---|---|---|---|---|---|
| 100 | 8.50 | 8.50 | - | 67 | 166 | | Lower Marker |
| 48538 | 21.2 | - | 69.66 | 6703 | >60000 | | |
| - | - | - | - | - | - | | Sample Well |

## F1: p337

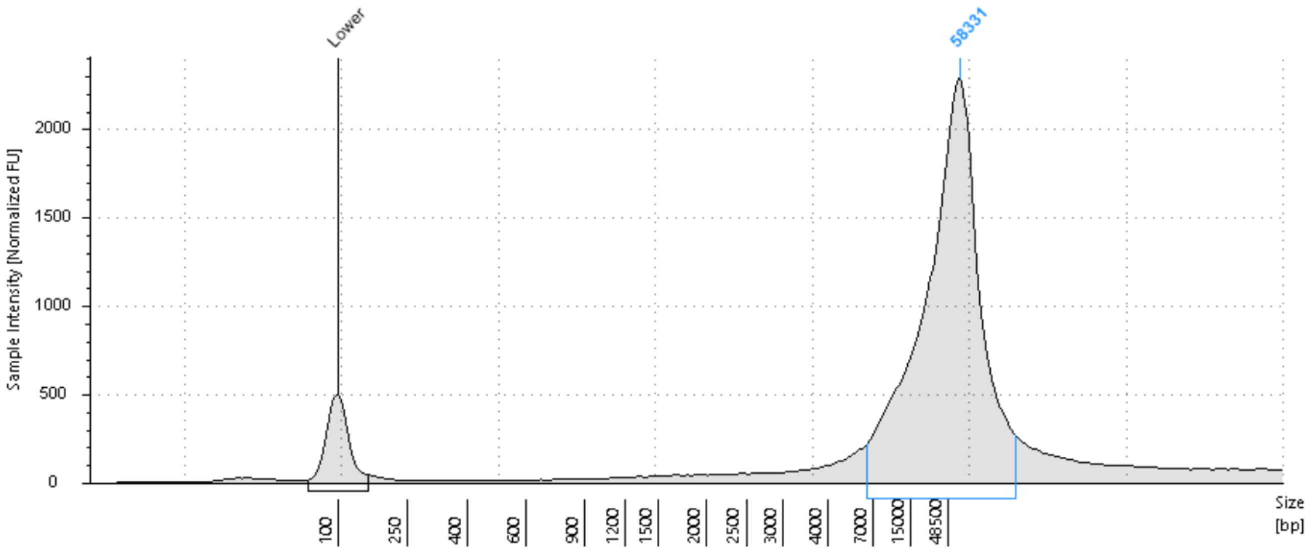


##### Sample Table

| Well | DIN | Conc. [ng/µl] | Sample Description | Alert | Observations |
| --- | --- | --- | --- | --- | --- |
| F1 | 8.9 | 160 | p337 | ⚠ | Caution! Expired ScreenTape device; Sample concentration outside recommended range |

##### Peak Table

| Size [bp] | Calibrated Conc. [ng/µl] | Assigned Conc. [ng/µl] | % Integrated Area | From [bp] | To [bp] | Peak Comment | Observations |
| --- | --- | --- | --- | --- | --- | --- | --- |
| 100 | 8.50 | 8.50 | - | 67 | 149 | | Lower Marker |
| 58331 | 99.8 | - | 35.12 | 6472 | >60000 | | |
| - | - | - | - | - | - | | Sample Well |

## G1: p331

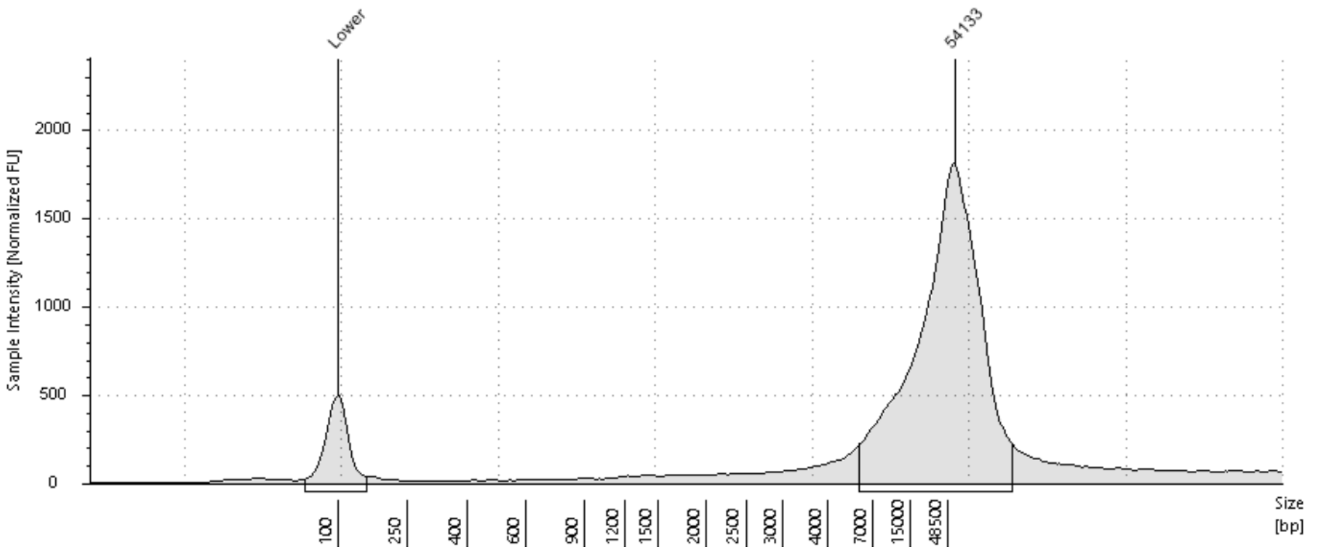


##### Sample Table

| Well | DIN | Conc. [ng/µl] | Sample Description | Alert | Observations |
| --- | --- | --- | --- | --- | --- |
| G1 | 8.8 | 155 | p331 | ⚠ | Caution! Expired ScreenTape device; Sample concentration outside recommended range |

##### Peak Table

| Size [bp] | Calibrated Conc. [ng/µl] | Assigned Conc. [ng/µl] | % Integrated Area | From [bp] | To [bp] | Peak Comment | Observations |
| --- | --- | --- | --- | --- | --- | --- | --- |
| 100 | 8.50 | 8.50 | - | 64 | 145 | | Lower Marker |
| 54133 | 91.5 | - | 20.58 | 5866 | >60000 | | |
| >60000 | 35.0 | - | 7.88 | >60000 | >60000 | | |
| - | - | - | - | - | - | | Sample Well |

# H1: p344

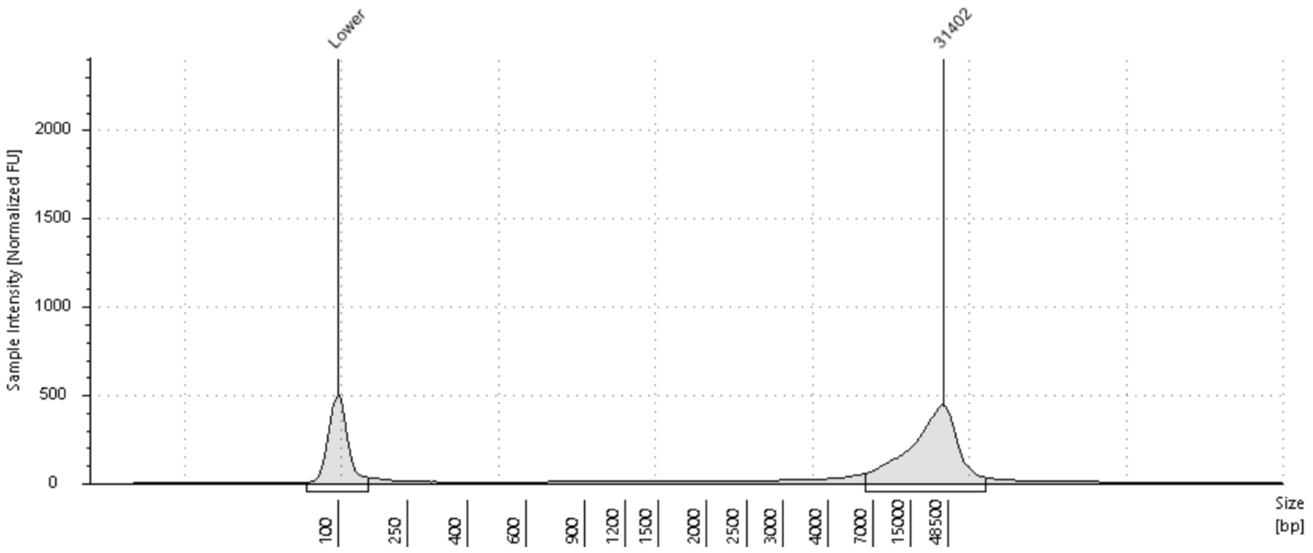


#### Sample Table

| Well | DIN | Conc. [ng/µl] | Sample Description | Alert | Observations |
| --- | --- | --- | --- | --- | --- |
| H1 | 7.9 | 27.5 | p344 | ⚠ | Caution! Expired ScreenTape device |

#### Peak Table

| Size [bp] | Calibrated Conc. [ng/µl] | Assigned Conc. [ng/µl] | % Integrated Area | From [bp] | To [bp] | Peak Comment | Observations |
| --- | --- | --- | --- | --- | --- | --- | --- |
| 100 | 8.50 | 8.50 | - | 66 | 148 | | Lower Marker |
| 31402 | 18.5 | - | 68.57 | 6344 | >60000 | | |
| - | - | - | - | - | - | | Sample Well |

### Filename: 2026-05-21 - 10.51.17.gDNA

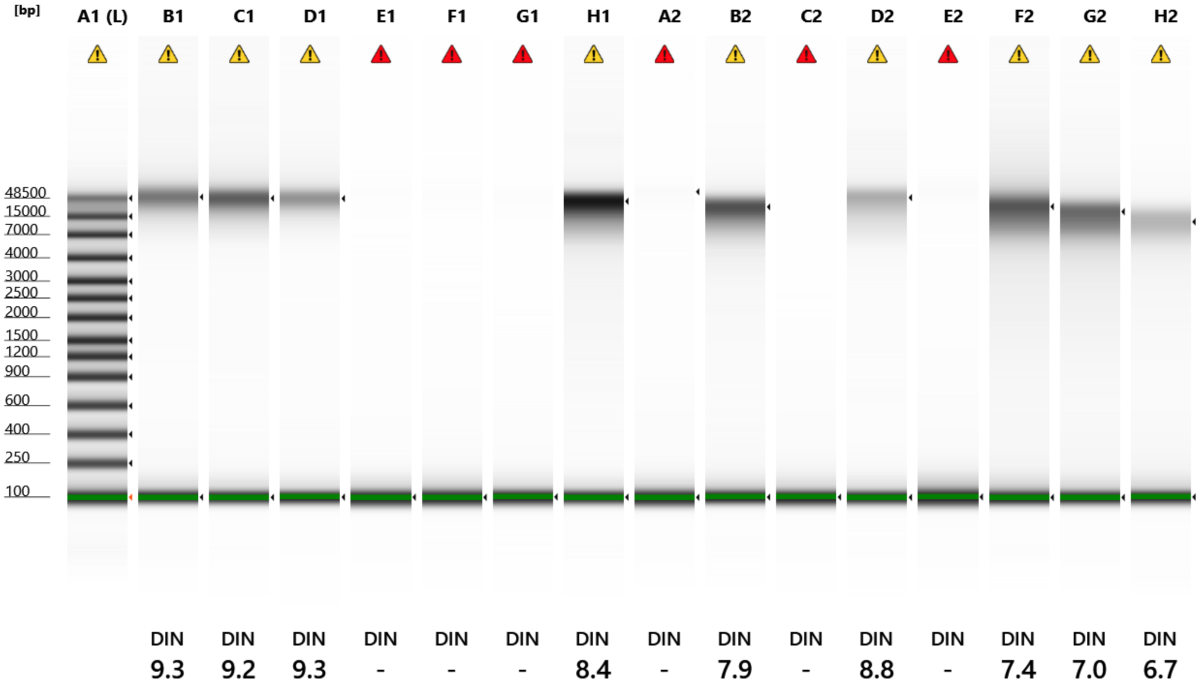


Default image (Contrast 100%)

### A1: Ladder

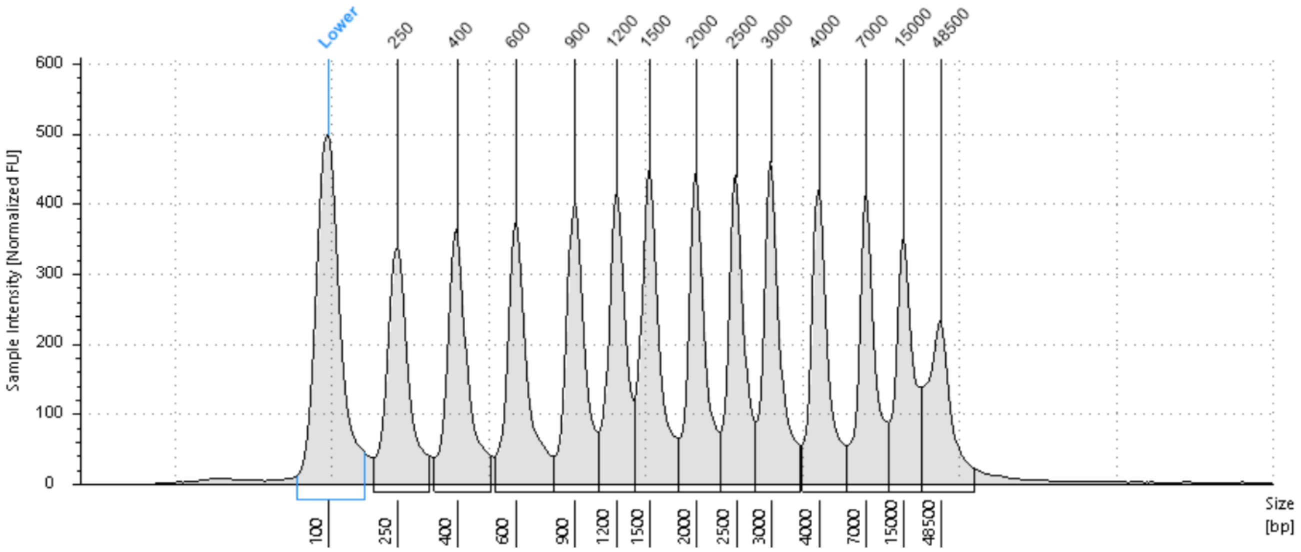



#### Sample Table

| Well | DIN | Conc. [ng/µl] | Sample Description | Alert | Observations |
| --- | --- | --- | --- | --- | --- |
| A1 | - | 65.9 | Ladder | ⚠ | Caution! Expired ScreenTape device; Ladder |

#### Peak Table

| Size [bp] | Calibrated Conc. [ng/µl] | Assigned Conc. [ng/µl] | % Integrated Area | From [bp] | To [bp] | Peak Comment | Observations |
| --- | --- | --- | --- | --- | --- | --- | --- |
| 100 | 8.50 | 8.50 | - | 65 | 161 | | Lower Marker |
| 250 | 5.00 | - | 7.61 | 181 | 319 | | |
| 400 | 5.20 | - | 7.91 | 333 | 506 | | |
| 600 | 5.38 | - | 8.18 | 519 | 775 | | |
| 900 | 5.30 | - | 8.07 | 775 | 1068 | | |
| 1200 | 5.17 | - | 7.86 | 1068 | 1353 | | |
| 1500 | 5.88 | - | 8.95 | 1353 | 1788 | | |
| 2000 | 5.39 | - | 8.21 | 1788 | 2293 | | |
| 2500 | 4.97 | - | 7.57 | 2293 | 2766 | | |
| 3000 | 5.49 | - | 8.35 | 2766 | 3587 | | |
| 4000 | 4.88 | - | 7.44 | 3615 | 5579 | | |
| 7000 | 4.79 | - | 7.30 | 5579 | 10943 | | |
| 15000 | 4.37 | - | 6.66 | 10943 | 21673 | | |
| 48500 | 3.86 | - | 5.88 | 21673 | 77379 | | |

## B1: P1131

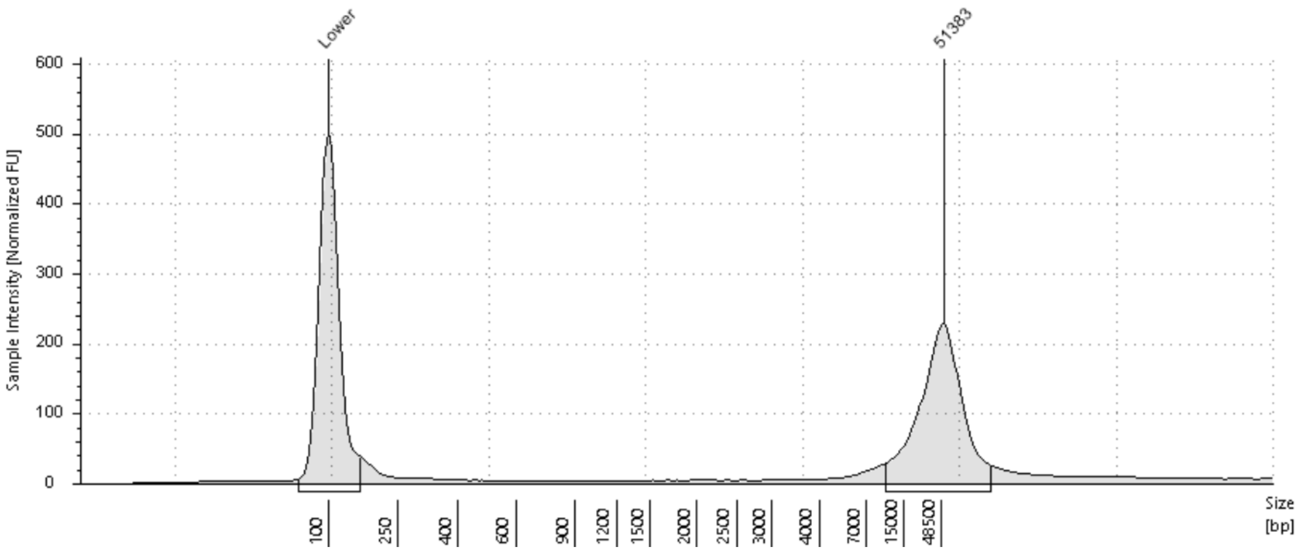


##### Sample Table

| Well | DIN | Conc. [ng/µl] | Sample Description | Alert | Observations |
|---|---|---|---|---|---|
| B1 | 9.3 | 14.9 | P1131 | ⚠ | Caution! Expired ScreenTape device |

##### Peak Table

| Size [bp] | Calibrated Conc. [ng/µl] | Assigned Conc. [ng/µl] | % Integrated Area | From [bp] | To [bp] | Peak Comment | Observations |
|---|---|---|---|---|---|---|---|
| 100 | 8.50 | 8.50 | - | 68 | 153 | | Lower Marker |
| 51383 | 8.06 | - | 42.02 | 10506 | >60000 | | |
| - | - | - | - | - | - | | Sample Well |

# C1: P1132

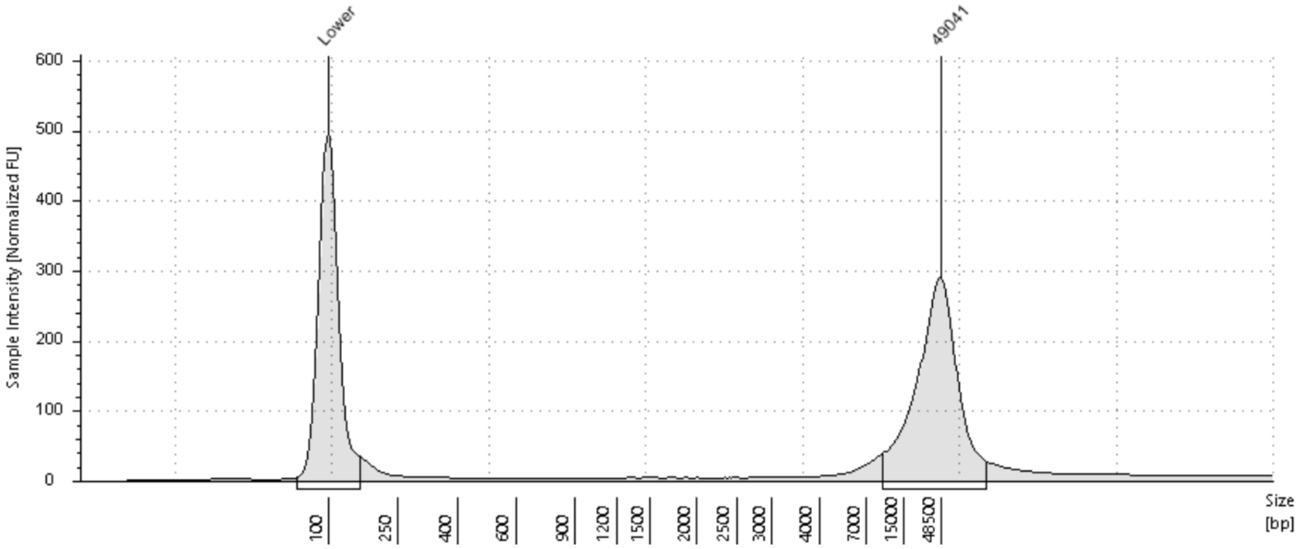


#### Sample Table

| Well | DIN | Conc. [ng/µl] | Sample Description | Alert | Observations |
|---|---|---|---|---|---|
| C1 | 9.2 | 15.8 | P1132 | ⚠ | Caution! Expired ScreenTape device |

#### Peak Table

| Size [bp] | Calibrated Conc. [ng/µl] | Assigned Conc. [ng/µl] | % Integrated Area | From [bp] | To [bp] | Peak Comment | Observations |
|---|---|---|---|---|---|---|---|
| 100 | 8.50 | 8.50 | - | 66 | 151 | | Lower Marker |
| 49041 | 10.3 | - | 59.77 | 9912 | >60000 | | |
| - | - | - | - | - | - | | Sample Well |

# D1: p1133

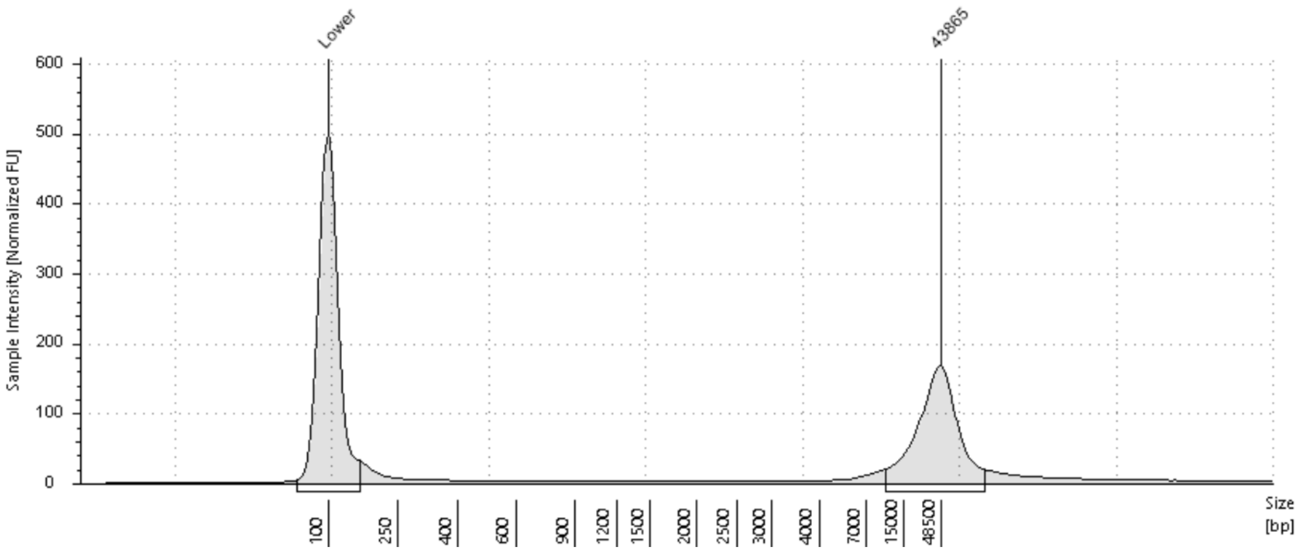



#### Sample Table

| Well | DIN | Conc. [ng/µl] | Sample Description | Alert | Observations |
| --- | --- | --- | --- | --- | --- |
| D1 | 9.3 | 10.1 | p1133 | ⚠ | Caution! Expired ScreenTape device |

#### Peak Table

| Size [bp] | Calibrated Conc. [ng/µl] | Assigned Conc. [ng/µl] | % Integrated Area | From [bp] | To [bp] | Peak Comment | Observations |
| --- | --- | --- | --- | --- | --- | --- | --- |
| 100 | 8.50 | 8.50 | - | 66 | 152 | | Lower Marker |
| 43865 | 5.74 | - | 51.21 | 10222 | >60000 | | |
| >60000 | 0.704 | - | 6.29 | >60000 | >60000 | | |
| - | - | - | - | - | - | | Sample Well |

# H1: p454

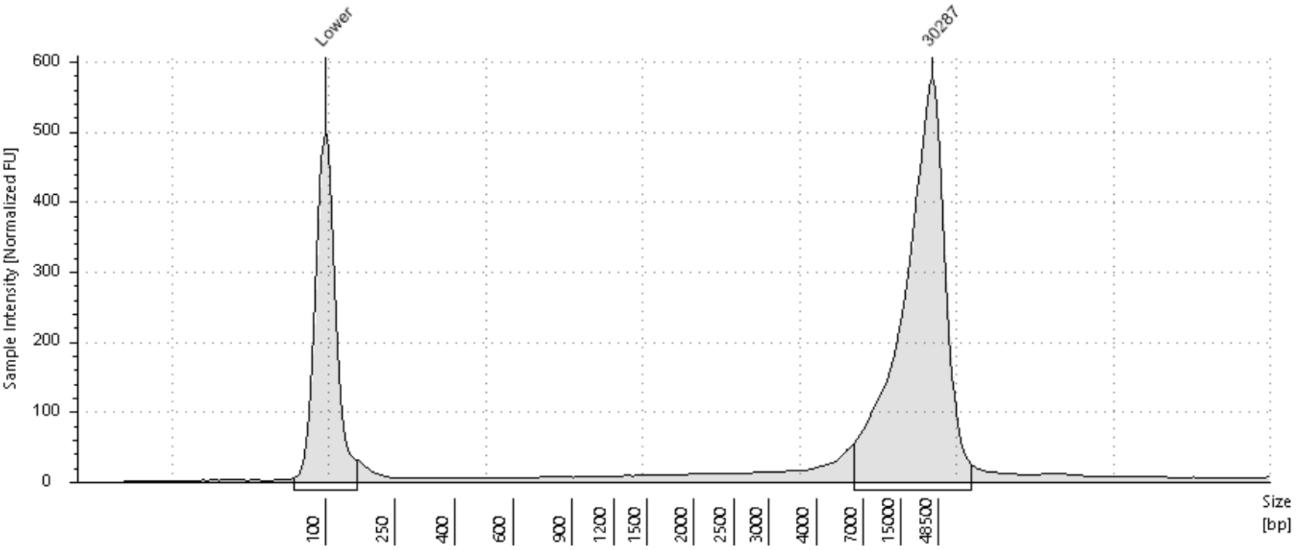


#### Sample Table

| Well | DIN | Conc. [ng/µl] | Sample Description | Alert | Observations |
| --- | --- | --- | --- | --- | --- |
| H1 | 8.4 | 27.3 | p454 | 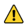 | Caution! Expired ScreenTape device |

#### Peak Table

| Size [bp] | Calibrated Conc. [ng/µl] | Assigned Conc. [ng/µl] | % Integrated Area | From [bp] | To [bp] | Peak Comment | Observations |
| --- | --- | --- | --- | --- | --- | --- | --- |
| 100 | 8.50 | 8.50 | - | 66 | 151 | | Lower Marker |
| 30287 | 20.4 | - | 80.33 | 6266 | >60000 | | |
| - | - | - | - | - | - | | Sample Well |

# B2: p482

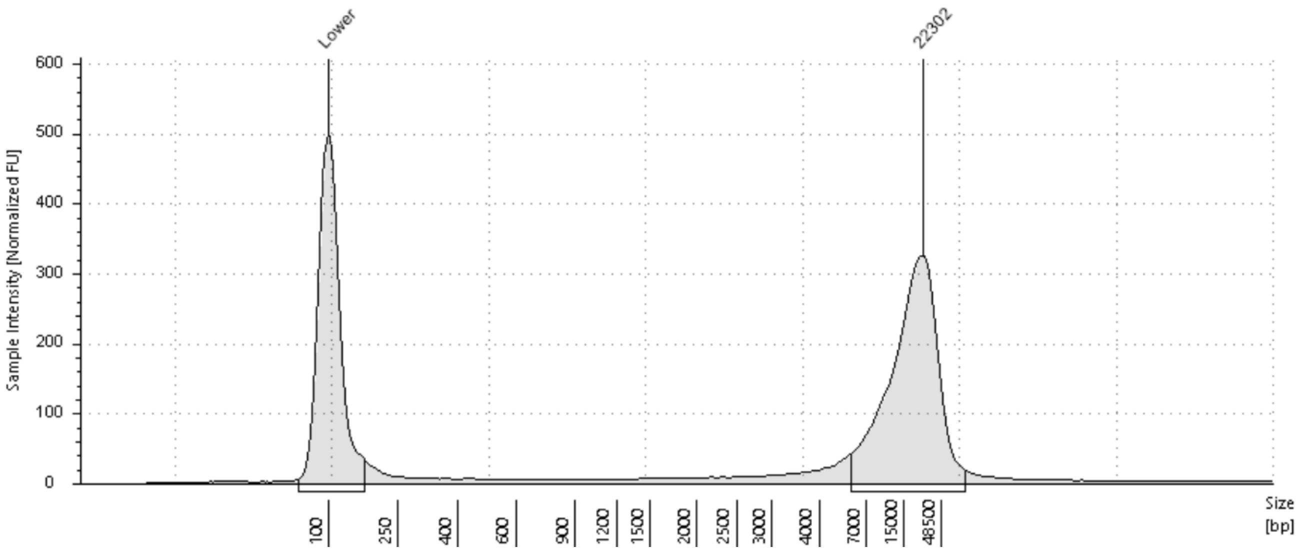


#### Sample Table

| Well | DIN | Conc. [ng/µl] | Sample Description | Alert | Observations |
| --- | --- | --- | --- | --- | --- |
| B2 | 7.9 | 16.4 | p482 | ⚠ | Caution! Expired ScreenTape device |

#### Peak Table

| Size [bp] | Calibrated Conc. [ng/µl] | Assigned Conc. [ng/µl] | % Integrated Area | From [bp] | To [bp] | Peak Comment | Observations |
| --- | --- | --- | --- | --- | --- | --- | --- |
| 100 | 8.50 | 8.50 | - | 67 | 161 | | Lower Marker |
| 22302 | 11.9 | - | 83.48 | 5866 | >60000 | | |
| >60000 | 0.366 | - | 2.56 | >60000 | >60000 | | |
| - | - | - | - | - | - | | Sample Well |

## D2: p507

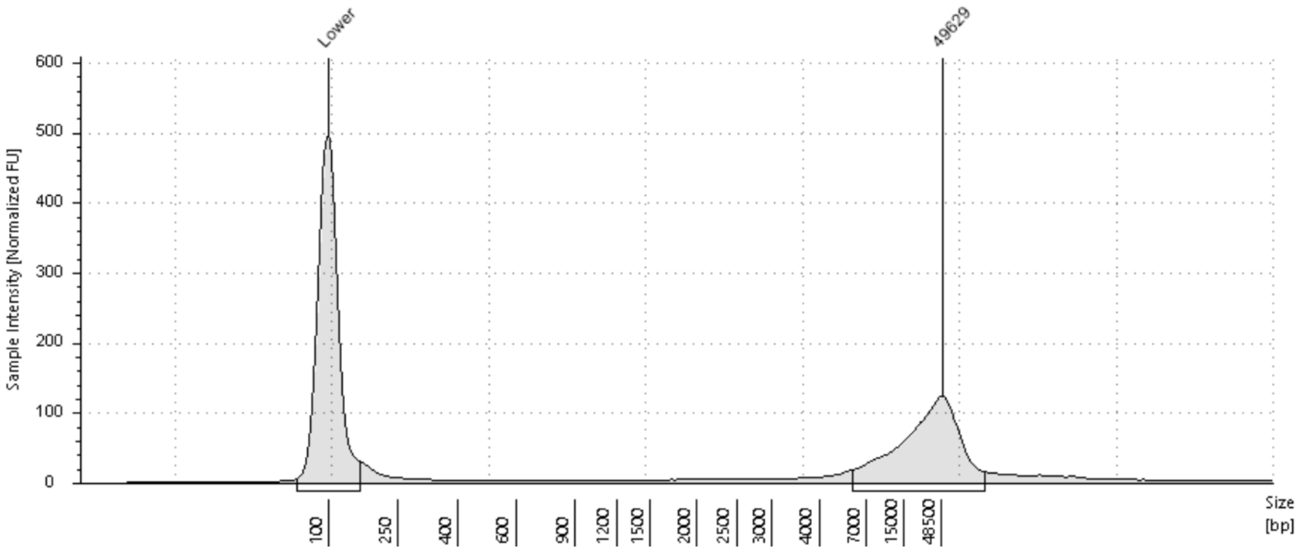


##### Sample Table

| Well | DIN | Conc. [ng/µl] | Sample Description | Alert | Observations |
| --- | --- | --- | --- | --- | --- |
| D2 | 8.8 | 9.73 | p507 | ⚠ | Caution! Expired ScreenTape device; Sample concentration outside recommended range |

##### Peak Table

| Size [bp] | Calibrated Conc. [ng/µl] | Assigned Conc. [ng/µl] | % Integrated Area | From [bp] | To [bp] | Peak Comment | Observations |
| --- | --- | --- | --- | --- | --- | --- | --- |
| 100 | 8.50 | 8.50 | - | 66 | 151 | | Lower Marker |
| 49629 | 5.82 | - | 64.96 | 5989 | >60000 | | |
| - | - | - | - | - | - | | Sample Well |

# F2: p301

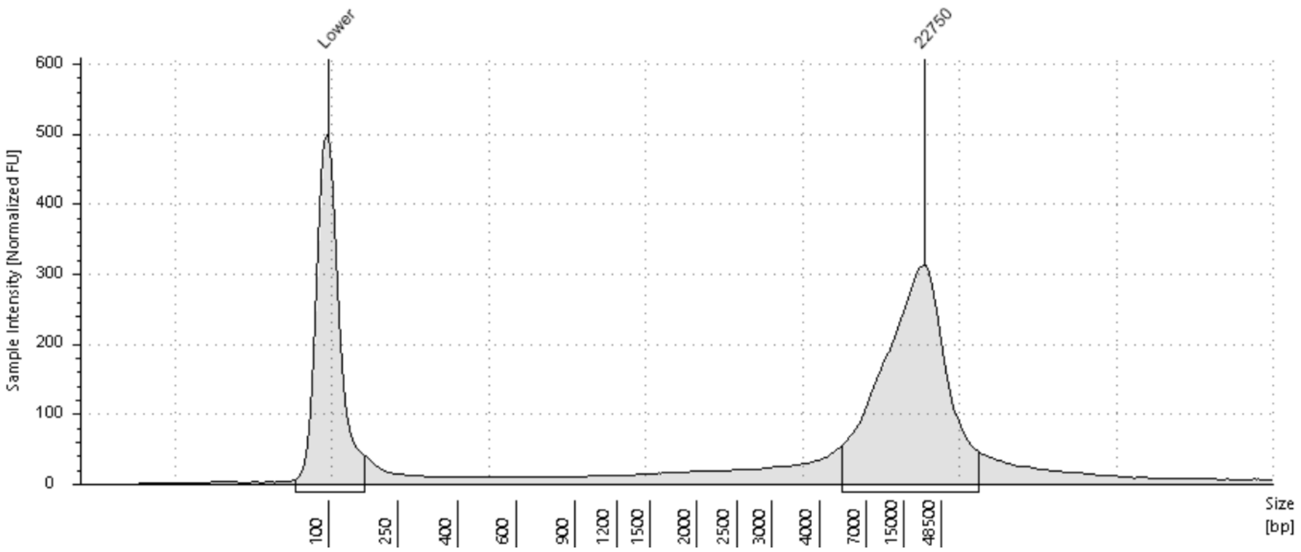


#### Sample Table

| Well | DIN | Conc. [ng/µl] | Sample Description | Alert | Observations |
| --- | --- | --- | --- | --- | --- |
| F2 | 7.4 | 22.6 | p301 | ⚠ | Caution! Expired ScreenTape device |

#### Peak Table

| Size [bp] | Calibrated Conc. [ng/µl] | Assigned Conc. [ng/µl] | % Integrated Area | From [bp] | To [bp] | Peak Comment | Observations |
| --- | --- | --- | --- | --- | --- | --- | --- |
| 100 | 8.50 | 8.50 | - | 65 | 161 | | Lower Marker |
| 22750 | 14.8 | - | 76.03 | 5276 | >60000 | | |
| - | - | - | - | - | - | | Sample Well |

## G2: p302

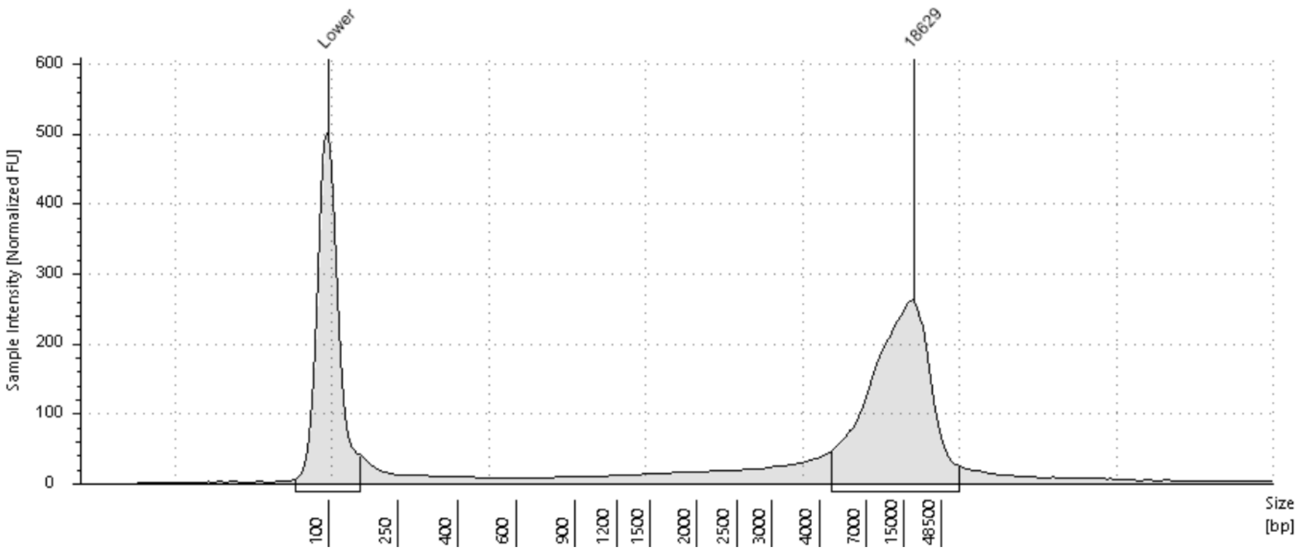


##### Sample Table

| Well | DIN | Conc. [ng/µl] | Sample Description | Alert | Observations |
| --- | --- | --- | --- | --- | --- |
| G2 | 7.0 | 19.9 | p302 | 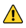 | Caution! Expired ScreenTape device |

##### Peak Table

| Size [bp] | Calibrated Conc. [ng/µl] | Assigned Conc. [ng/µl] | % Integrated Area | From [bp] | To [bp] | Peak Comment | Observations |
| --- | --- | --- | --- | --- | --- | --- | --- |
| 100 | 8.50 | 8.50 | - | 65 | 153 | | Lower Marker |
| 18629 | 12.8 | - | 86.85 | 4699 | >60000 | | |
| - | - | - | - | - | - | | Sample Well |

# H2: p303

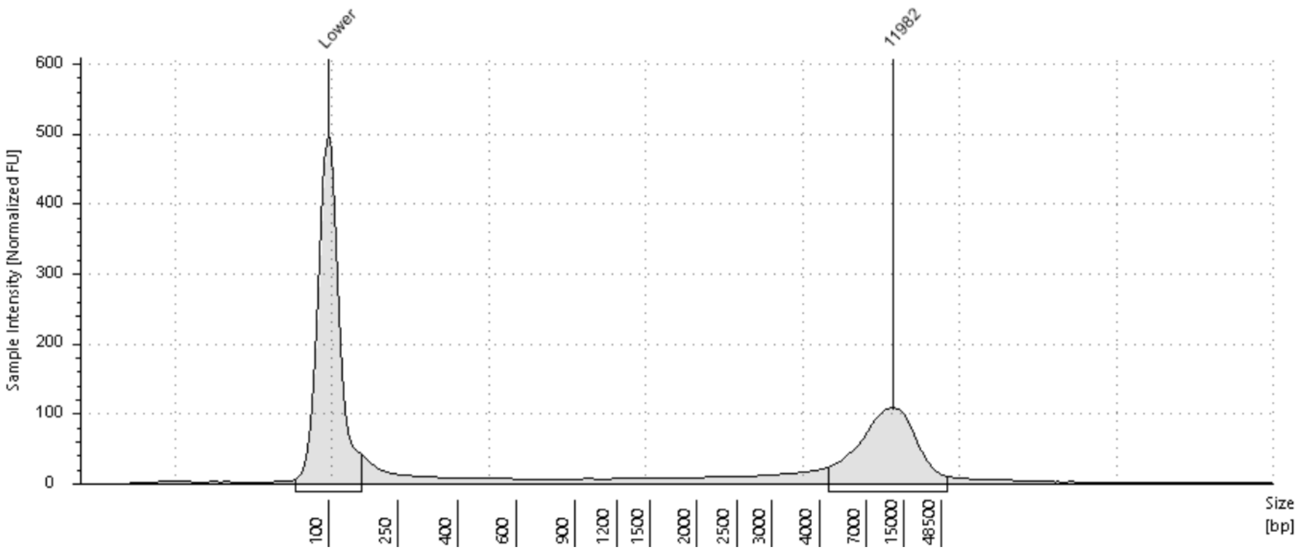


#### Sample Table

| Well | DIN | Conc. [ng/µl] | Sample Description | Alert | Observations |
| --- | --- | --- | --- | --- | --- |
| H2 | 6.7 | 8.89 | p303 | ⚠ | Caution! Expired ScreenTape device; Sample concentration outside recommended range |

#### Peak Table

| Size [bp] | Calibrated Conc. [ng/µl] | Assigned Conc. [ng/µl] | % Integrated Area | From [bp] | To [bp] | Peak Comment | Observations |
| --- | --- | --- | --- | --- | --- | --- | --- |
| 100 | 8.50 | 8.50 | - | 65 | 154 | | Lower Marker |
| 11982 | 5.05 | - | 94.52 | 4503 | 53084 | | |
| - | - | - | - | - | - | | Sample Well |

### Filename: 2026-07-02 - 17.35.07.gDNA

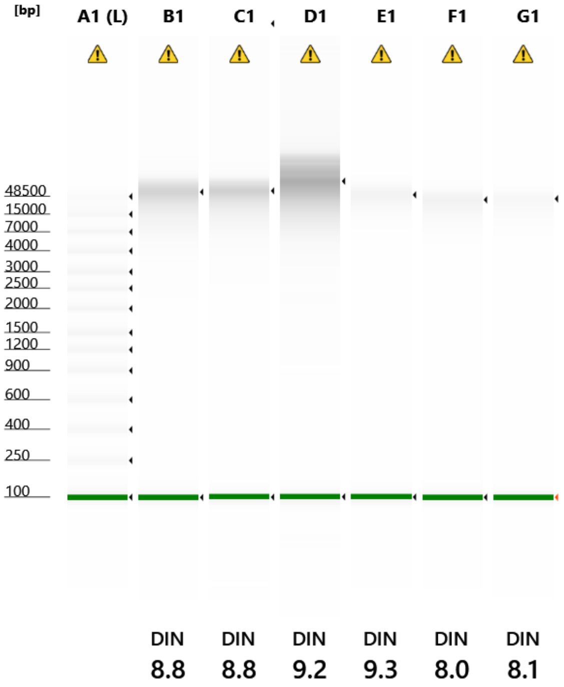



Default image (Contrast 100%)

### A1: Ladder

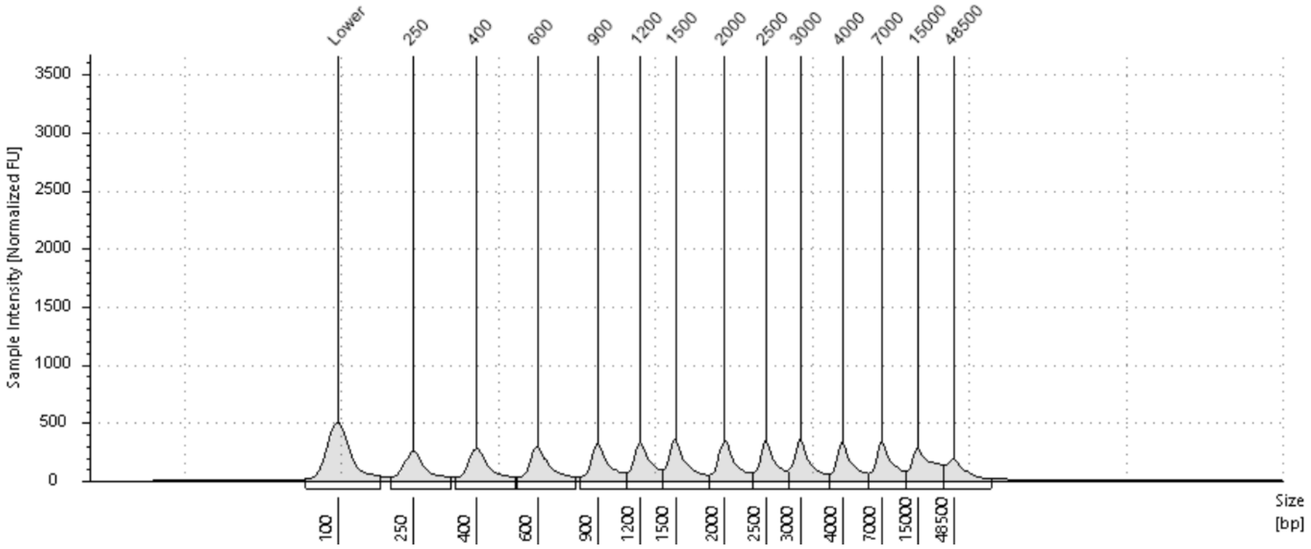


#### Sample Table

| Well | DIN | Conc. [ng/µl] | Sample Description | Alert | Observations |
| --- | --- | --- | --- | --- | --- |
| A1 | - | 51.7 | Ladder | ⚠ | Caution! Expired ScreenTape device; Ladder |

#### Peak Table

| Size [bp] | Calibrated Conc. [ng/µl] | Assigned Conc. [ng/µl] | % Integrated Area | From [bp] | To [bp] | Peak Comment | Observations |
| --- | --- | --- | --- | --- | --- | --- | --- |
| 100 | 8.50 | 8.50 | - | 67 | 166 | | Lower Marker |
| 250 | 3.96 | - | 7.73 | 188 | 330 | | |
| 400 | 4.07 | - | 7.94 | 340 | 518 | | |
| 600 | 4.17 | - | 8.13 | 523 | 775 | | |
| 900 | 4.12 | - | 8.04 | 796 | 1090 | | |
| 1200 | 3.99 | - | 7.78 | 1090 | 1381 | | |
| 1500 | 4.50 | - | 8.78 | 1381 | 1826 | | |
| 2000 | 4.09 | - | 7.98 | 1826 | 2315 | | |
| 2500 | 3.86 | - | 7.53 | 2315 | 2817 | | |
| 3000 | 4.10 | - | 8.00 | 2817 | 3634 | | |
| 4000 | 3.81 | - | 7.43 | 3634 | 5809 | | |
| 7000 | 3.80 | - | 7.42 | 5809 | 11426 | | |
| 15000 | 4.19 | - | 8.18 | 11426 | 26084 | | |
| 48500 | 2.59 | - | 5.06 | 26084 | 82000 | | |

# C1 p330

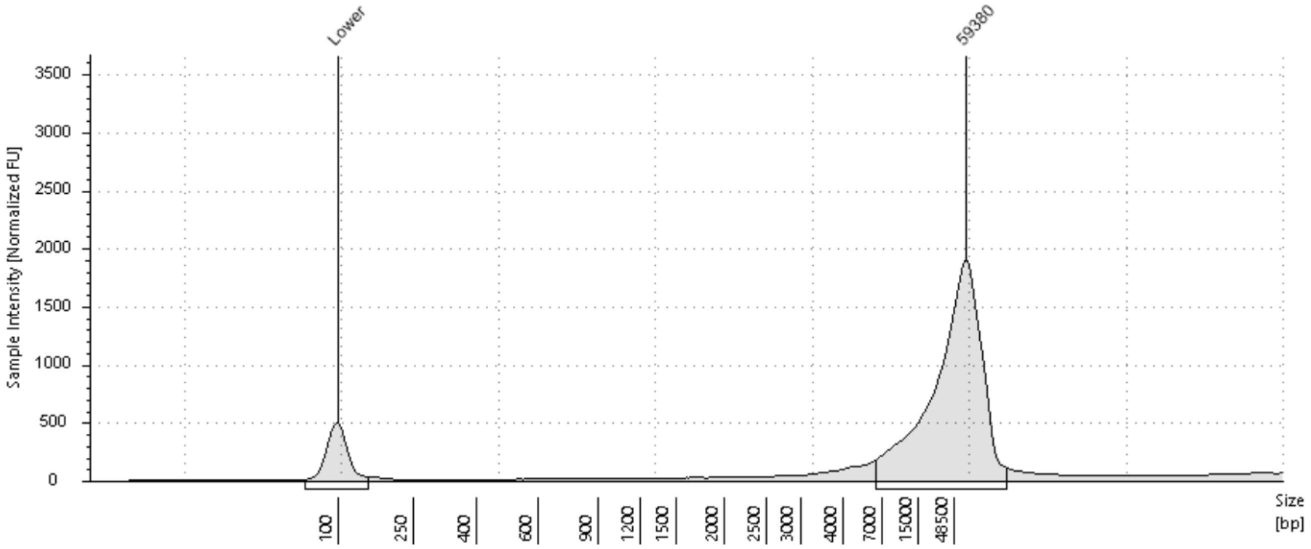


#### Sample Table

| Well | DIN | Conc. [ng/µl] | Sample Description | Alert | Observations |
| --- | --- | --- | --- | --- | --- |
| C1 | 8.8 | 101 | | ⚠ | Caution! Expired ScreenTape device; Sample concentration outside recommended range |

#### Peak Table

| Size [bp] | Calibrated Conc. [ng/µl] | Assigned Conc. [ng/µl] | % Integrated Area | From [bp] | To [bp] | Peak Comment | Observations |
| --- | --- | --- | --- | --- | --- | --- | --- |
| 100 | 8.50 | 8.50 | - | 67 | 145 | | Lower Marker |
| 59380 | 72.5 | - | 39.26 | 6489 | >60000 | | |
| >60000 | 1.19 | - | 0.64 | >60000 | >60000 | | |
| - | - | - | - | - | - | | Sample Well |

## E1 p336

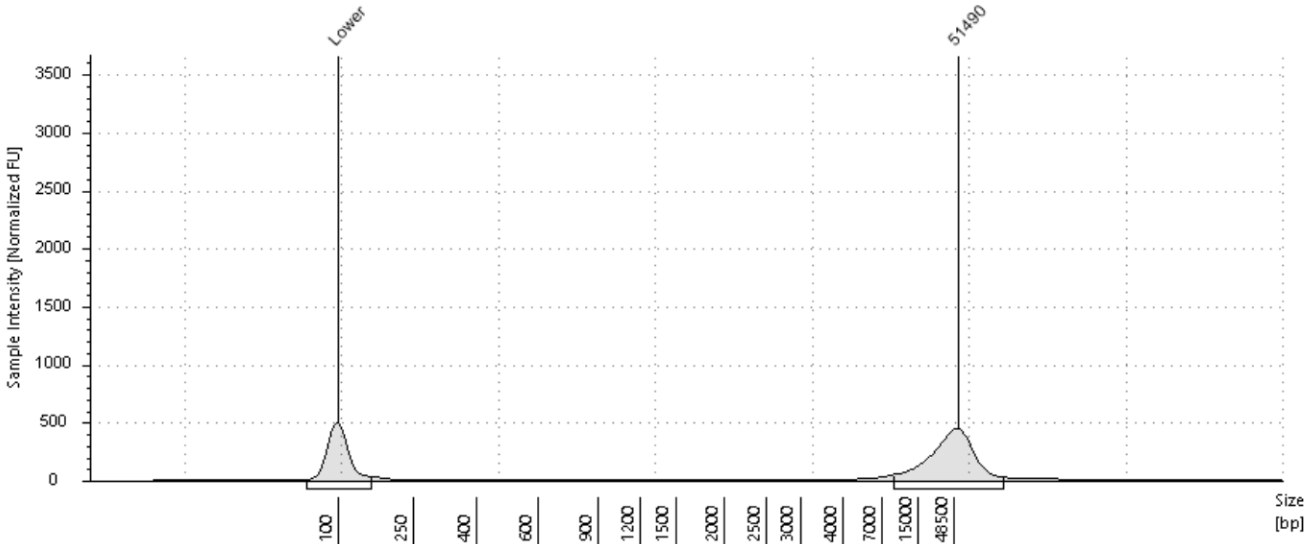


##### Sample Table

| Well | DIN | Conc. [ng/µl] | Sample Description | Alert | Observations |
| --- | --- | --- | --- | --- | --- |
| E1 | 9.3 | 21.7 | | ⚠ | Caution! Expired ScreenTape device |

##### Peak Table

| Size [bp] | Calibrated Conc. [ng/µl] | Assigned Conc. [ng/µl] | % Integrated Area | From [bp] | To [bp] | Peak Comment | Observations |
| --- | --- | --- | --- | --- | --- | --- | --- |
| 100 | 8.50 | 8.50 | - | 67 | 148 | | Lower Marker |
| 51490 | 15.4 | - | 48.60 | 9053 | >60000 | | |
| >60000 | 2.27 | - | 7.16 | >60000 | >60000 | | |
| - | - | - | - | - | - | | Sample Well |

## G1 p343

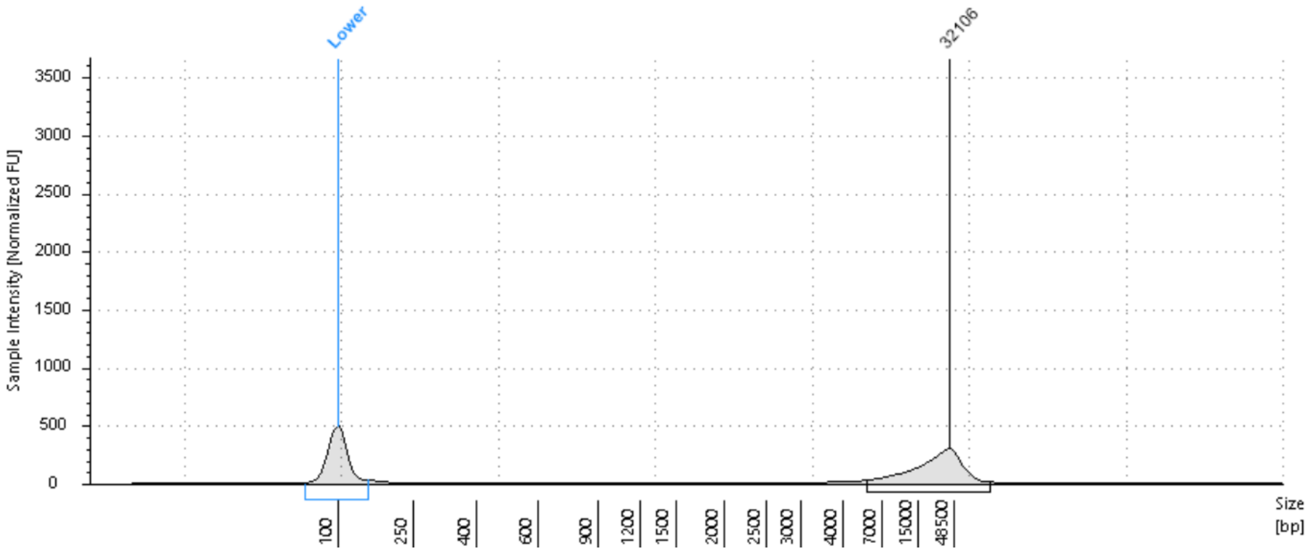


##### Sample Table

| Well | DIN | Conc. [ng/µl] | Sample Description | Alert | Observations |
| --- | --- | --- | --- | --- | --- |
| G1 | 8.1 | 16.5 | | ⚠ | Caution! Expired ScreenTape device |

##### Peak Table

| Size [bp] | Calibrated Conc. [ng/µl] | Assigned Conc. [ng/µl] | % Integrated Area | From [bp] | To [bp] | Peak Comment | Observations |
| --- | --- | --- | --- | --- | --- | --- | --- |
| 100 | 8.50 | 8.50 | - | 67 | 144 | | Lower Marker |
| 32106 | 11.5 | - | 77.80 | 5684 | >60000 | | |
| - | - | - | - | - | - | | Sample Well |
