## Supplementary figures and images for "Sequences of plasmids strongly influence their natural transformation efficiency in *Vibrio natriegens*"

### 5BBA2433-81CE-4E09-A21F-0B6ACB381E78.png

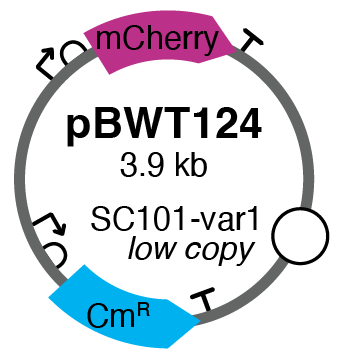

### 9E4FF367-F023-4F91-9541-D864F6578C69.png

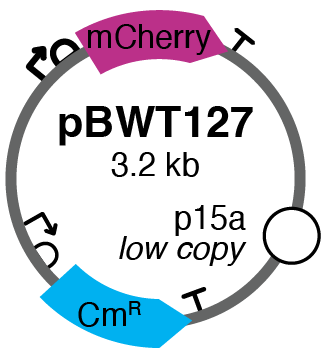

### 09F67DA0-B0B0-4813-A602-1286F7314DEA.png

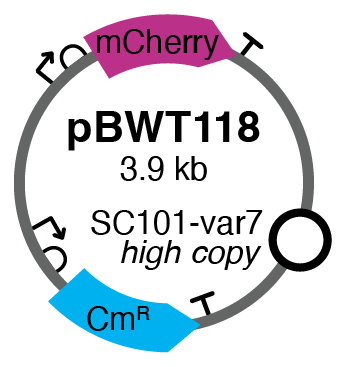

### 16F554F9-0B11-425F-BE66-C51AE428B841.png

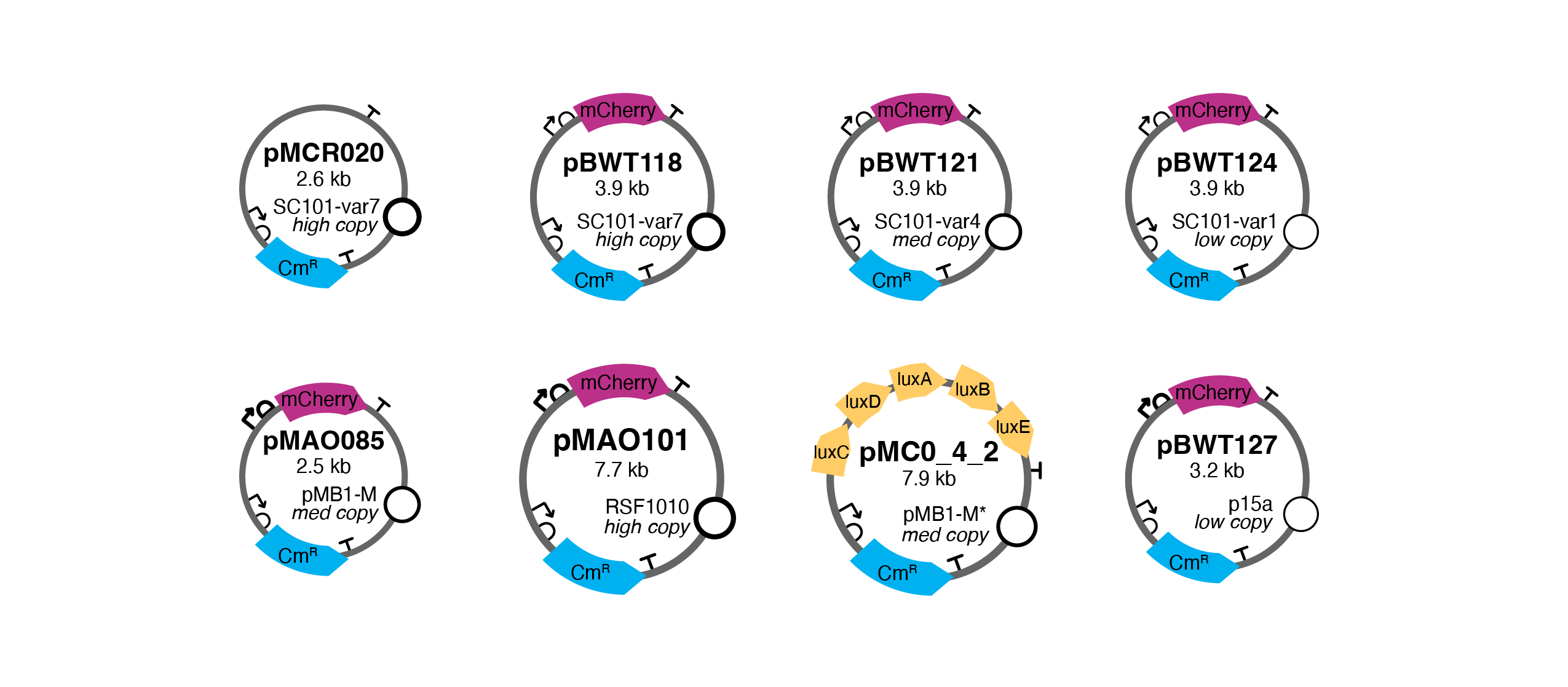

### 49FF200F-C9D8-4383-A1FD-D1A596AB60BC.png

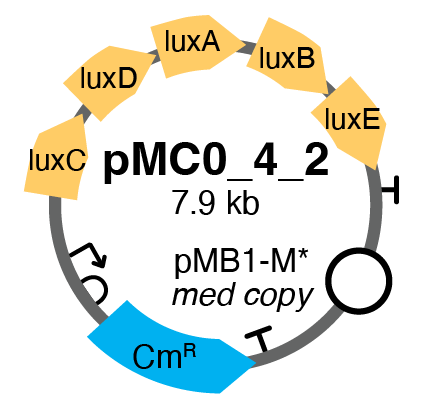

### 05184B69-3BB8-48D7-B72A-C862265B645D.png

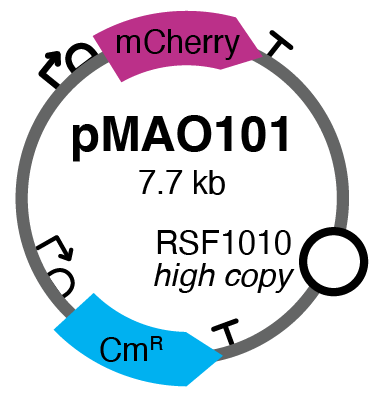

### 08641A03-0086-4904-BBCB-205666FF55AD.png

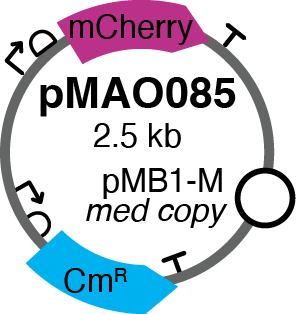

### A77549F0-43DA-4661-AE9C-EE89AB1B9D6E.png

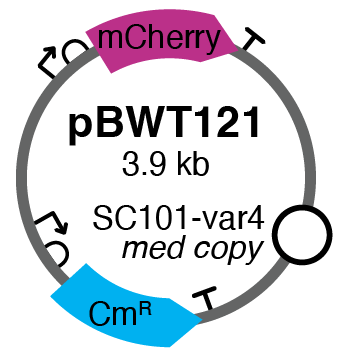

### DFB183F6-1F2F-4241-BE35-A7C6B90C594F.png

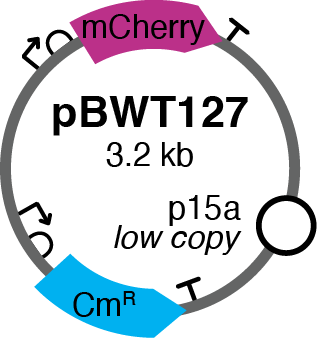

### E10CD8EF-2343-41F8-81FE-A7E5C6645E11.png

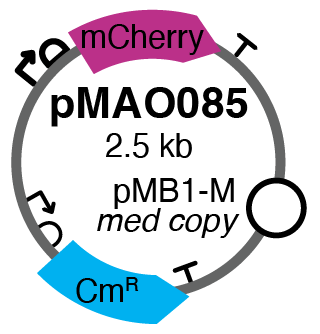

### E252A8FA-3272-48BC-A52C-FCF4C7965256.png

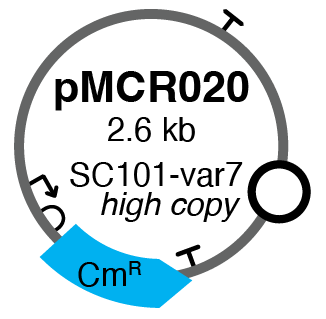
